# An *in-silico* pipeline for miRNA therapeutic identification, ranking and functional assessment in solid tumour cancers

**DOI:** 10.64898/2026.12.15.774147

**Authors:** LJ Golby, K Edwards, DW James, F Izadi, J Turney, L Rees, G Melone, RS Conlan, D Gonzalez, LW Francis, M Hitchings

## Abstract

RNA therapeutics are clinically established, and advances in lipid nanoparticle and vesicle-based delivery have shifted the principal bottleneck in therapeutic microRNA (miRNA) development from delivery to candidate selection. Existing computational resources predict what a miRNA does; few address which miRNA should be developed. We present an open-source in-silico pipeline that converts differential expression, experimentally validated targeting, tumour target expression, cancer hallmark enrichment and survival data into a single interpretable score of therapeutic suitability for miRNA restoration strategies. Candidates are first gated for reproducible loss in tumour tissue across independent datasets, then scored in two tiers: hallmark evidence (coverage, depth and breadth, weighted by tissue-specific hallmark importance; 80%) and corroborating evidence from restoration directionality against the Cancer Gene Census and TCGA hazard ratios (20%). Applied independently to colorectal (149 miRNAs) and ovarian cancer (70 miRNAs), the pipeline recovered established tumour-suppressive candidates without manual curation, including hsa-miR-145-5p, hsa-miR-139-5p and hsa-miR-375 in colorectal cancer and hsa-miR-204-5p, hsa-miR-34a-5p, hsa-miR-146a-5p and hsa-miR-29b-3p in ovarian cancer. Rank on differential expression was only weakly related to final rank (Spearman ρ = 0.19 in colorectal cancer), and leading candidates converged on shared hallmarks through almost disjoint target sets, supporting combinatorial rather than redundant strategies. hsa-miR-28-5p, ranked 29th of 70, reduced viability and knocked down target proteins in SKOV-3 and OVCAR-3 cells despite narrow hallmark coverage and an unfavourable target architecture, illustrating that biological activity and therapeutic suitability are related but distinct. The framework reframes therapeutic miRNA discovery as multi-objective prioritisation.

**Key Points:**

- Advances in RNA delivery have moved the principal bottleneck in therapeutic miRNA development from delivery to candidate selection, a question existing target-prediction resources were not built to answer.
- We present an open-source pipeline that gates miRNAs for reproducible loss in tumour tissue and then scores them on tissue-weighted cancer hallmark evidence (80%) and on restoration directionality and survival (20%).
- Applied independently to colorectal and ovarian cancer, the pipeline recovers experimentally validated tumour-suppressive miRNAs, including the clinically tested miR-34a, without manual curation.
- Reproducible differential expression is only weakly related to therapeutic rank (Spearman ρ = 0.19 in colorectal cancer), so fold change and significance alone are a poor basis for selecting candidates.
- Top-ranked candidates reach shared hallmarks through almost disjoint target sets, and in vitro testing of a mid-ranked miRNA shows that biological activity and therapeutic suitability are related but distinct.

## Introduction

The approval of the siRNA therapeutic patisiran for hereditary transthyretin amyloidosis [1] and of the antisense oligonucleotide nusinersen for spinal muscular atrophy [2] established nucleic acids as a clinically viable modality. Among regulatory RNAs, microRNAs (miRNAs) are particularly attractive because they coordinately regulate complex gene networks rather than individual proteins, so a single intervention can reprogramme several disease-associated processes at once — an appealing property in cancer, where pathway redundancy and molecular heterogeneity undermine single-target approaches. miRNAs are master post-transcriptional regulators of proliferation, apoptosis, invasion, metastasis and stem-cell behaviour [3–5], acting in tumours either as oncogenic drivers (oncomiRs) or as tumour suppressors depending on cellular context. Therapeutic restoration has already reached patients: MRX34, a liposomal miR-34a mimic, was the first miRNA replacement therapy to enter clinical trials in cancer [6], and nanocell-delivered miR-16 mimics (TargomiRs/MesomiR) produced encouraging activity in thoracic malignancies [7]. Advances in lipid nanoparticles, extracellular vesicles and targeted polymeric nanocarriers have since improved delivery, stability and tumour targeting [8, 9]. The bottleneck has therefore shifted: the question is less whether a therapeutic RNA can be delivered than which cargo should be prioritised, and although thousands of cancer-associated miRNAs have been reported, very few have progressed towards clinical translation [10].

A diverse ecosystem of computational resources has emerged to handle this complexity. TargetScan, miRDB and miRWalk are widely used to identify putative miRNA-mRNA interactions, and integrative approaches add experimental evidence and network analysis: Xiao et al. [11] prioritised cancer-associated miRNA-target interactions by integrative genomics, deep-learning methods such as TEC-miTarget improved target-prediction accuracy [12], and miRTARGET combined experimental datasets, prediction algorithms, expression analyses and clinical outcome associations in a single platform [13]. These resources have advanced our understanding of miRNA biology, but they largely address what a miRNA does rather than which miRNA should be advanced as a therapeutic candidate.

The distinction matters because differential expression alone provides limited insight into therapeutic suitability. Highly dysregulated miRNAs may replicate poorly across independent cohorts, target genes that are not expressed in the tissue of interest, exert unwanted effects on tumour suppressor pathways, or bear little relevance to the processes driving disease progression; conversely, biologically powerful candidates may be overlooked when prioritisation rests on fold change, statistical significance or literature frequency. The problem is particularly evident in cancer, where progression emerges from interactions between multiple hallmark processes rather than isolated molecular abnormalities, and the updated Hallmarks of Cancer framework [14] treats proliferative signalling, invasion and metastasis, genomic instability, angiogenesis, immune modulation and resistance to cell death as an integrated biological system rather than independent events. Effective prioritisation therefore requires transcriptomic reproducibility, disease biology, target expression, pathway relevance and clinical context within a unified decision-support architecture [15].

Colorectal cancer (CRC) and ovarian cancer (OC) provide compelling benchmark diseases for such a framework: both carry a substantial clinical burden, have extensive public transcriptomic resources and well-established miRNA regulatory landscapes, and both frequently progress to peritoneal disease. In CRC, landmark studies identified recurrent loss of miR-143 and miR-145 [16], and later work demonstrated tumour-suppressive roles for miR-34a [17] and miR-139-5p [18] in proliferation, invasion, stemness and metastatic progression, contributing to the advancement of miR-34a into clinical development [19]. In OC, extensive evidence supports tumour-suppressive activity for the miR-200 family [20, 21] and particularly miR-506 [22, 23], and nanoparticle-mediated delivery has reinforced translational momentum in this disease [24]. Here we apply the framework to both as independent validation systems and show that integrated prioritisation substantially reorders candidate rankings relative to expression-based approaches alone, recovering therapeutically validated miRNAs in each disease while identifying novel candidates supported by independent evidence. As a test of the scoring system we also examine hsa-miR-28-5p, which passes the initial gate in two datasets but ranks lower overall, presenting its predicted off-target profile, affected processes and survival associations alongside in vitro validation in HGSOC cells. The complete workflow is provided as an open-source resource.

## Results

### Overview of the pipeline

This in-silico pipeline integrates differential expression analysis, miRNA-mRNA pair identification, functional annotation, disease-specific hallmark enrichment and survival data, and converts the combined evidence into a customised score that ranks differentially expressed miRNAs by therapeutic potential. Its six stages (Fig. 1A) split into data preparation (Stages 1-3) and functional therapeutic assessment (Stages 4-6).

**Figure 1.**
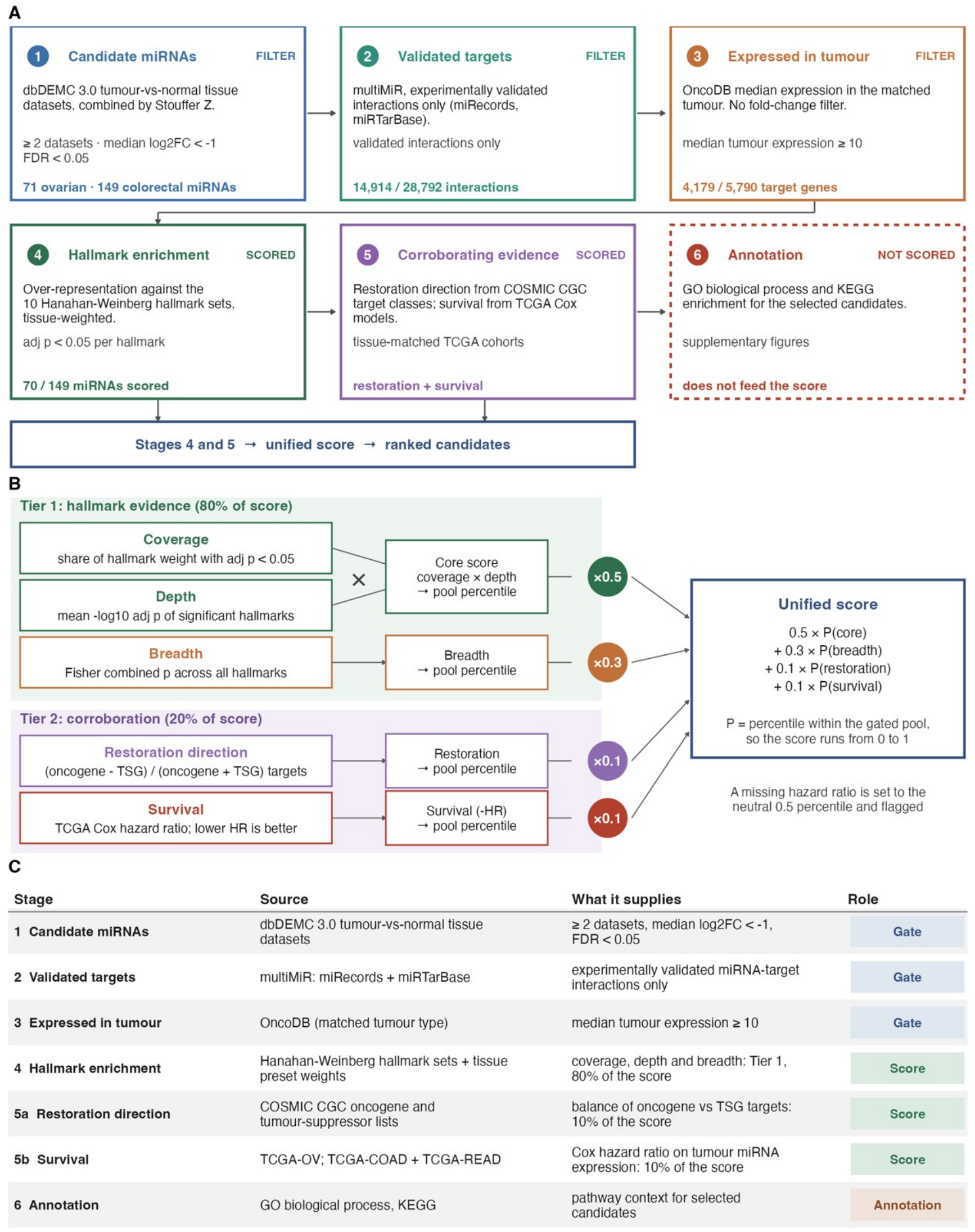
Pipeline workflow and scoring system. **(A)** The six-stage pipeline. Stages 1–3 prepare the data: candidate miRNAs from dbDEMC 3.0 (at least two datasets, median log2FC < −1, FDR < 0.05; 149 colorectal and 71 ovarian miRNAs), experimentally validated targets from multiMiR (14,914 ovarian and 28,792 colorectal interactions) and targets expressed in tumour (OncoDB median expression ≥ 10; 4,179 ovarian and 5,790 colorectal target genes). Stages 4 and 5 are scored: hallmark enrichment, and corroborating evidence from restoration direction and survival. Stage 6 (GO and KEGG annotation) does not feed the score. One ovarian miRNA has no validated target, so 70 ovarian and 149 colorectal miRNAs are scored. **(B)** How the unified score is built. Tier 1 (80%) combines the core score (coverage × depth, weight 0.5) and breadth (weight 0.3); Tier 2 (20%) combines restoration direction and survival (0.1 each). Each component is a percentile within the gated pool, so the score runs from 0 to 1, and a missing hazard ratio is set to the neutral 0.5 percentile and flagged. **(C)** Evidence map: the source, contribution and role (gate or score) of each stage. Alt text: Flow diagram and evidence table describing a six-stage ranking pipeline for microRNAs (miRNAs). Panel A shows six boxes in two rows: three filter stages (candidate miRNAs, validated targets, targets expressed in tumour) lead to two scored stages (hallmark enrichment, corroborating evidence) that merge into a ranked candidate list, with a sixth, dashed annotation stage that is explicitly not scored. Panel B shows the unified score as a weighted sum of four percentile components grouped into two tiers, and panel C is a table giving each stage’s data source, what it supplies and whether it acts as a gate, a score or annotation.

The input is a list of differentially expressed miRNAs, filtered before any scoring. Here the lists were built from human tumour-versus-normal tissue datasets in dbDEMC 3.0, combined by a sample-size-weighted Stouffer Z. A miRNA is retained if it was measured in at least two independent datasets, has a median log2 fold change below −1 and a negative combined Z at FDR < 0.05, and is significantly down-regulated in at least as many datasets as it is up-regulated, so that only miRNAs consistently lost in tumour tissue proceed — the precondition for a restoration strategy. This returned 149 colorectal and 70 scored ovarian miRNAs, which differ in evidence depth (Supplementary Fig. S1): colorectal miRNAs are measured in up to 22 independent datasets, whereas 48 of the 70 ovarian miRNAs rest on exactly two. Stage 2 then pairs each miRNA with its experimentally validated targets from multiMiR, without sequence-based prediction, and Stage 3 keeps those whose median tumour expression in OncoDB is at least 10, so each miRNA proceeds with the targets actually expressed in the tumour (Fig. 1A; Supplementary Fig. S3).

The retained miRNAs are then scored from a functional prediction of their target genes (Fig. 1B). Tier 1 (80%) is hallmark evidence: Stage 4 tests each miRNA’s targets for over-representation in the ten Hanahan-Weinberg hallmark gene sets under a tissue-matched weighting that reflects how much each hallmark matters in that tumour type. The core score, contributing 50%, is the product of coverage (the fraction of weighted hallmark space reached at adjusted P < 0.05) and depth (the weighted mean enrichment strength across significant hallmarks); a breadth percentile contributes 30%. Tier 2 (20%) is corroborating evidence, split equally between restoration direction (the weighted balance of oncogene against tumour-suppressor targets) and the TCGA hazard ratio. Each component becomes a percentile within the pool before combination. KEGG and GO enrichment (Stage 6) identifies the pathways through which candidates might act and does not enter the score.

Because each stage takes its input from the one before and the hallmark weighting is a preset, the pipeline can be entered in three ways: candidate-led, scoring a miRNA of interest against a tissue-matched pool; hypothesis-led, with hallmark weights set to reflect a specific hypothesis about the tumour; or open, screening a whole differential-expression result.

### Colorectal cancer

The three colorectal candidates, hsa-miR-375, hsa-miR-145-5p and hsa-miR-139-5p, were chosen for independent literature support as colorectal tumour suppressors before any scoring was performed. Although they are not the three top-scoring miRNAs in the pool, all fall within the upper decile of the unified score (Fig. 2A, B): miR-375 ranks 4th of 149 (score 0.883), miR-145-5p 5th (0.881) and miR-139-5p 13th (0.839), against a pool median of 0.400 (range 0.193–0.928). The three highest-scoring miRNAs are miR-138-5p (0.928), miR-125a-5p (0.909) and miR-133b (0.898).

**Figure 2.**
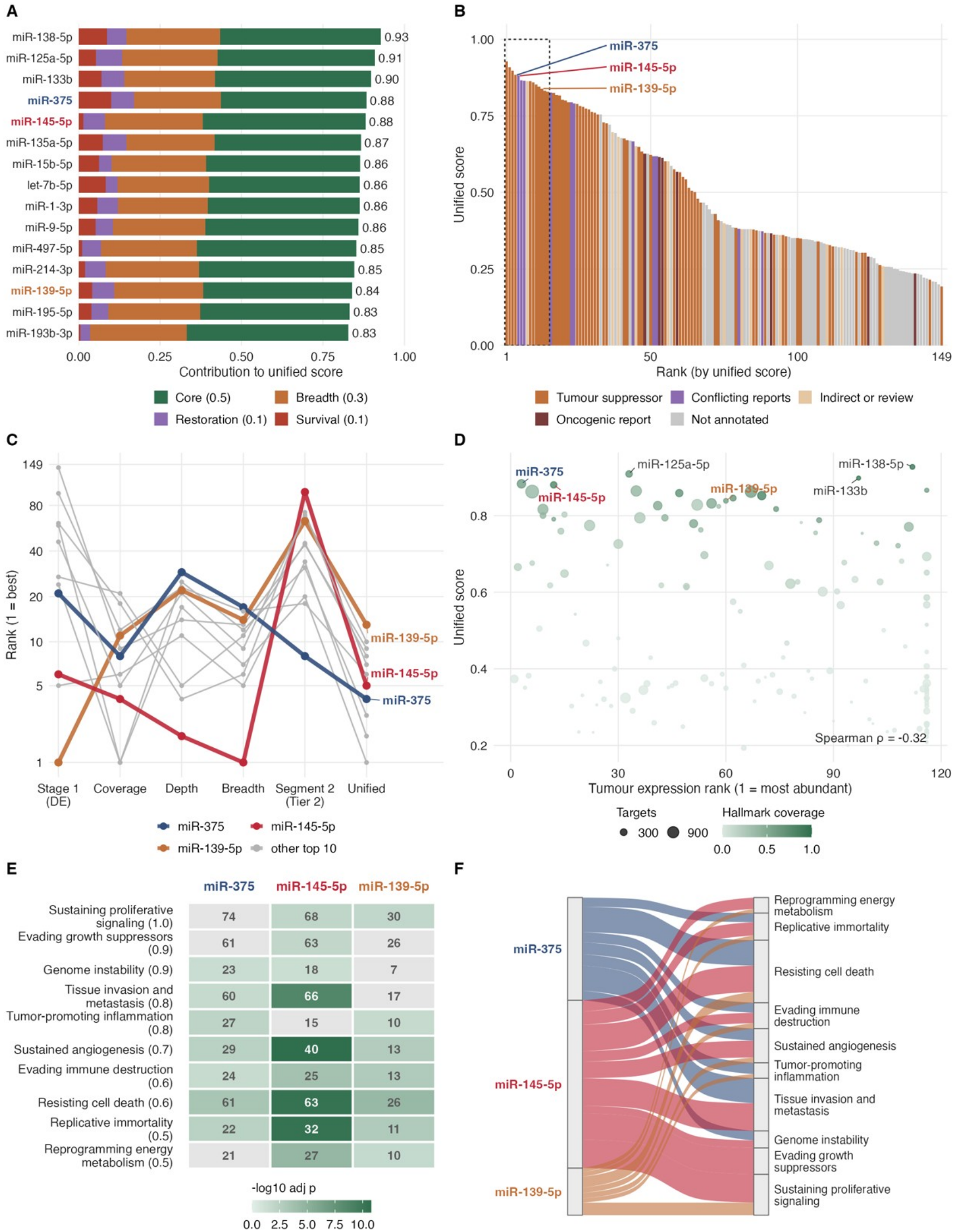
Colorectal cancer candidates. **(A)** Contribution of each score component (core 0.5, breadth 0.3, restoration 0.1, survival 0.1) to the unified score of the 15 top-ranked miRNAs; the value at the end of each bar is the unified score. The three candidates are labelled in bold (miR-375 blue, miR-145-5p red, miR-139-5p orange). **(B)** All 149 gated miRNAs ranked by unified score. Bars are coloured by a literature screen of PubMed abstracts (Supplementary Table S2): orange, tumour-suppressive in colorectal cancer in at least one direct primary study; purple, conflicting reports; light tan, indirect evidence or reviews only; maroon, oncogenic reports; grey, not annotated. The dashed box marks the top 15 shown in A. **(C)** Rank migration of the candidates and the other top-10 miRNAs through the pipeline: Stage 1 differential expression, coverage, depth, breadth, Segment 2 (Tier 2) and the unified score (1 = best; pseudo-logarithmic axis). Intermediate ranks were recomputed from stored columns. **(D)** Median tumour expression rank (1 = most abundant) against unified score. Point size is the number of validated targets and colour is hallmark coverage; Spearman ρ = −0.32. miRNAs with zero median expression share the last rank. **(E)** Hallmark enrichment for the three candidates. Each cell gives the number of target genes in the hallmark; coloured cells are significant (adjusted P < 0.05) and shade shows −log10 adjusted P, with grey cells not significant. Rows are ordered by the colorectal tissue weight (in brackets). **(F)** Flow from each candidate to the hallmarks it significantly enriches; ribbon width is the number of target genes in the hallmark. Alt text: Six-panel figure showing how colorectal cancer miRNAs rank on the unified score. Panel A is a horizontal stacked bar chart of the 15 top-ranked miRNAs split into four score components, with the three named candidates highlighted; panel B is a bar chart of all 149 miRNAs in rank order that falls steeply at first and then flattens, with bars coloured by literature evidence and tumour-suppressor evidence concentrated in the top ranks. Panel C is a slope chart of each candidate’s rank across pipeline stages, in which miR-139-5p starts at the best differential-expression rank and drops, while miR-375 and miR-145-5p finish near the top; panel D is a scatter plot of tumour expression rank against unified score in which high scorers occur across the abundance range and the lowest scorers lie mainly among the least abundant miRNAs. Panel E is a heatmap of the three candidates against ten cancer hallmarks, with miR-145-5p shaded most strongly, and panel F is a flow diagram of ribbons from each candidate to the hallmarks it enriches, with miR-145-5p contributing the widest ribbons.

The candidates reach their positions through different score components (Fig. 2A, E; Supplementary Fig. S7). miR-145-5p is the strongest Tier 1 miRNA in the pool, with targets enriched in 9 of the 10 hallmarks, the highest core score among all 149 miRNAs and the only 100th breadth percentile, but weaker Tier 2 evidence: its hazard ratio of 1.30 (95% CI 0.91-1.87, p = 0.147) lies opposite to the restoration hypothesis. miR-375 shows the reverse profile, with a modest Tier 1 signal (core-score rank 17) but the strongest restoration direction of the three (+0.81) and the only significant survival association among the colorectal candidates (HR 0.65, 0.45-0.93, p = 0.020). miR-139-5p lies between them (core-score rank 14, restoration +0.74, HR 1.09, p = 0.64). All three are significantly enriched in the same four hallmarks (Fig. 2E).

Although the candidates converge on shared hallmarks, they do so largely through different genes (Fig. 2F; Supplementary Fig. S8). Of the 558 distinct validated, expressed target genes across the three miRNAs, 523 belong to a single candidate, 32 to two and only 3 to all three, pointing to complementary rather than redundant biology, although this describes target overlap and is not evidence of synergy.

Stage 1 evidence and the unified score capture different properties of a miRNA (Fig. 2C). Across the pool, rank on the Stage 1 combined Z is only weakly related to rank on the unified score (Spearman ρ = 0.19), indicating that how reliably a miRNA is lost in tumour says little about how useful restoring it would be. miR-139-5p has the strongest Stage 1 evidence in the pool (rank 1; 19 datasets, 18 down-regulated) but falls to 13th once its narrower hallmark profile and null survival estimate are taken into account, whereas miR-375 rises from 21st to 4th and miR-145-5p from 6th to 5th despite ranking 98th on Tier 2 alone.

Median tumour abundance in TCGA colorectal tumours is weakly and negatively related to the unified score (Spearman ρ = −0.32, p = 6 × 10⁻⁵, n = 149; Fig. 2D), and both the most abundant candidate, miR-375, and the least abundant, miR-139-5p, score well, so the ranking does not simply select abundant miRNAs. An automated literature screen found at least one relevant paper for 92 of the 149 miRNAs (Fig. 2B; Supplementary Table S2): 62 have direct primary evidence of tumour-suppressive activity in colorectal cancer, including 11 of the top 15, while 11 have conflicting reports (among them miR-145-5p), 7 oncogenic reports only and 12 only indirect evidence.

KEGG enrichment of the targets returned 99 significant pathways for miR-139-5p, 72 for miR-145-5p and 60 for miR-375, with 278, 669 and 182 significant GO biological process terms respectively; the leading pathways are cancer-type and apoptosis terms for miR-139-5p, bladder cancer and microRNAs in cancer for miR-145-5p, and HIF-1 signalling and apoptosis for miR-375. Native KEGG pathway maps with the targeted genes highlighted are provided for all candidates (82 maps; Supplementary Fig. S15).

### Ovarian cancer

In the ovarian pool of 70 miRNAs the unified score has a median of 0.498 (range 0.146–0.939) and a long upper tier (Fig. 3A). The four top-ranked miRNAs are hsa-miR-204-5p (0.939), hsa-miR-34a-5p (0.928), hsa-miR-146a-5p (0.927) and hsa-miR-29b-3p (0.899). These four miRNAs are analysed further, with hsa-miR-28-5p as a benchmark. The 25 top-ranked miRNAs in each tissue, with all score components, are listed in Supplementary Fig. S10.

**Figure 3.**
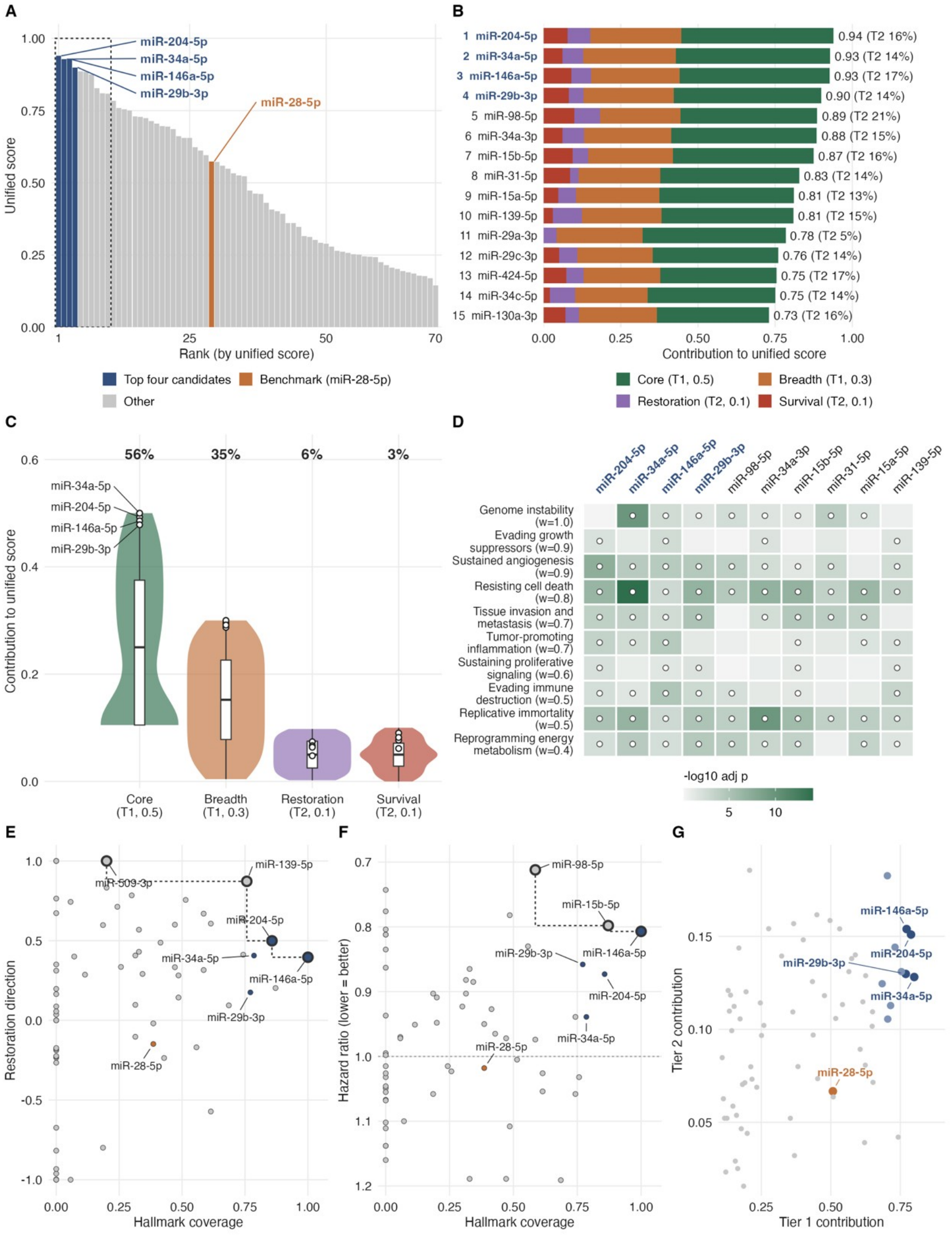
Ovarian cancer landscape. **(A)** All 70 scored ovarian miRNAs ranked by unified score. The top four candidates are blue and the benchmark miR-28-5p is orange; the dashed box marks the top 10. **(B)** Stacked component contributions for the 15 top-ranked miRNAs; the value shown is the unified score with the Tier 2 share in brackets. **(C)** Distribution across the pool of the weighted contribution of each component (violin and box plot), with the top four candidates as points. Percentages are the share of variance in the unified score attributable to each component, calculated as the covariance of the component’s contribution with the unified score divided by the variance of the score; the four shares sum to 100%. **(D)** Hallmark reachability of the top 10 miRNAs. Shading is −log10 adjusted P and a white dot marks adjusted P < 0.05; rows are ordered by ovarian tissue weight (w). **(E)** Pareto plot of restoration direction against hallmark coverage. The dashed line joins the non-dominated miRNAs (the frontier). **(F)** As E for hazard ratio (lower is better) against coverage, for the 62 miRNAs with a hazard ratio. **(G)** Tier 1 against Tier 2 contribution; ranks 5–10 are shown in light blue. Alt text: Seven-panel figure summarising the 70 scored ovarian cancer miRNAs. Panel A is a bar chart of all miRNAs in rank order with the four leading candidates highlighted at the far left and the benchmark miR-28-5p highlighted near the middle; panel B is a stacked bar chart of score components for the 15 top-ranked miRNAs, and panel C shows violin and box plots of each component’s contribution, with core and breadth varying widely, restoration and survival varying little, and the four leaders at the top of the core range. Panel D is a heatmap of hallmark significance for the top ten miRNAs; panels E and F are scatter plots of restoration direction and of hazard ratio (lower is better) against hallmark coverage, each with a dashed line joining the non-dominated miRNAs; and panel G plots Tier 1 against Tier 2 contribution, with the four leaders at the upper right and miR-28-5p lower in the field.

The score is dominated by Tier 1. In the top 15 the Tier 2 share is 5-21% of the total (Fig. 3B), and across the pool core and breadth account for 56% and 35% of the variance in the unified score against 6% and 3% for restoration direction and survival (Fig. 3C); the colorectal pool is similar (58%, 37%, 4% and 1%). Because Tier 1 carries 80% of the weight, the four leaders are not the top Tier 2 miRNAs: on the Pareto frontiers (Fig. 3E, F) miR-146a-5p is non-dominated for both restoration direction and hazard ratio against hallmark coverage and miR-204-5p for restoration direction, whereas miR-34a-5p and miR-29b-3p lie on neither.

Among the four leaders, six hallmarks are significant for all four (evading immune destruction, replicative immortality, reprogramming energy metabolism, resisting cell death, sustained angiogenesis, and tissue invasion and metastasis), whereas evading growth suppressors is the least often significant (2 of 4; Fig. 3D).

### The four leading ovarian candidates

The Tier 1 profiles of the four candidates differ in makeup (Fig. 4A). miR-34a-5p has the deepest enrichment in the pool, miR-146a-5p has full hallmark coverage but moderate depth, and miR-204-5p and miR-29b-3p are intermediate. All four lie in the upper tail for coverage, breadth and unified score, and are good but less extreme on restoration direction and hazard ratio.

**Figure 4.**
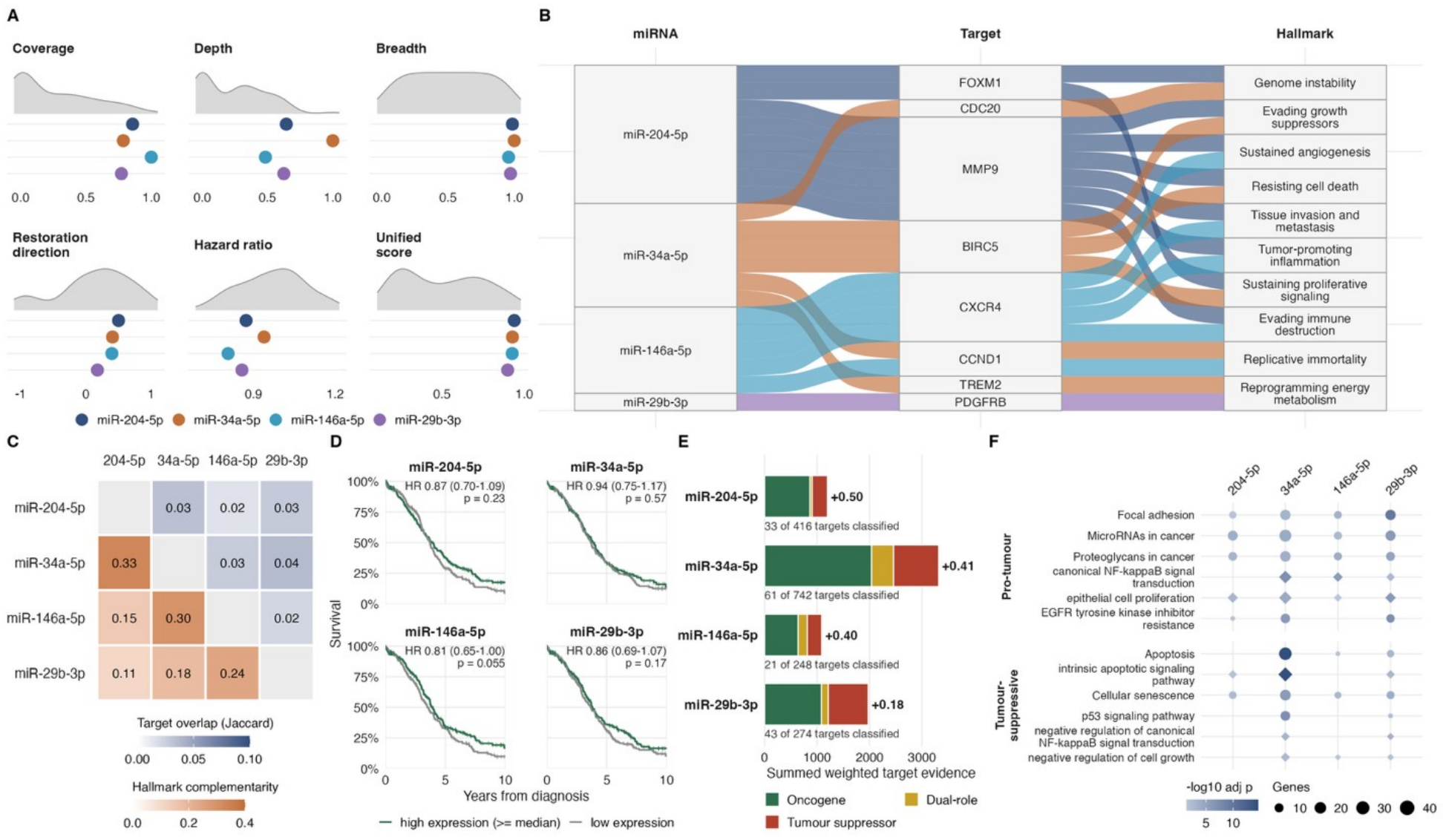
The four leading ovarian candidates. **(A)** Position of miR-204-5p, miR-34a-5p, miR-146a-5p and miR-29b-3p (dots) in the density of all 70 miRNAs for each component. **(B)** Flow from each candidate through its two highest-evidence targets per hallmark to the hallmarks. **(C)** Combination potential. Upper triangle: target-set overlap (Jaccard index). Lower triangle: hallmark complementarity (one minus the cosine similarity of the weighted hallmark-evidence profiles). **(D)** Overall survival in TCGA-OV (n = 517, 321 deaths) by high or low tumour miRNA expression (median split), with hazard ratios (95% CI) and Cox P values. **(E)** Restoration direction. Bars show summed weighted target evidence by Cancer Gene Census class (oncogene, dual-role, tumour suppressor); the number at the right is (oncogene − tumour suppressor) / (oncogene + tumour suppressor), and the text gives the number of targets with a class. **(F)** Pathway terms with adjusted P < 0.05 among the targets, grouped by whether repressing them helps the tumour (pro-tumour) or hurts it (tumour-suppressive). Circles are KEGG pathways and diamonds are GO biological process terms; size is the number of genes and shading is −log10 adjusted P. Alt text: Six-panel figure comparing the four leading ovarian candidates, miR-204-5p, miR-34a-5p, miR-146a-5p and miR-29b-3p. Panel A shows six density curves, one per score component, with a dot for each candidate placed along the distribution of all 70 miRNAs; panel B is a three-column flow diagram from miRNA to target gene to hallmark in which each miRNA routes through largely different targets to overlapping hallmarks. Panel C is a four-by-four matrix with target-set overlap in the upper triangle (uniformly low) and hallmark complementarity in the lower triangle (higher for some pairs), and panel D shows four Kaplan-Meier survival plots in which the high-expression curve lies slightly above the low-expression curve for every candidate. Panel E is a stacked bar chart of oncogene, dual-role and tumour-suppressor target evidence for each candidate, and panel F is a bubble matrix of significant pathway terms by candidate, split into pro-tumour and tumour-suppressive groups, with miR-34a-5p showing the strongest apoptosis and senescence terms.

Their target biology is almost disjoint (Fig. 4B, C). Pairwise target-set Jaccard overlap is 0.02-0.04, and of the 946 distinct validated, expressed targets across the four miRNAs, 861 belong to one candidate and none is targeted by all four. Hallmark complementarity is 0.11-0.33, highest for miR-34a-5p with miR-204-5p. The candidates therefore cover different hallmarks through different genes, which supports combination.

Restoration direction is positive for all four candidates (Fig. 4E; Supplementary Fig. S9), the weighted (oncogene − tumour-suppressor) balance being +0.50 for miR-204-5p, +0.41 for miR-34a-5p, +0.40 for miR-146a-5p and +0.18 for miR-29b-3p. Restoring each is therefore predicted to suppress more oncogenic than tumour-suppressor target weight, although miR-29b-3p is least clear-cut; these are predictions from target annotation and do not show that the net effect would be beneficial. Survival is directionally consistent but not significant (Fig. 4D): in TCGA-OV (n = 517, 321 deaths, median split) all four have a hazard ratio below 1, from 0.81 for miR-146a-5p (p = 0.055) to 0.94 for miR-34a-5p (p = 0.57). As none reaches p < 0.05, this evidence should be treated as weak.

KEGG enrichment of the retained targets returned 114 significant pathways for miR-34a-5p, 99 for miR-146a-5p, 87 for miR-29b-3p and 54 for miR-204-5p (Fig. 4F; Supplementary Figs S11-S14). Terms were classified by whether repressing them would help or hurt the tumour: enrichment where repression would hurt (apoptosis, p53 signalling, cellular senescence) is strongest for miR-34a-5p, whereas all four are also enriched where repression would help. This annotation is mechanistic and does not enter the score.

### hsa-miR-28-5p

hsa-miR-28-5p was chosen deliberately as a contrast (Fig. 5). It ranks 29th of 70 (unified score 0.574; Fig. 5A), just above the pool median, and enters the pool on the minimum possible evidence of two datasets, so its replication base is thin. Its Tier 1 signal is narrow, with 4 of 10 hallmarks significant (reprogramming energy metabolism, resisting cell death, genome instability, replicative immortality) and a core score ranked 26th: it earns 0.319 of the 0.50 available from core and 0.189 of 0.30 from breadth, but only 0.029 of 0.10 from restoration and 0.038 of 0.10 from survival (Fig. 5B).

**Figure 5.**
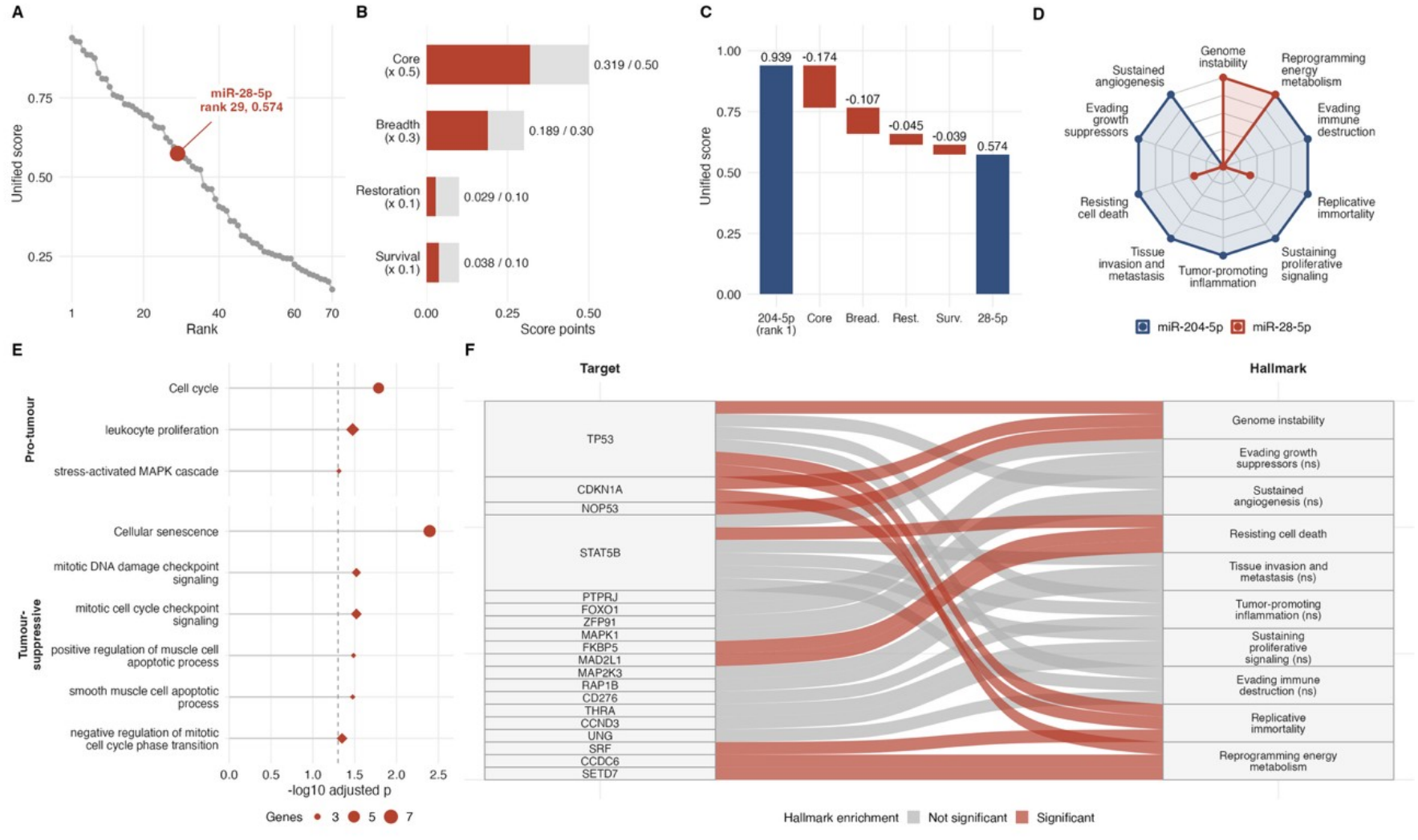
hsa-miR-28-5p scoring metrics. **(A)** Position of miR-28-5p (rank 29, unified score 0.574) among all 70 gated ovarian miRNAs. **(B)** Contribution of each component to its score (red) against the maximum available (grey). **(C)** Loss relative to the rank-1 candidate, miR-204-5p (0.939), by component. **(D)** Radar plot of hallmark targeting for miR-28-5p and miR-204-5p, scaled to the higher of the two for each hallmark. **(E)** Significant KEGG (circles) and GO (diamonds) terms among its targets, grouped as pro-tumour or tumour-suppressive; the dashed line is adjusted P = 0.05. **(F)** Flow from its targets (three per hallmark with the widest coverage) to the ten hallmarks. Red flows are to hallmarks significantly enriched (adjusted P < 0.05) and grey flows to hallmarks that are not; (ns) marks a non-significant hallmark. Alt text: Six-panel figure explaining why miR-28-5p ranks 29th of 70 ovarian miRNAs. Panel A is a declining line of unified scores by rank with miR-28-5p marked near the middle; panel B is a bar chart comparing the score points miR-28-5p earned with the maximum available for each of four components, and panel C is a waterfall chart stepping down from the rank-1 miRNA’s score through the loss on each component to miR-28-5p’s score. Panel D is a radar plot in which miR-204-5p reaches the outer edge on most hallmarks while miR-28-5p reaches it on only a few; panel E is a dot plot of pathway terms among its targets, grouped as pro-tumour or tumour-suppressive; and panel F is a flow diagram from individual target genes to hallmarks, with red flows to significantly enriched hallmarks and grey flows to the rest.

Relative to the rank-1 miRNA, miR-204-5p (0.939), the shortfall of 0.365 comprises core −0.174, breadth −0.107, restoration −0.045 and survival −0.039 (Fig. 5C), so about 77% of the gap arises in Tier 1: miR-28-5p is declined not only for its Tier 2 evidence but because it is narrower on hallmark biology than the leaders (Fig. 5D). Its restoration direction is negative, −0.148, because weighted oncogene evidence (MSI2, CCND3, MAPK1, MPL) is outweighed by tumour-suppressor evidence (CCDC6, PRDM2), and the dual-role genes excluded from the ratio (STAT5B, TP53, CDKN1A, FOXO1) carry more weight than either class (Fig. 5F). Its hazard ratio is 1.018 (p = 0.87), a null result, and its KEGG and GO annotation converges on p53-pathway biology (Fig. 5E). The pipeline can therefore decline a plausible-looking candidate for specific, inspectable reasons — here the named genes driving its negative restoration direction.

### Robustness of the candidate sets

The candidate sets are robust to dataset and filter choices in colorectal cancer but less so in ovarian cancer. All three colorectal candidates pass the Stage 1 filter after each of the 34 single-dataset deletions, whereas miR-146a-5p and miR-204-5p each drop out when one of two datasets is removed, while miR-34a-5p and miR-29b-3p pass every deletion (Supplementary Fig. S6). Ranks are also broadly preserved across three forms of the Stage 3 expression filter (Spearman ρ = 0.73 colorectal, 0.79 ovarian), although the colorectal ranks of miR-375 and miR-139-5p depend on that choice. The ovarian top tier therefore rests on a handful of sparse, poorly overlapping datasets, and any claim about miR-146a-5p or miR-204-5p should acknowledge this (Supplementary Results; Supplementary Figs S2, S4-S6).

### *In vitro* biology and experimental validation

hsa-miR-28-5p regulates major survival and cell-cycle hubs, including the validated targets YWHAZ and CCND1, but has a historically complex, tissue-specific regulatory landscape. It is therefore a stringent test of whether the scoring matrix separates robust therapeutic potential from overlapping off-target liabilities, and of whether the ranking holds for a miRNA whose reported biology is non-linear.

SKOV-3 was more sensitive to miRNA treatment, with a significant reduction in viability across the 24-72 h time points (Fig. 6A), whereas OVCAR-3 showed a delayed reduction only at 48 and 72 h (Fig. 6B). At 40 nM, SKOV-3 viability decreased by 32.2% at 24 h, 39.1% at 48 h and 25.6% at 72 h (p < 0.01 throughout), indicating slight recovery at the later stage, while OVCAR-3 declined by 29.5% at 48 h and 31.4% at 72 h (not significant at any time point). Sham transfection caused model-specific toxicity, inhibiting SKOV-3 growth by up to 54% (p < 0.01) while leaving OVCAR-3 unaffected.

**Figure 6.**
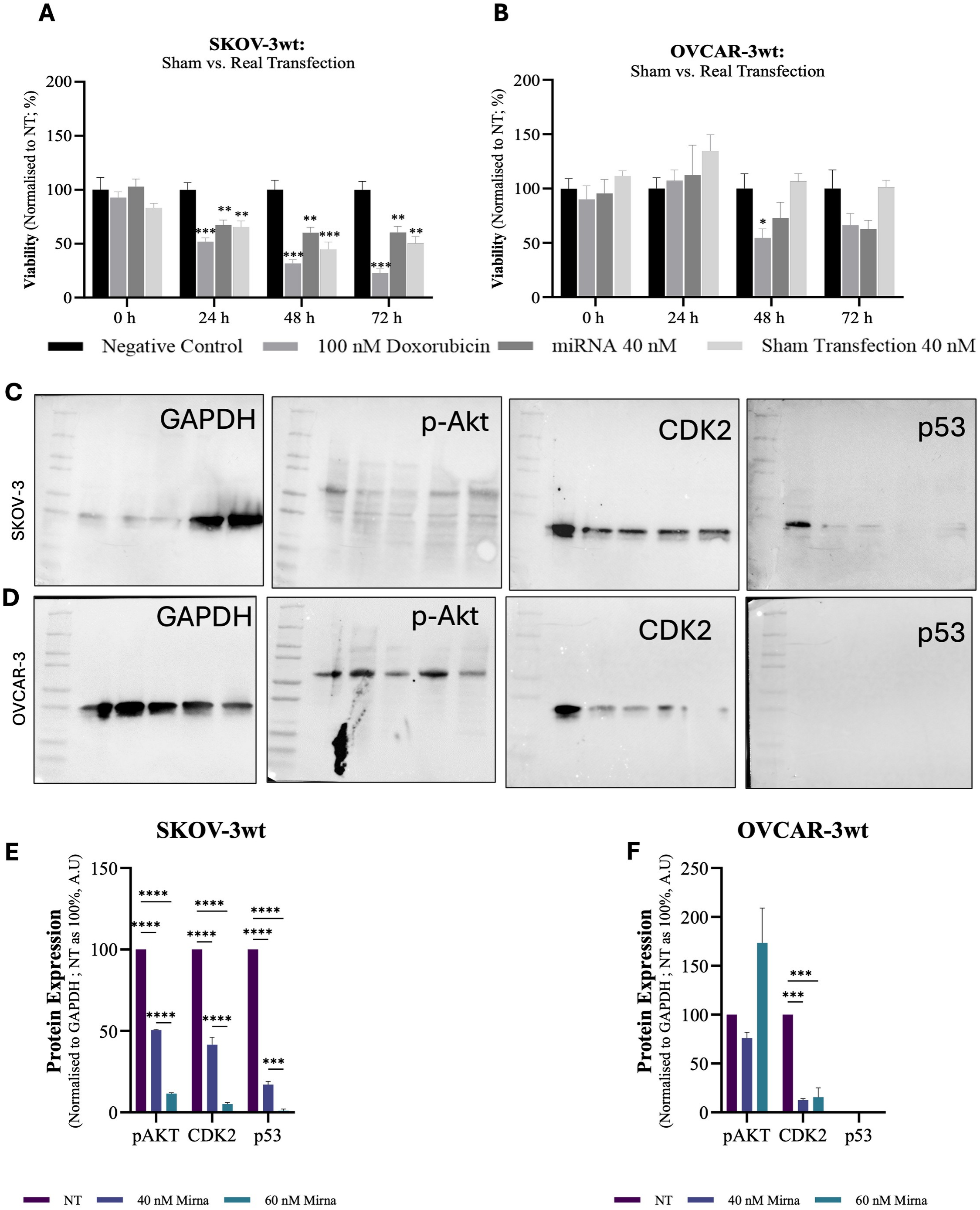
*In-vitro* testing of hsa-miR-28-5p in HGSOC Cell Lines. (A–B) Cell viability following 40 nM hsa-miR-28-5p over 24–72 h. SKOV-3 showed significant reduction at all time points (24 h: –32.2%, 48 h: –39.1%, 72 h: –25.6%), with partial recovery at 72 h. OVCAR-3 exhibited delayed sensitivity, with modest decreases at 48 h (–29.5%) and 72 h (– 31.4%), not significant. Sham transfection induced model-specific toxicity in SKOV-3 (up to 54% inhibition) but not OVCAR-3. (C–D) Western blot of GAPDH, pAKT, CDK2, and p53 after 48 h treatment with 40 and 60 nM miRNA within SKOV-3 and OVCAR-3 cell lines. All targets were identified at the correct molecular weight relevant to the marker used (BioRad, Precision Plus Protein™ Dual Color Standard) (E-F) Chemiluminescence of western blot bandings of protein targets normalised to GAPDH. SKOV-3 showed dose-dependent downregulation of all targets. In OVCAR-3, CDK2 was strongly reduced, pAKT minimally affected at 40 nM and increased at 60 nM, while p53 remained absent. Significance is indicated by stars (** p < 0.01, *** p < 0.001, **** p < 0.0001) throughout all panels. Alt text: Laboratory results for hsa-miR-28-5p in two ovarian cancer cell lines, SKOV-3 and OVCAR-3. Panels A and B are grouped bar charts of cell viability relative to untreated cells at 0, 24, 48 and 72 hours for negative control, doxorubicin, miRNA and sham transfection, with the miRNA-treated bars falling below the control at later time points; panels C and D are Western blot images for GAPDH (a loading control), phosphorylated AKT, CDK2 and p53 in each cell line. Panels E and F are bar charts of band intensity relative to GAPDH for untreated cells and two miRNA doses, in which all three proteins fall with dose in SKOV-3, whereas in OVCAR-3 CDK2 falls, phosphorylated AKT changes little or rises, and p53 is absent.

Given the pleiotropic nature of microRNAs, it was important to confirm that the observed effects were linked to the predicted pathways. KEGG enrichment had highlighted PI3K-Akt and p53 signalling, which regulate CDK2, so cells were treated with 40 and 60 nM hsa-miR-28-5p for 48 h and analysed by Western blot. In SKOV-3 (Fig. 6E) pAKT, CDK2 and p53 were all significantly downregulated relative to non-treatment controls (p < 0.001 or p < 0.0001), with dose-dependent knockdown. In OVCAR-3 (Fig. 6F) CDK2 was strongly reduced in both treatment groups (p < 0.001), whereas pAKT was minimally reduced at 40 nM and increased at 60 nM, suggesting compensation; OVCAR-3 lacks functional p53 and treatment did not restore its expression.

## Discussion

Despite growing confidence in RNA delivery technologies and increasing biological understanding of miRNA function, relatively few miRNA therapeutics have progressed into clinical development [25], even though patisiran and nusinersen established gene-regulatory approaches as viable modalities [1, 2, 26] and programmes such as MRX34 and TargomiR demonstrated the feasibility of restoring tumour-suppressive miRNA activity in patients [6, 27]. The principal barrier is shifting from delivery towards candidate selection. Unlike existing resources, which focus on target prediction, pathway interpretation or biomarker discovery [11, 12, 28, 29], the framework presented here was developed for therapeutic candidate selection, and the results demonstrate that therapeutic prioritisation is a distinct computational problem that expression analysis alone cannot address.

A key finding is the weak relationship between differential expression and therapeutic suitability. Across both diseases, substantial rank migration was observed between expression-derived candidate lists and final rankings: several highly dysregulated miRNAs lost position once biological and clinical evidence were integrated, while others rose despite more modest differential expression. hsa-miR-139-5p and hsa-miR-375 provide a clear example, the former achieving the strongest Tier 1 evidence score yet ranking thirteenth after integration, the latter rising from twenty-first to fourth overall on favourable restoration directionality and survival association. Most miRNA discovery studies continue to nominate candidates on fold-change magnitude, statistical significance or literature frequency [30–32], yet an effective candidate must also demonstrate favourable target architecture, disease-specific pathway relevance, reproducibility across cohorts and appropriate biological directionality.

Disease-specific hallmark weighting was particularly valuable in this regard. Drawing on the Hallmarks of Cancer framework [14], the scoring architecture recognises that therapeutic value is determined not only by the number of targets regulated but by the importance of the processes affected. This explains why hsa-miR-145-5p, significantly enriched across nine of ten colorectal hallmarks, was moderated by less favourable survival evidence, while hsa-miR-375 achieved stronger prioritisation on a less extensive hallmark profile. Coordinated regulation of key disease-driving pathways may therefore be more valuable therapeutically than broad regulation of biologically neutral targets.

The recovery of established therapeutic miRNAs supports the framework’s biological validity. In colorectal cancer the high-ranking candidates included miR-145-5p, miR-139-5p, miR-375 and miR-34a, all with extensive experimental evidence of tumour-suppressive roles in proliferation, invasion, stemness and metastatic progression [16–18, 33]. The ovarian analyses identified candidates associated with epithelial differentiation, treatment sensitivity and suppression of metastatic phenotypes, including the miR-200 family and miR-506-associated pathways [20, 21, 23], and the top-ranked ovarian candidates were all consistently downregulated with hazard ratios below one; hsa-miR-34a-5p emerged with one of the strongest hallmark profiles, consistent with its progression into clinical development as MRX34 [6]. These candidates emerged without manual curation. The ovarian analysis also highlighted combinatorial potential: although top-ranked candidates converged on common hallmarks, 861 of 946 target genes were unique to a single candidate, suggesting complementary rather than redundant mechanisms. Combination strategies have transformed many areas of oncology [34], and future development may benefit from combining highly ranked miRNAs that collectively influence a broader range of clinically relevant pathways.

The experimental assessment of hsa-miR-28-5p illustrates the distinction between biological activity and therapeutic suitability. Although it produced measurable effects in vitro and significantly modulated predicted target genes, it ranked only twenty-ninth: its hallmark signal was restricted to four hallmarks, its hazard ratio was near-neutral (HR = 1.02), and its restoration score was slightly unfavourable owing to the predominance of tumour suppressor and dual-role targets, including TP53, CDKN1A, FOXO1 and STAT5B. The framework is not intended to determine whether a miRNA possesses biological function but to estimate relative therapeutic suitability from several evidence streams simultaneously, and a candidate may regulate disease-associated genes and produce measurable cellular effects while still showing limited hallmark coverage, unfavourable target architecture or weak clinical support. Positive validation of a lower-ranked miRNA is therefore not a failure of the ranking system but evidence that activity and suitability are related yet distinct concepts. The most informative future benchmark may be direct experimental comparison of hsa-miR-28-5p against hsa-miR-204-5p and hsa-miR-34a-5p under equivalent conditions.

Several tools integrate transcriptomic, experimental and clinical information to improve interpretation of miRNA datasets [11, 12, 28, 29]: Xiao et al. pioneered evidence-based prioritisation of cancer-associated miRNA interactions, TEC-miTarget expanded predictive accuracy through deep learning, and miRTARGET incorporated tumour expression, survival analyses and experimental evidence into a cancer-oriented target exploration platform [13]. The present framework differs conceptually because its objective is not target prediction but therapeutic candidate prioritisation, evaluating therapeutic suitability rather than interaction confidence [35], and is complementary to these platforms rather than a replacement. Several limitations should be acknowledged. The hallmark weighting scheme, the 0.5/0.3/0.1/0.1 score architecture, the within-cohort percentile rankings and the exclusion of Stage 1 evidence from the unified score are biologically informed but not empirically optimised, and ranking remains relative within each disease context, limiting comparison between tumour types. Tier 2 is further constrained by incomplete annotation of cancer-associated genes and by weak survival associations for many candidates. Future iterations could incorporate formal sensitivity analyses, machine-assisted optimisation of weighting schemes, expanded survival resources and emerging modalities such as single-cell and spatial transcriptomics, and application across additional tumour types will test robustness and transferability. The marked target complementarity among the highest-ranked ovarian candidates also suggests that future versions could support rational discovery of combinatorial miRNA therapies.

## Conclusion

As RNA therapeutics continue to mature and nucleic-acid medicines become increasingly integrated into clinical practice, the major challenge facing therapeutic miRNA development is shifting from delivery towards candidate selection. Our findings demonstrate that therapeutic suitability cannot be reliably inferred from differential expression alone and that integration of transcriptomic reproducibility, hallmark biology, target architecture and clinical context substantially alters candidate prioritisation. By recovering multiple experimentally validated therapeutic miRNAs and identifying novel candidates with favourable biological characteristics, the framework provides a reproducible and interpretable strategy for therapeutic miRNA selection. More broadly, these results support the view that therapeutic miRNA discovery should be treated as a multi-objective optimisation problem rather than a target prediction exercise, providing a foundation for future disease-aware RNA therapeutic discovery frameworks.

## Methods

Full detail for every stage, including all equations, thresholds, package versions, reagents and antibodies, is given in Supplementary Methods.

### Data sources and candidate miRNA selection (Stage 1)

Differentially expressed miRNA lists were obtained from dbDEMC 3.0 [36], restricted to human primary-tissue experiments with a cancer-versus-normal design; experiments on blood, exosomes, body fluids, cell lines, metastasis, treatment response, tumour grade or subtype were excluded (Supplementary Fig. S1B; Supplementary Table S1). Experiments from the same source dataset were collapsed to one record per dataset, so that each dataset contributes one vote, and signed z-scores were combined by Stouffer’s sample-size-weighted method with Benjamini-Hochberg adjustment across miRNAs. A miRNA entered the pool only if it was measured in at least two independent datasets, had a median log2 fold change below −1 and a negative combined Z at adjusted P < 0.05, and was significantly down-regulated in at least as many datasets as it was significantly up-regulated. All criteria are quantitative and applied identically to every miRNA, with no user-curated exclusion list.

### Target finding and expression filtering (Stages 2 and 3)

Experimentally validated miRNA-target interactions were retrieved through multiMiR [37] from miRecords [38] and miRTarBase [39], discarding records marked as non-functional; sequence-based predictions were not used. Targets were filtered on median mRNA expression in OncoDB [40] for the relevant cancer type (TCGA-OV with GTEx normals for ovarian; TCGA-COAD for colorectal) and retained if median tumour expression was at least 10, well above the OncoDB detection floor and the transcriptome median (Supplementary Fig. S3). No fold-change requirement was applied, because what matters for a target is whether it is expressed at a level at which its repression could matter; restoration direction is assessed in Tier 2.

### Hallmark enrichment and Tier 1 scoring (Stage 4)

Hallmark enrichment was implemented as over-representation analysis with the enricher function of clusterProfiler [41] against the Menyhart hallmark gene sets [42], run separately for each miRNA on its retained targets, with the union of hallmark genes as background (6,764 genes) and Benjamini-Hochberg adjustment across the ten hallmarks tested for each miRNA; because correction is applied within each miRNA, it does not control the false discovery rate across the pool. Coverage is the weighted fraction of hallmark space a miRNA’s targets significantly enrich at adjusted P < 0.05, depth is the weighted mean evidence (−log10 adjusted P) over those hallmarks scaled across the pool, and the core score is their product; breadth is an empirical percentile within the pool that captures targets modestly enriched across many hallmarks without any one reaching significance. Hallmark weights (Table 1) reflect each hallmark’s contribution to tumorigenesis in the cancer type studied [14] and are applied to coverage and depth, not to the enrichment test (Supplementary Fig. S5).

**Table 1.**
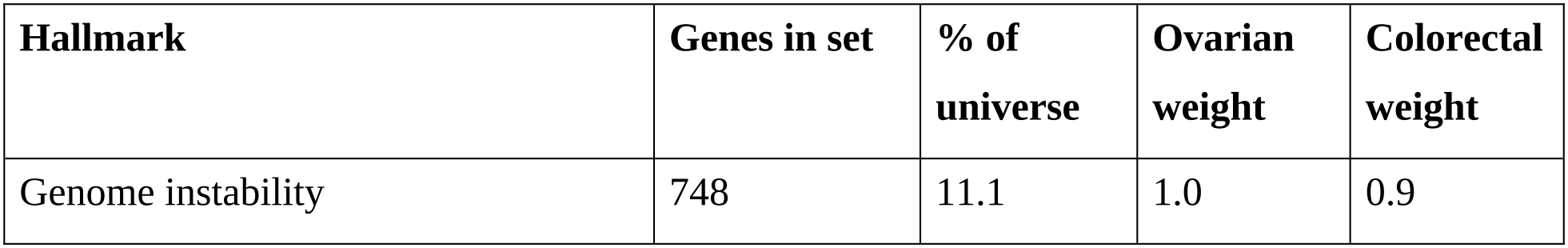
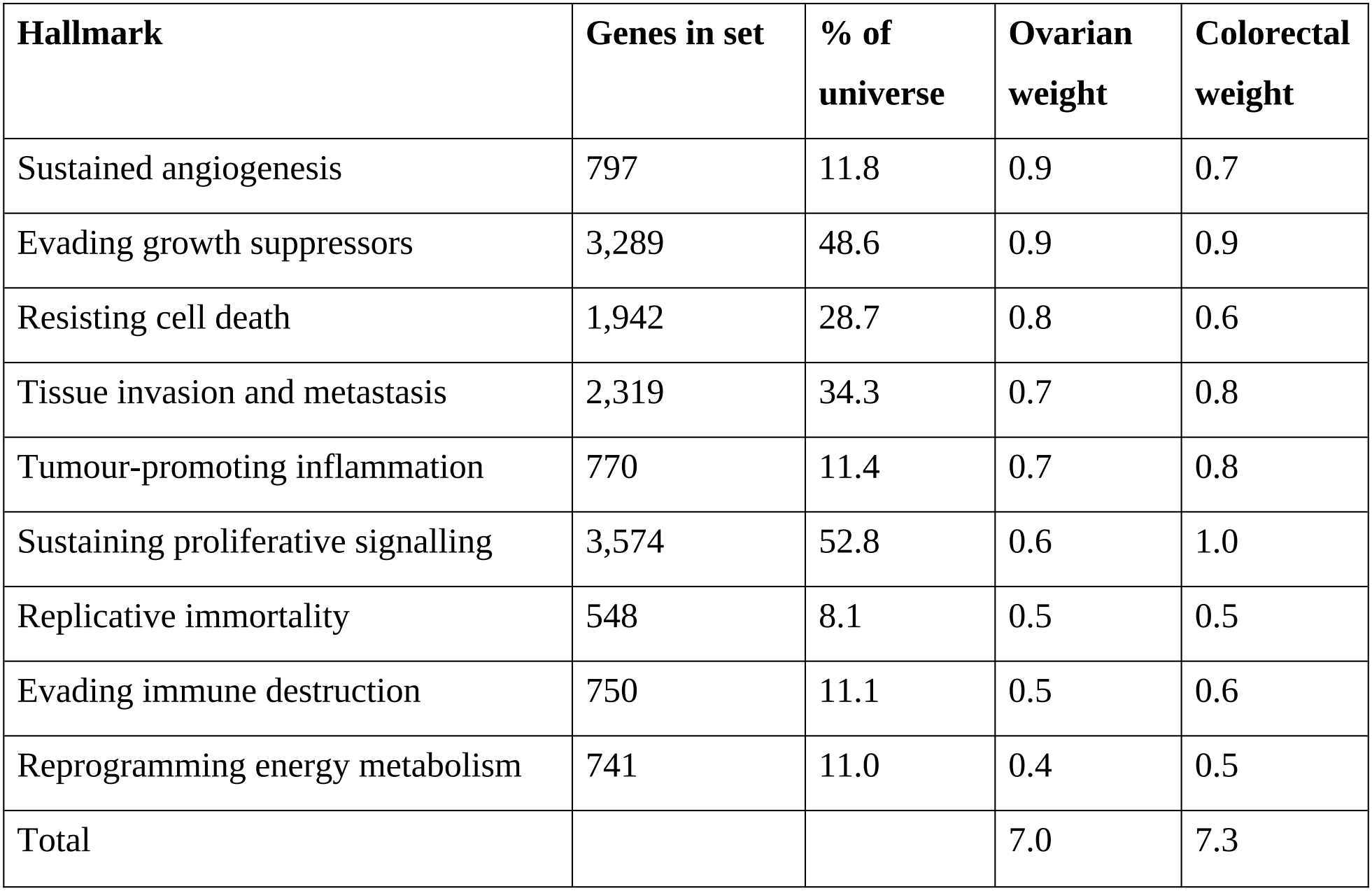
Hallmark gene sets and tissue-matched weights.

| **Hallmark** | **Genes in set** | **% of universe** | **Ovarian weight** | **Colorectal weight** |
|---|---|---|---|---|
| Genome instability | 748 | 11.1 | 1.0 | 0.9 |
| **Hallmark** | **Genes in set** | **% of universe** | **Ovarian weight** | **Colorectal weight** |
| Sustained angiogenesis | 797 | 11.8 | 0.9 | 0.7 |
| Evading growth suppressors | 3,289 | 48.6 | 0.9 | 0.9 |
| Resisting cell death | 1,942 | 28.7 | 0.8 | 0.6 |
| Tissue invasion and metastasis | 2,319 | 34.3 | 0.7 | 0.8 |
| Tumour-promoting inflammation | 770 | 11.4 | 0.7 | 0.8 |
| Sustaining proliferative signalling | 3,574 | 52.8 | 0.6 | 1.0 |
| Replicative immortality | 548 | 8.1 | 0.5 | 0.5 |
| Evading immune destruction | 750 | 11.1 | 0.5 | 0.6 |
| Reprogramming energy metabolism | 741 | 11.0 | 0.4 | 0.5 |
| Total |  |  | 7.0 | 7.3 |

### Tier 2 scoring (Stage 5)

Validated targets were classified against the COSMIC Cancer Gene Census [43] and weighted by the product of miRTarBase support confidence and disease-context expression evidence from OncoDB, giving a restoration direction between +1 (predominantly oncogene targets, favourable for restoration) and −1 (predominantly tumour-suppressor targets). Overall survival was estimated from TCGA [44], using TCGA-OV for ovarian cancer (primary tumours, n = 517) and TCGA-COAD with TCGA-READ for colorectal cancer: mature-miRNA expression was dichotomised at the cohort median and a univariate Cox model fitted [45]. miRNAs with fewer than 20 evaluable patients were not scored, and those without a hazard ratio were assigned the neutral 0.5 percentile and flagged (33 of 149 colorectal and 8 of 70 ovarian miRNAs).

### Unified score

Each component was converted to its rank position within the pool of the same cancer type, using average ranks for ties and a pool size of 149 colorectal or 70 ovarian miRNAs. miRNAs were ranked on

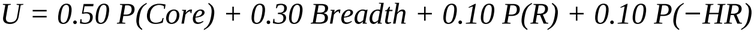

Tier 1 therefore carries 80% of the score and Tier 2 20%, Tier 2 being weighted lower because median-split survival analysis discards information and has reduced power. miRNAs tied at a core score of zero share a core percentile, which gives them a non-zero unified score.

### Functional enrichment (Stage 6)

For candidates taken forward, retained targets were converted to Entrez identifiers and tested for over-representation of Gene Ontology biological process terms and KEGG pathways with clusterProfiler [41], using the default background of annotated human genes and Benjamini-Hochberg adjustment, with significance at adjusted P < 0.05; hallmark and GO/KEGG enrichment therefore use different background universes. KEGG pathway maps were drawn with pathview.

### Sensitivity and robustness analyses

Dependence on the Stage 3 expression filter was tested by rerunning hallmark analysis and Tier 1 scoring under three forms of the filter and measuring rank agreement by Spearman correlation; dependence on individual datasets was tested by repeating Stage 1 with each dataset removed in turn and rechecking each named candidate.

### Cell culture, viability and Western blotting

In vitro experiments used two epithelial-derived HGSOC cell line models, SKOV-3 and OVCAR-3 (Axis Bioservices Ltd, Coleraine, UK), the latter with a more aggressive phenotype. Viability was measured with the RealTime-Glo MT Cell Viability Assay (Promega) after transfection with HiPerfect (Qiagen) across a range of miRNA concentrations, reading luminescence at 24 h intervals to 72 h and normalising to untreated controls. For protein analysis, cells were treated with 40 or 60 nM hsa-miR-28-5p mimic for 48 h and total protein was separated by SDS-PAGE and immunoblotted for pAKT, CDK2, p53 and GAPDH, with densitometry normalised to GAPDH.

### Software and statistical analysis

All analyses were performed in R using the packages multiMiR, clusterProfiler, org.Hs.eg.db, survival, dplyr and ggplot2. Benjamini–Hochberg adjustment was used throughout unless stated otherwise, and adjusted P < 0.05 was taken as significant.

## Supporting information

Supplementary Results and Methods

## Code and data availability

Code is available at https://github.com/RBGOLab/mirnaTherapeutics (archived at Zenodo, DOI: 10.5281/zenodo.24683922). Processed data and input snapshots are available at Zenodo (DOI: 10.5281/zenodo.24683148). The COSMIC Cancer Gene Census is available from https://cancer.sanger.ac.uk/census under its own licence.

## Author contributions

Luke J. Golby (Formal analysis, Methodology, Investigation, Writing - original draft, Writing - review & editing) Kadie Edwards (Formal analysis, Methodology, Investigation, Writing - original draft, Writing - review & editing) David W. James (Methodology) Fereshteh Izadi (Methodology) Jordan Turney (Methodology) Louis Rees (Formal analysis, Writing – Original draft) Gianmarco Melone (Formal analysis, Methodology) R. Steve Conlan (Supervision, Writing – original draft) Deyarina Gonzalez (Writing – review and editing, Supervision) Lewis Francis (Conceptualisation, Writing – original draft, Writing – review and editing, Supervision) Matthew Hitchings (Conceptualisation, Methodology, Writing – review and editing, Supervision)

## Conflicts of interest

The authors declare no conflict of interest.

## Funding

This work was supported by UKRI Centre for Doctoral Training in Artificial Intelligence, Machine Learning & Advanced Computing (EPSRC grant EP/S023992/1 for LG), Swansea University CIC (Internal call for KE), MRC gap fund (MR/Z503927/1 for KE), Swansea Universiry SUPRES scholarship in partnership with Houston Methodist Hospital (For GM).

## Notes

https://github.com/RBGOLab/mirnaTherapeutics

### Competing Interest Statement

The authors have declared no competing interest.

