## Supplementary Figure 15 for "An *in-silico* pipeline for miRNA therapeutic identification, ranking and functional assessment in solid tumour cancers"

### hsa-miR-145-5p

Colorectal cancer | Targeted genes highlighted

### miR-145-5p | Bladder cancer (hsa05219)

targeted (Stage 3, colorectal-context validated targets): 10 on map / 10 in pathway gene set | p.adj = 6.2e-09

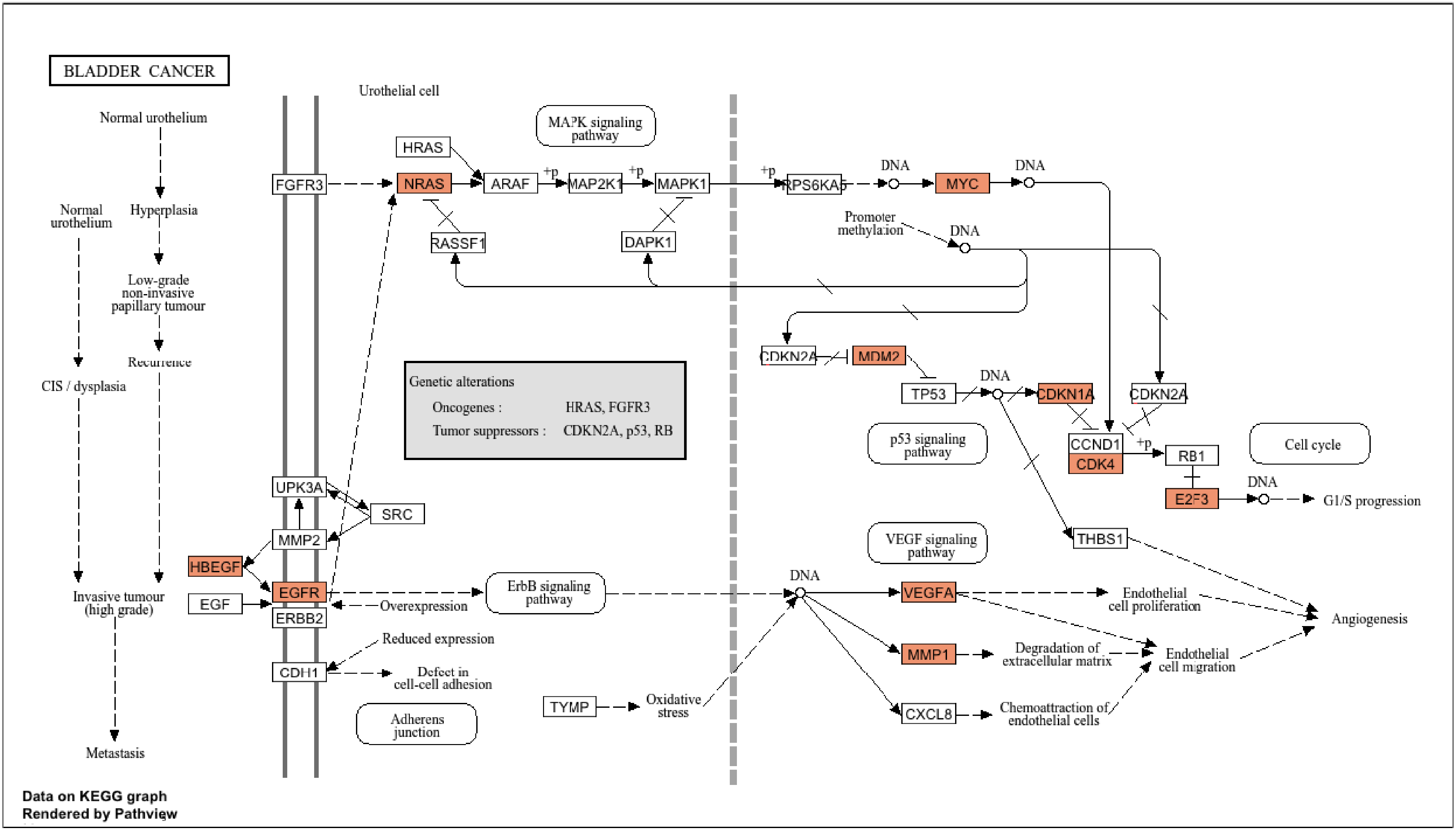

### miR-145-5p | MicroRNAs in cancer (hsa05206)

targeted (Stage 3, colorectal-context validated targets): 20 on map / 20 in pathway gene set | p.adj = 5.2e-08

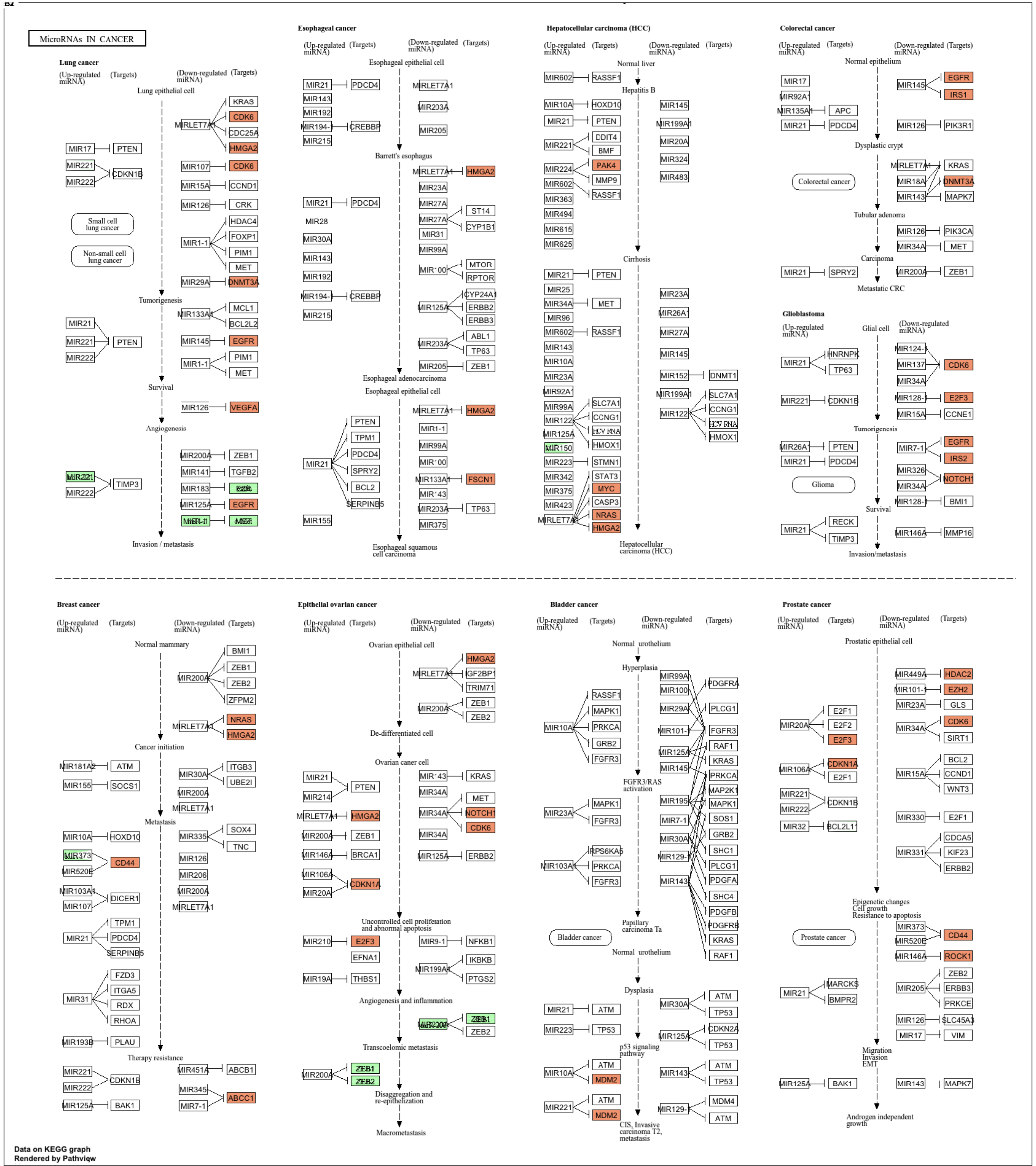

### miR-145-5p | Hepatocellular carcinoma (hsa05225)

targeted (Stage 3, colorectal-context validated targets): 15 on map / 15 in pathway gene set | p.adj = 5.2e-08

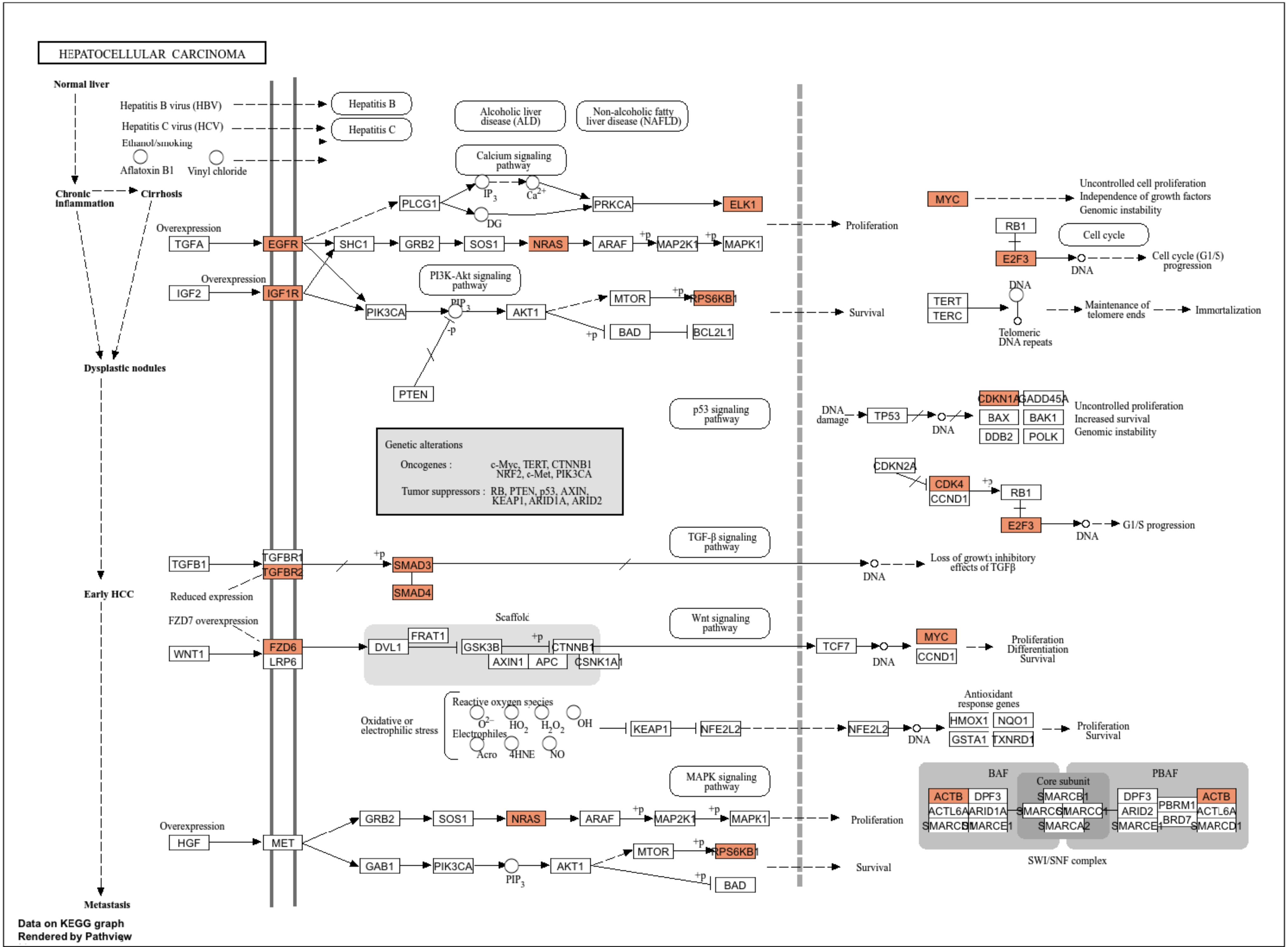

### miR-145-5p | Pancreatic cancer (hsa05212)

targeted (Stage 3, colorectal-context validated targets): 11 on map / 11 in pathway gene set | p.adj = 5.2e-08

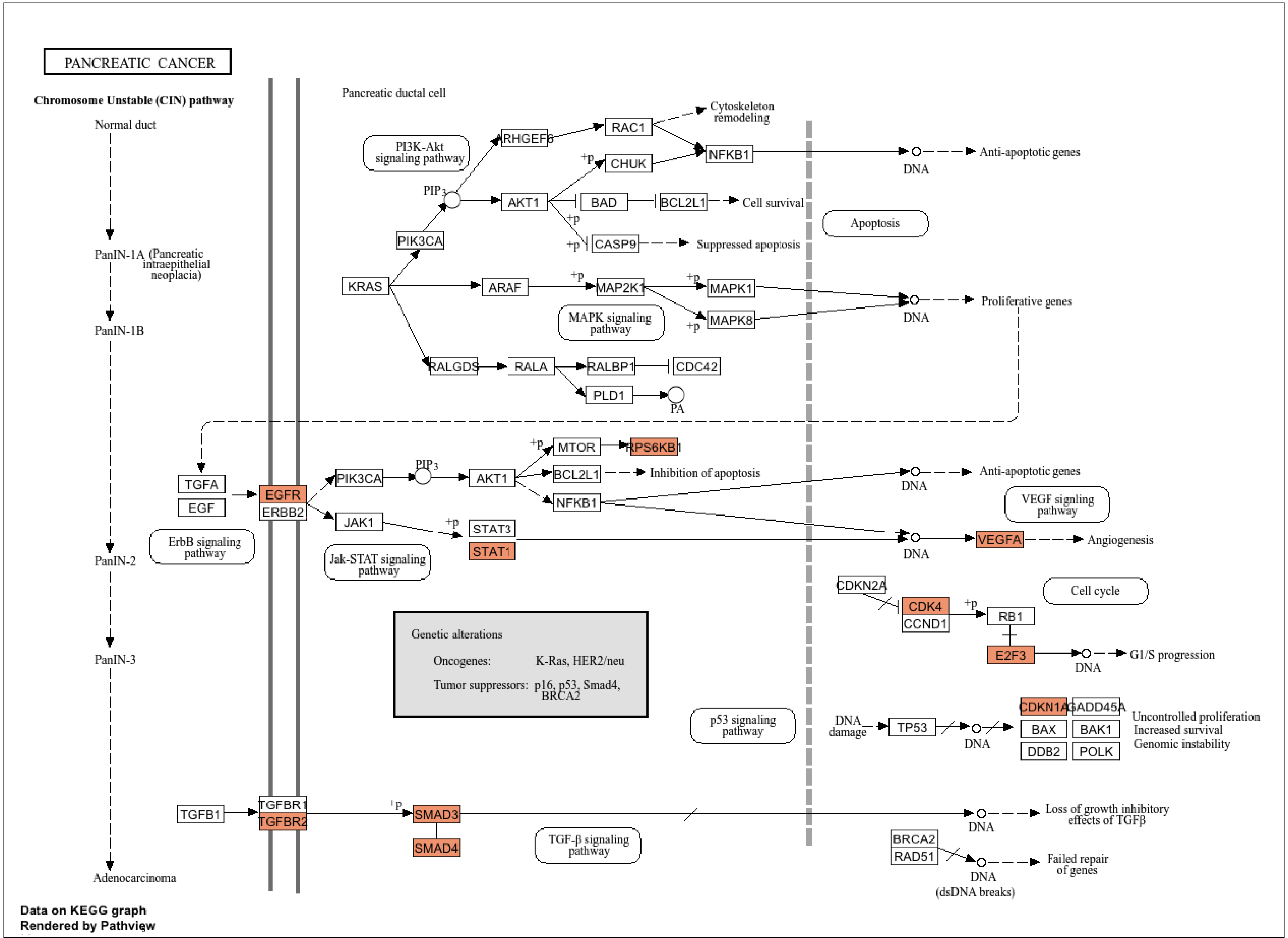

### miR-145-5p | Chronic myeloid leukemia (hsa05220)

targeted (Stage 3, colorectal-context validated targets): 11 on map / 11 in pathway gene set | p.adj = 5.2e-08

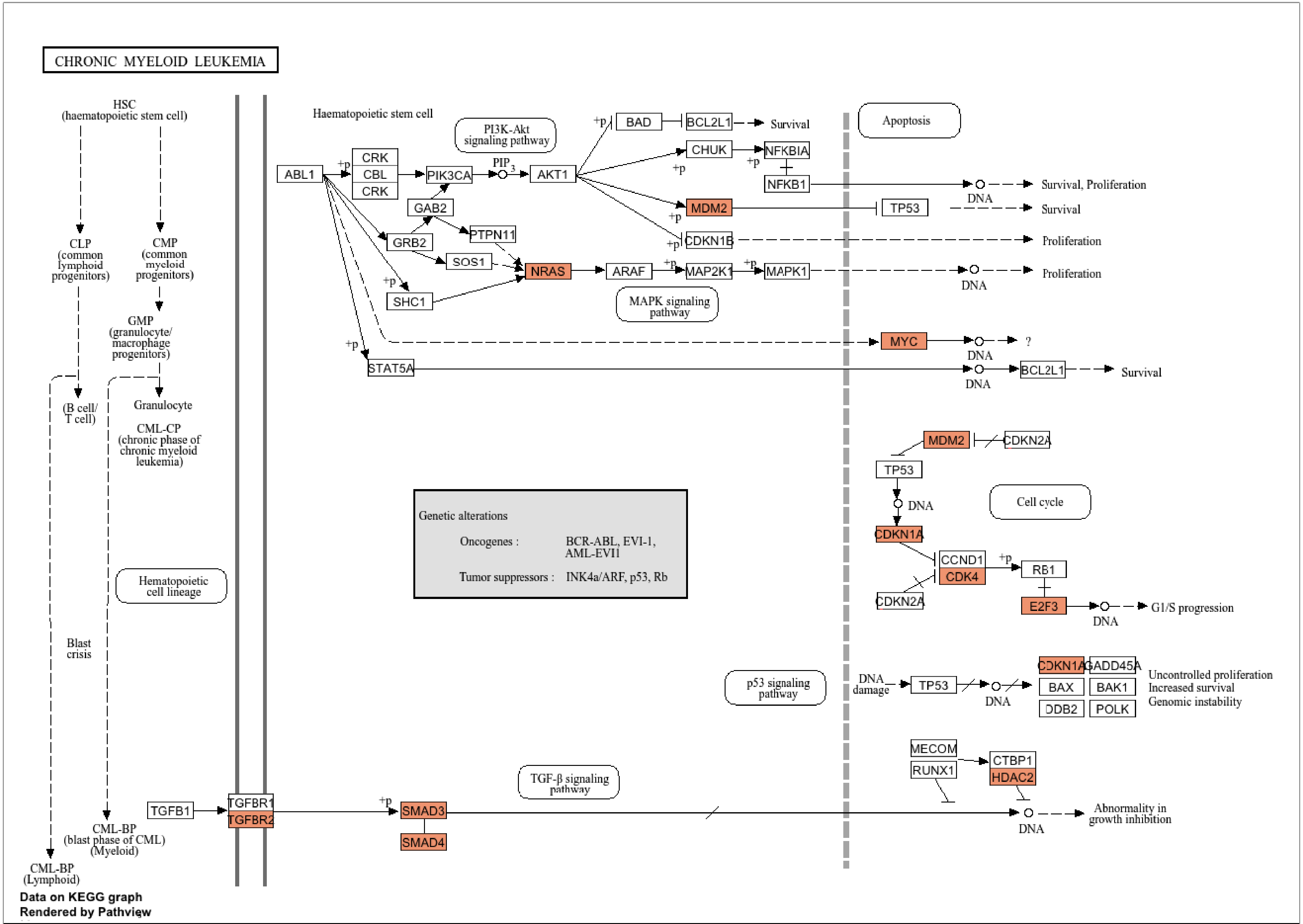

### miR-145-5p | Endocrine resistance (hsa01522)

targeted (Stage 3, colorectal-context validated targets): 12 on map / 12 in pathway gene set | p.adj = 5.2e-08

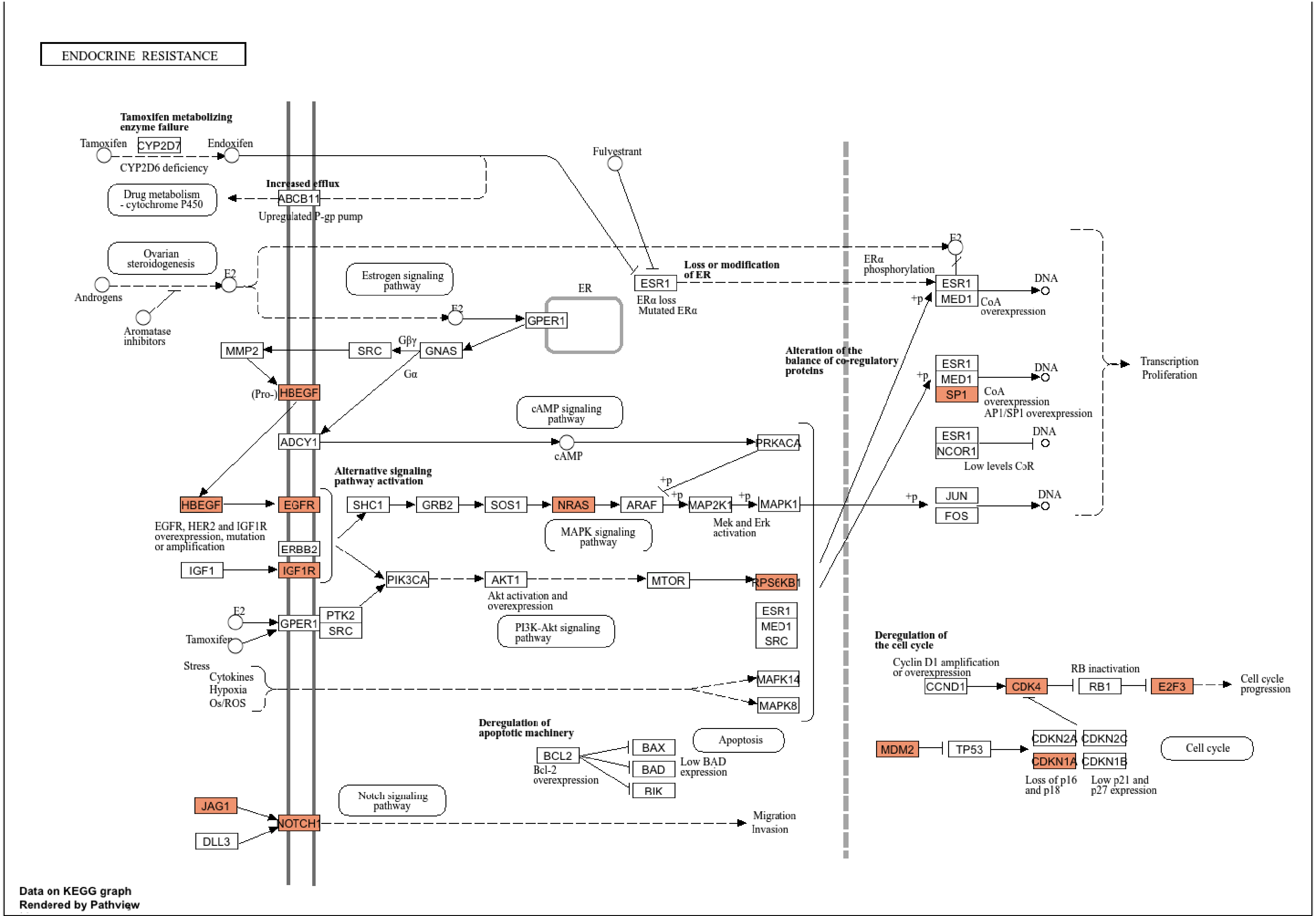

### miR-145-5p | Proteoglycans in cancer (hsa05205)

targeted (Stage 3, colorectal-context validated targets): 16 on map / 16 in pathway gene set | p.adj = 5.2e-08

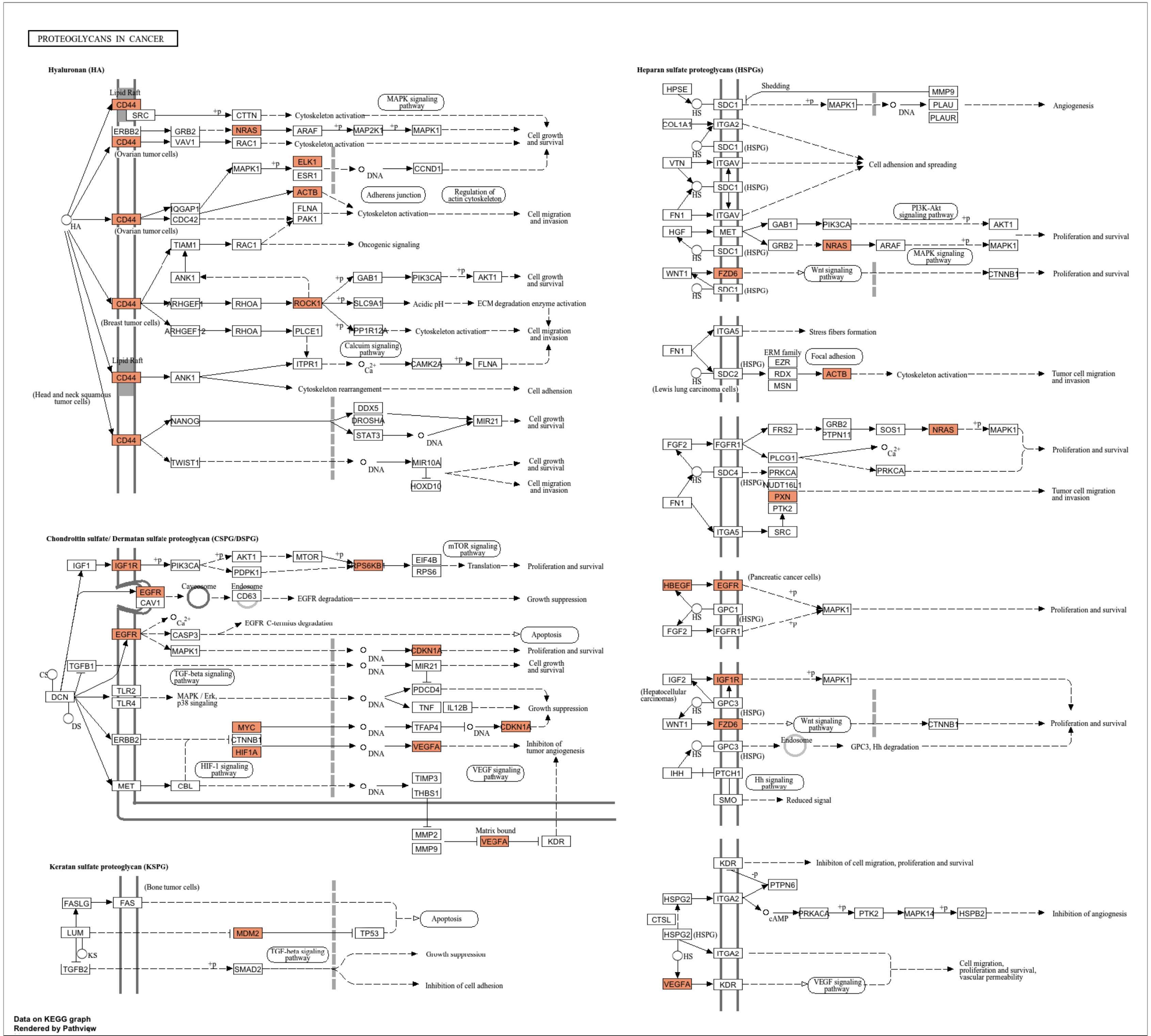

### miR-145-5p | Breast cancer (hsa05224)

targeted (Stage 3, colorectal-context validated targets): 13 on map / 13 in pathway gene set | p.adj = 4.5e-07

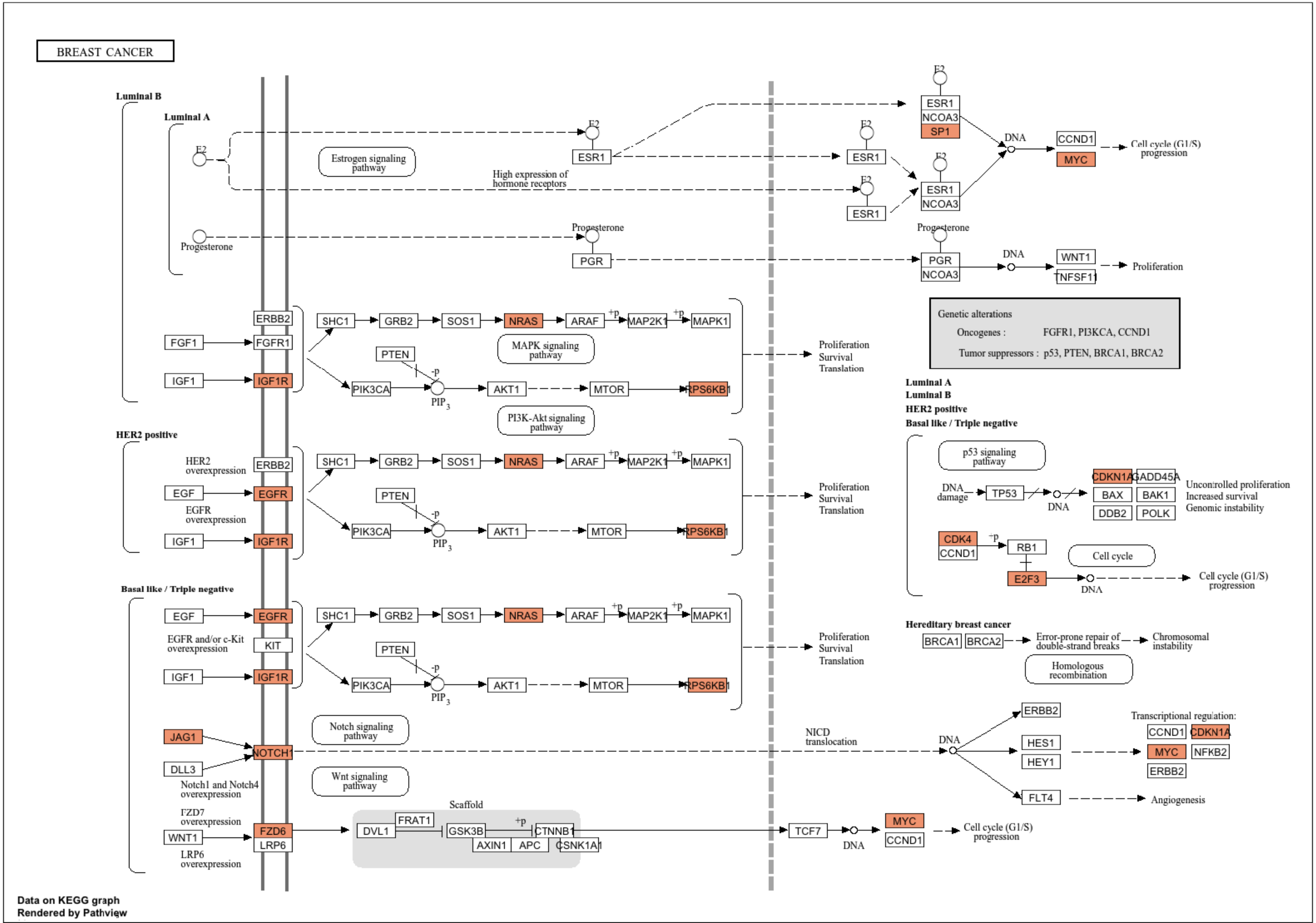

### miR-145-5p | Cellular senescence (hsa04218)

targeted (Stage 3, colorectal-context validated targets): 13 on map / 13 in pathway gene set | p.adj = 8.1e-07

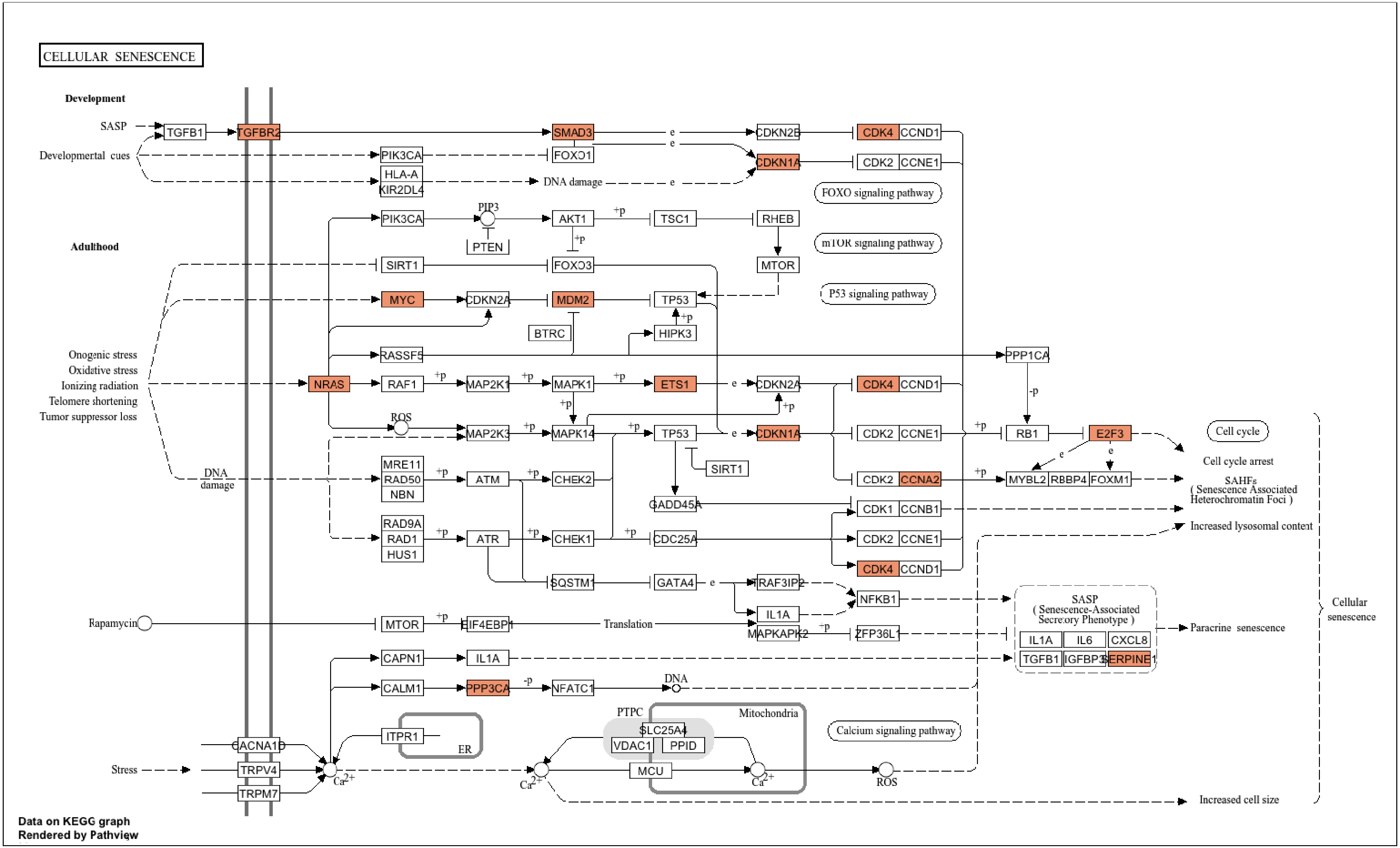

### miR-145-5p | Human T-cell leukemia virus 1 infection (hsa05166)

targeted (Stage 3, colorectal-context validated targets): 15 on map / 15 in pathway gene set | p.adj = 1e-06

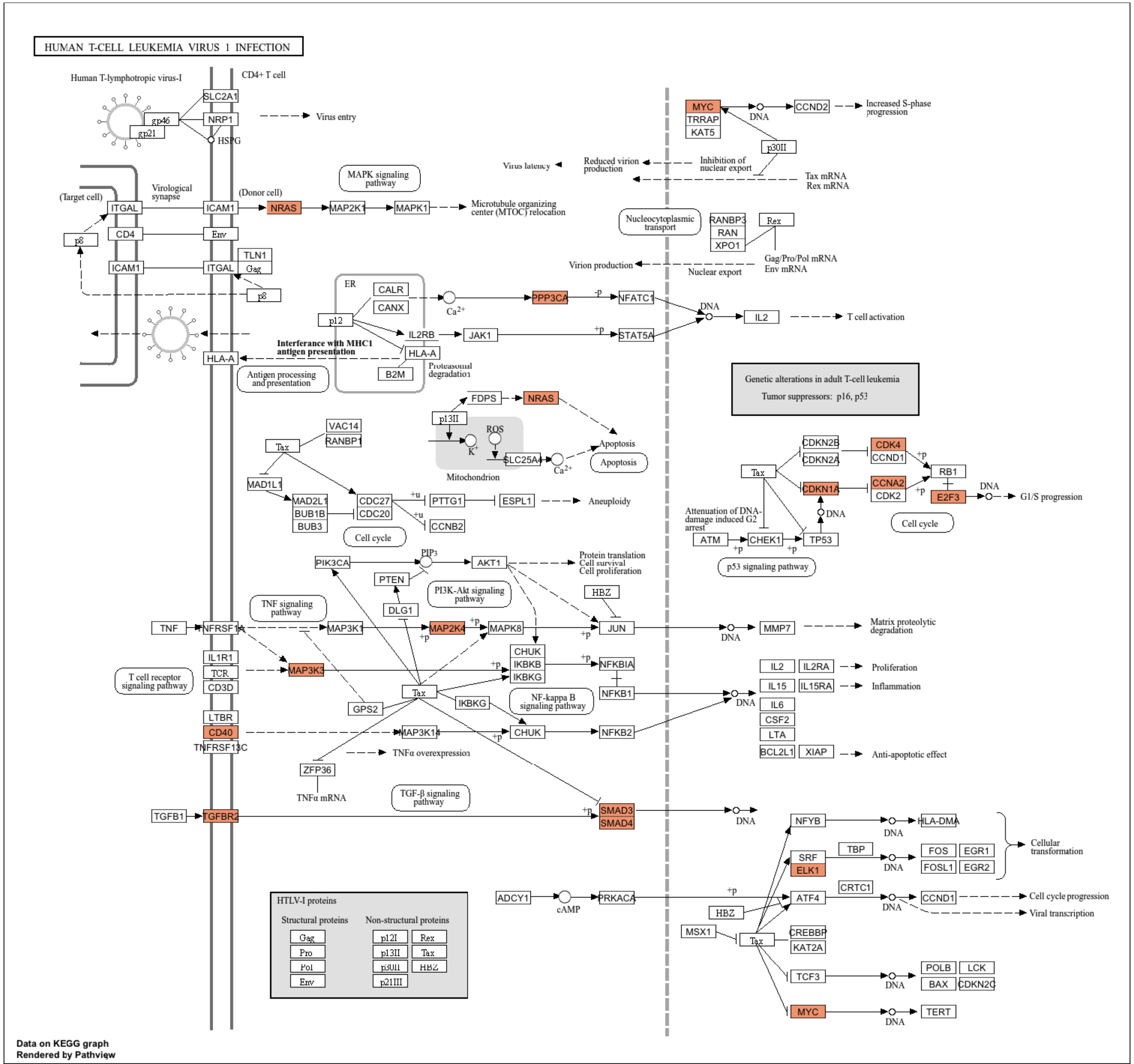

### hsa-miR-139-5p

Colorectal cancer | Targeted genes highlighted

### miR-139-5p | Breast cancer (hsa05224)

targeted (Stage 3, colorectal-context validated targets): 9 on map / 9 in pathway gene set | p.adj = 1.9e-06

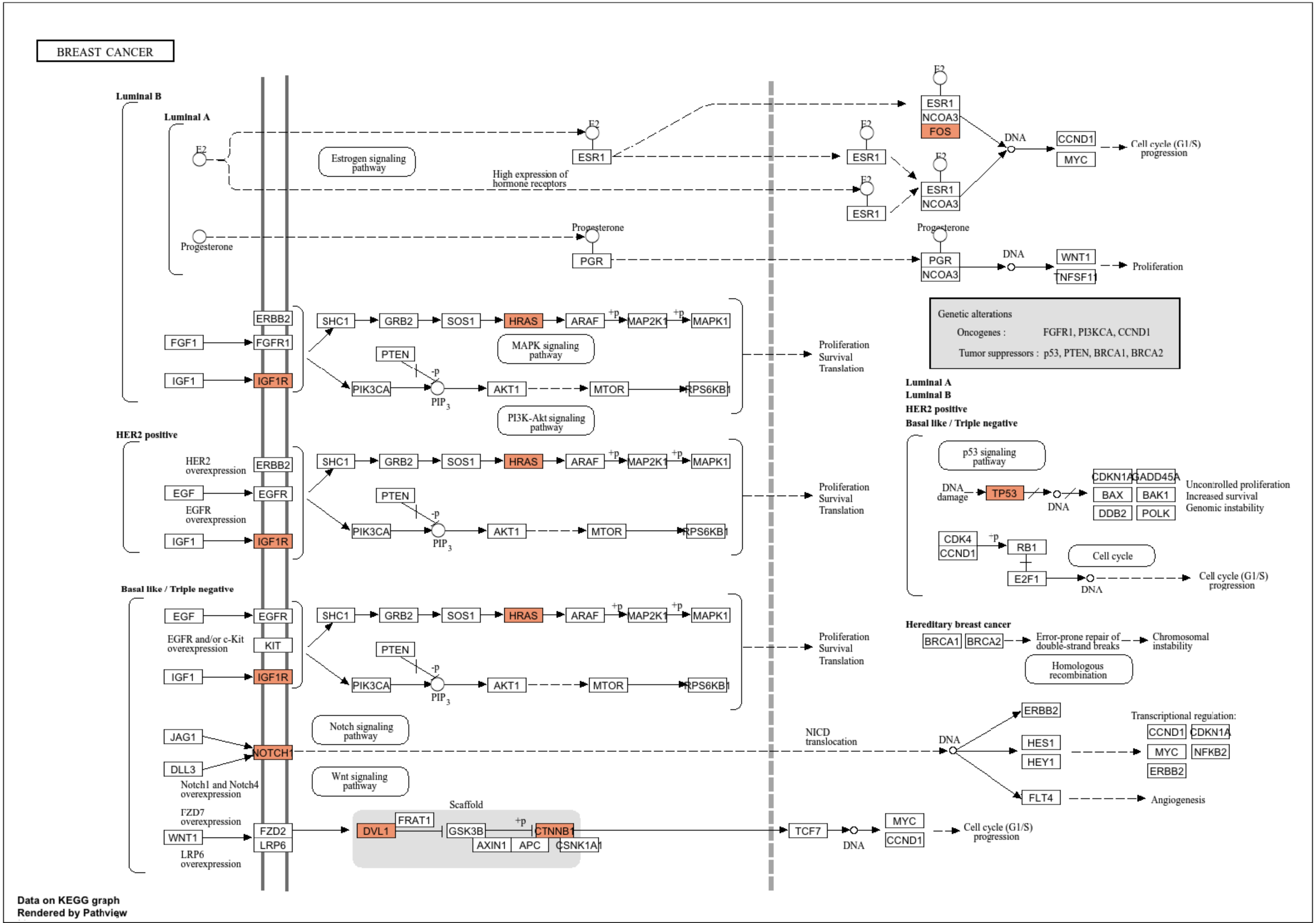

### miR-139-5p | Prostate cancer (hsa05215)

targeted (Stage 3, colorectal-context validated targets): 8 on map / 8 in pathway gene set | p.adj = 1.9e-06

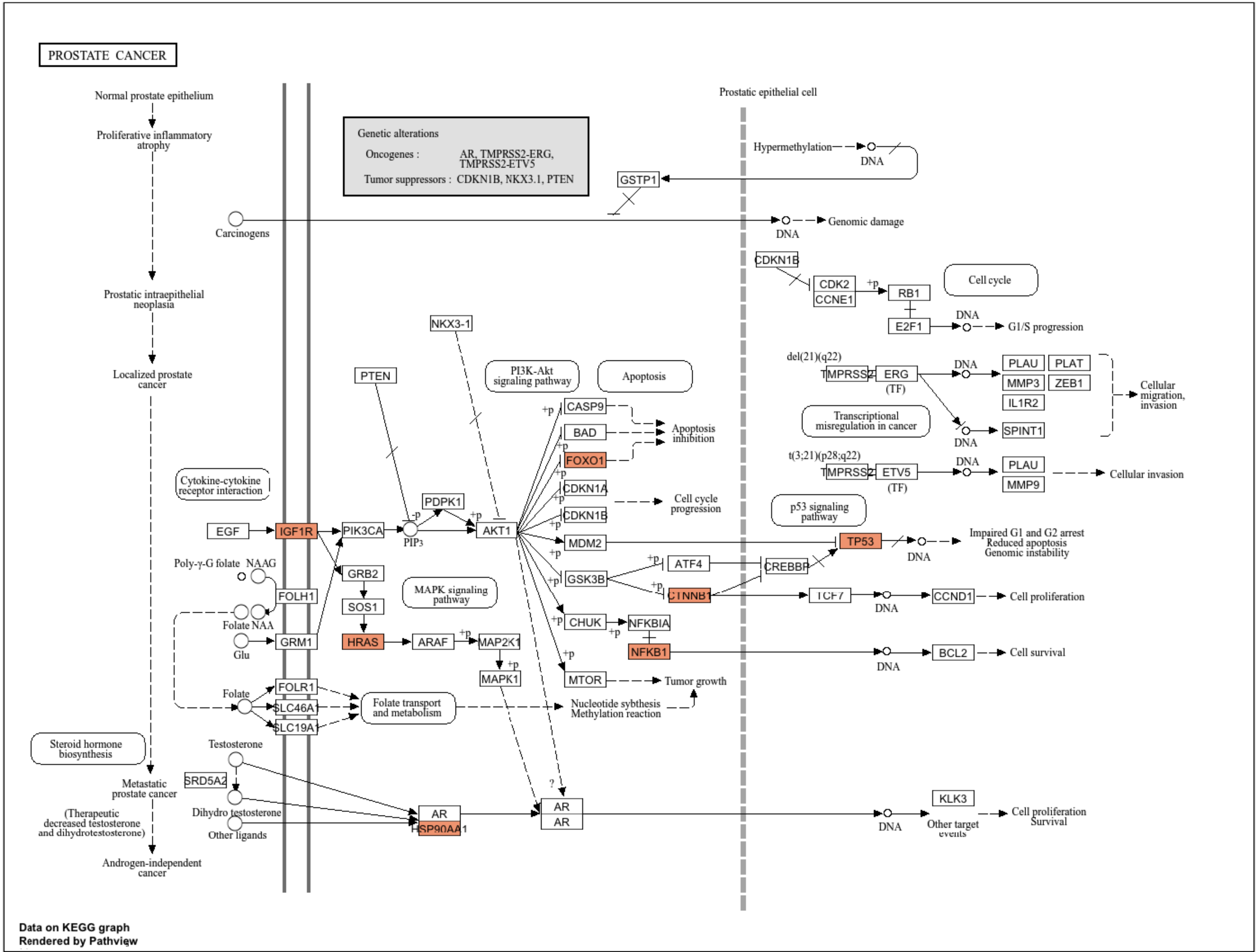

### miR-139-5p | Colorectal cancer (hsa05210)

targeted (Stage 3, colorectal-context validated targets): 7 on map / 7 in pathway gene set | p.adj = 6.8e-06

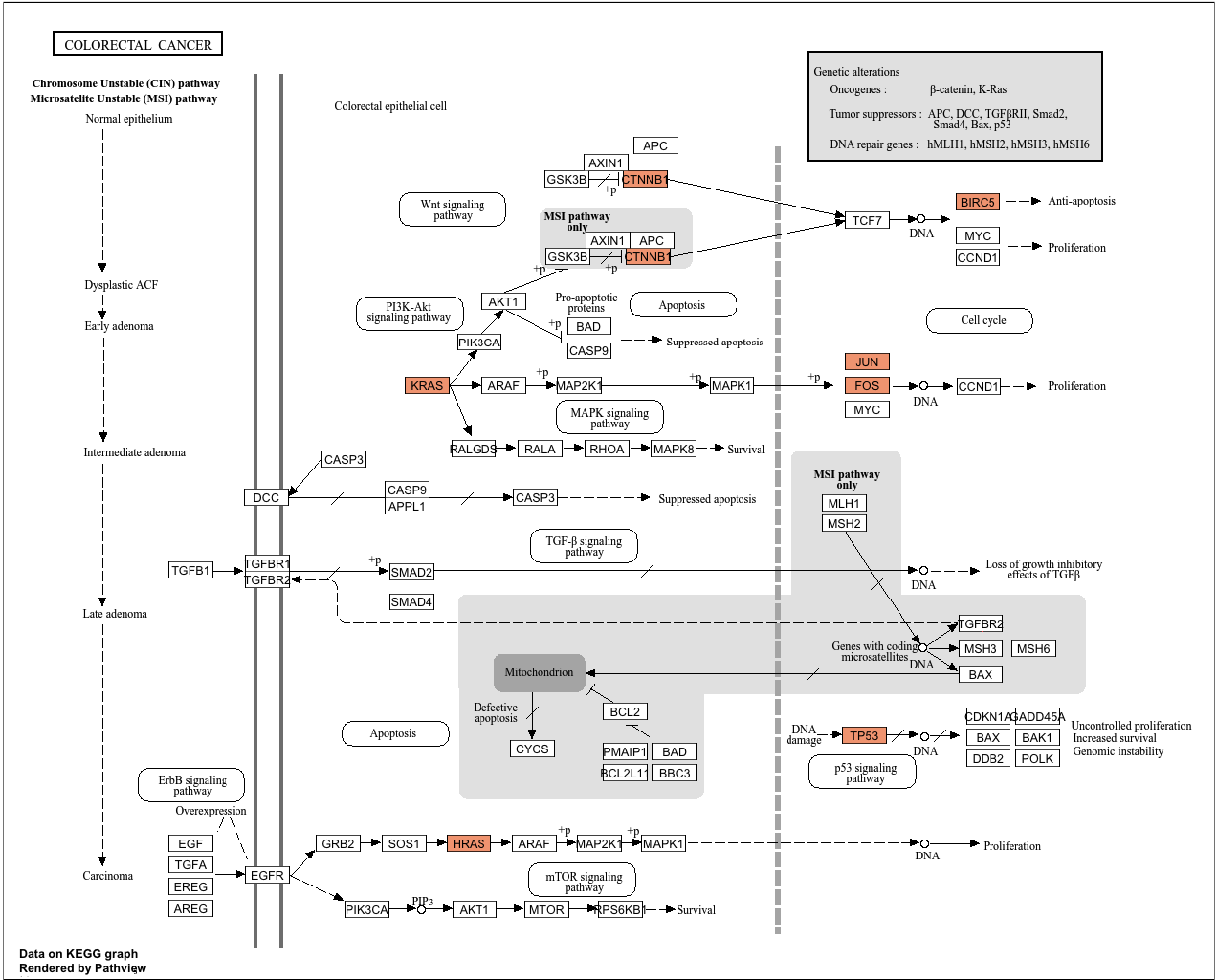

### miR-139-5p | Apoptosis (hsa04210)

targeted (Stage 3, colorectal-context validated targets): 8 on map / 8 in pathway gene set | p.adj = 7.5e-06

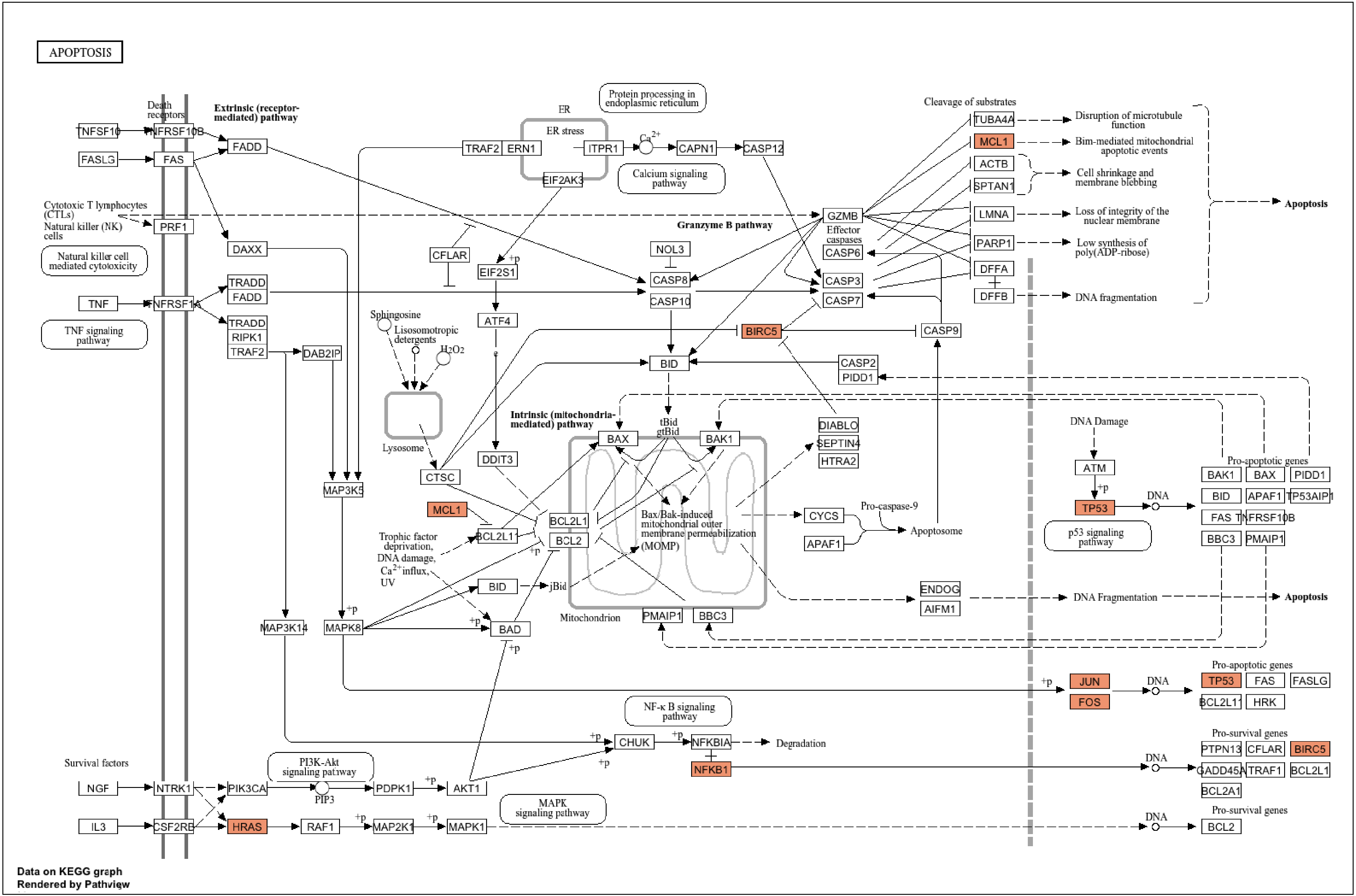

### miR-139-5p | Endocrine resistance (hsa01522)

targeted (Stage 3, colorectal-context validated targets): 7 on map / 7 in pathway gene set | p.adj = 1e-05

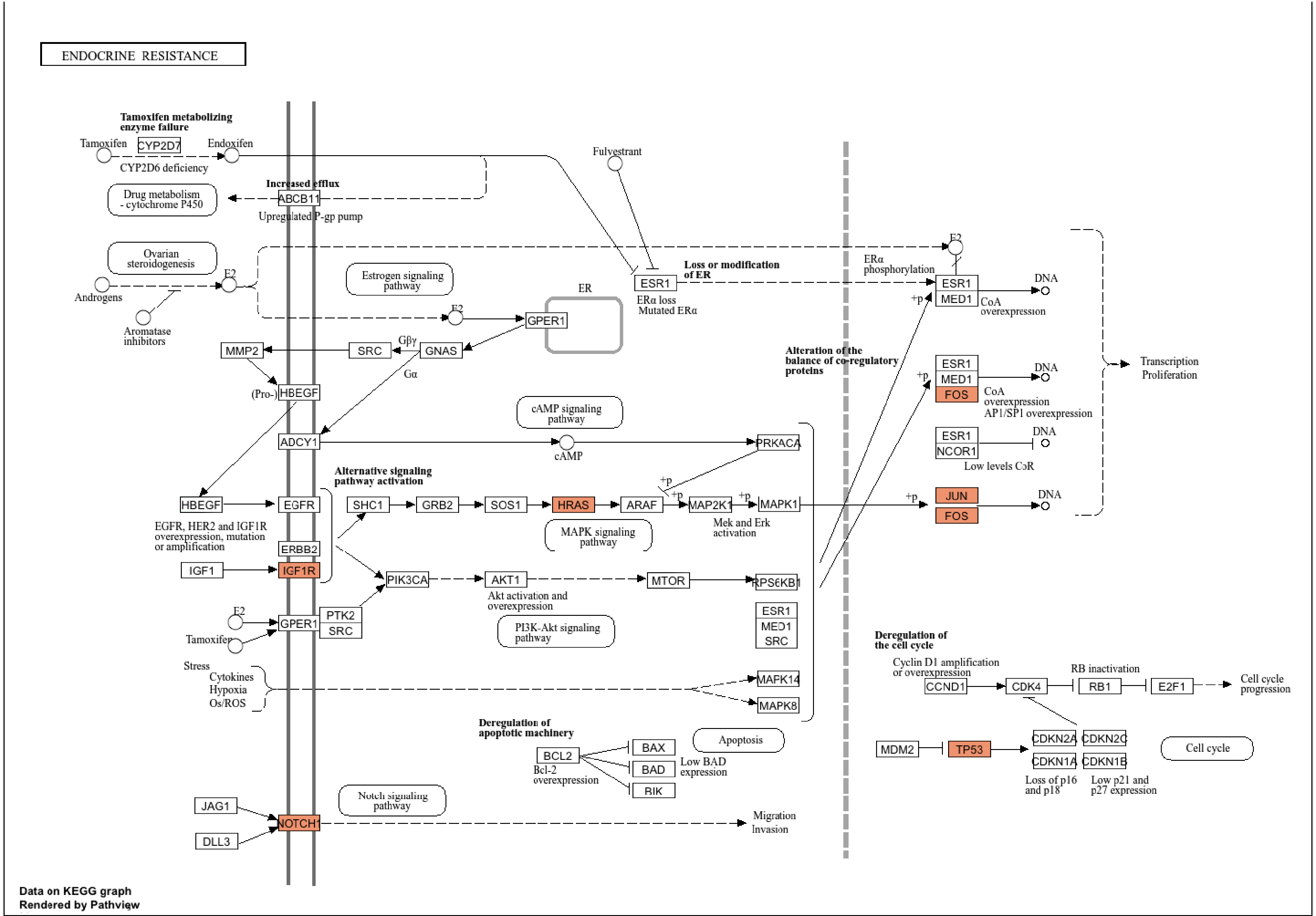

### miR-139-5p | Hepatocellular carcinoma (hsa05225)

targeted (Stage 3, colorectal-context validated targets): 8 on map / 8 in pathway gene set | p.adj = 2.5e-05

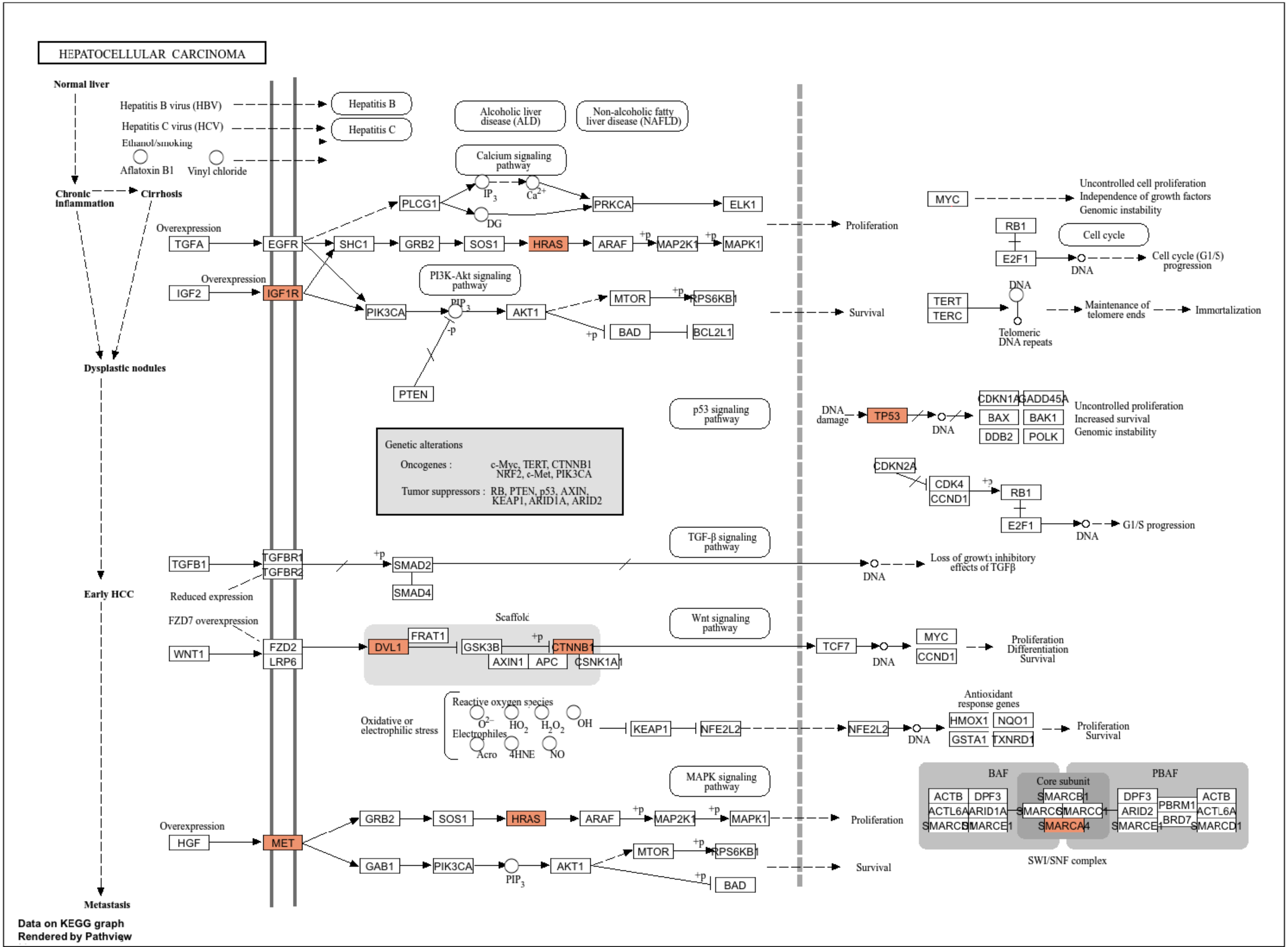

### miR-139-5p | Sphingolipid signaling pathway (hsa04071)

targeted (Stage 3, colorectal-context validated targets): 7 on map / 7 in pathway gene set | p.adj = 3.5e-05

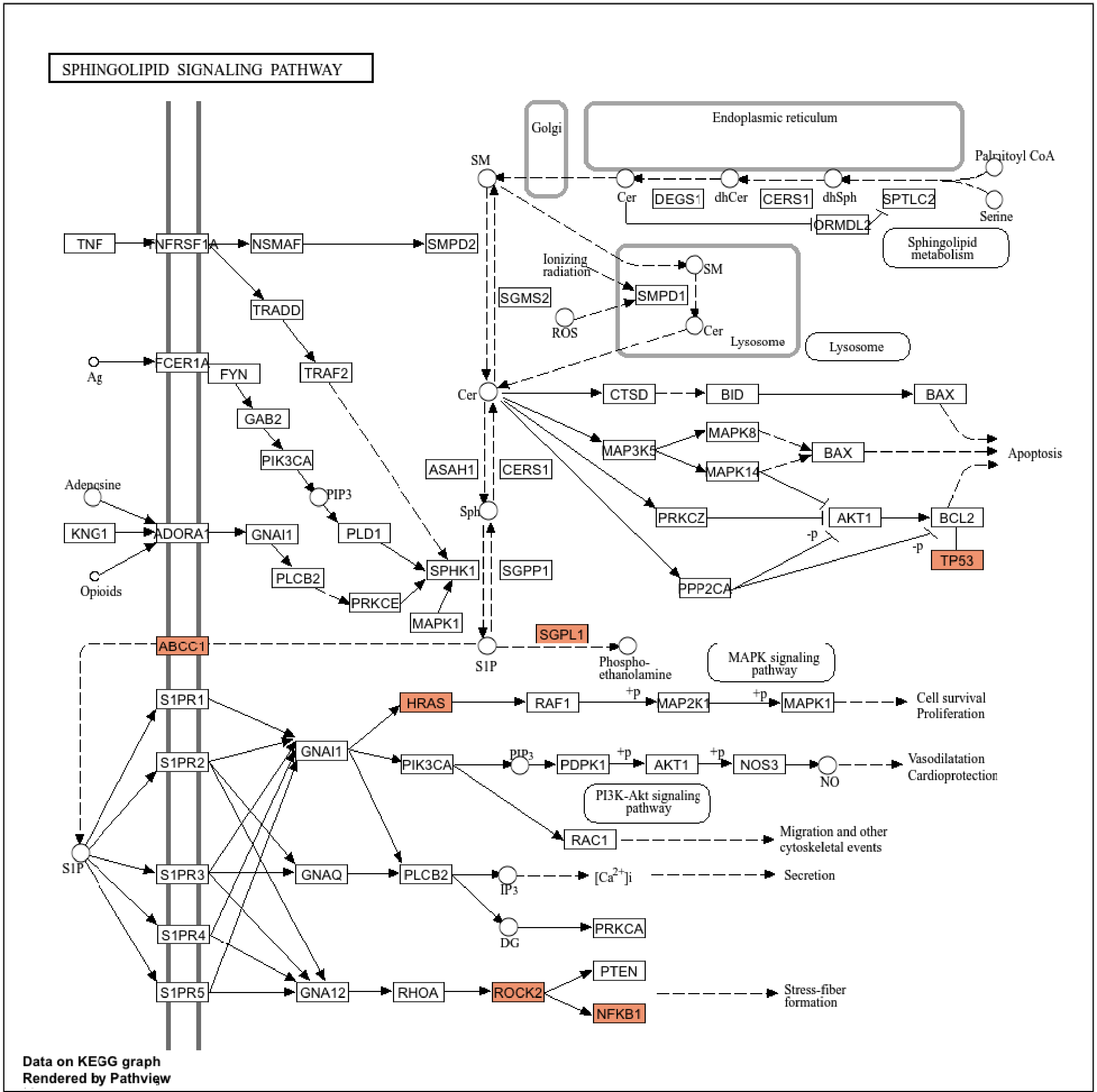

### miR-139-5p | Longevity regulating pathway (hsa04211)

targeted (Stage 3, colorectal-context validated targets): 6 on map / 6 in pathway gene set | p.adj = 6.8e-05

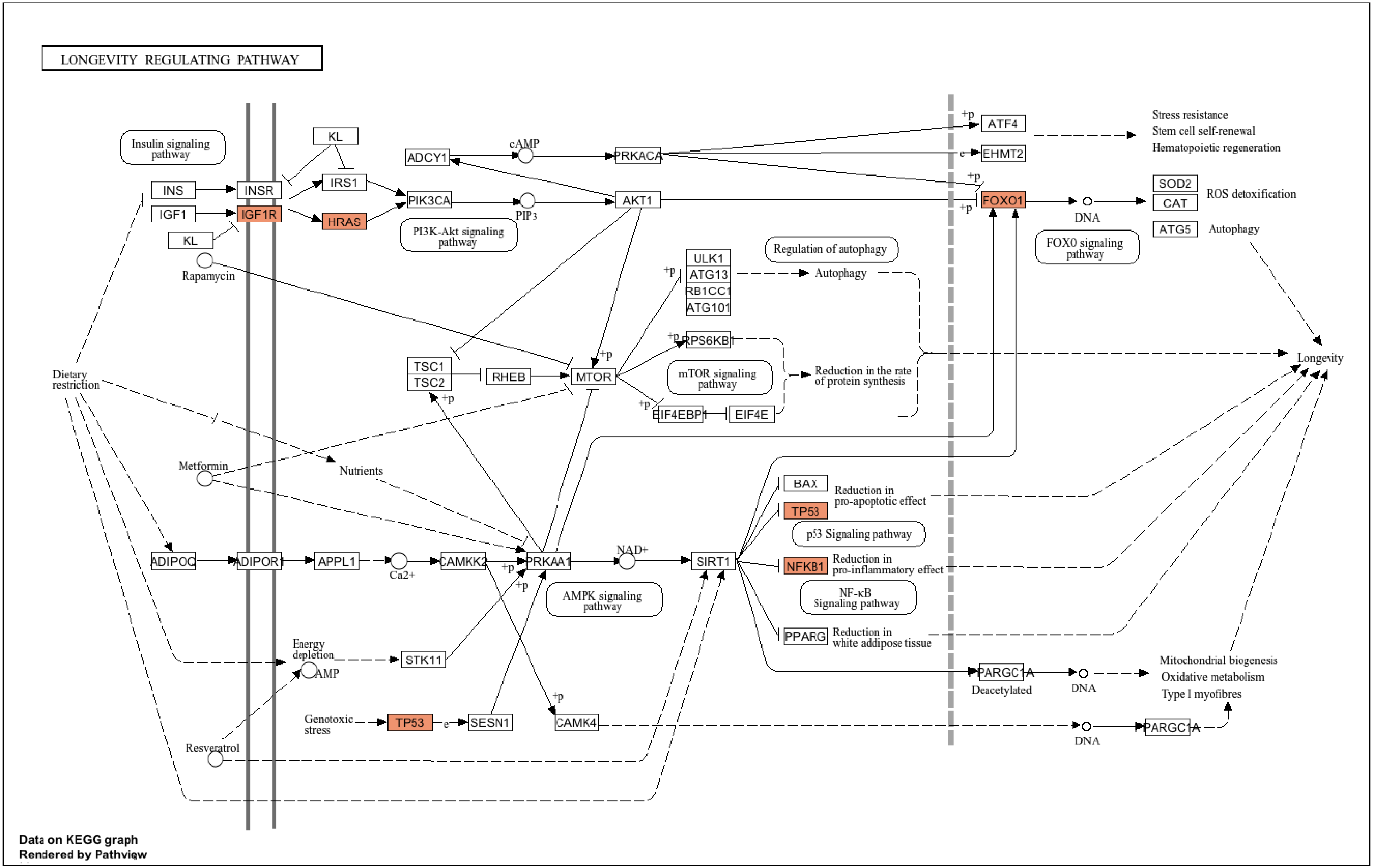

### miR-139-5p | Lipid and atherosclerosis (hsa05417)

targeted (Stage 3, colorectal-context validated targets): 8 on map / 8 in pathway gene set | p.adj = 9.3e-05

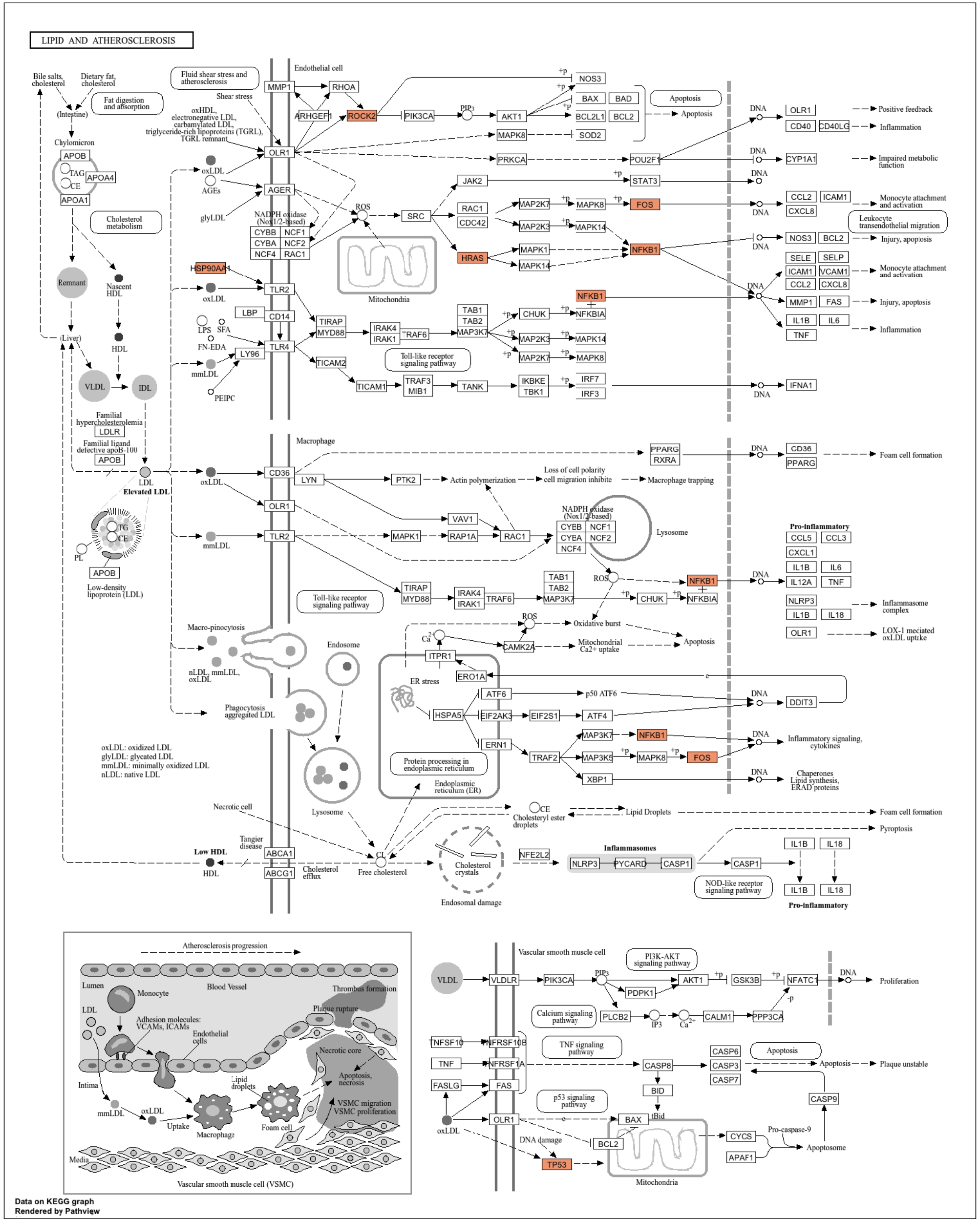

### miR-139-5p | Chemical carcinogenesis - receptor activation (hsa05207)

targeted (Stage 3, colorectal-context validated targets): 8 on map / 8 in pathway gene set | p.adj = 9.3e-05

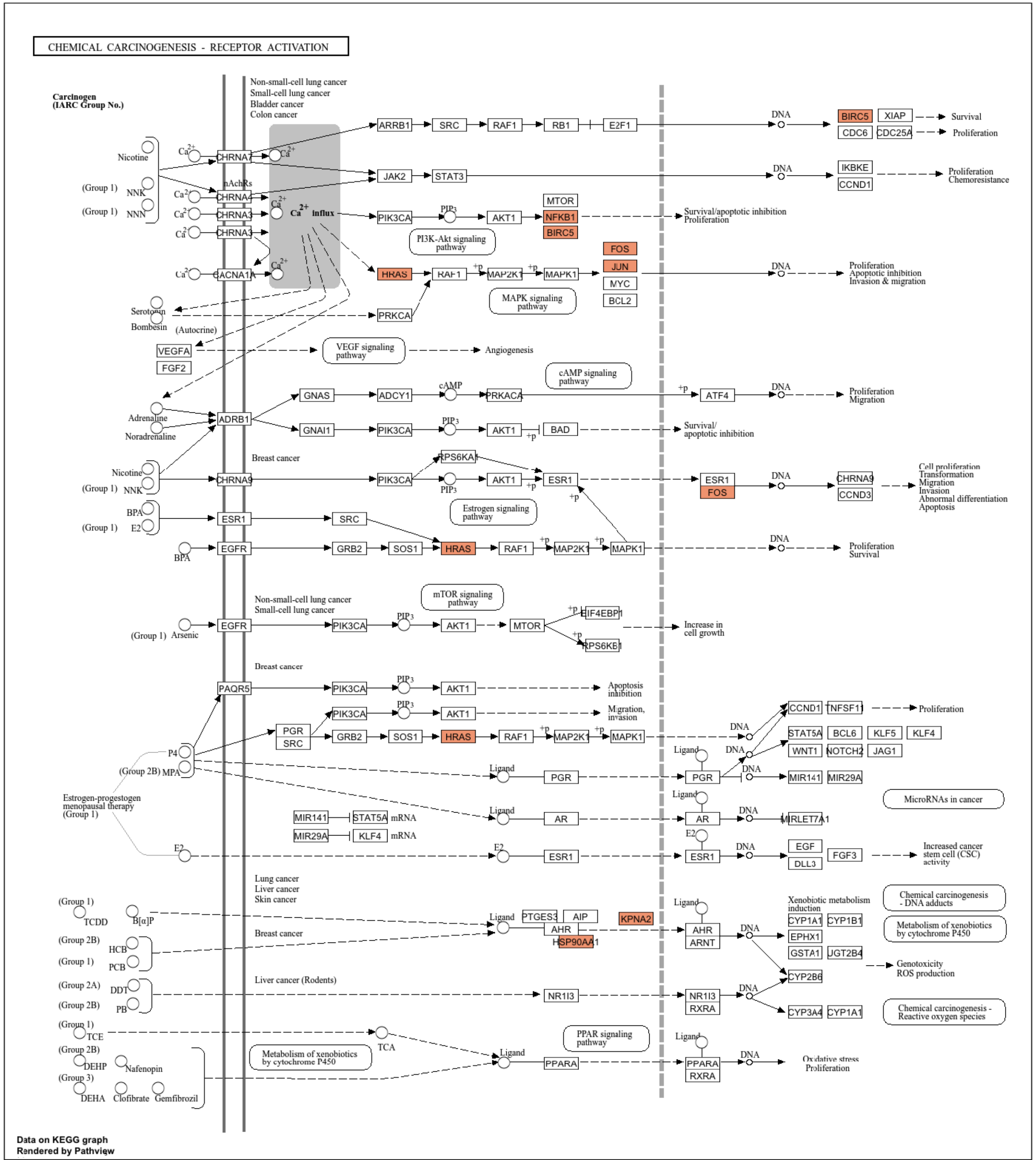

### hsa-miR-375

Colorectal cancer | Targeted genes highlighted

### miR-375 | HIF-1 signaling pathway (hsa04066)

targeted (Stage 3, colorectal-context validated targets): 12 on map / 12 in pathway gene set | p.adj = 0.00039

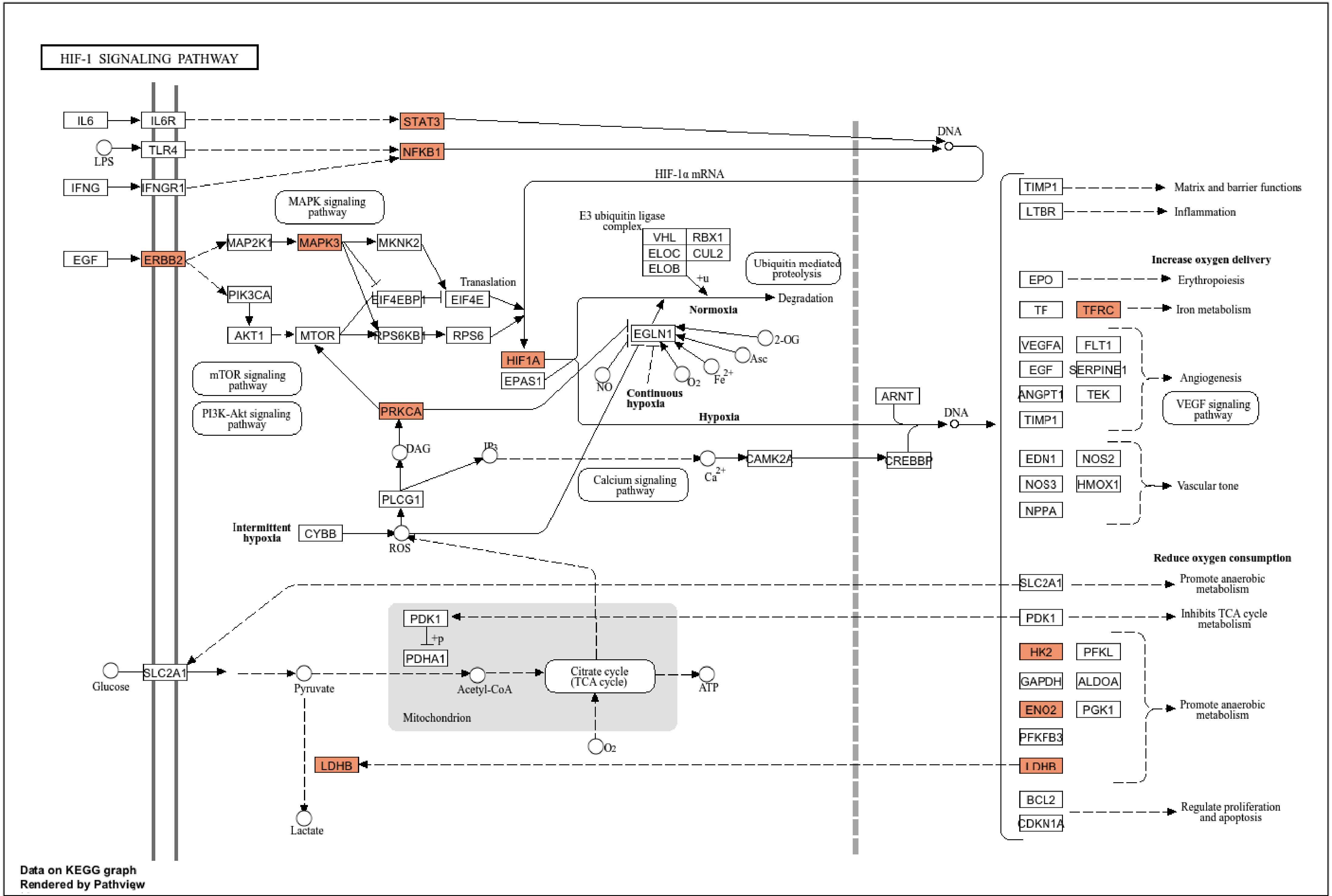

### miR-375 | Hepatitis C (hsa05160)

targeted (Stage 3, colorectal-context validated targets): 13 on map / 13 in pathway gene set | p.adj = 0.0014

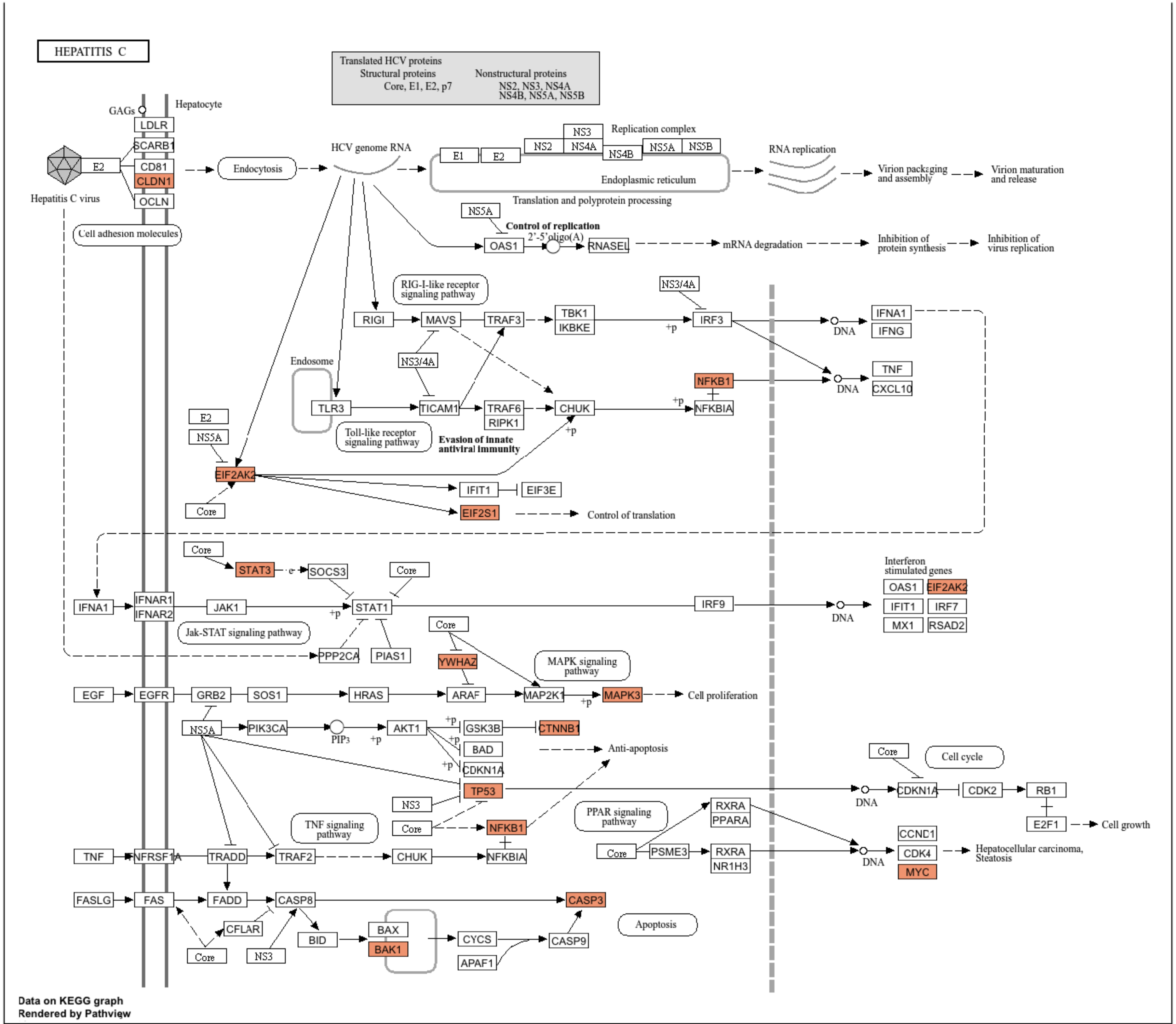

### miR-375 | Apoptosis (hsa04210)

targeted (Stage 3, colorectal-context validated targets): 12 on map / 12 in pathway gene set | p.adj = 0.0014

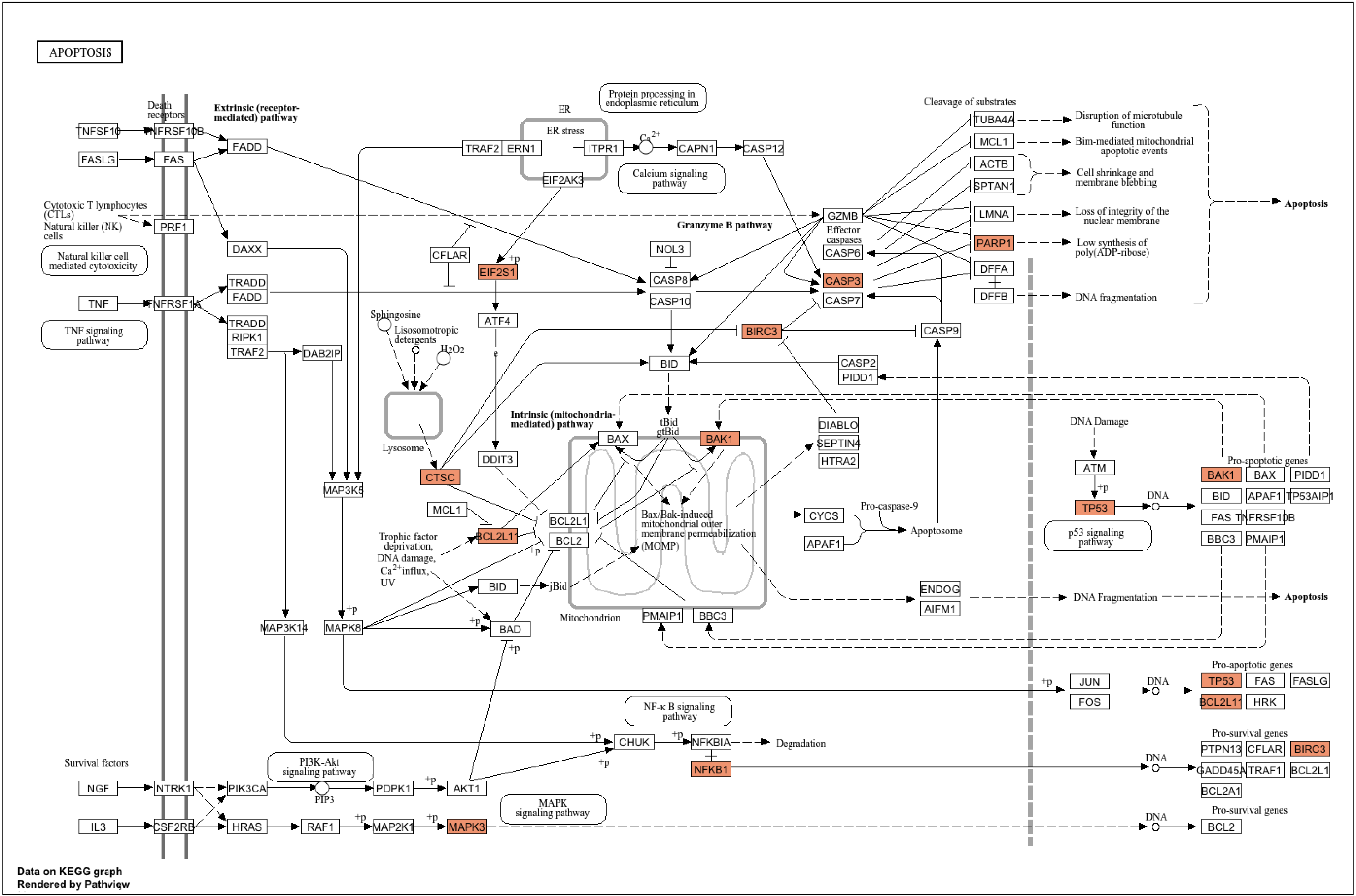

### miR-375 | Proteoglycans in cancer (hsa05205)

targeted (Stage 3, colorectal-context validated targets): 14 on map / 14 in pathway gene set | p.adj = 0.0026

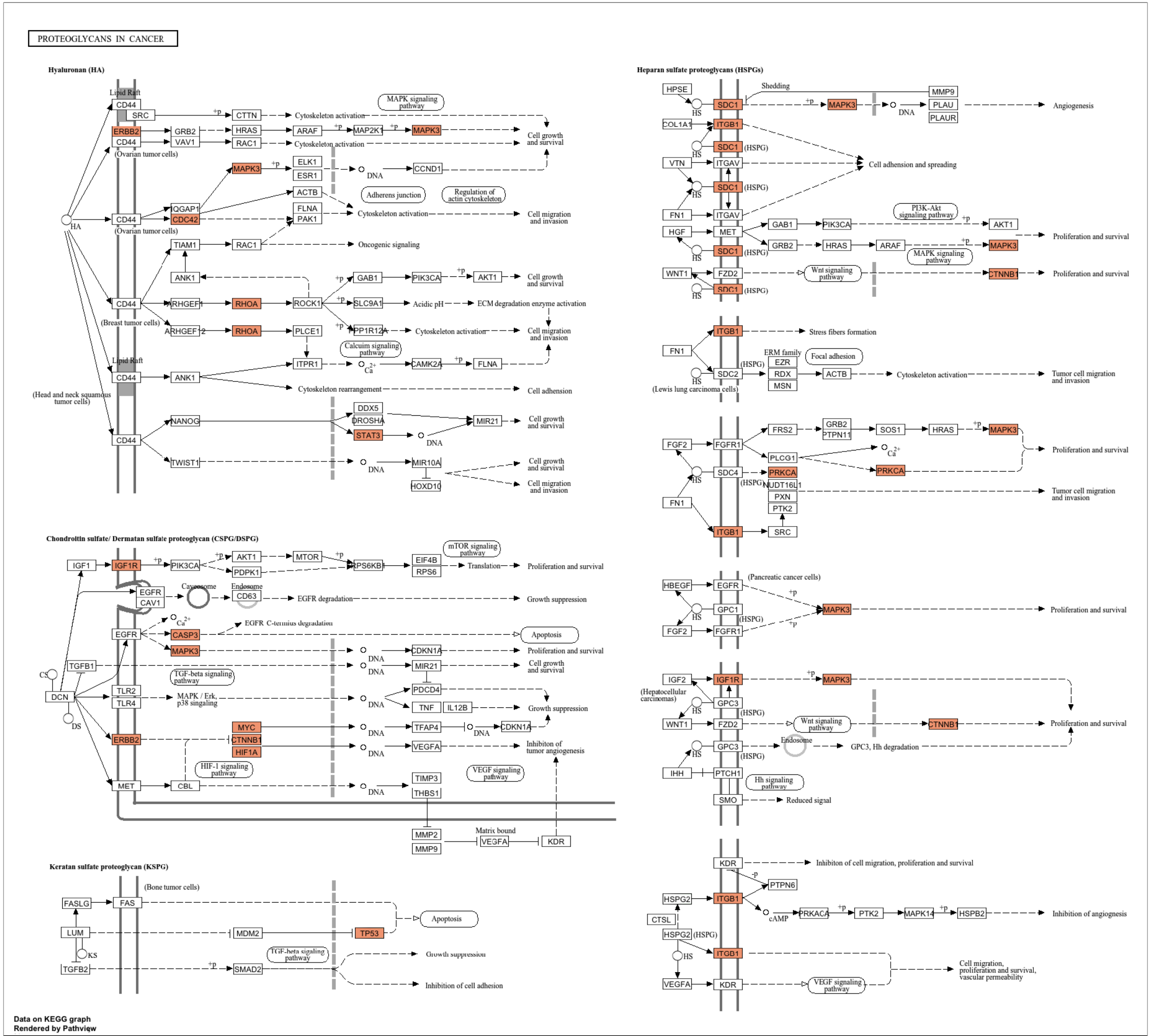

### miR-375 | Viral carcinogenesis (hsa05203)

targeted (Stage 3, colorectal-context validated targets): 14 on map / 14 in pathway gene set | p.adj = 0.0026

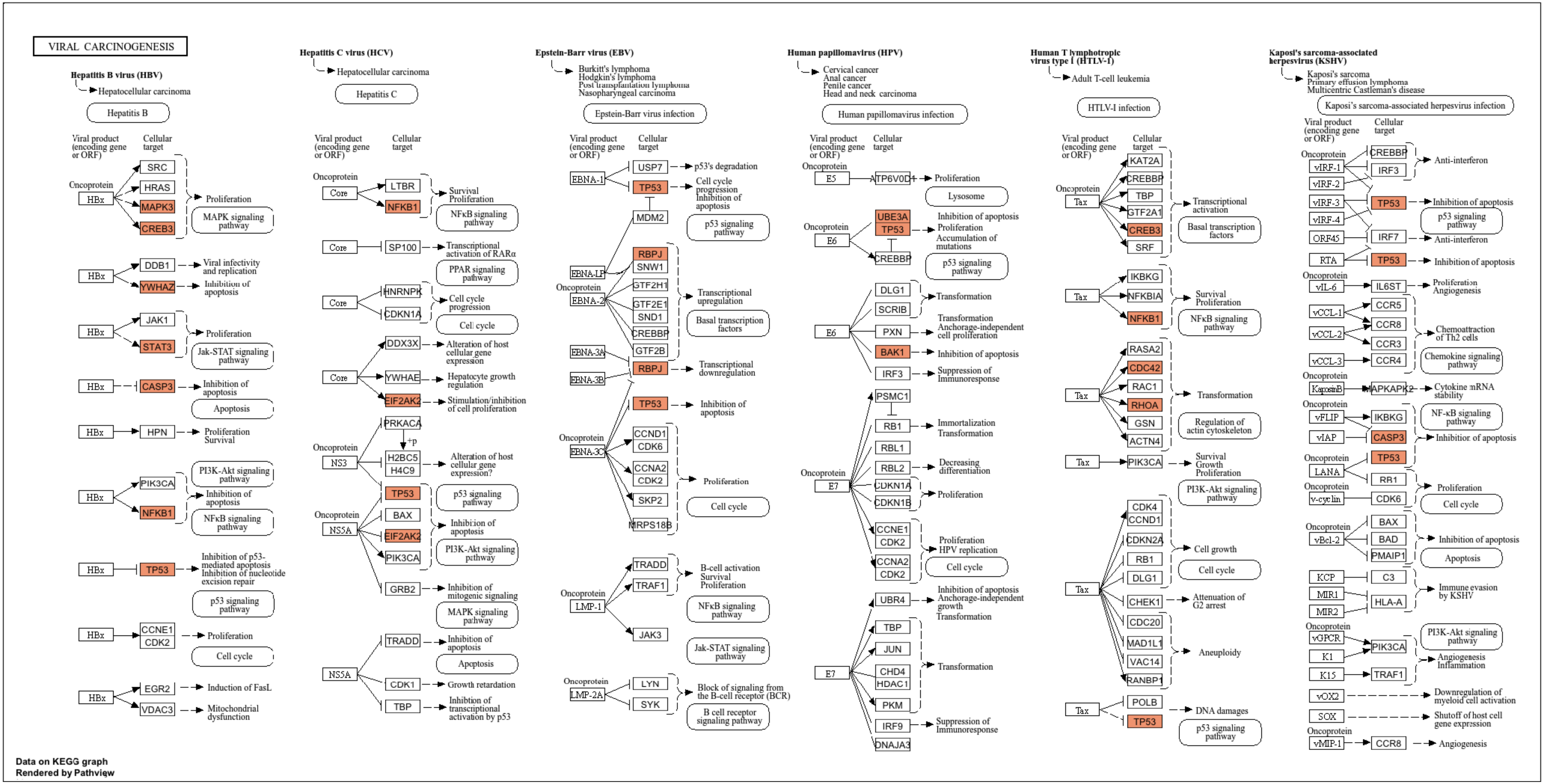

### miR-375 | Thyroid cancer (hsa05216)

targeted (Stage 3, colorectal-context validated targets): 6 on map / 6 in pathway gene set | p.adj = 0.003

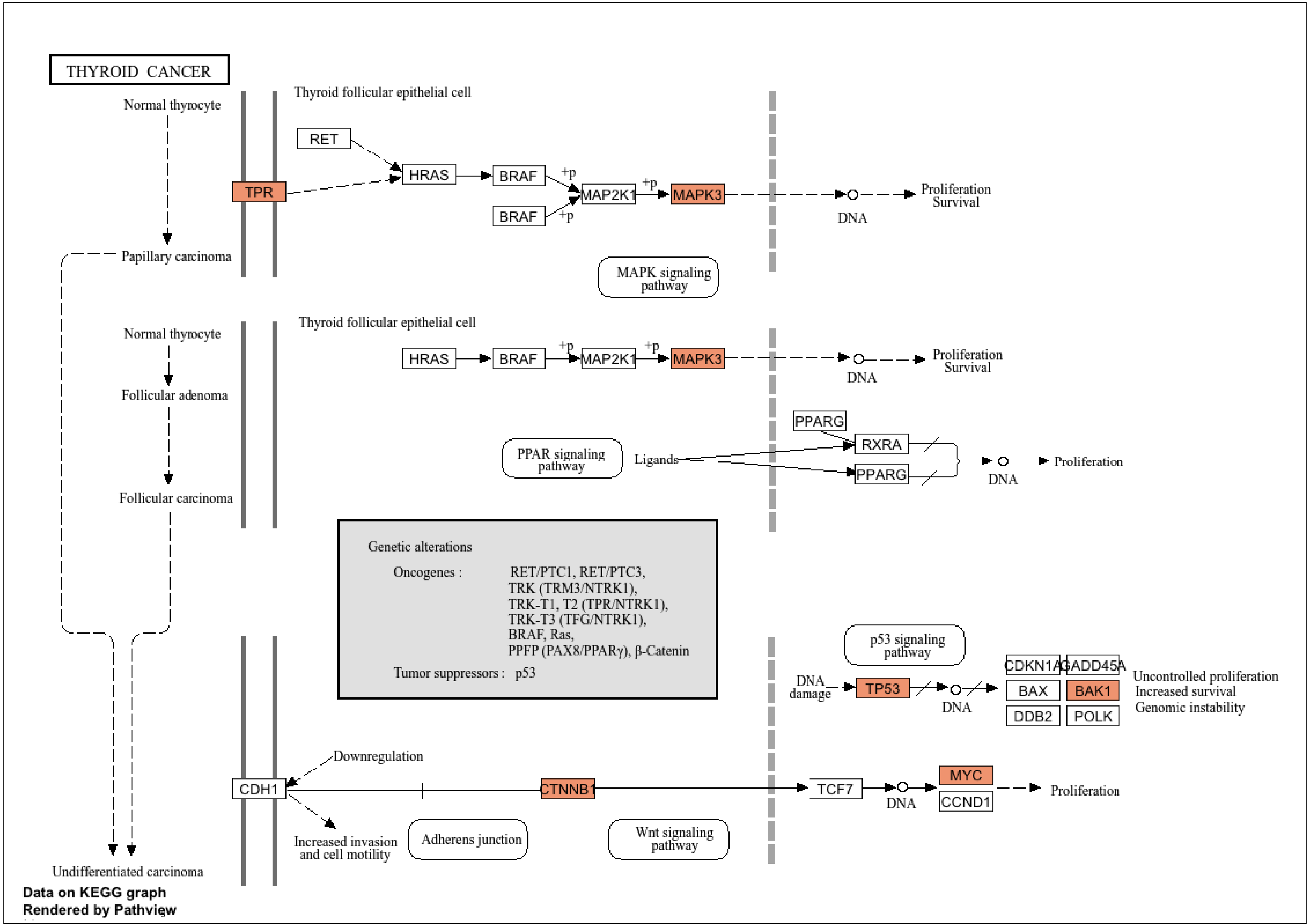

### miR-375 | Small cell lung cancer (hsa05222)

targeted (Stage 3, colorectal-context validated targets): 9 on map / 9 in pathway gene set | p.adj = 0.003

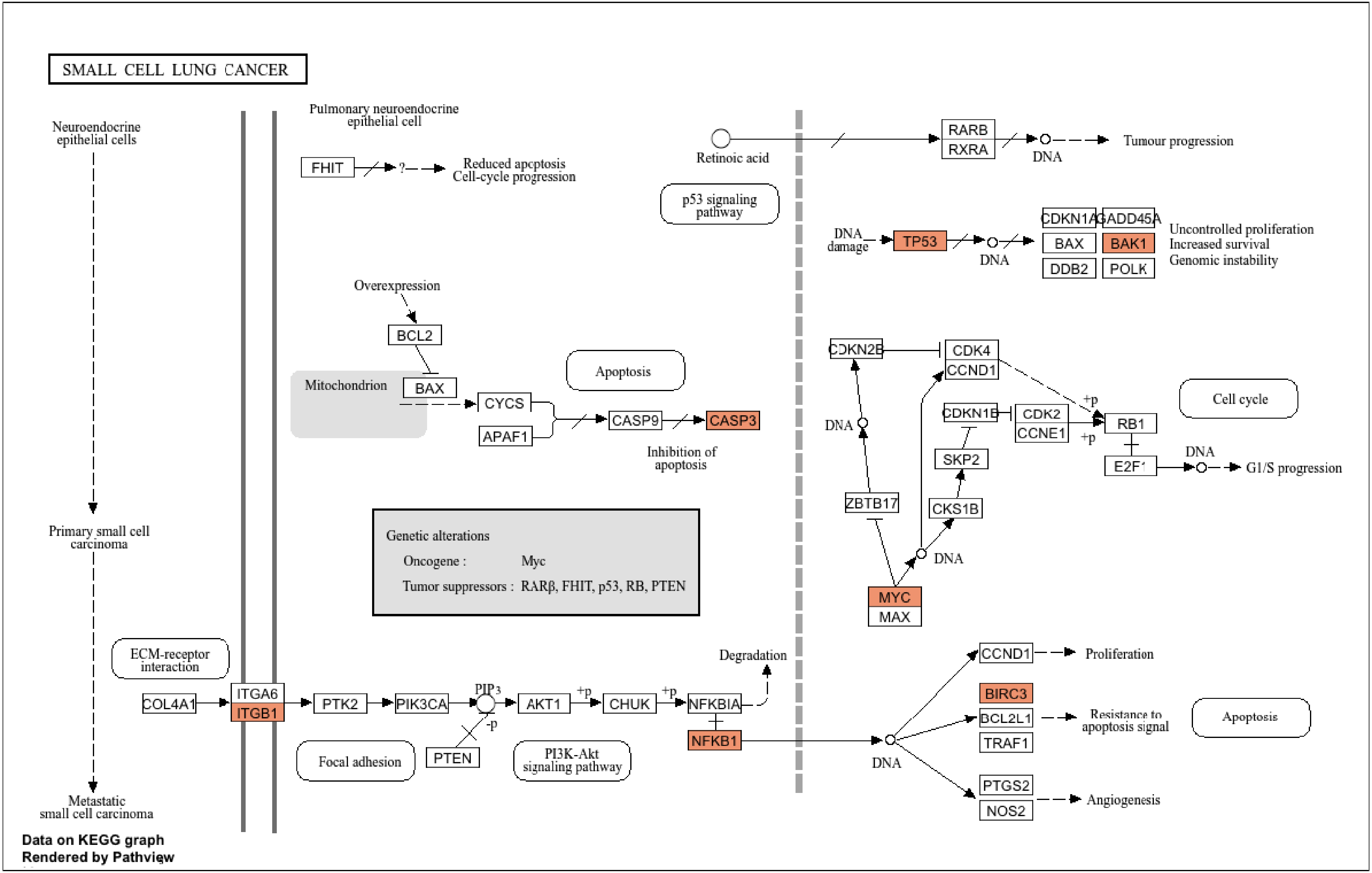

### miR-375 | Chemical carcinogenesis - receptor activation (hsa05207)

targeted (Stage 3, colorectal-context validated targets): 14 on map / 14 in pathway gene set | p.adj = 0.003

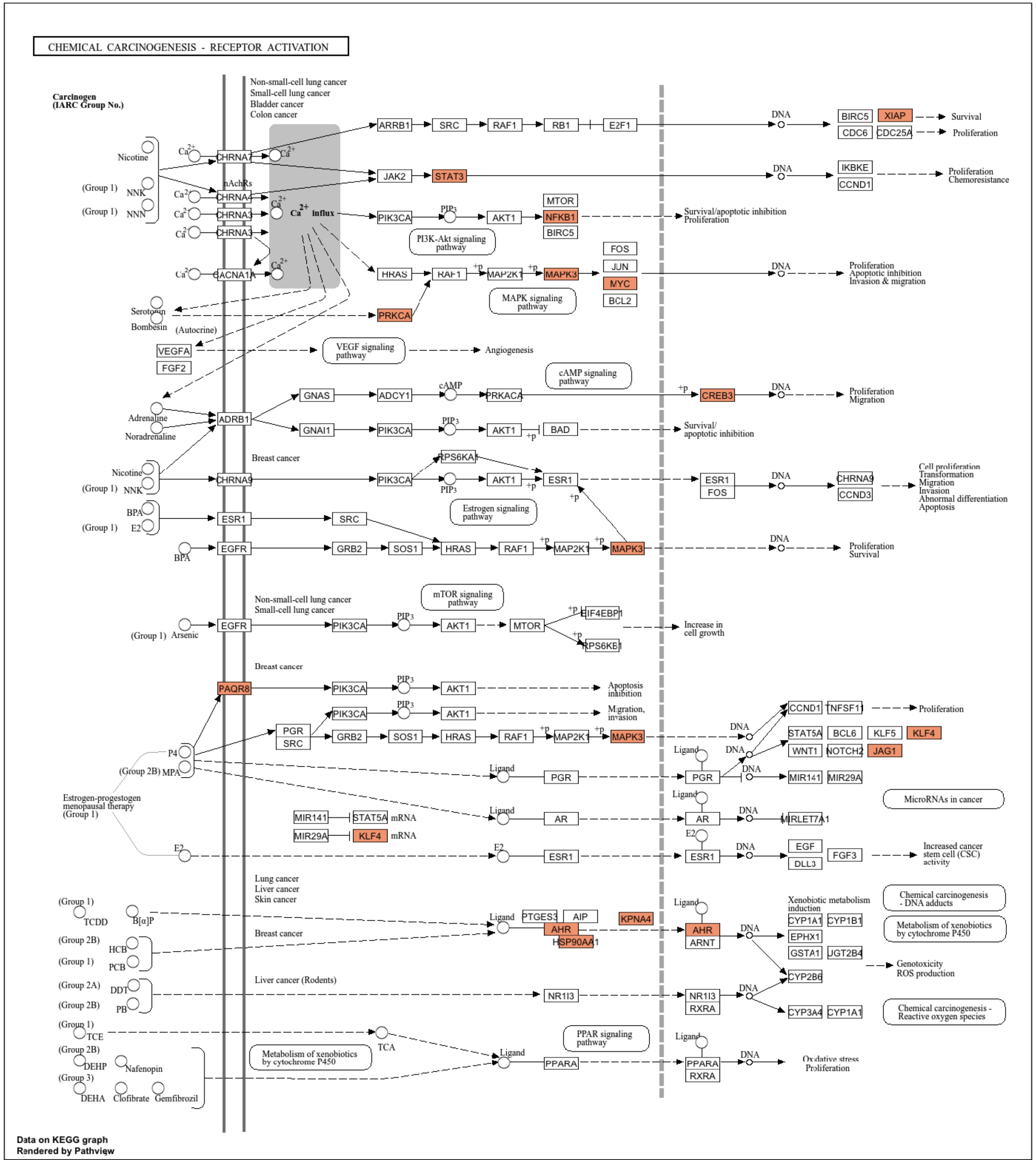

### miR-375 | TNF signaling pathway (hsa04668)

targeted (Stage 3, colorectal-context validated targets): 10 on map / 10 in pathway gene set | p.adj = 0.0033

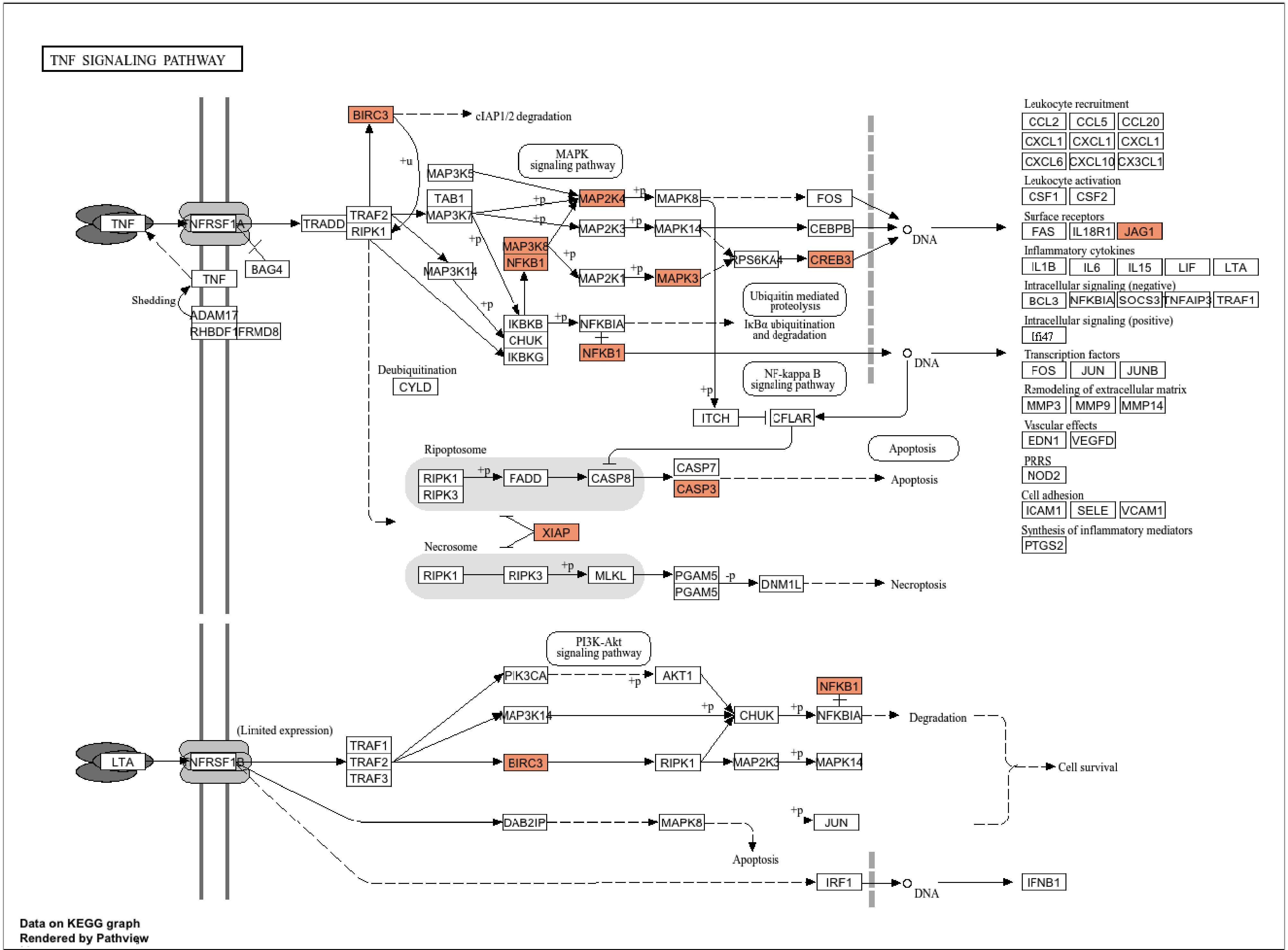

### miR-375 | Pancreatic cancer (hsa05212)

targeted (Stage 3, colorectal-context validated targets): 8 on map / 8 in pathway gene set | p.adj = 0.0033

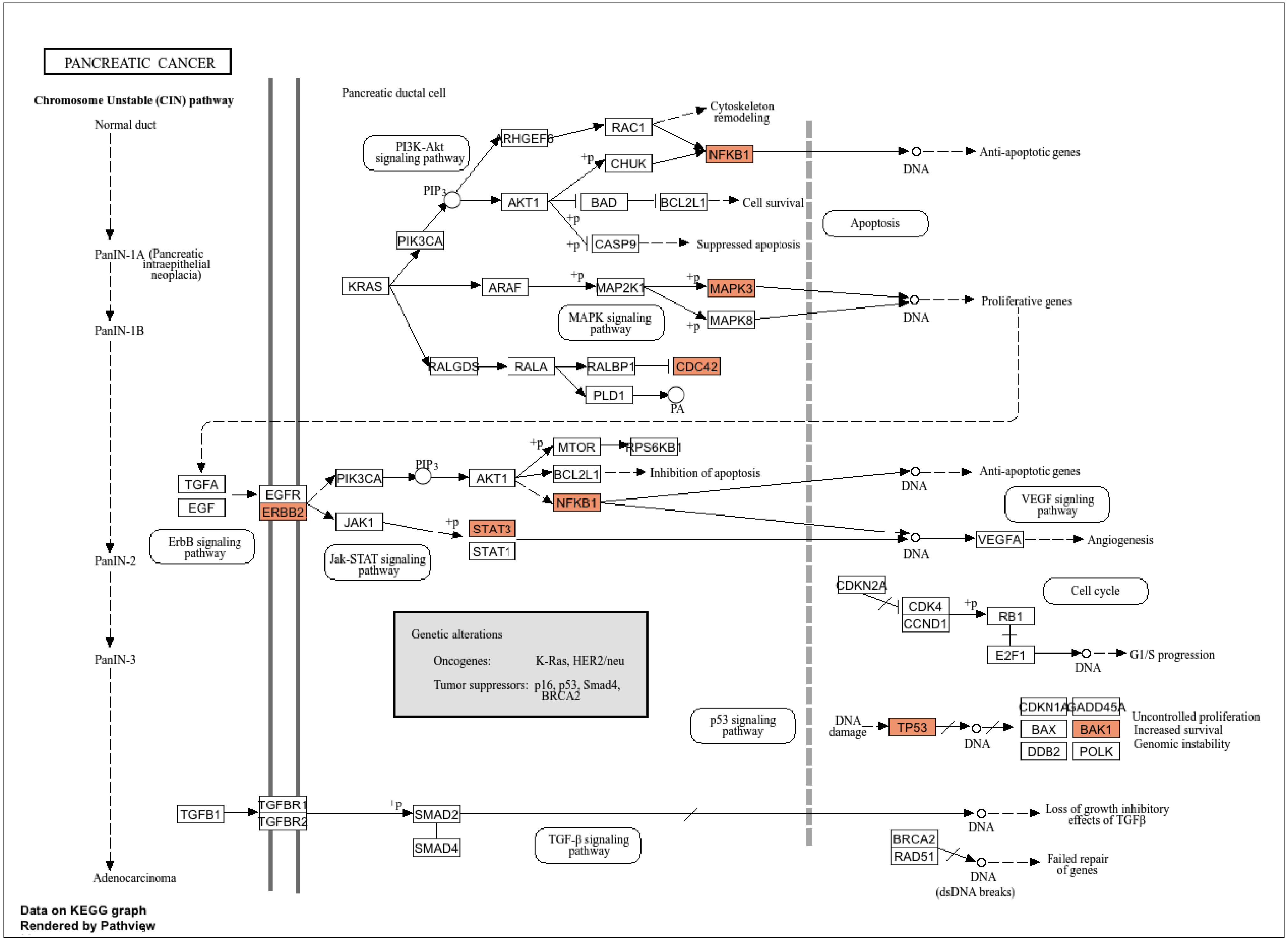

### hsa-miR-204-5p

Ovarian cancer | Targeted genes highlighted

### miR-204-5p | Hippo signaling pathway (hsa04390)

targeted (Stage 3, ovarian-context validated targets): 12 on map / 12 in pathway gene set | p.adj = 0.00014

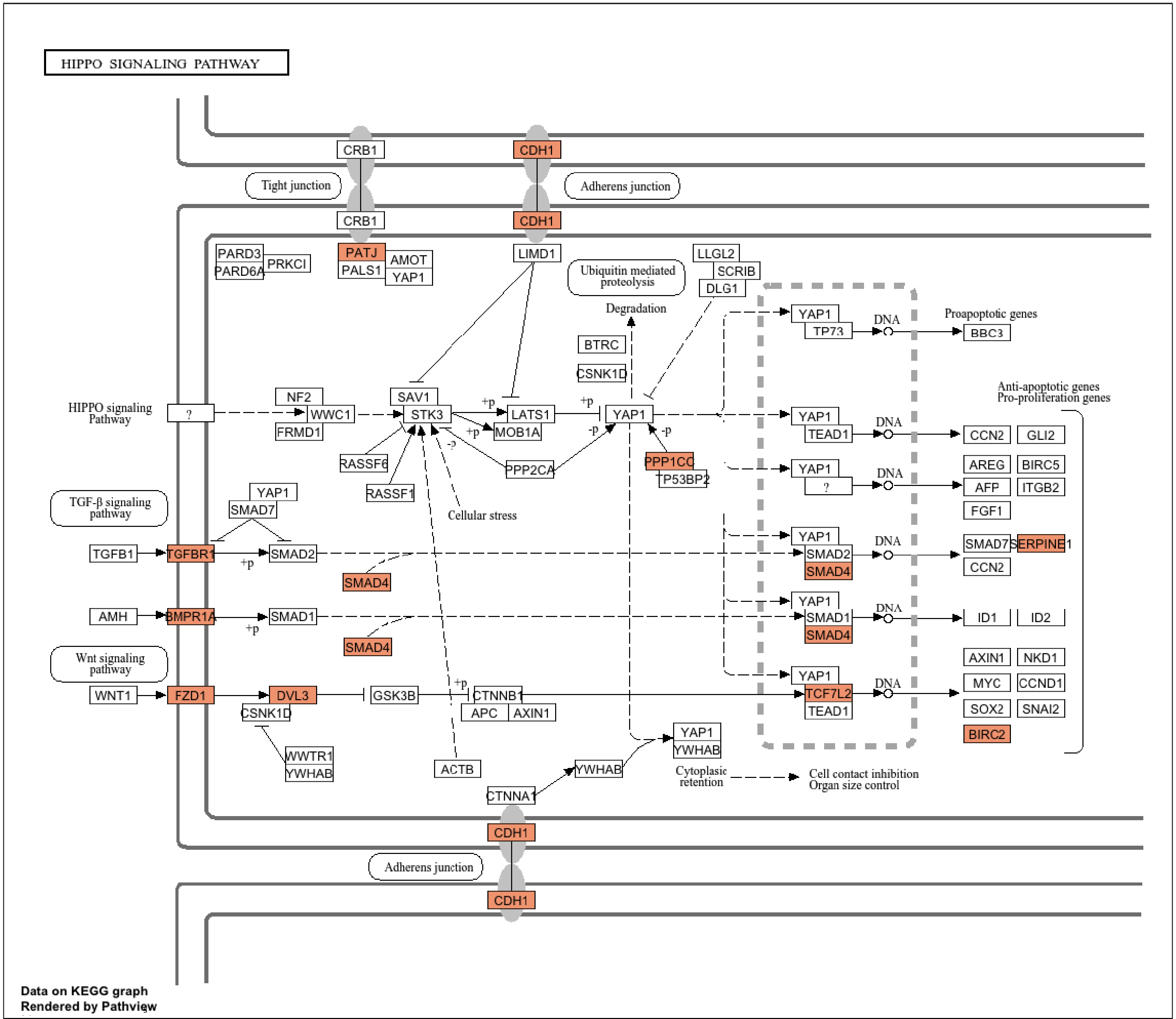

### miR-204-5p | MicroRNAs in cancer (hsa05206)

targeted (Stage 3, ovarian-context validated targets): 17 on map / 17 in pathway gene set | p.adj = 0.00014

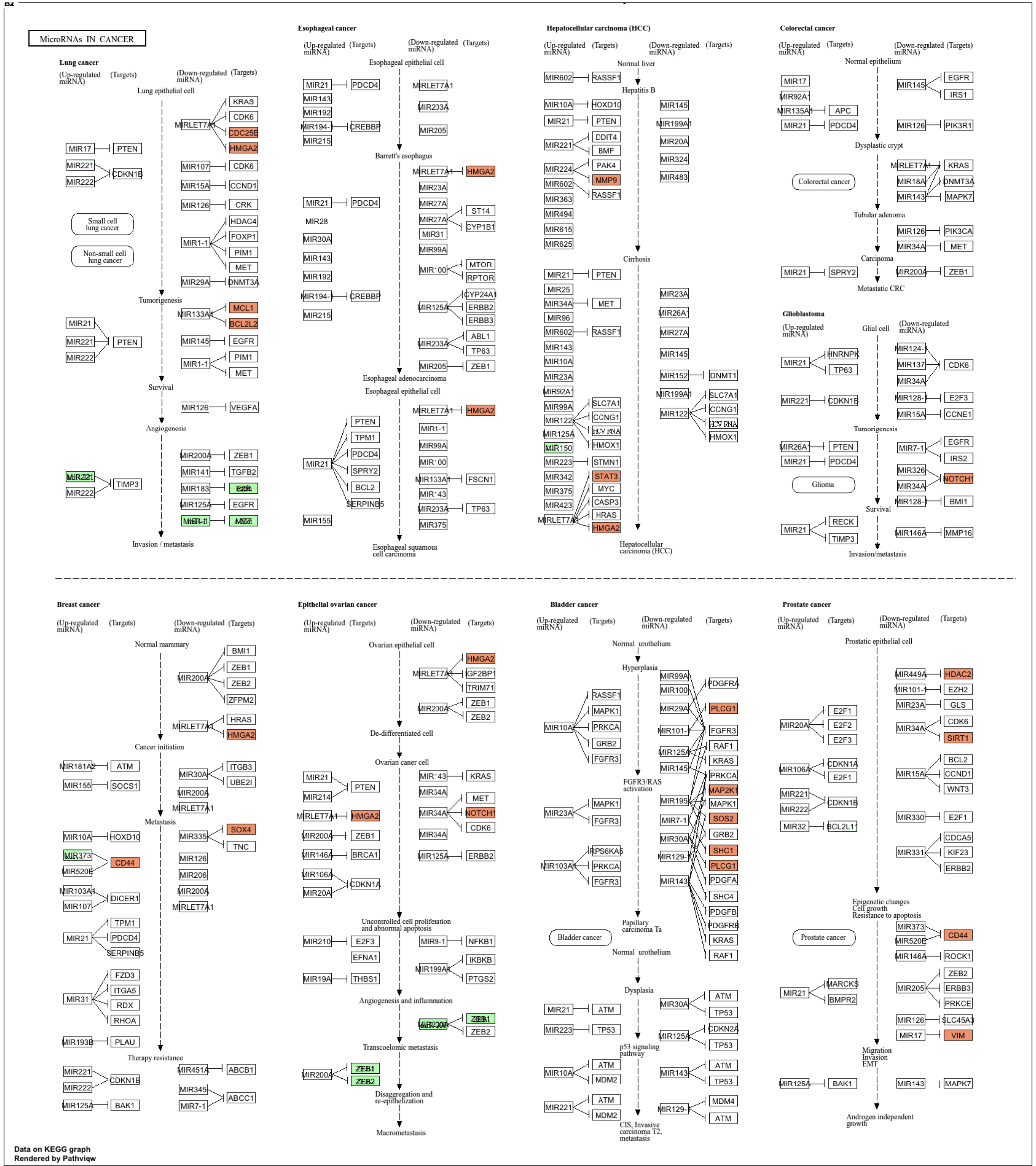

### miR-204-5p | Th17 cell differentiation (hsa04659)

targeted (Stage 3, ovarian-context validated targets): 10 on map / 10 in pathway gene set | p.adj = 0.00014

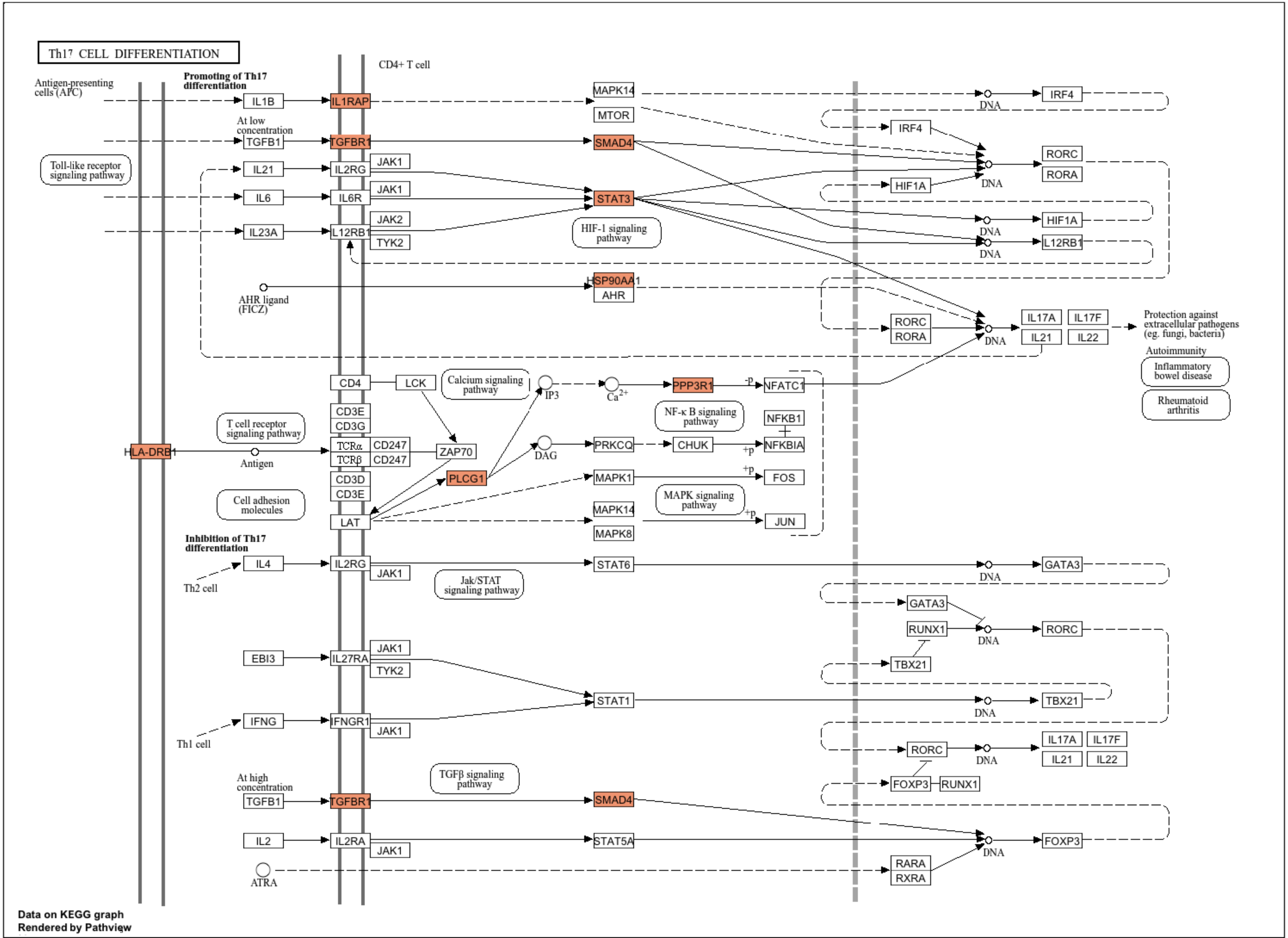

### miR-204-5p | AGE-RAGE signaling pathway in diabetic complications (hsa04933)

targeted (Stage 3, ovarian-context validated targets): 9 on map / 9 in pathway gene set | p.adj = 0.00045

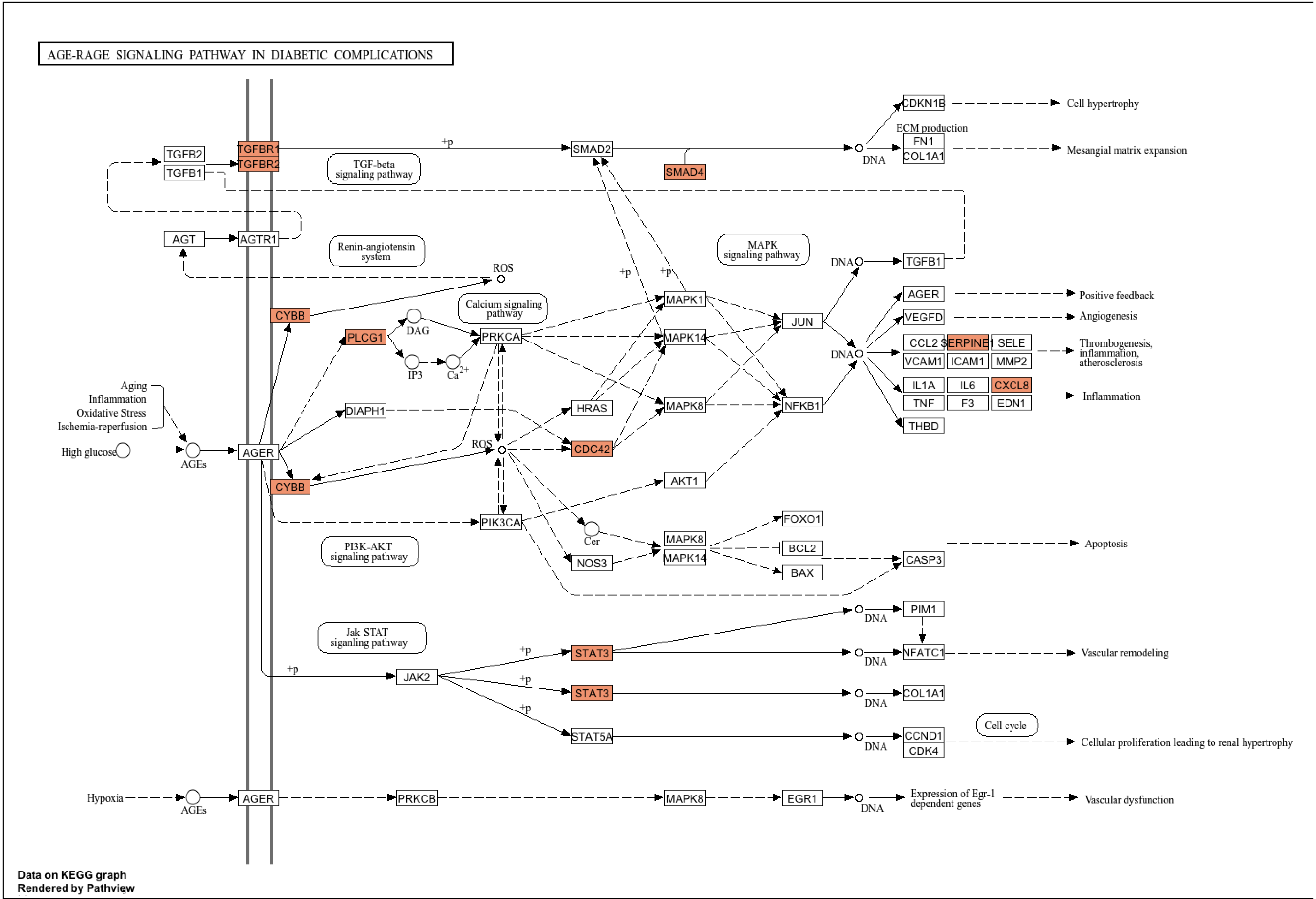

### miR-204-5p | Hepatitis B (hsa05161)

targeted (Stage 3, ovarian-context validated targets): 11 on map / 11 in pathway gene set | p.adj = 0.00052

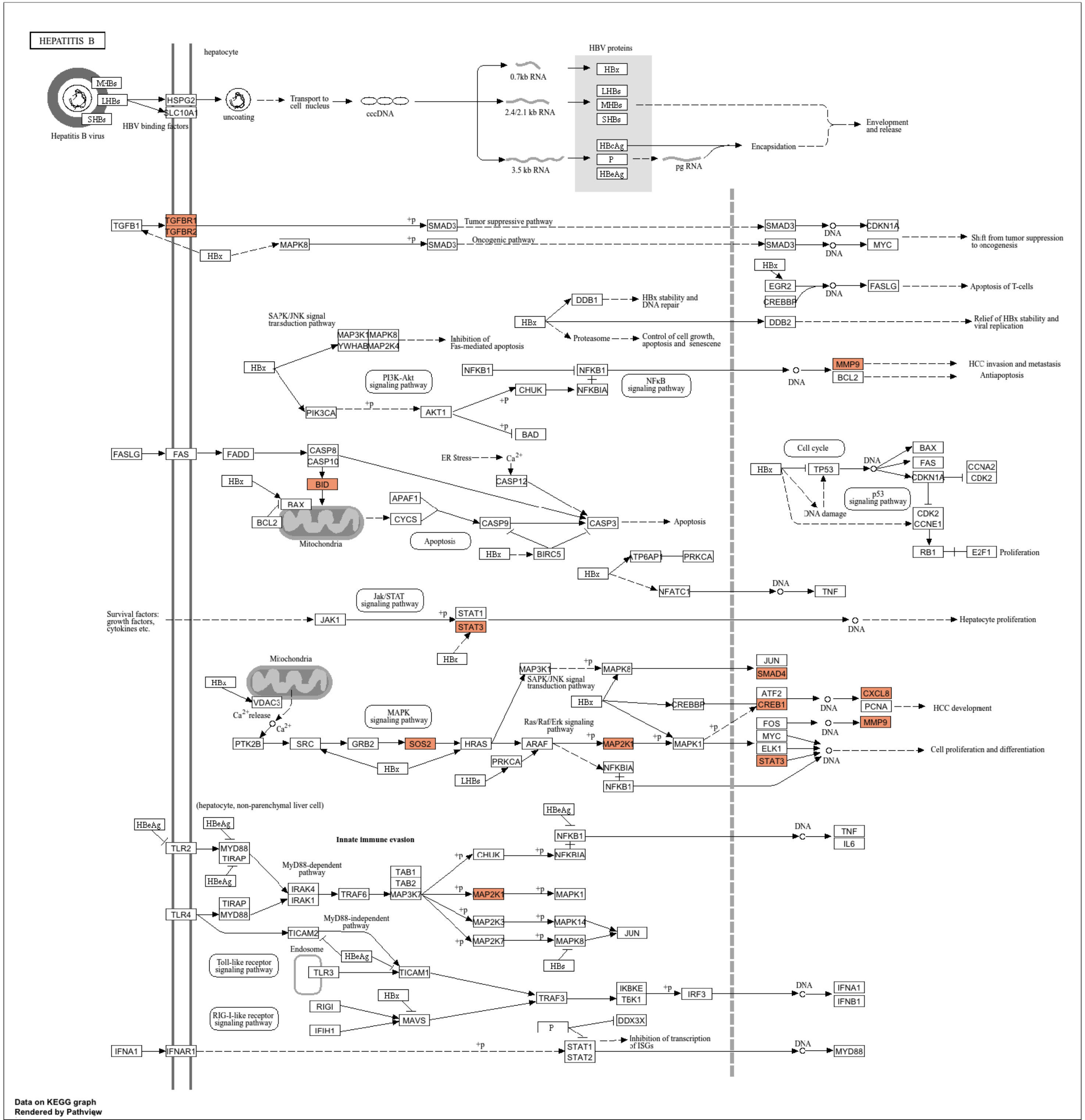

### miR-204-5p | Proteoglycans in cancer (hsa05205)

targeted (Stage 3, ovarian-context validated targets): 12 on map / 12 in pathway gene set | p.adj = 0.00068

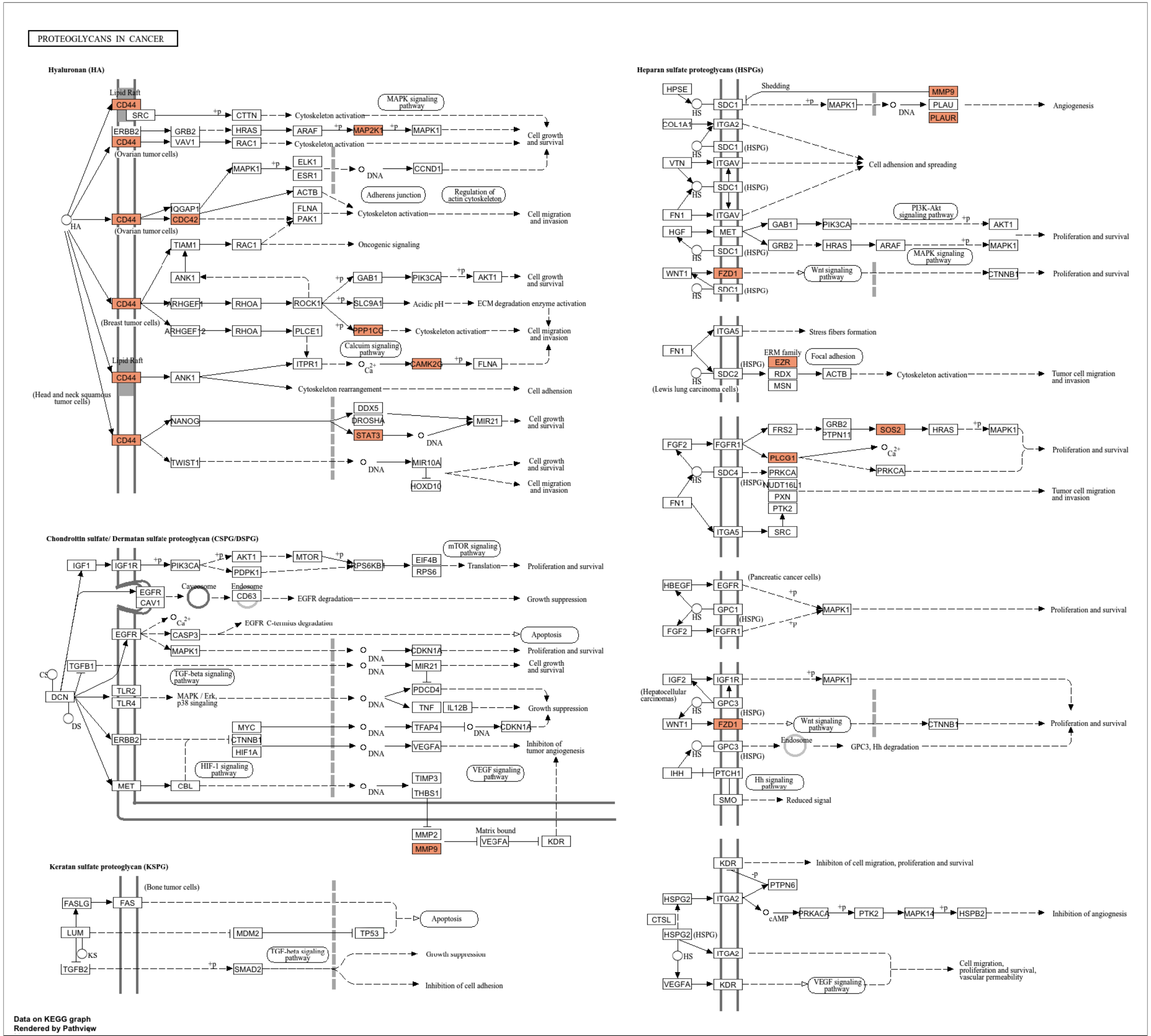

### miR-204-5p | Gastric cancer (hsa05226)

targeted (Stage 3, ovarian-context validated targets): 10 on map / 10 in pathway gene set | p.adj = 0.001

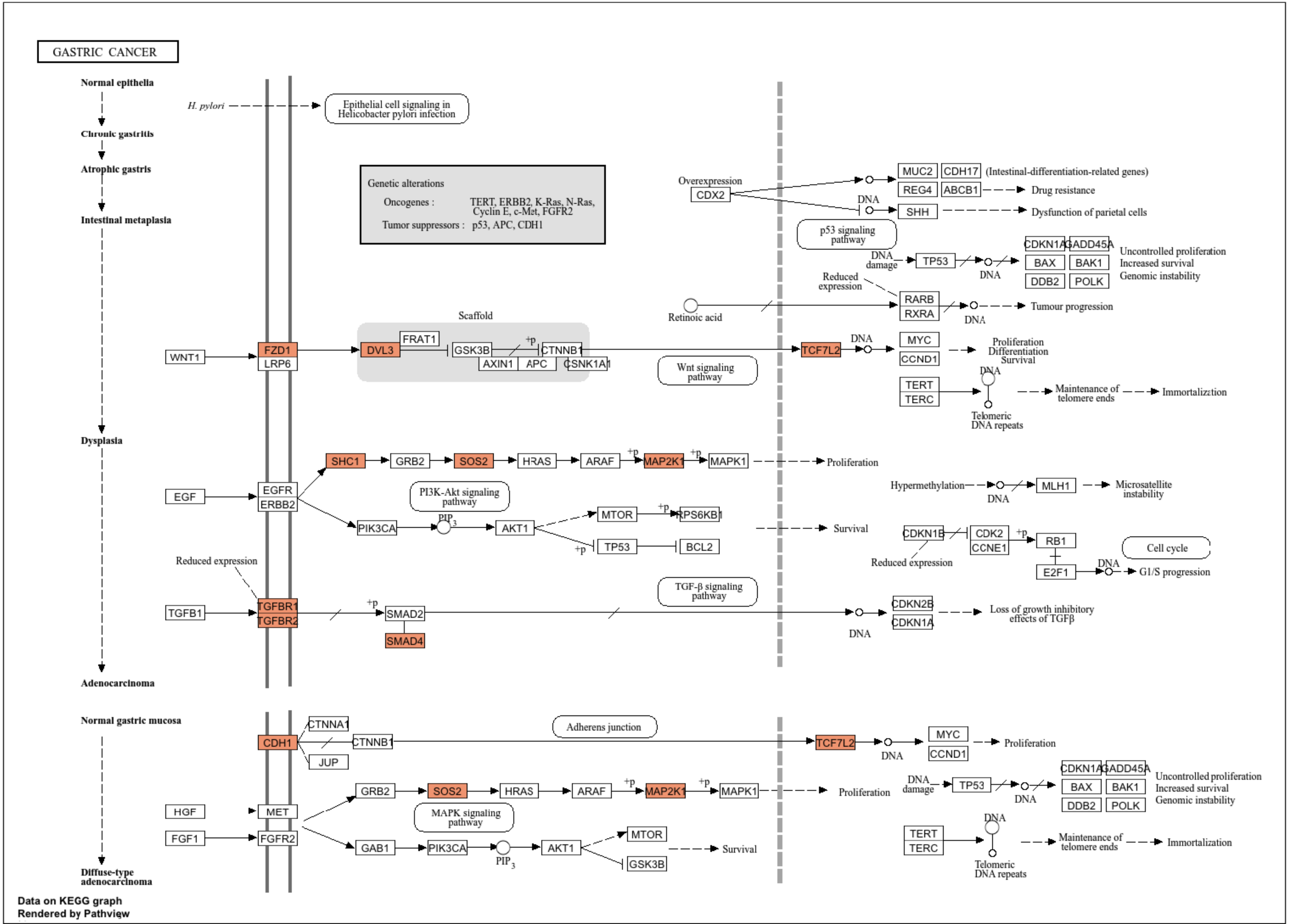

### miR-204-5p | Amphetamine addiction (hsa05031)

targeted (Stage 3, ovarian-context validated targets): 7 on map / 7 in pathway gene set | p.adj = 0.001

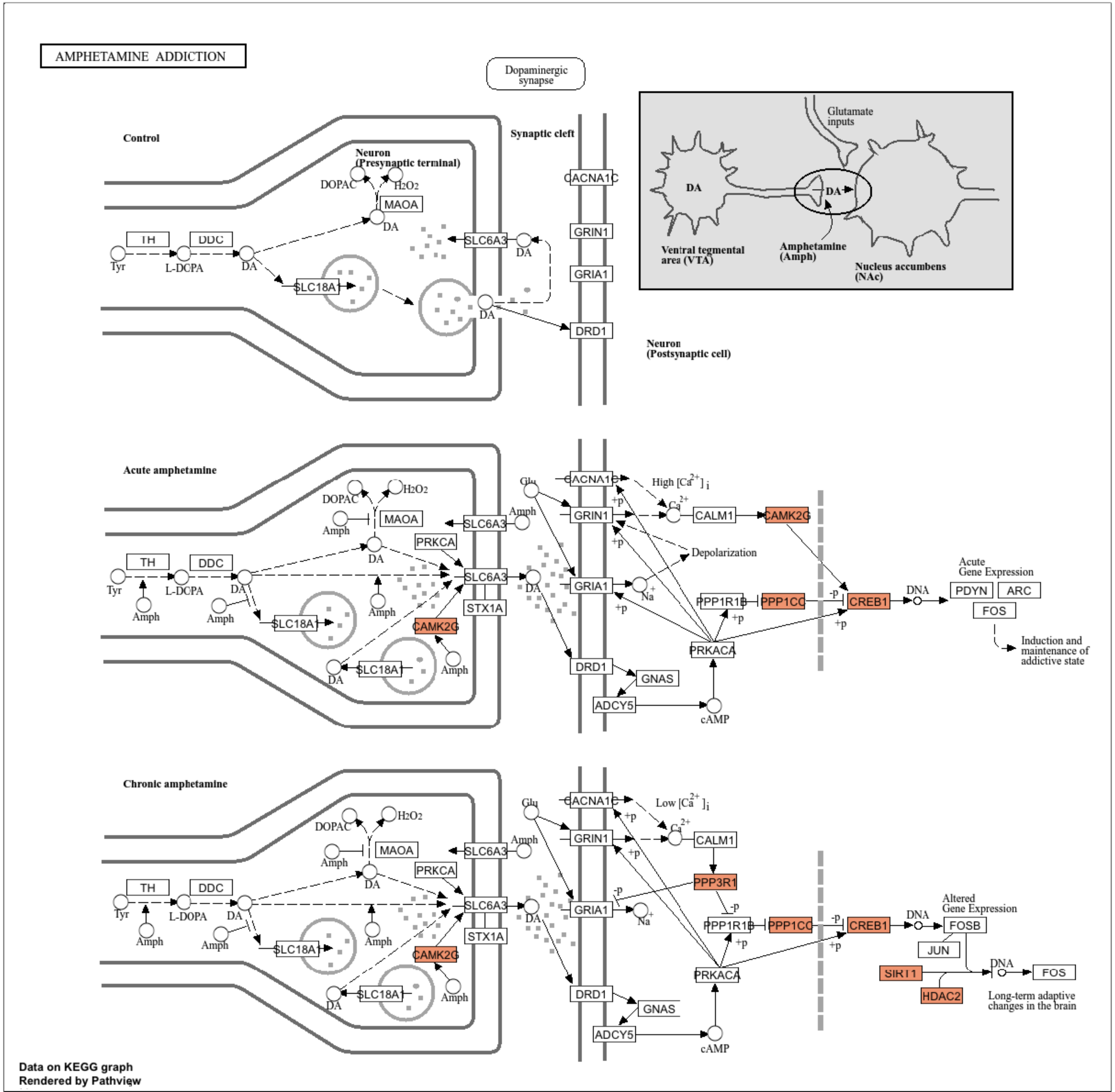

### miR-204-5p | Kaposi sarcoma-associated herpesvirus infection (hsa05167)

targeted (Stage 3, ovarian-context validated targets): 11 on map / 11 in pathway gene set | p.adj = 0.0016

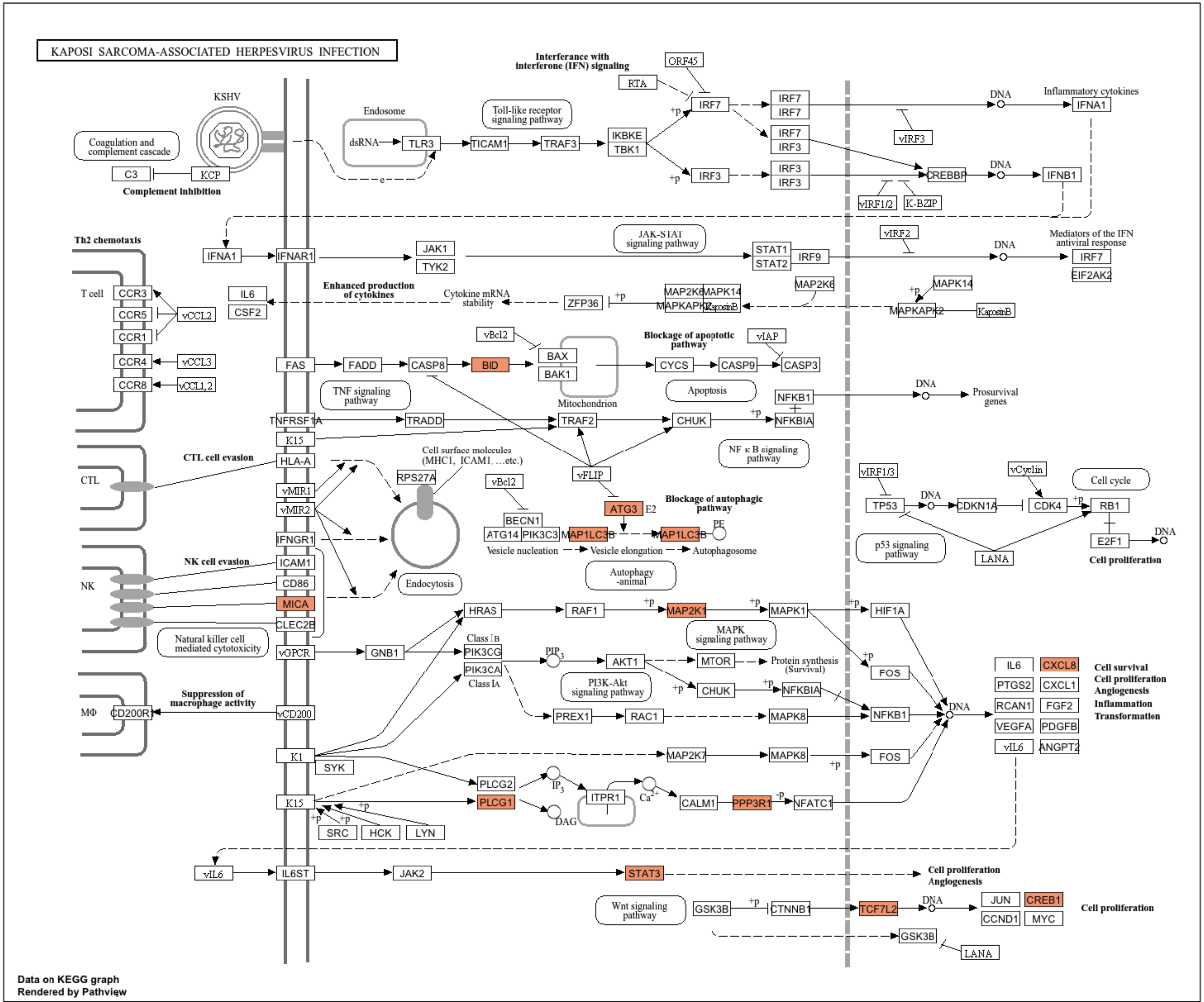

### miR-204-5p | Chronic myeloid leukemia (hsa05220)

targeted (Stage 3, ovarian-context validated targets): 7 on map / 7 in pathway gene set | p.adj = 0.0017

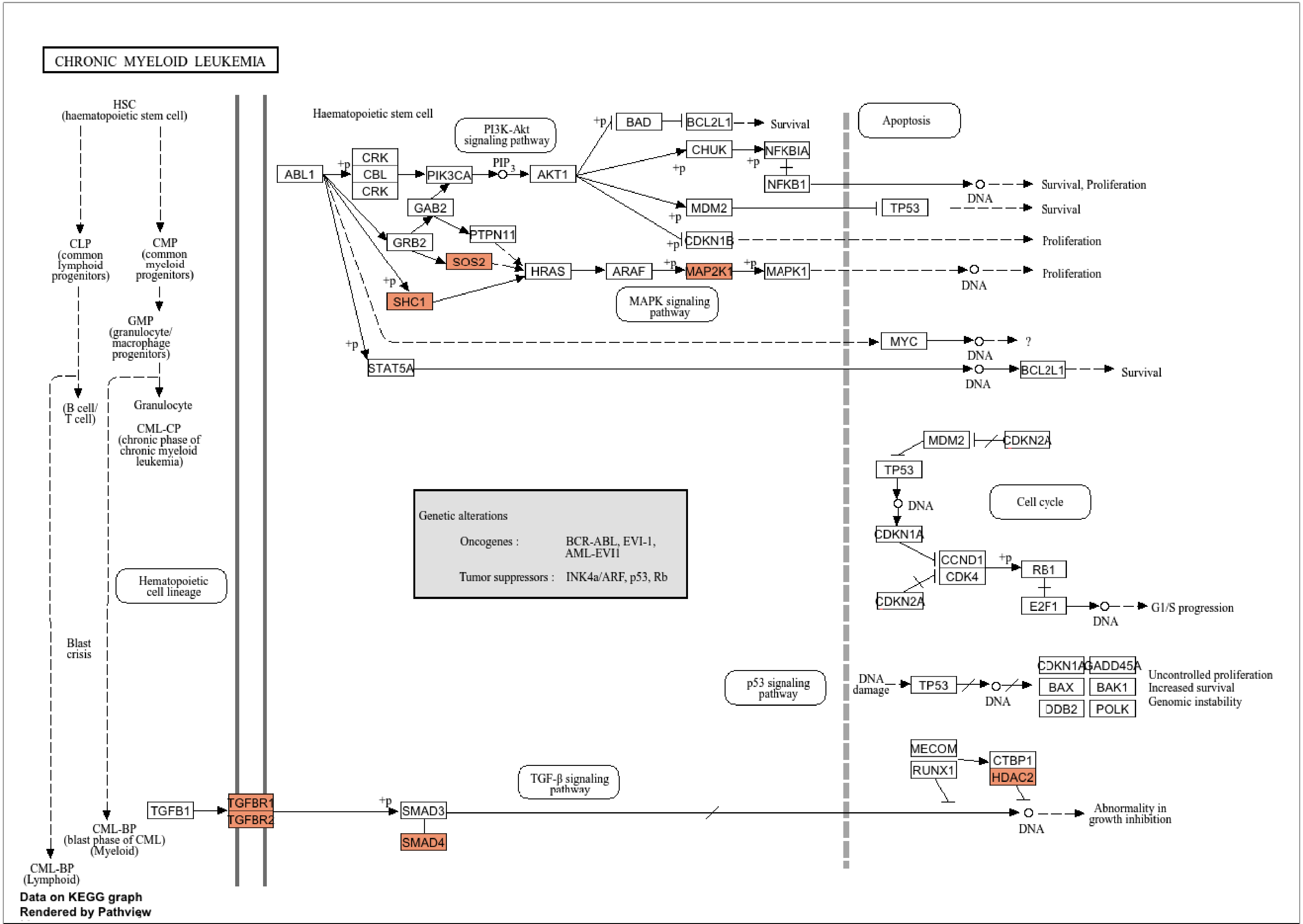

### hsa-miR-34a-5p

Ovarian cancer | Targeted genes highlighted

### miR-34a-5p | Apoptosis (hsa04210)

targeted (Stage 3, ovarian-context validated targets): 32 on map / 32 in pathway gene set | p.adj = 2.3e-15

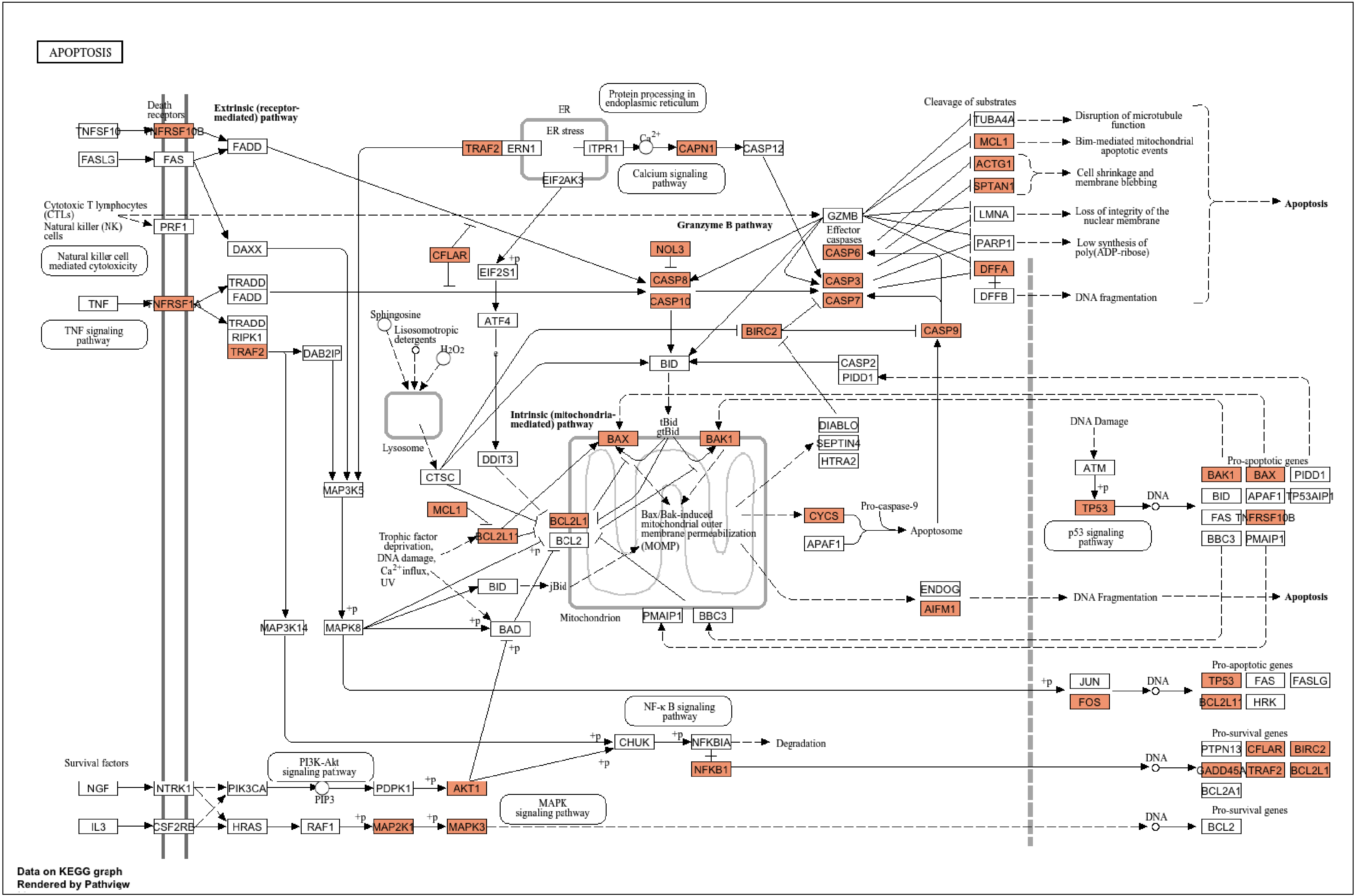

### miR-34a-5p | Pancreatic cancer (hsa05212)

targeted (Stage 3, ovarian-context validated targets): 22 on map / 22 in pathway gene set | p.adj = 1.7e-12

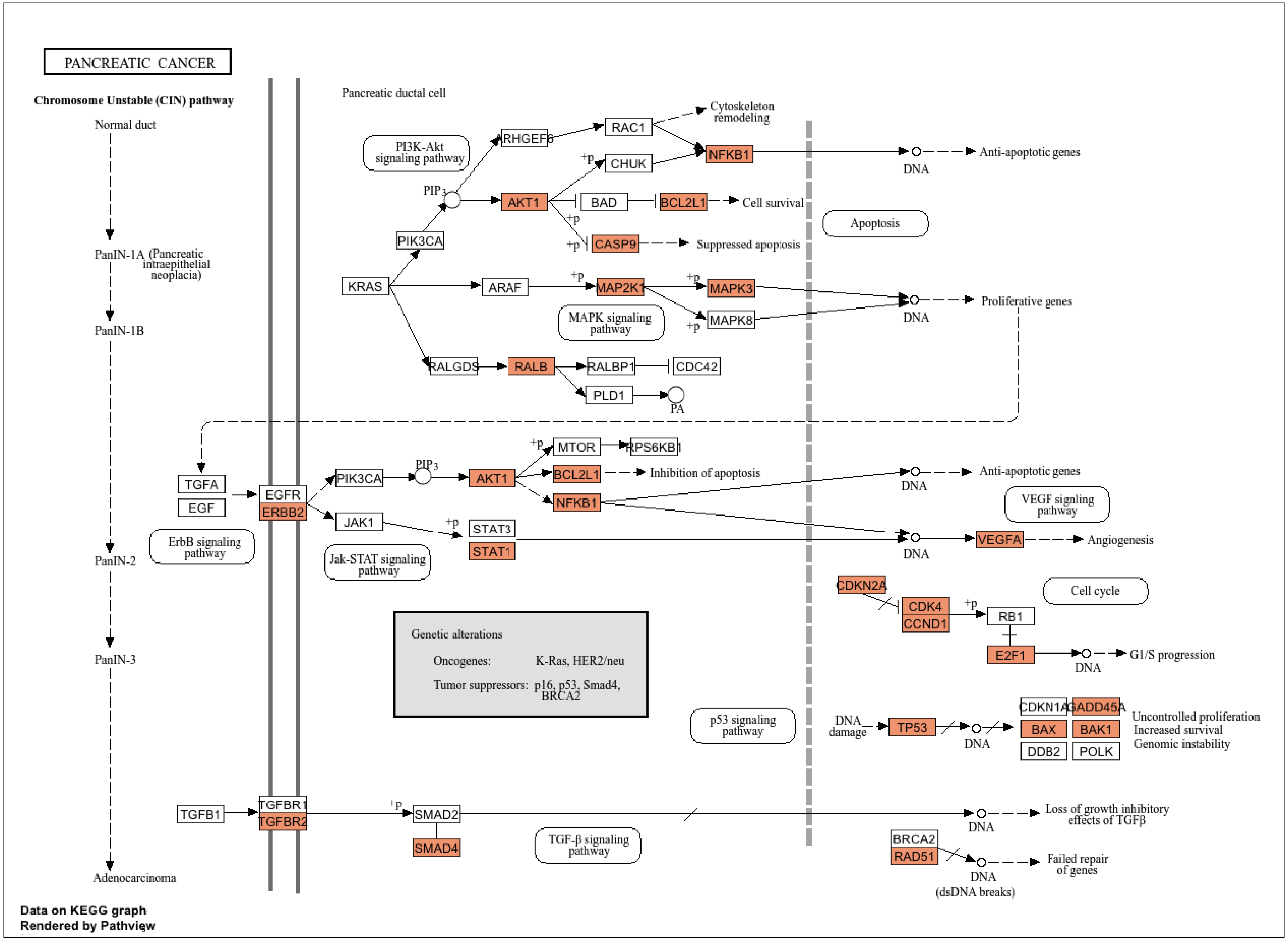

### miR-34a-5p | Colorectal cancer (hsa05210)

targeted (Stage 3, ovarian-context validated targets): 23 on map / 23 in pathway gene set | p.adj = 1.8e-12

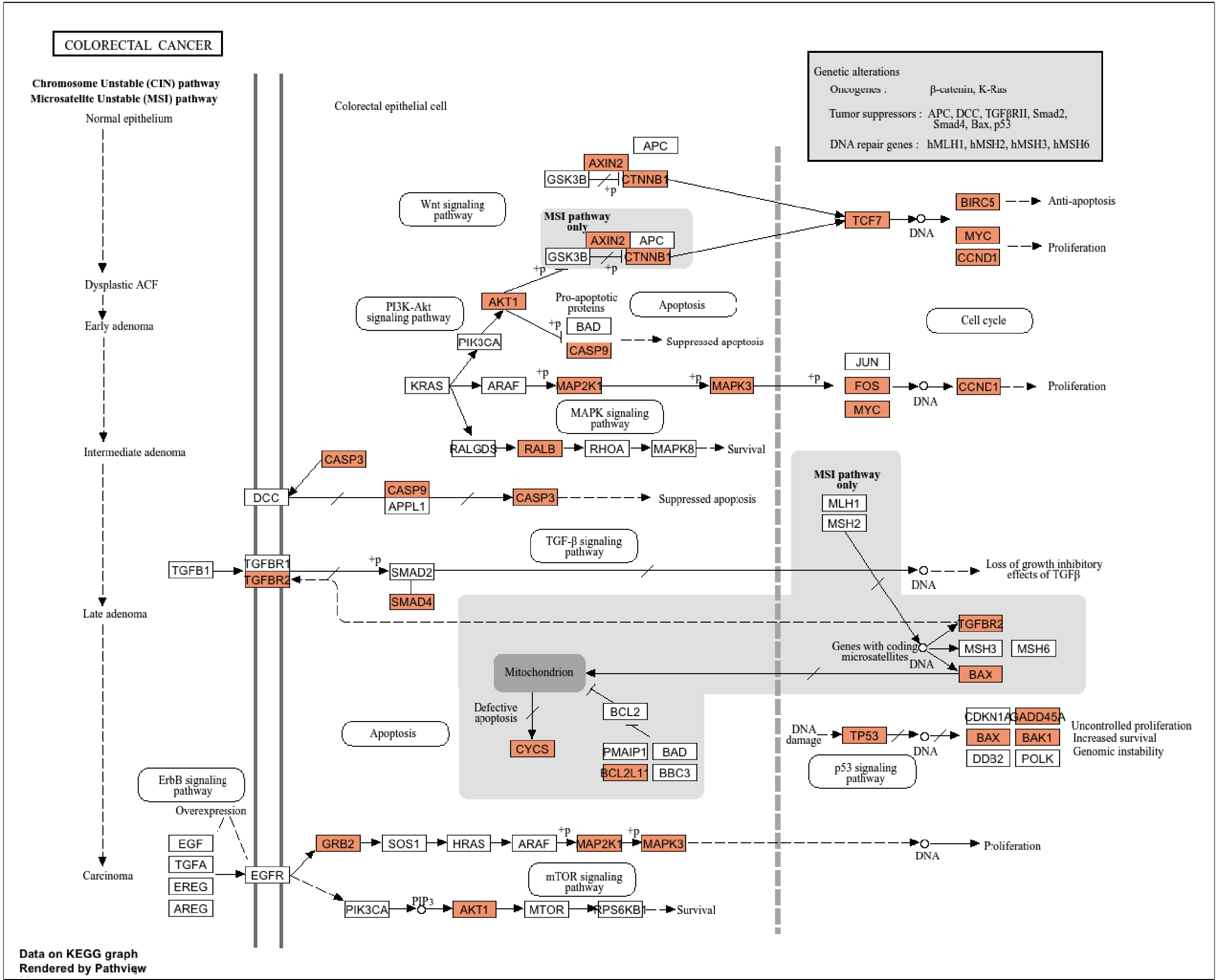

### miR-34a-5p | Apoptosis - multiple species (hsa04215)

targeted (Stage 3, ovarian-context validated targets): 15 on map / 15 in pathway gene set | p.adj = 3.3e-12

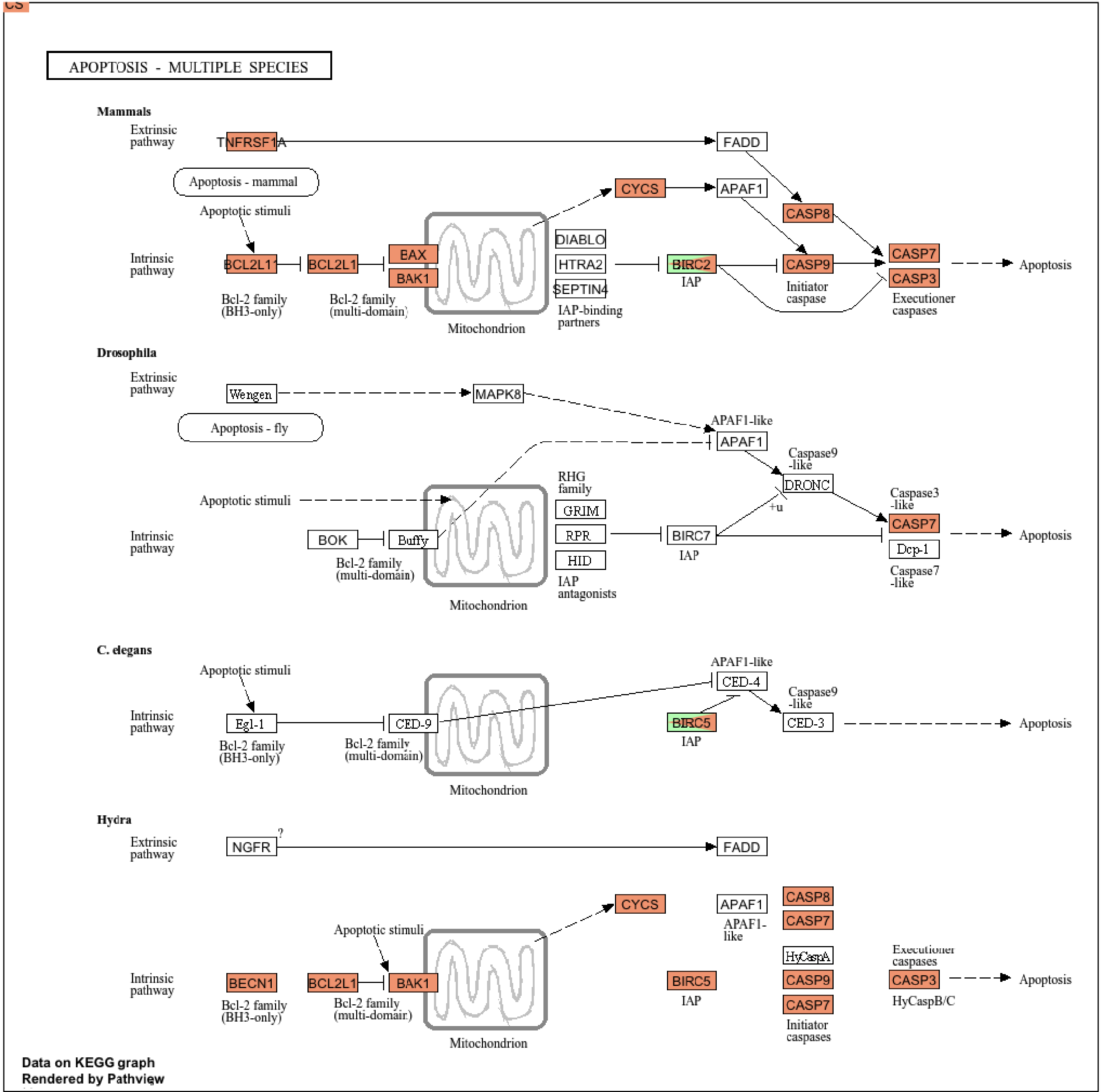

### miR-34a-5p | Chronic myeloid leukemia (hsa05220)

targeted (Stage 3, ovarian-context validated targets): 20 on map / 20 in pathway gene set | p.adj = 8.3e-11

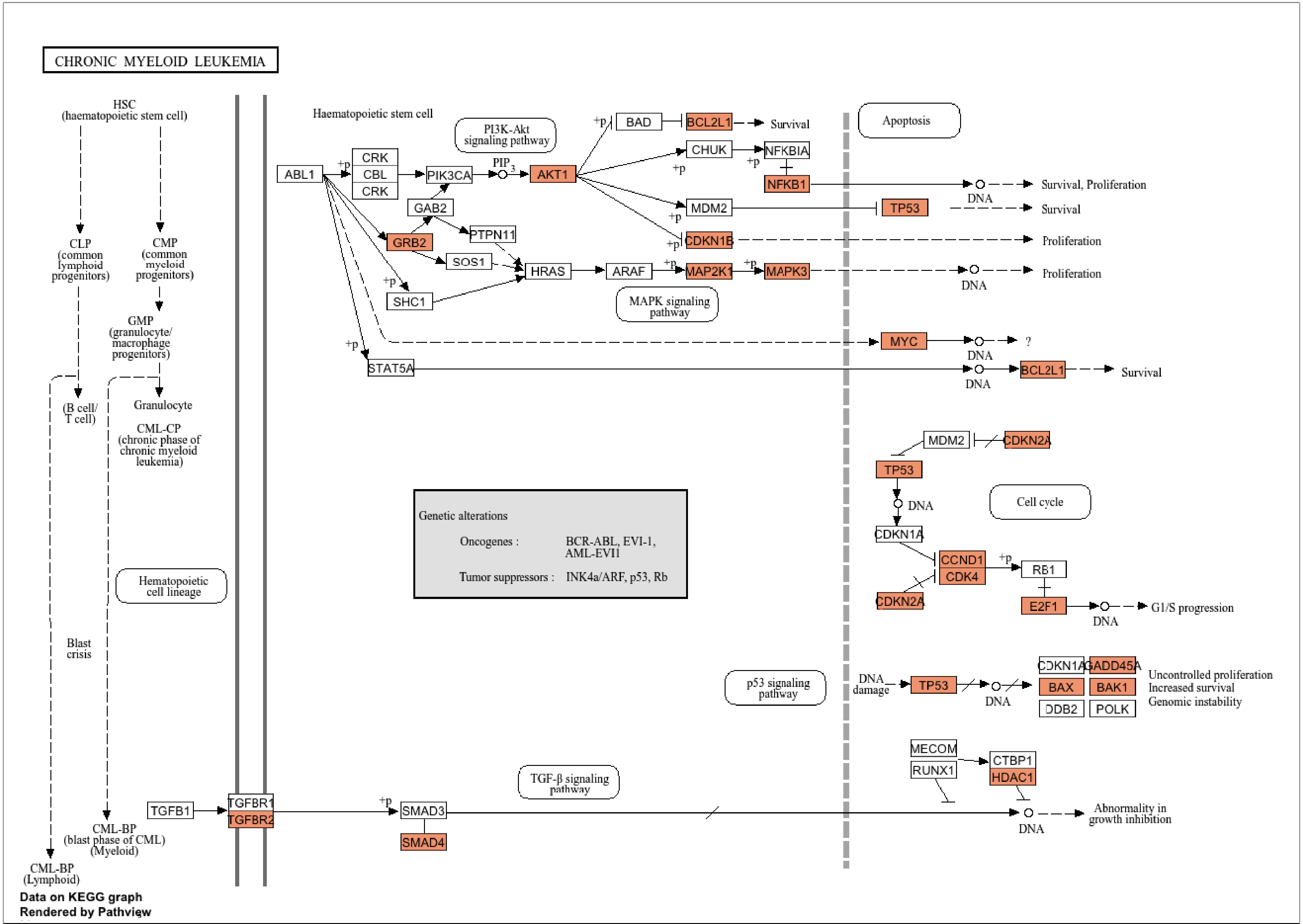

### miR-34a-5p | Endocrine resistance (hsa01522)

targeted (Stage 3, ovarian-context validated targets): 22 on map / 22 in pathway gene set | p.adj = 1.6e-10

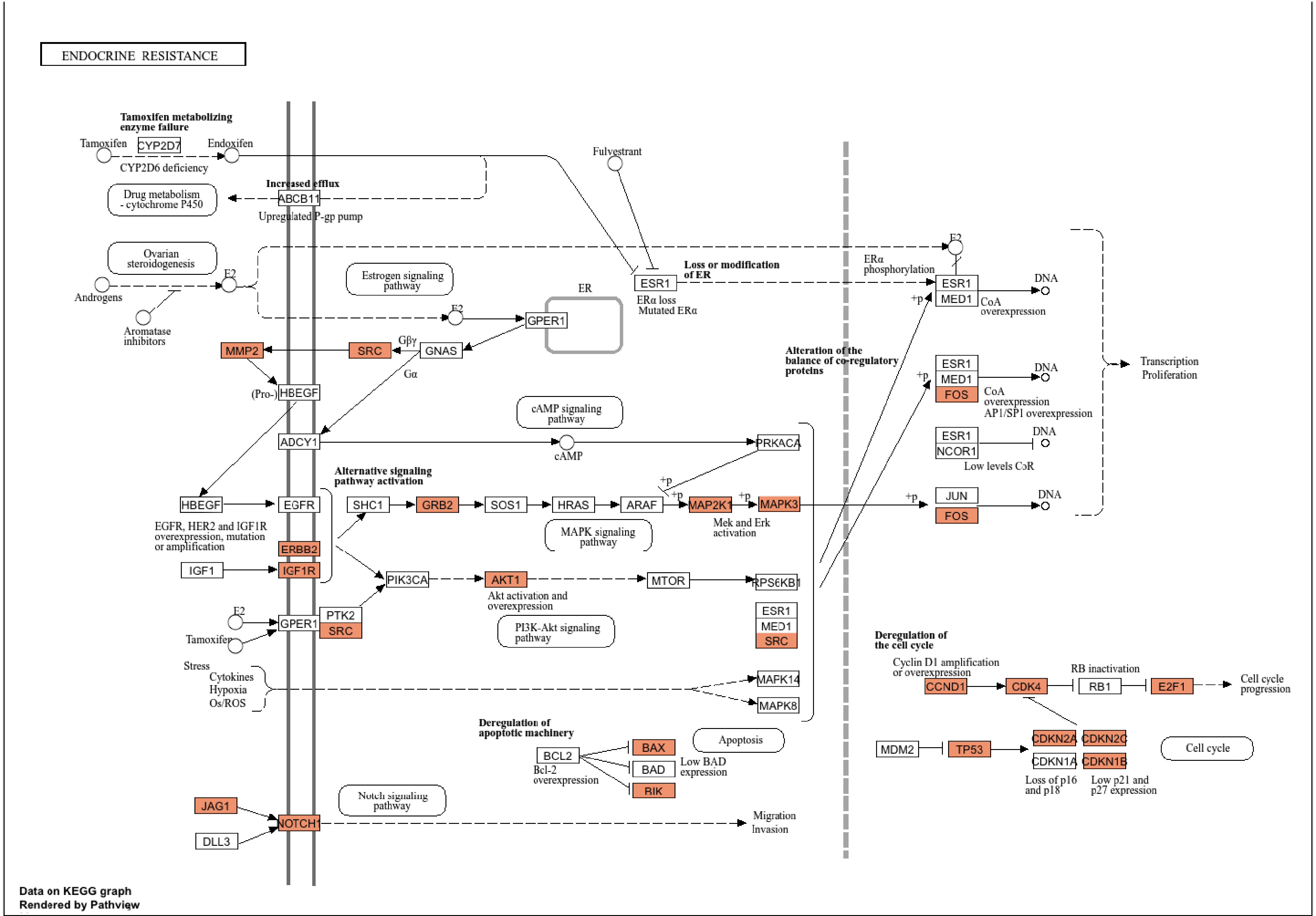

### miR-34a-5p | Small cell lung cancer (hsa05222)

targeted (Stage 3, ovarian-context validated targets): 21 on map / 21 in pathway gene set | p.adj = 3e-10

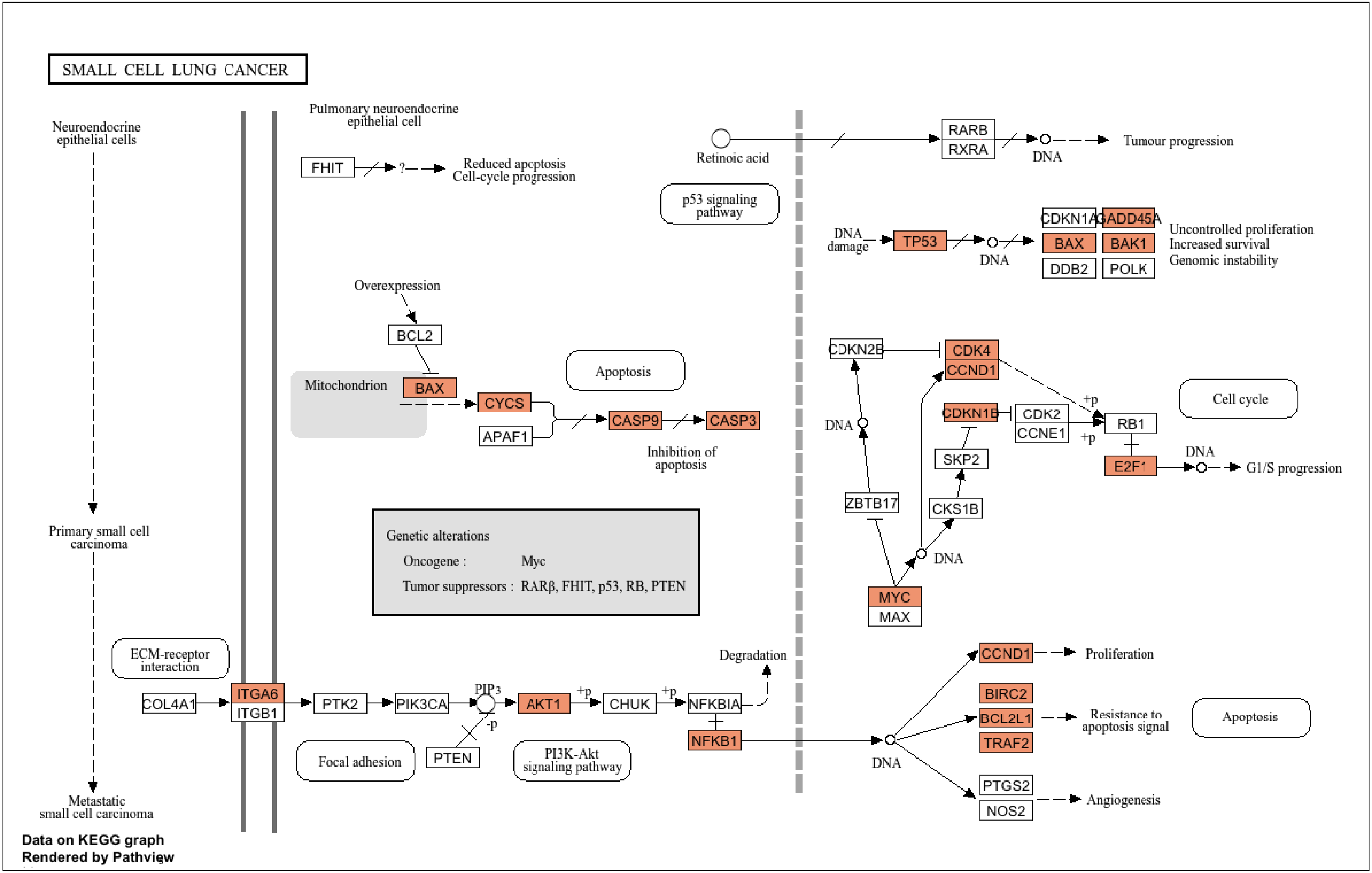

### miR-34a-5p | Hepatocellular carcinoma (hsa05225)

targeted (Stage 3, ovarian-context validated targets): 28 on map / 28 in pathway gene set | p.adj = 3e-10

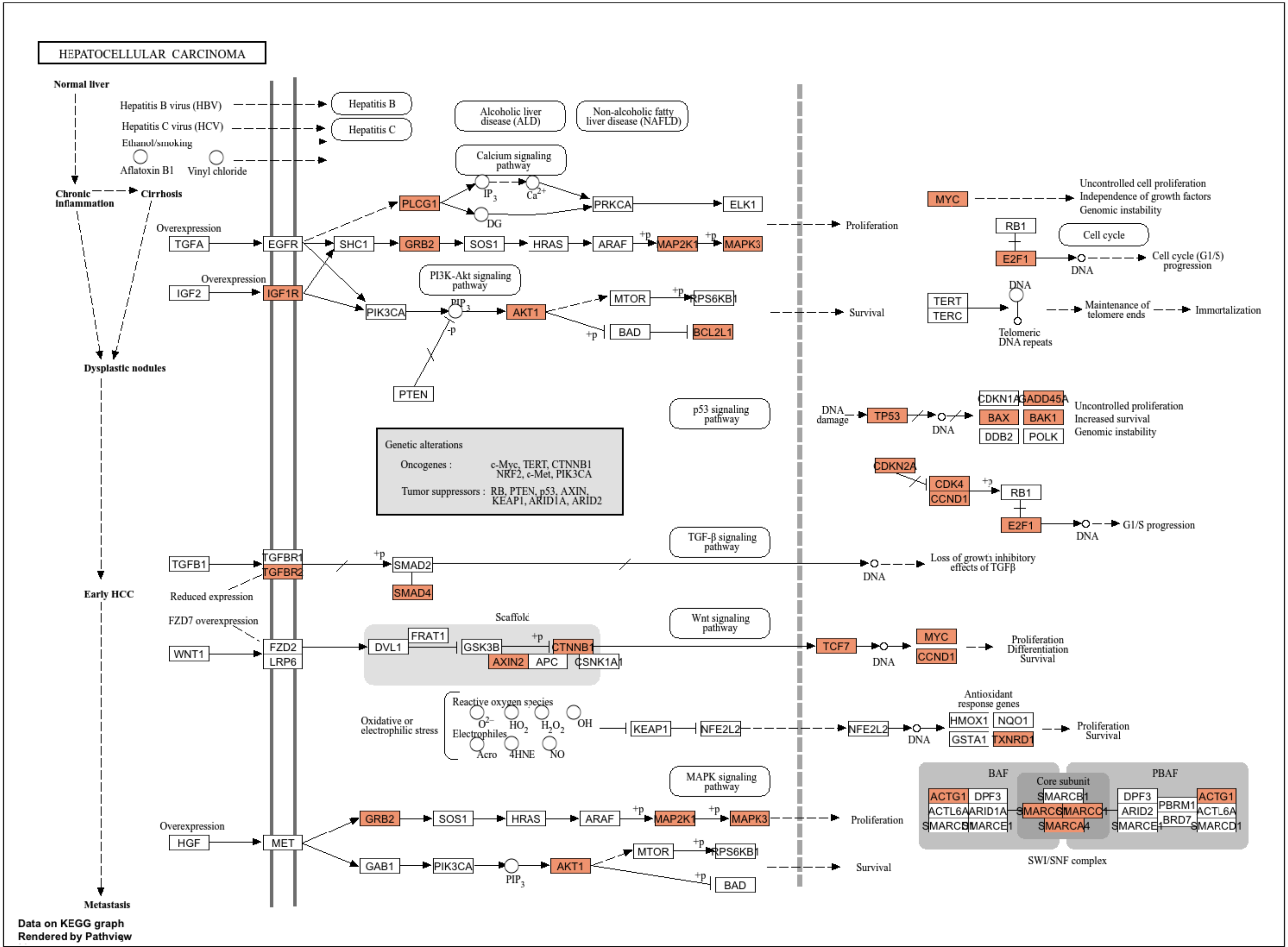

### miR-34a-5p | Kaposi sarcoma-associated herpesvirus infection (hsa05167)

targeted (Stage 3, ovarian-context validated targets): 30 on map / 30 in pathway gene set | p.adj = 3e-10

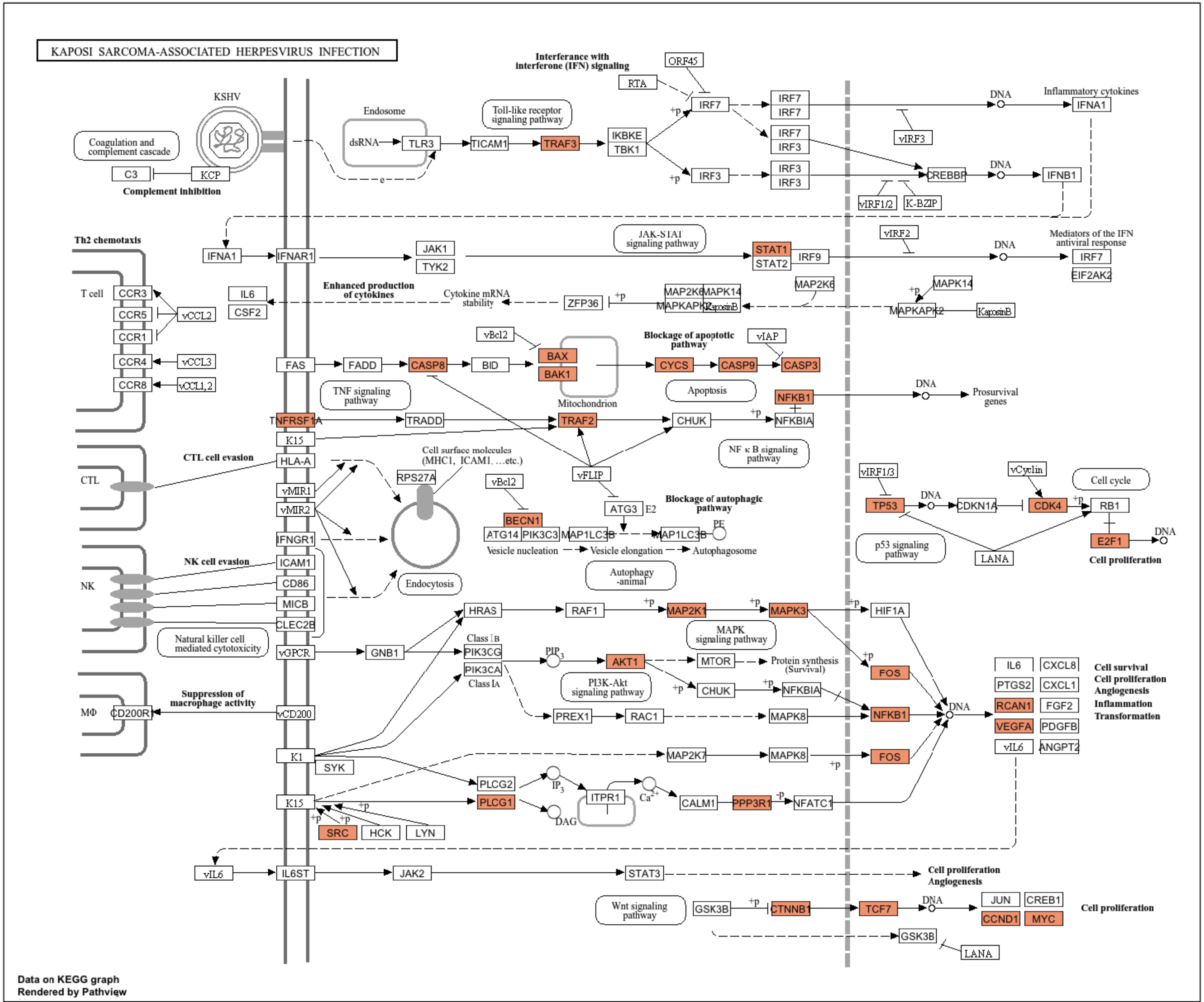

### miR-34a-5p | Salmonella infection (hsa05132)

targeted (Stage 3, ovarian-context validated targets): 34 on map / 34 in pathway gene set | p.adj = 3e-10

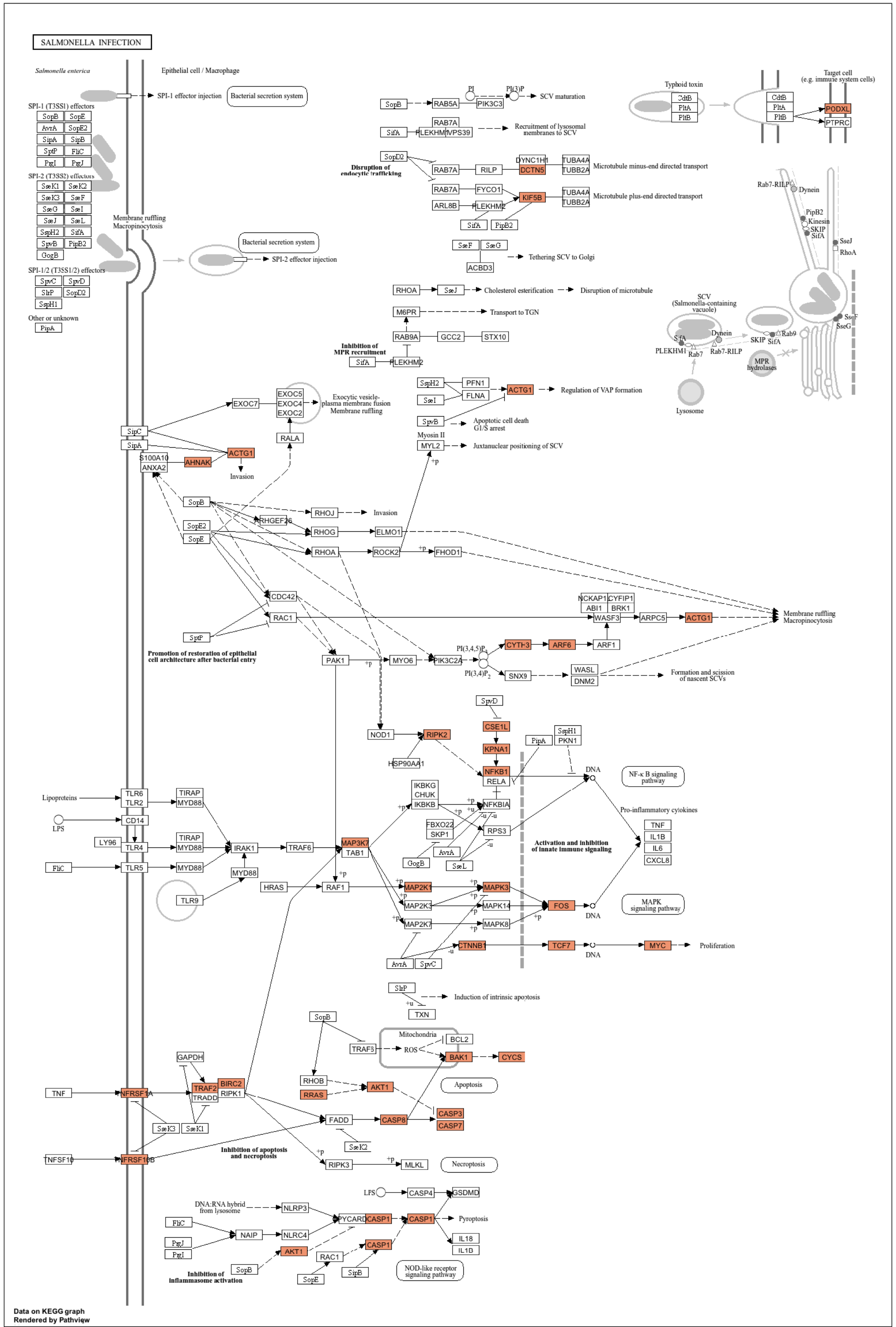

### hsa-miR-146a-5p

Ovarian cancer | Targeted genes highlighted

### miR-146a-5p | Human papillomavirus infection (hsa05165)

targeted (Stage 3, ovarian-context validated targets): 19 on map / 19 in pathway gene set | p.adj = 1.1e-08

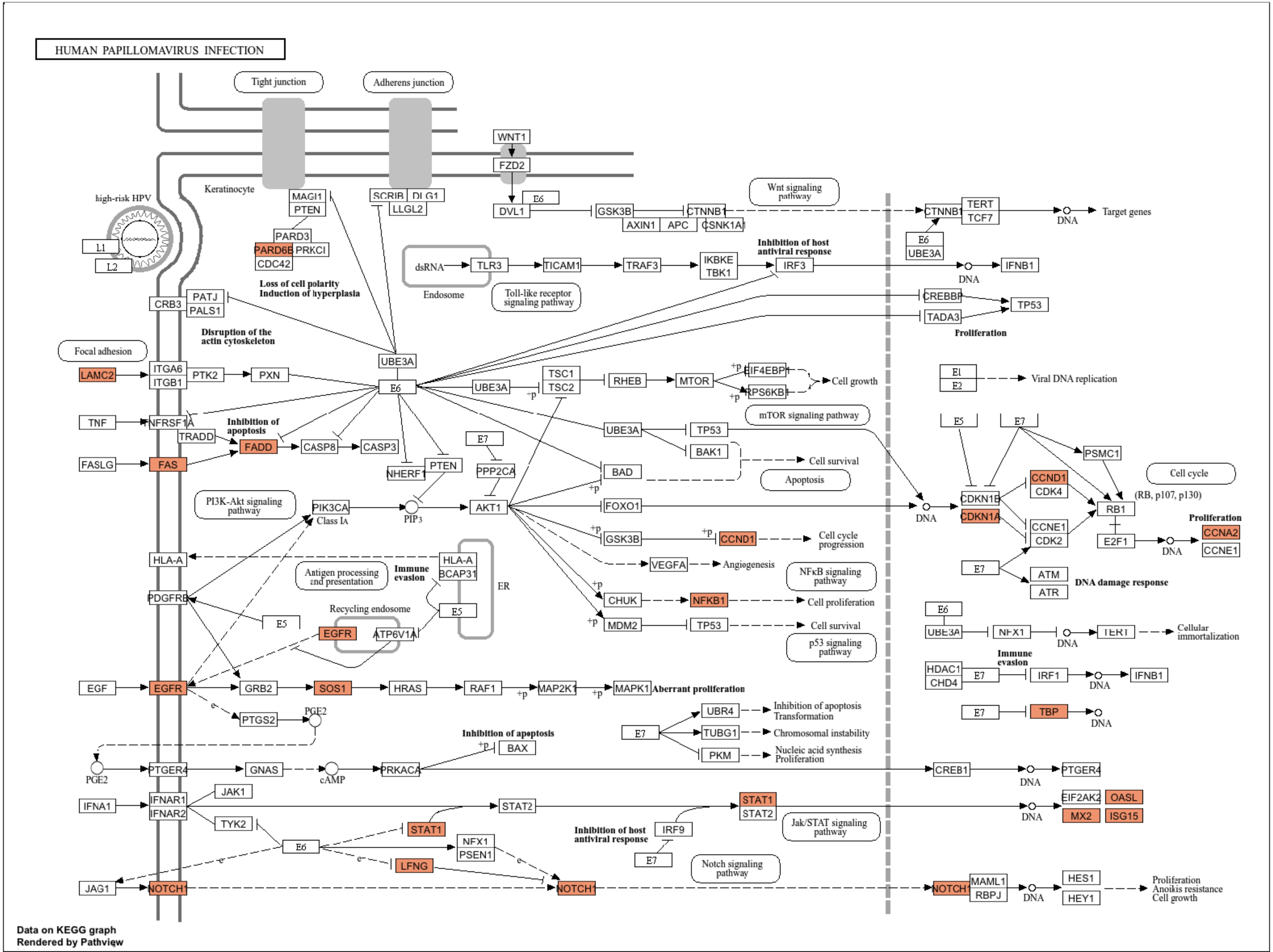

### miR-146a-5p | Hepatitis B (hsa05161)

targeted (Stage 3, ovarian-context validated targets): 14 on map / 14 in pathway gene set | p.adj = 1.1e-08

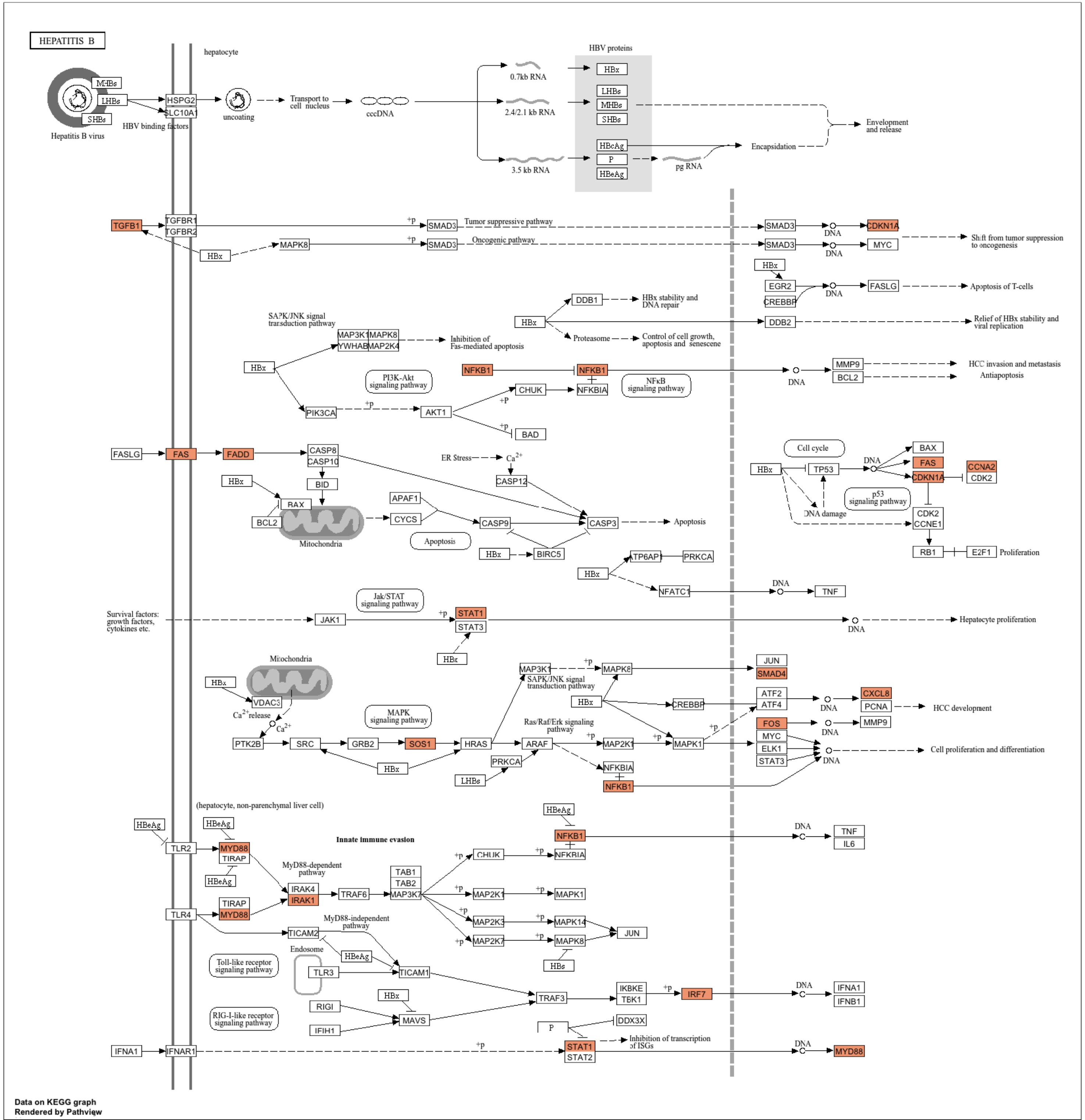

### miR-146a-5p | Toll-like receptor signaling pathway (hsa04620)

targeted (Stage 3, ovarian-context validated targets): 12 on map / 12 in pathway gene set | p.adj = 1.1e-08

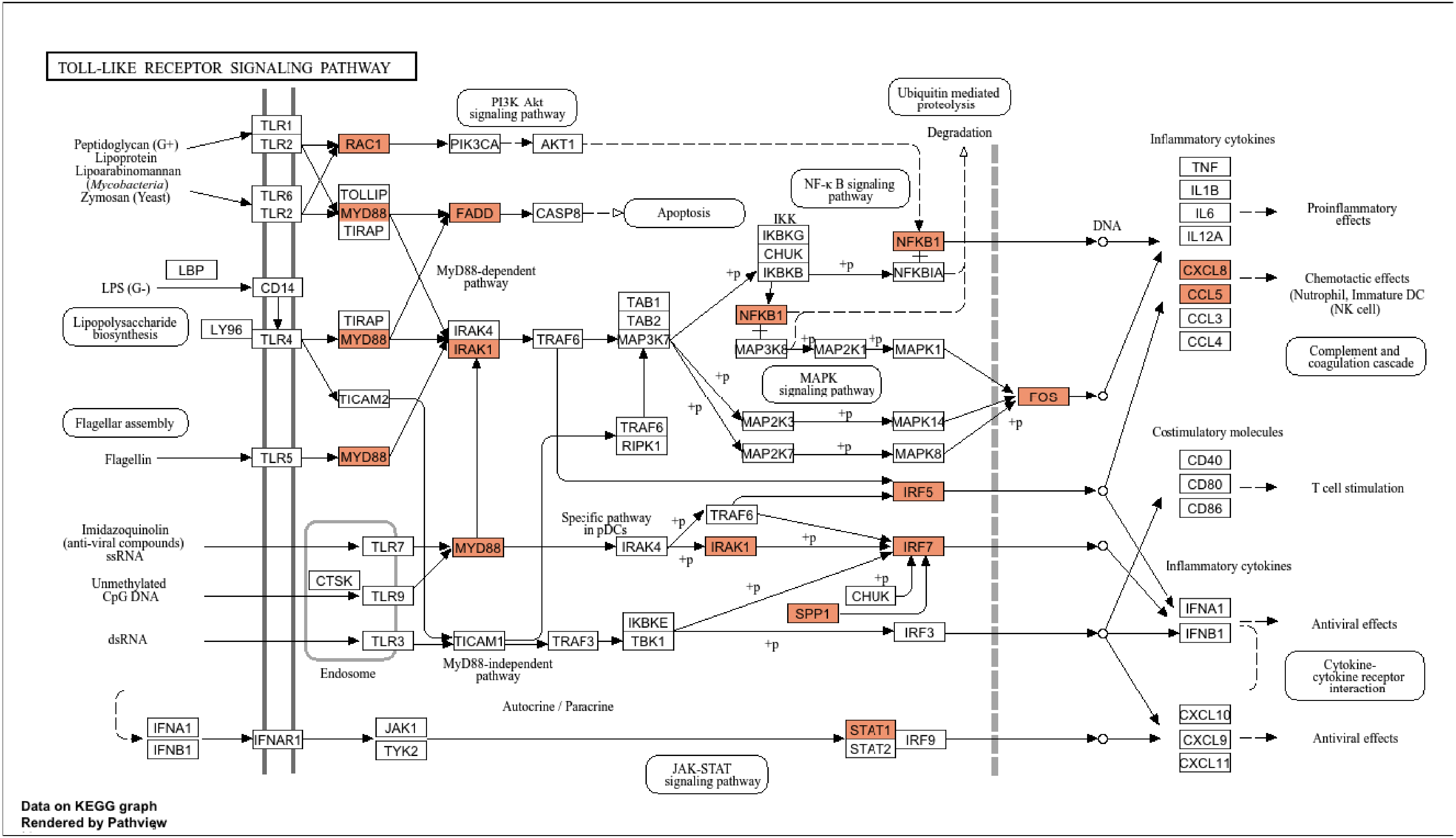

### miR-146a-5p | Human cytomegalovirus infection (hsa05163)

targeted (Stage 3, ovarian-context validated targets): 14 on map / 14 in pathway gene set | p.adj = 4.1e-07

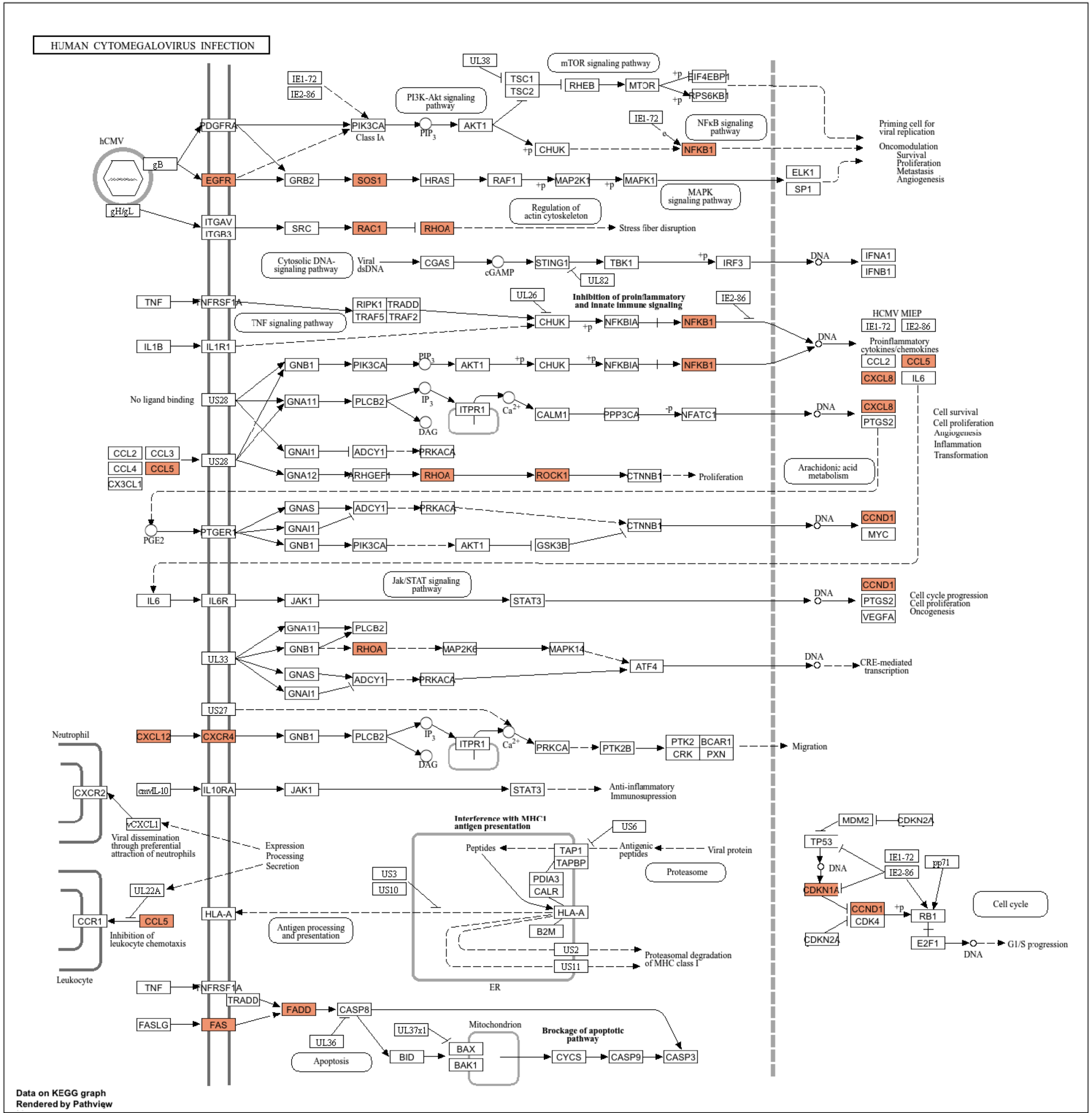

### miR-146a-5p | Hepatitis C (hsa05160)

targeted (Stage 3, ovarian-context validated targets): 12 on map / 12 in pathway gene set | p.adj = 4.1e-07

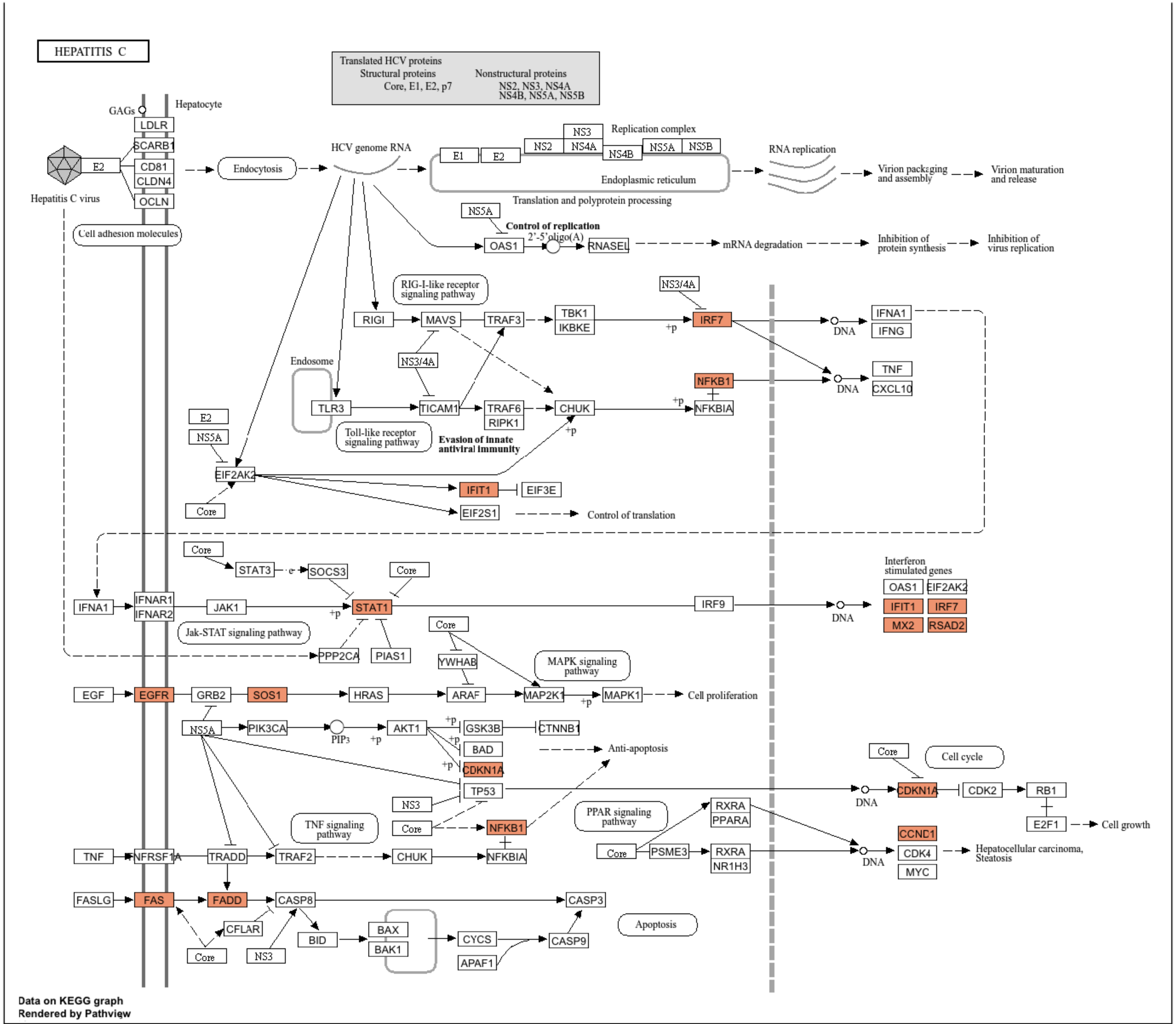

### miR-146a-5p | Pathogenic Escherichia coli infection (hsa05130)

targeted (Stage 3, ovarian-context validated targets): 13 on map / 13 in pathway gene set | p.adj = 6.5e-07

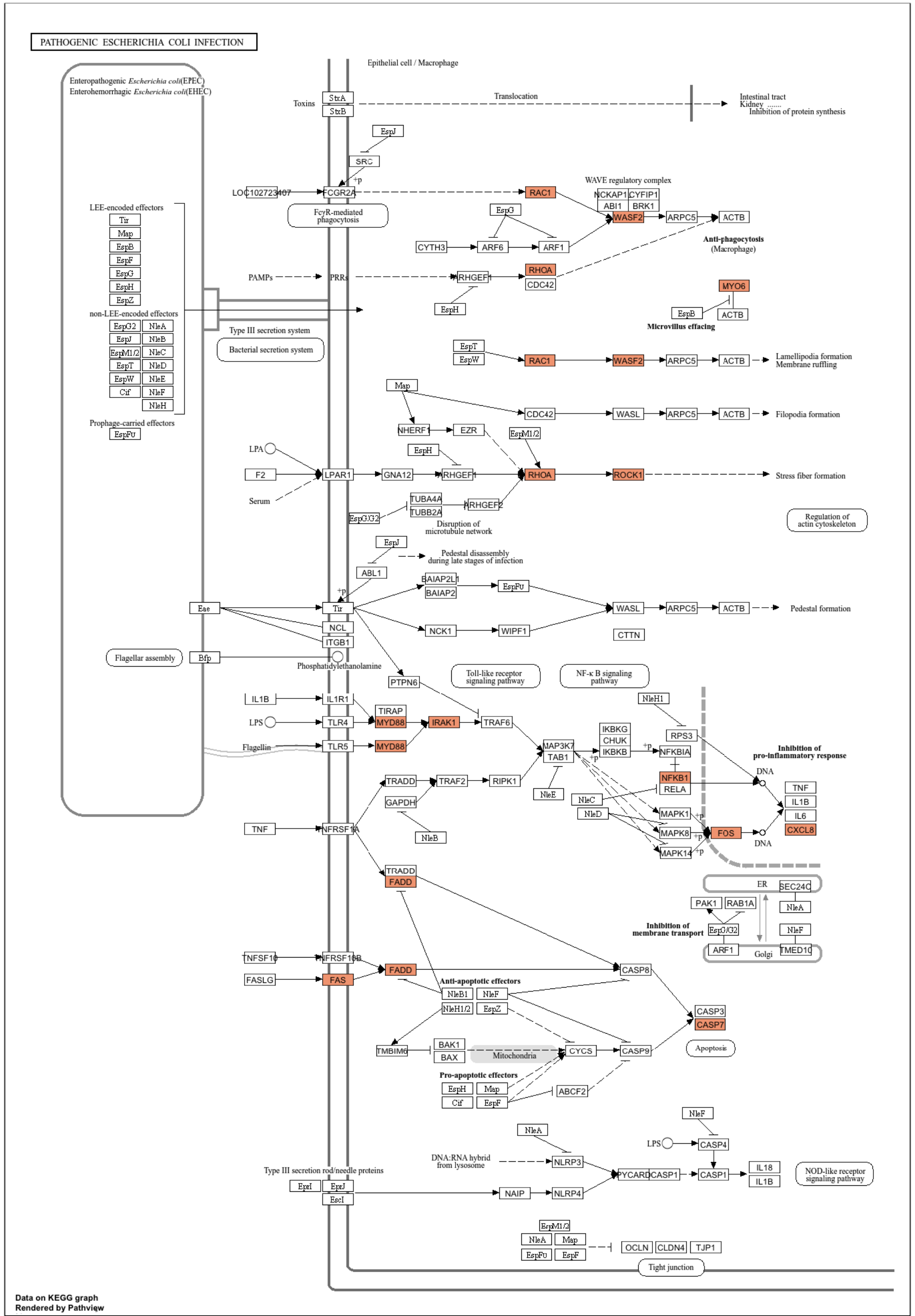

### miR-146a-5p | Epstein-Barr virus infection (hsa05169)

targeted (Stage 3, ovarian-context validated targets): 13 on map / 13 in pathway gene set | p.adj = 6.7e-07

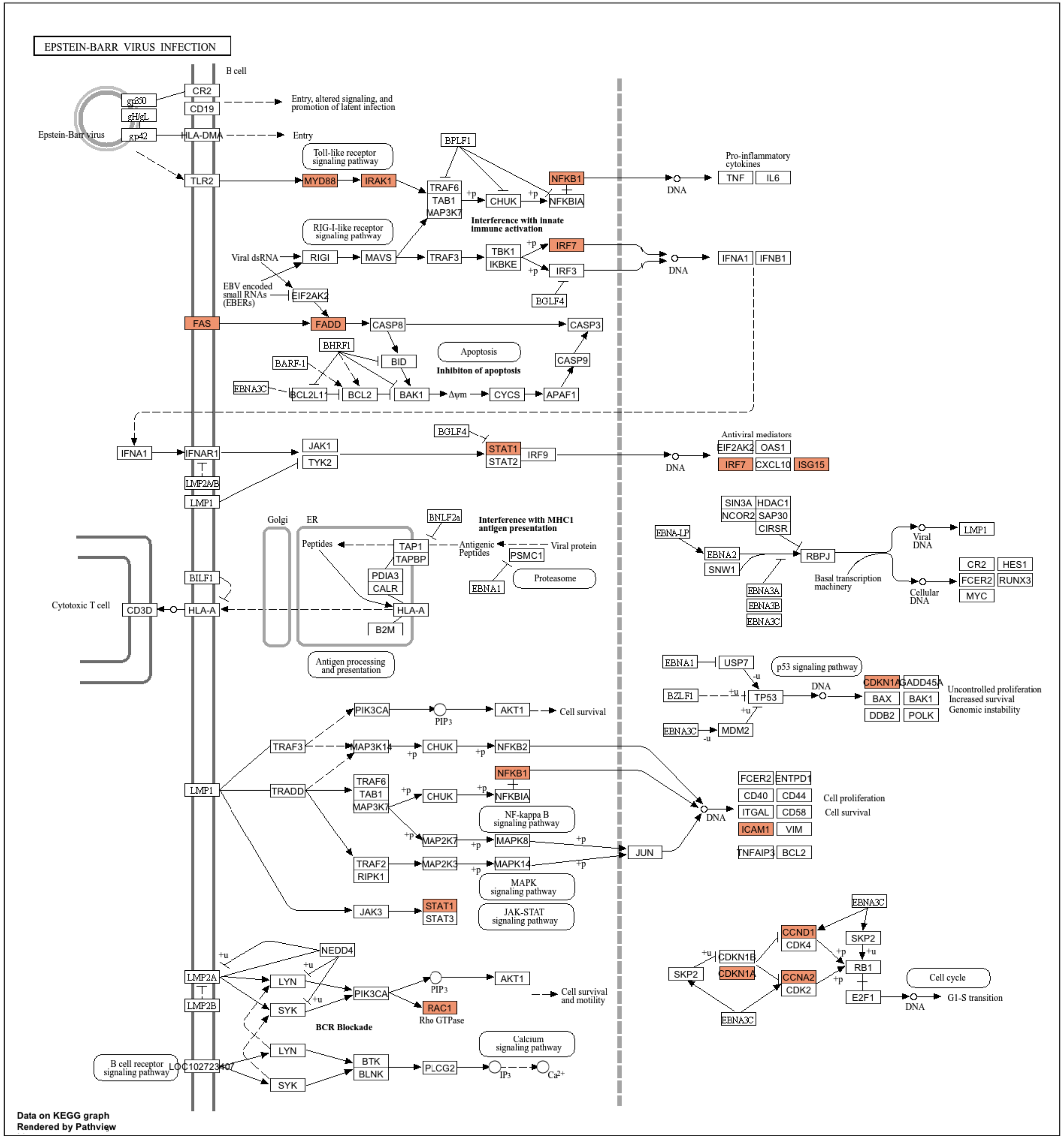

### miR-146a-5p | Measles (hsa05162)

targeted (Stage 3, ovarian-context validated targets): 11 on map / 11 in pathway gene set | p.adj = 6.7e-07

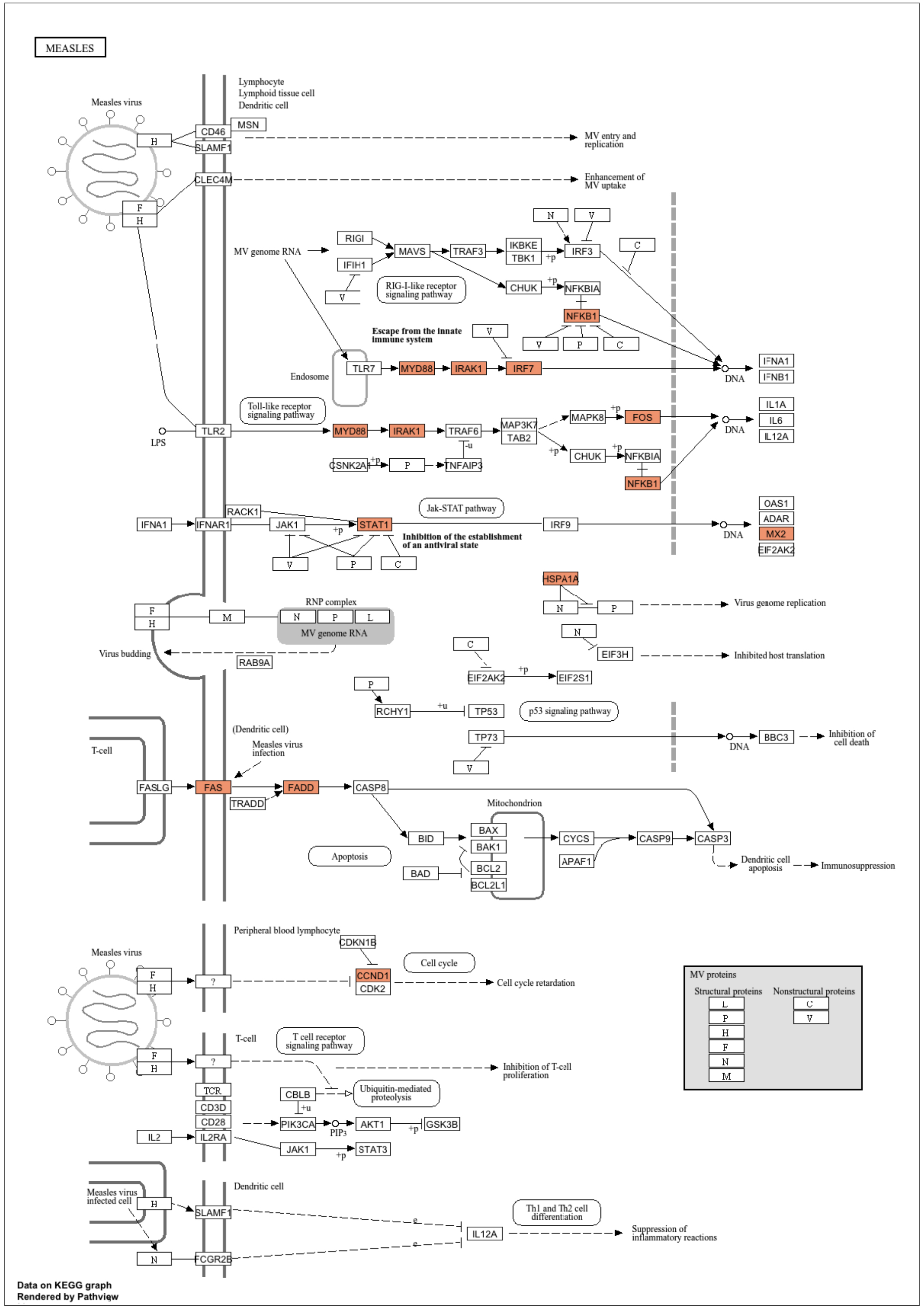

### miR-146a-5p | Lipid and atherosclerosis (hsa05417)

targeted (Stage 3, ovarian-context validated targets): 13 on map / 13 in pathway gene set | p.adj = 1e-06

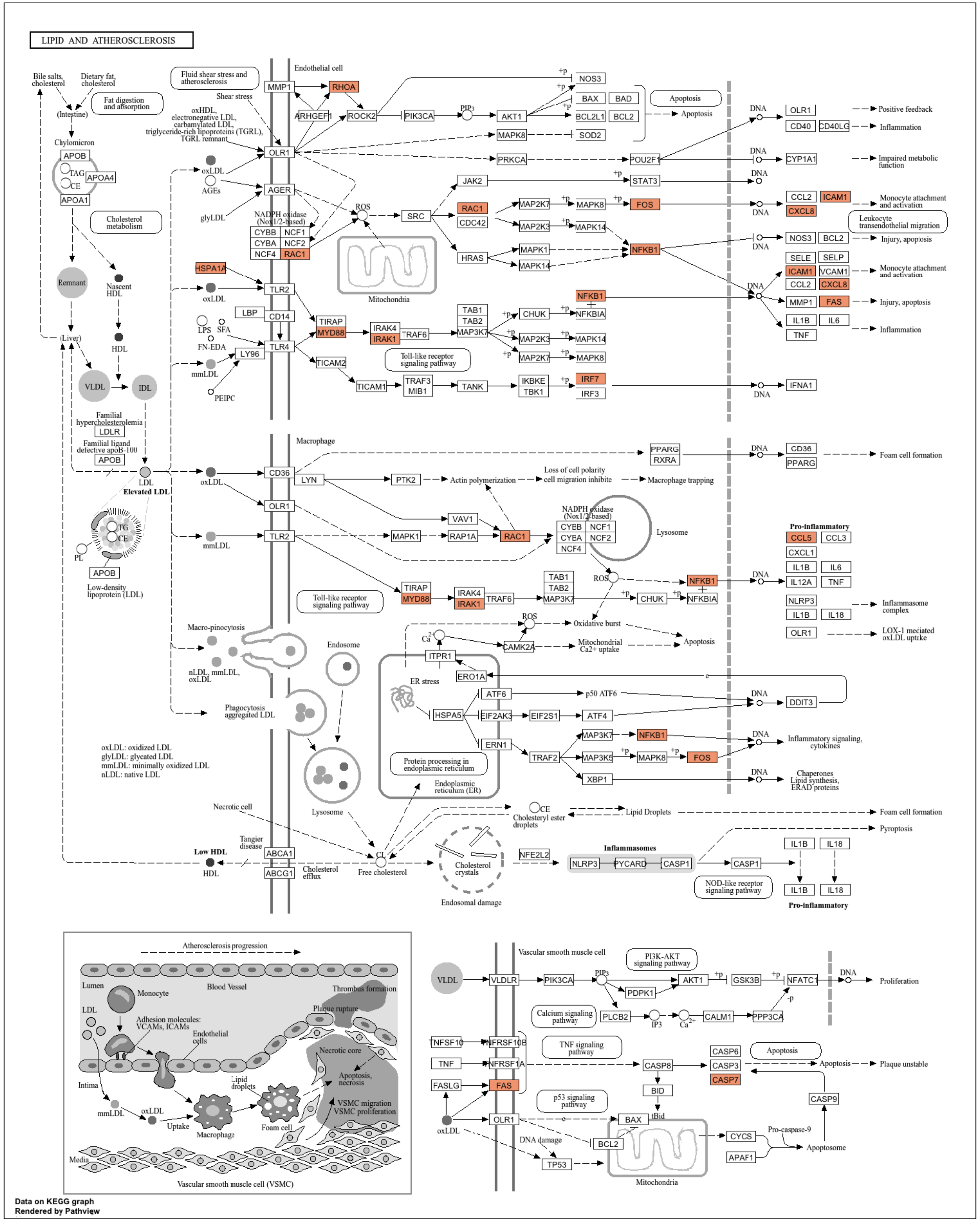

### miR-146a-5p | Colorectal cancer (hsa05210)

targeted (Stage 3, ovarian-context validated targets): 9 on map / 9 in pathway gene set | p.adj = 1.3e-06

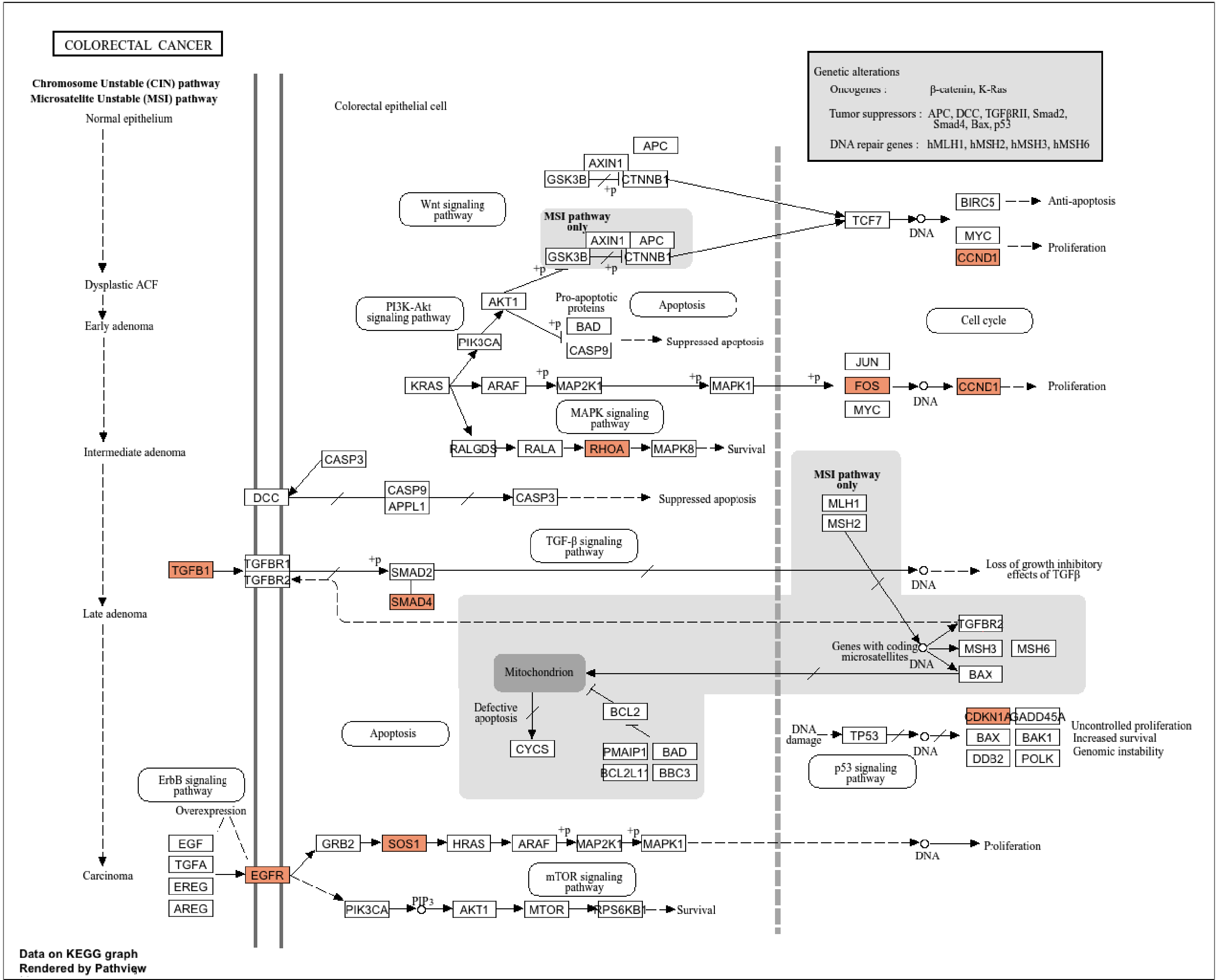

### hsa-miR-29b-3p

Ovarian cancer | Targeted genes highlighted

### miR-29b-3p | Integrin signaling (hsa04518)

targeted (Stage 3, ovarian-context validated targets): 19 on map / 19 in pathway gene set | p.adj = 2.7e-12

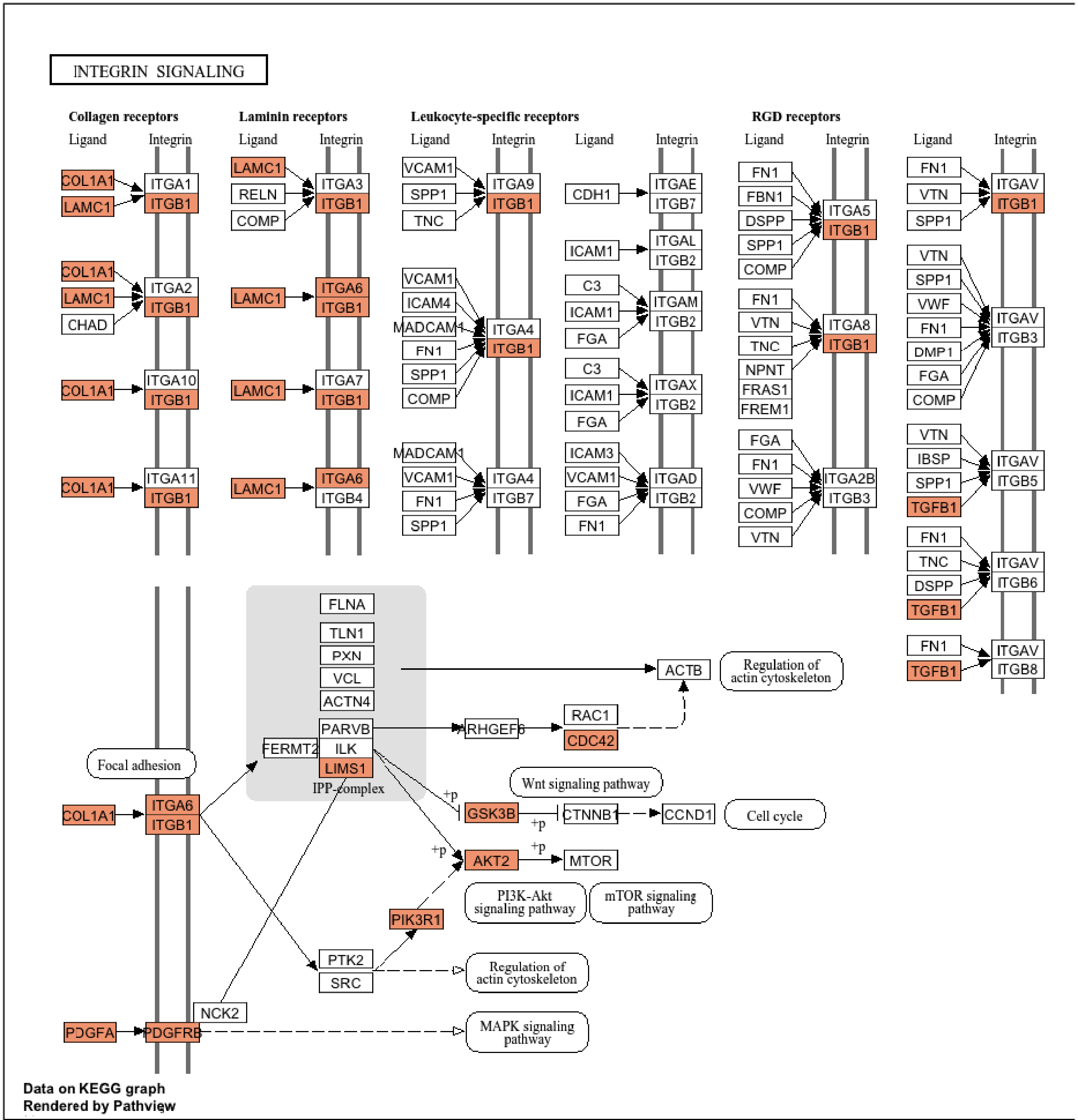

### miR-29b-3p | Focal adhesion (hsa04510)

targeted (Stage 3, ovarian-context validated targets): 19 on map / 19 in pathway gene set | p.adj = 2.1e-10

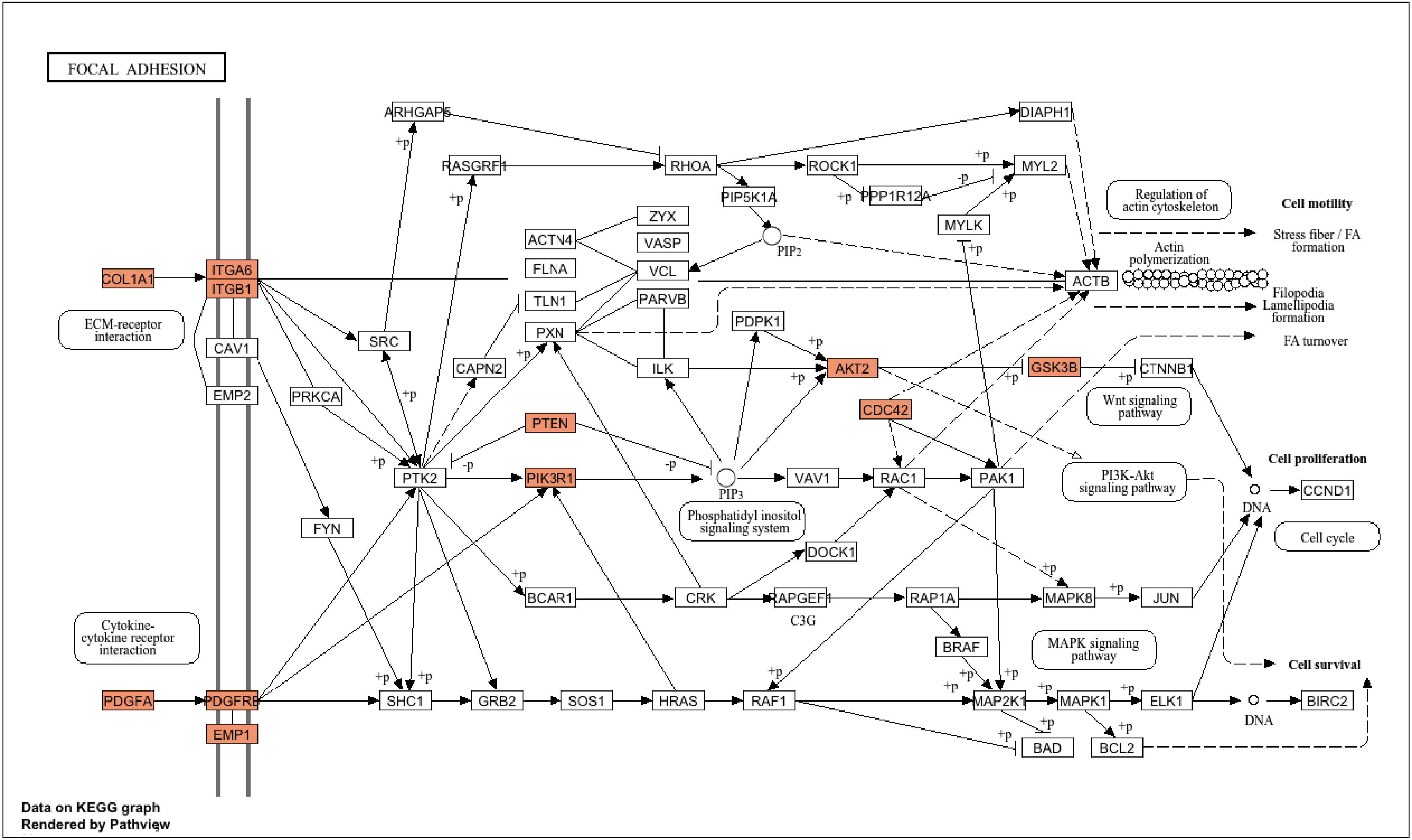

### miR-29b-3p | PI3K-Akt signaling pathway (hsa04151)

targeted (Stage 3, ovarian-context validated targets): 24 on map / 24 in pathway gene set | p.adj = 2.4e-10

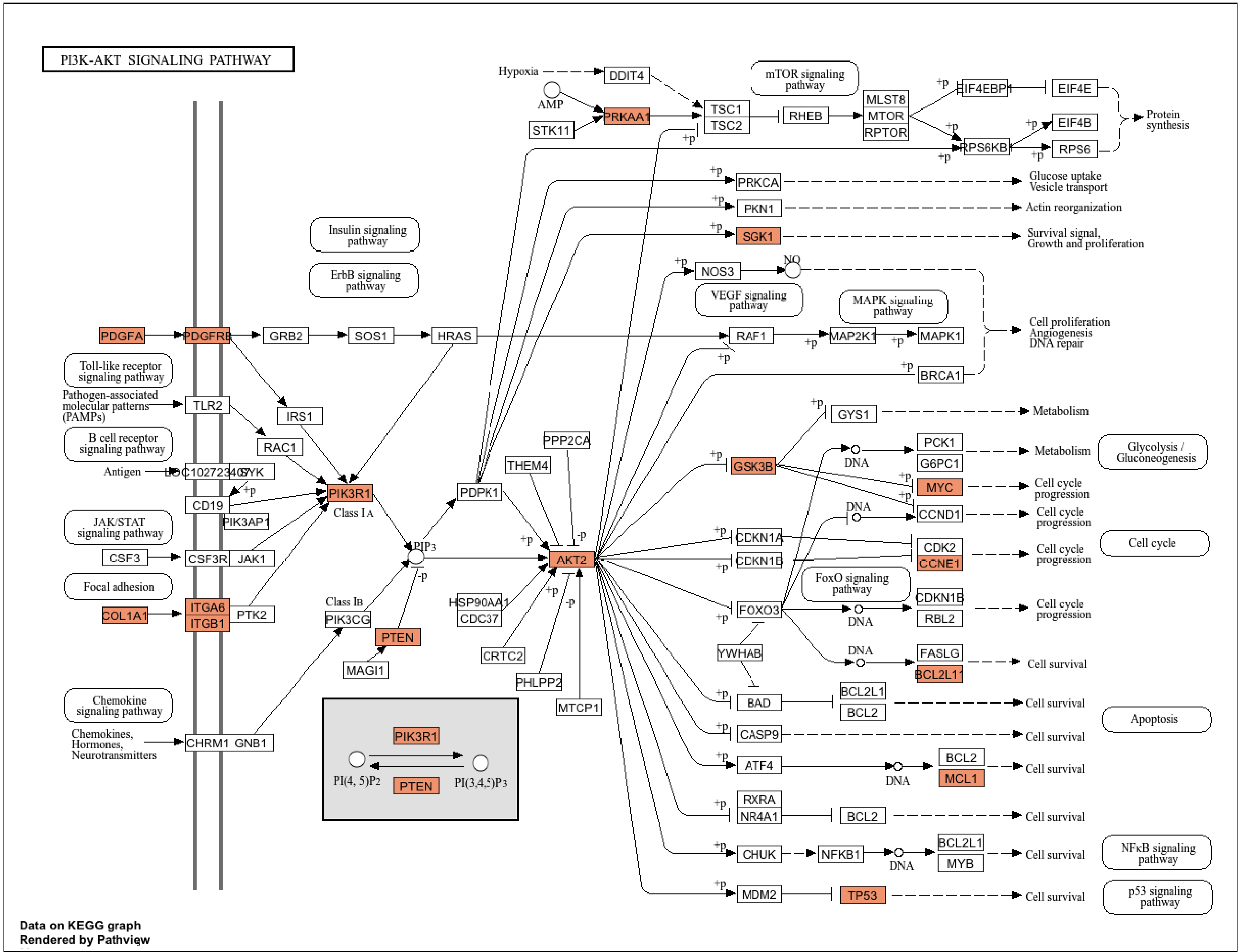

### miR-29b-3p | Small cell lung cancer (hsa05222)

targeted (Stage 3, ovarian-context validated targets): 12 on map / 12 in pathway gene set | p.adj = 4.1e-08

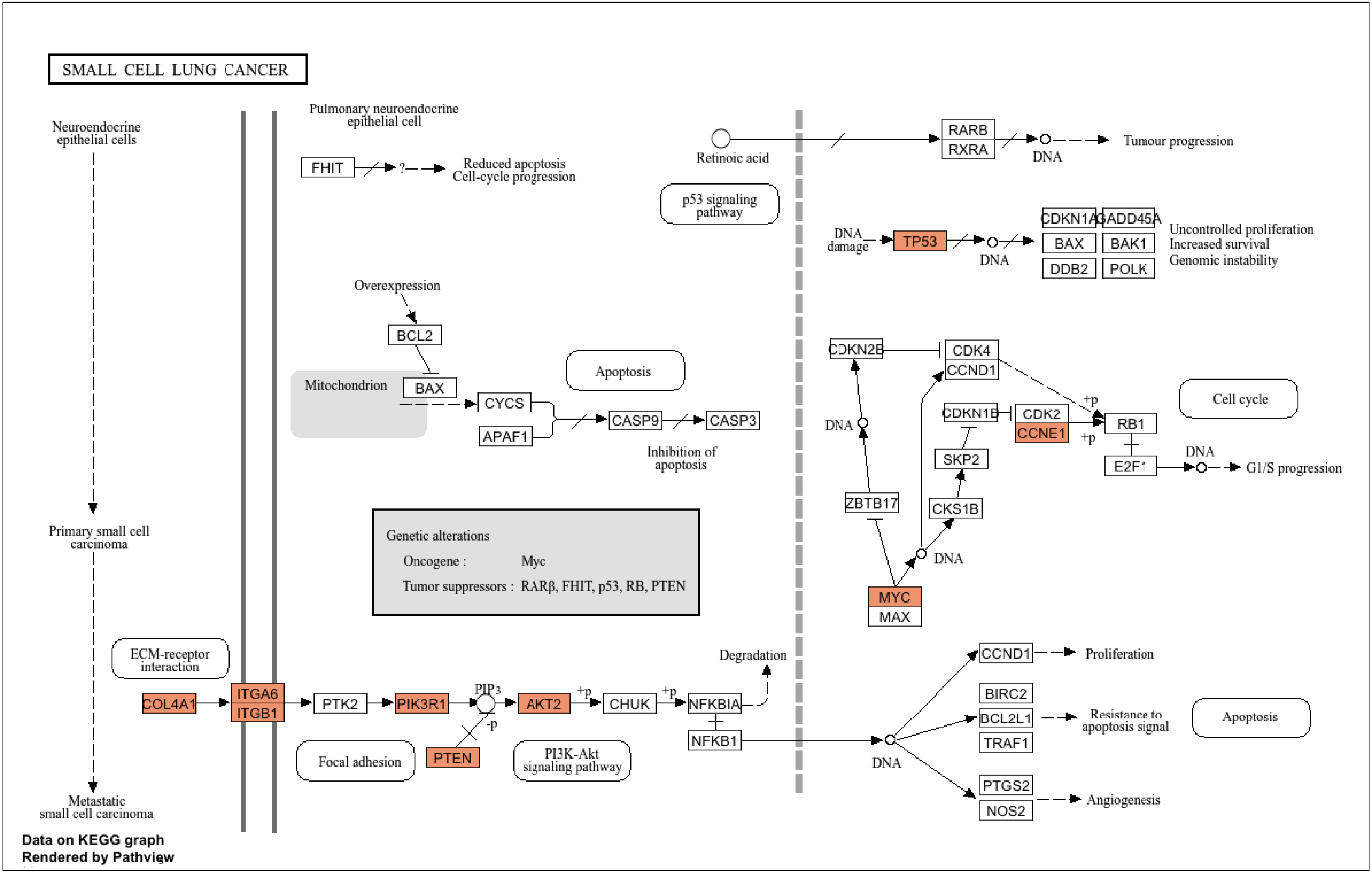

### miR-29b-3p | Human papillomavirus infection (hsa05165)

targeted (Stage 3, ovarian-context validated targets): 20 on map / 20 in pathway gene set | p.adj = 6.2e-08

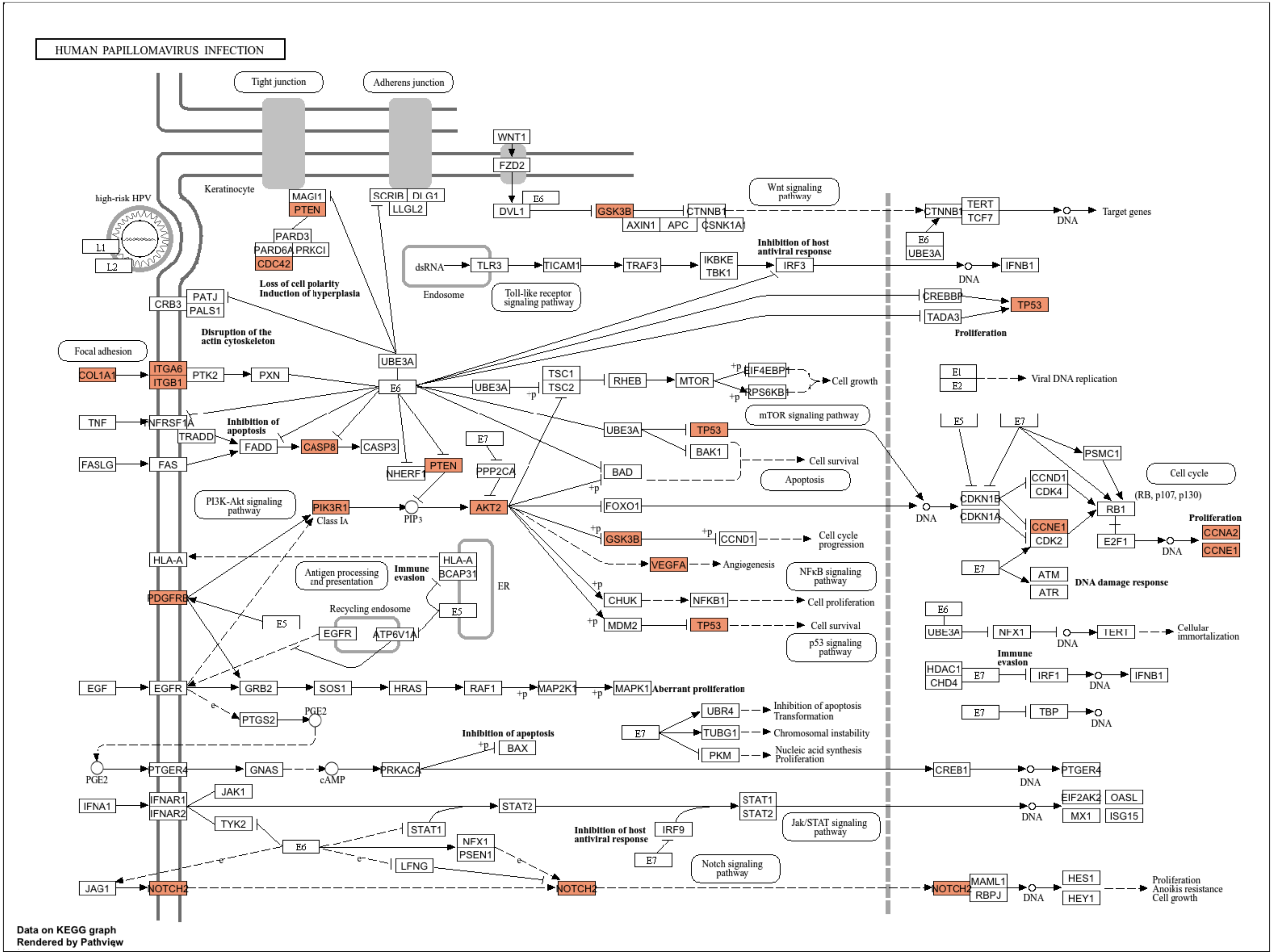

### miR-29b-3p | AGE-RAGE signaling pathway in diabetic complications (hsa04933)

targeted (Stage 3, ovarian-context validated targets): 12 on map / 12 in pathway gene set | p.adj = 6.2e-08

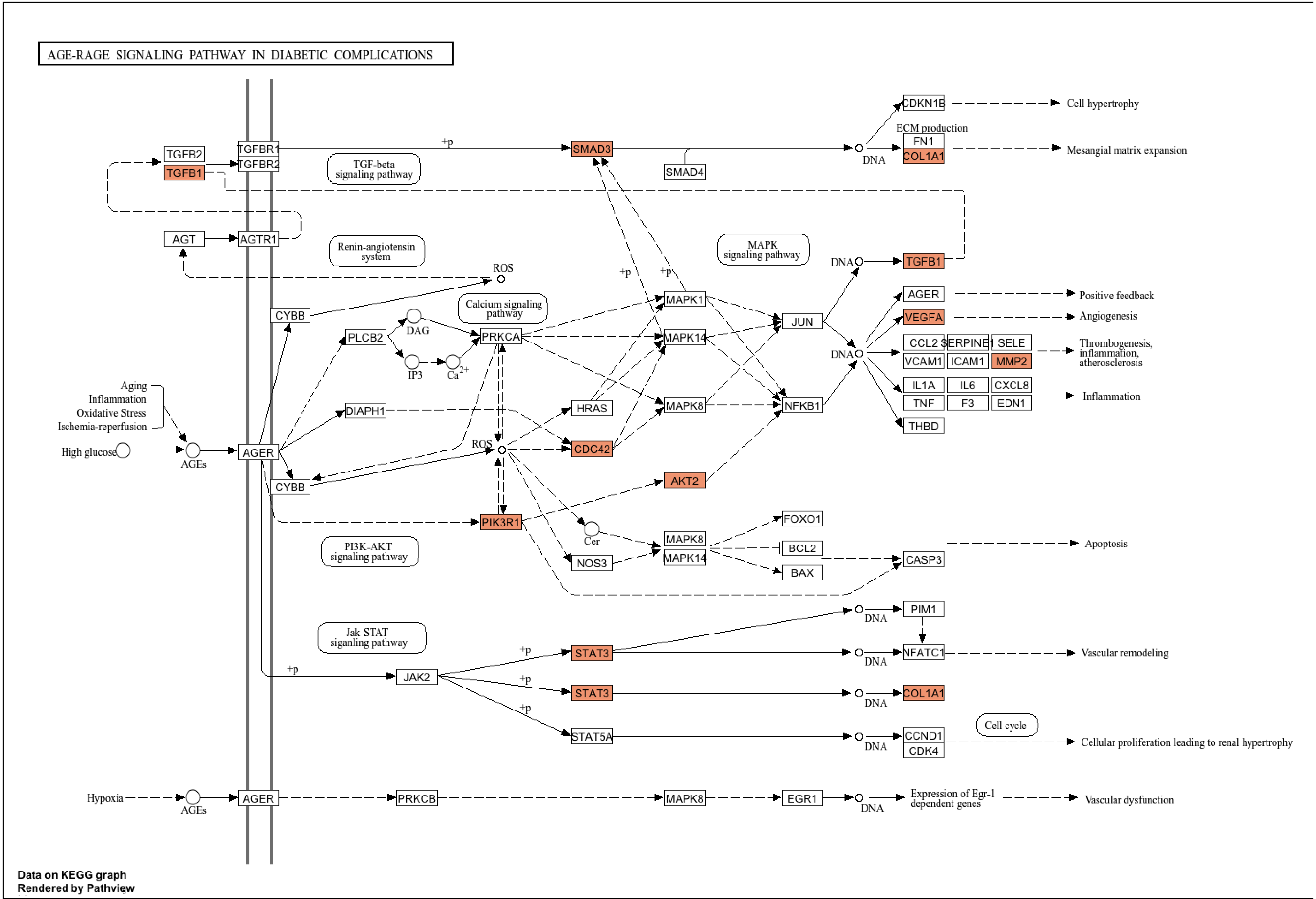

### miR-29b-3p | EGFR tyrosine kinase inhibitor resistance (hsa01521)

targeted (Stage 3, ovarian-context validated targets): 11 on map / 11 in pathway gene set | p.adj = 6.2e-08

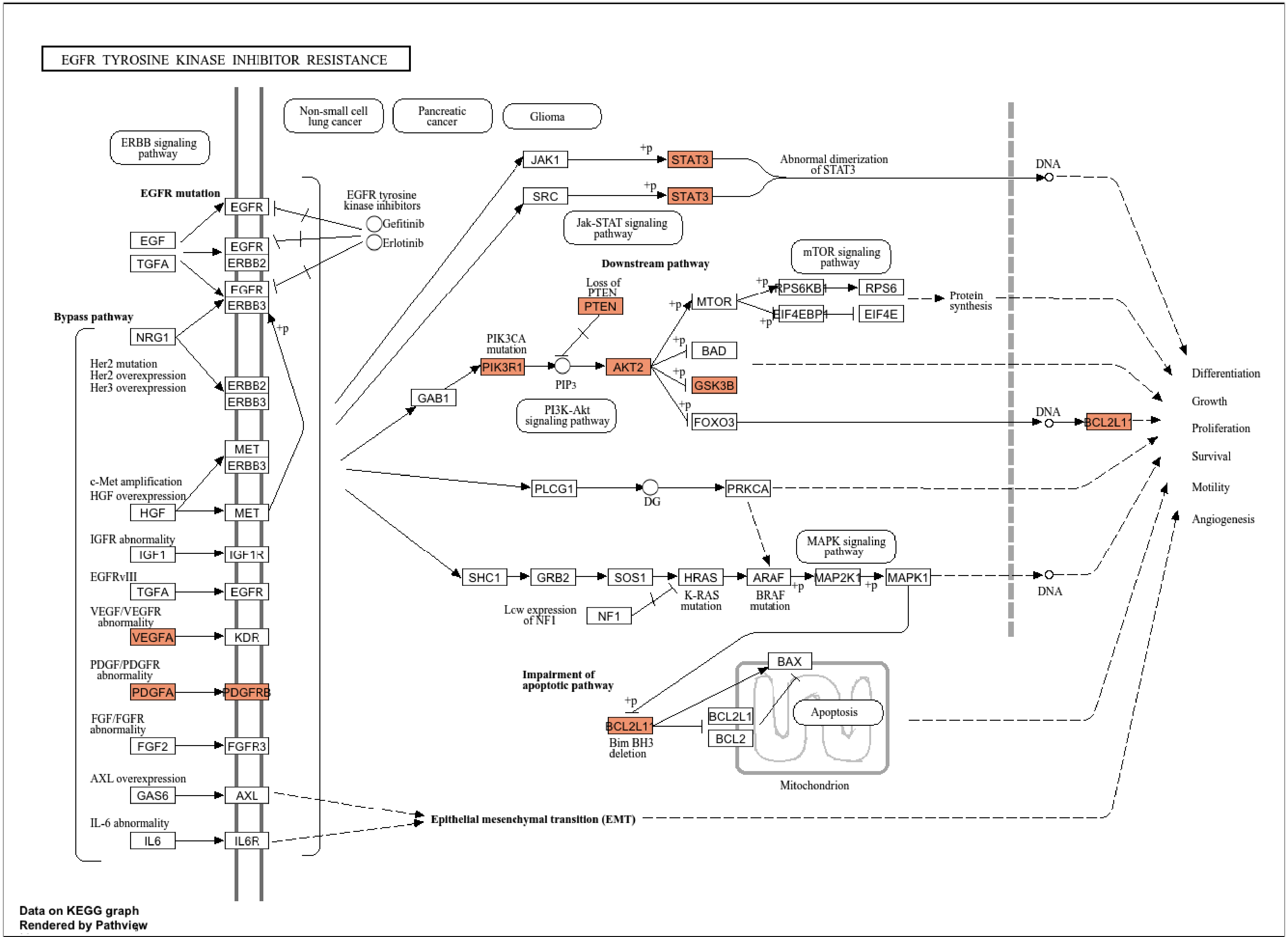

### miR-29b-3p | MicroRNAs in cancer (hsa05206)

targeted (Stage 3, ovarian-context validated targets): 18 on map / 18 in pathway gene set | p.adj = 9.8e-07

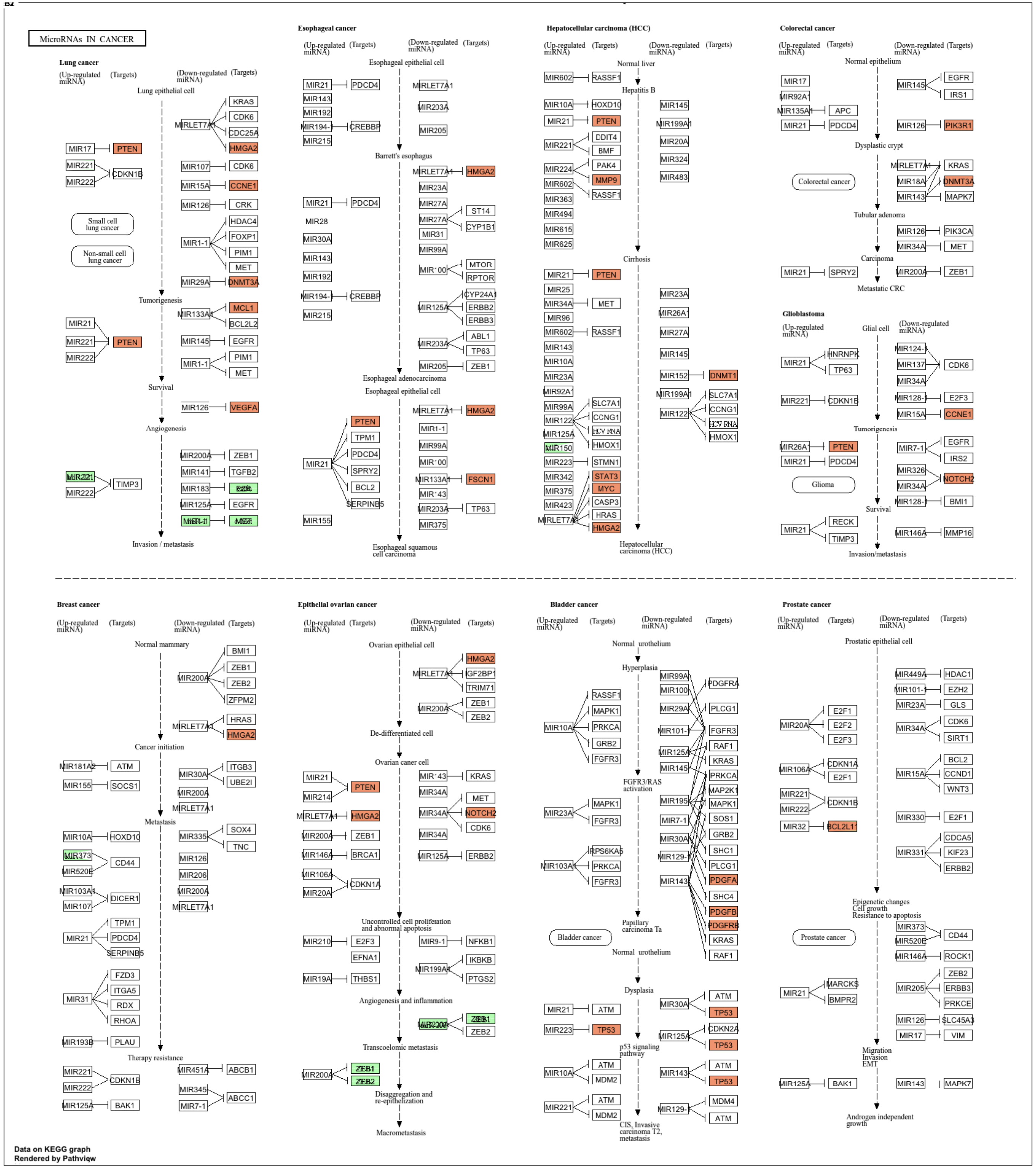

### miR-29b-3p | Prostate cancer (hsa05215)

targeted (Stage 3, ovarian-context validated targets): 11 on map / 11 in pathway gene set | p.adj = 9.9e-07

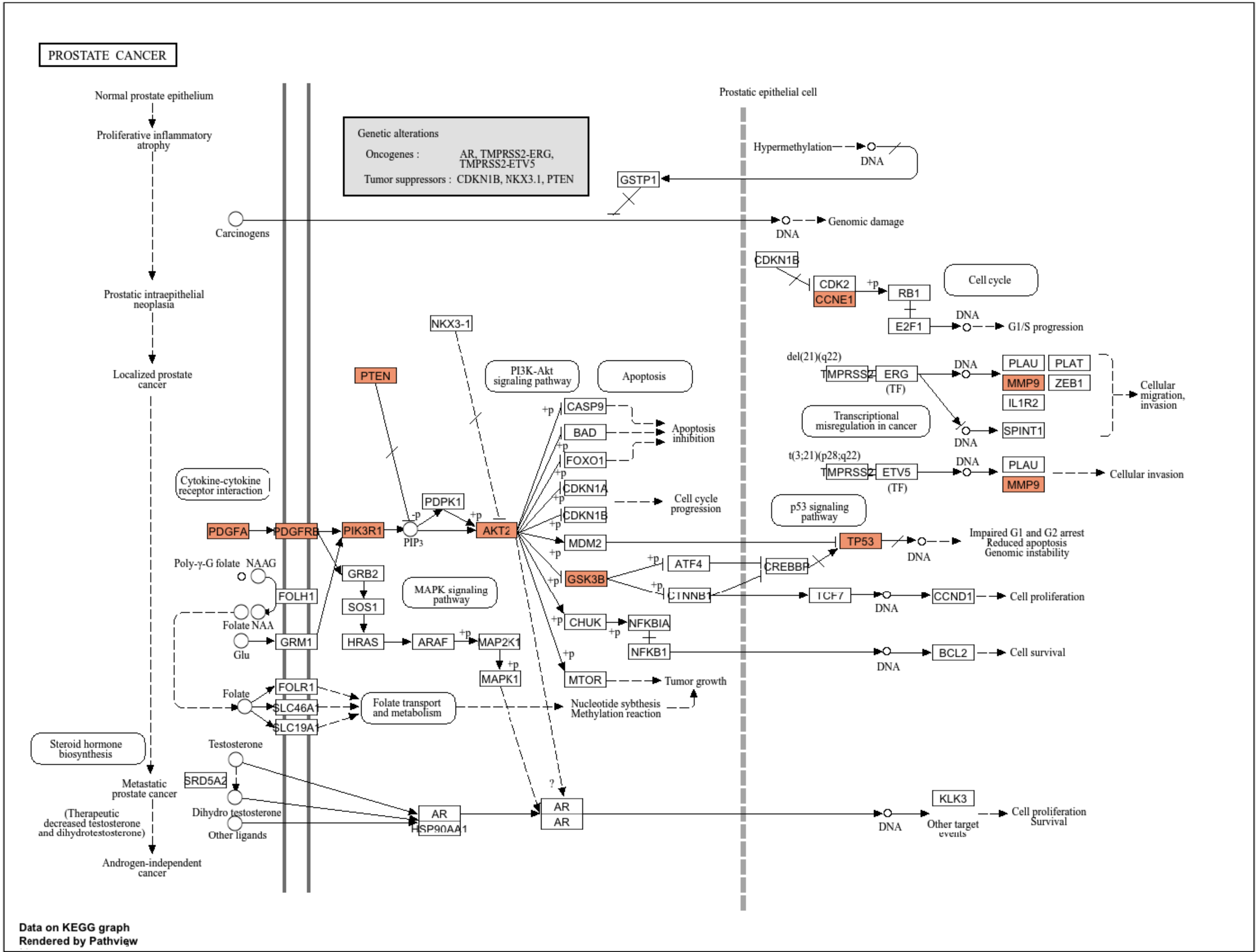

**miR-29b-3p | Hepatitis B (hsa05161)**

targeted (Stage 3, ovarian-context validated targets): 13 on map / 13 in pathway gene set | p.adj = 1.2e-06

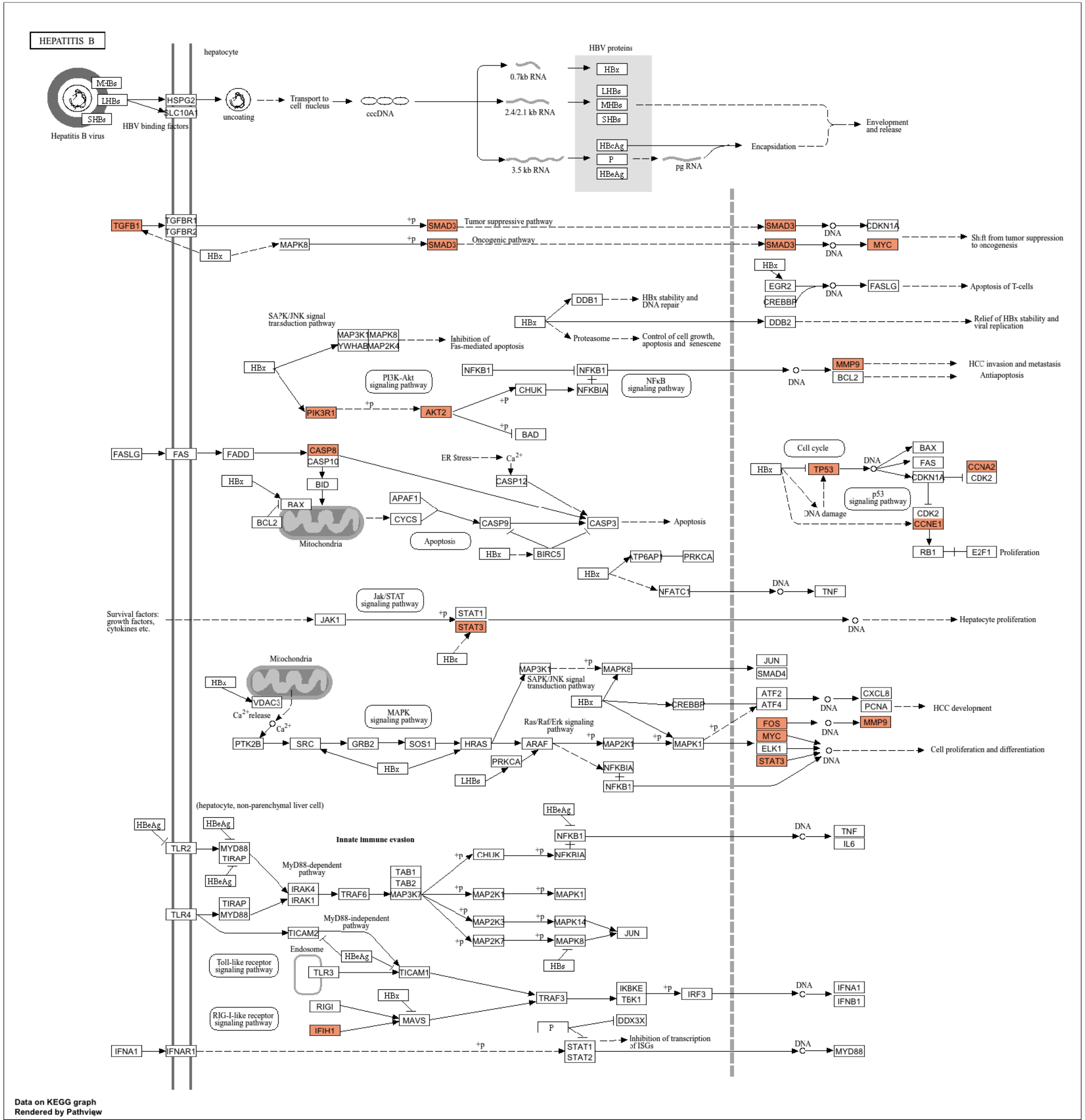

### hsa-miR-28-5p

Ovarian cancer | Targeted genes highlighted

### miR-28-5p | Human T-cell leukemia virus 1 infection (hsa05166)

targeted (Stage 3, ovarian-context validated targets): 8 on map / 8 in pathway gene set | p.adj = 0.0012

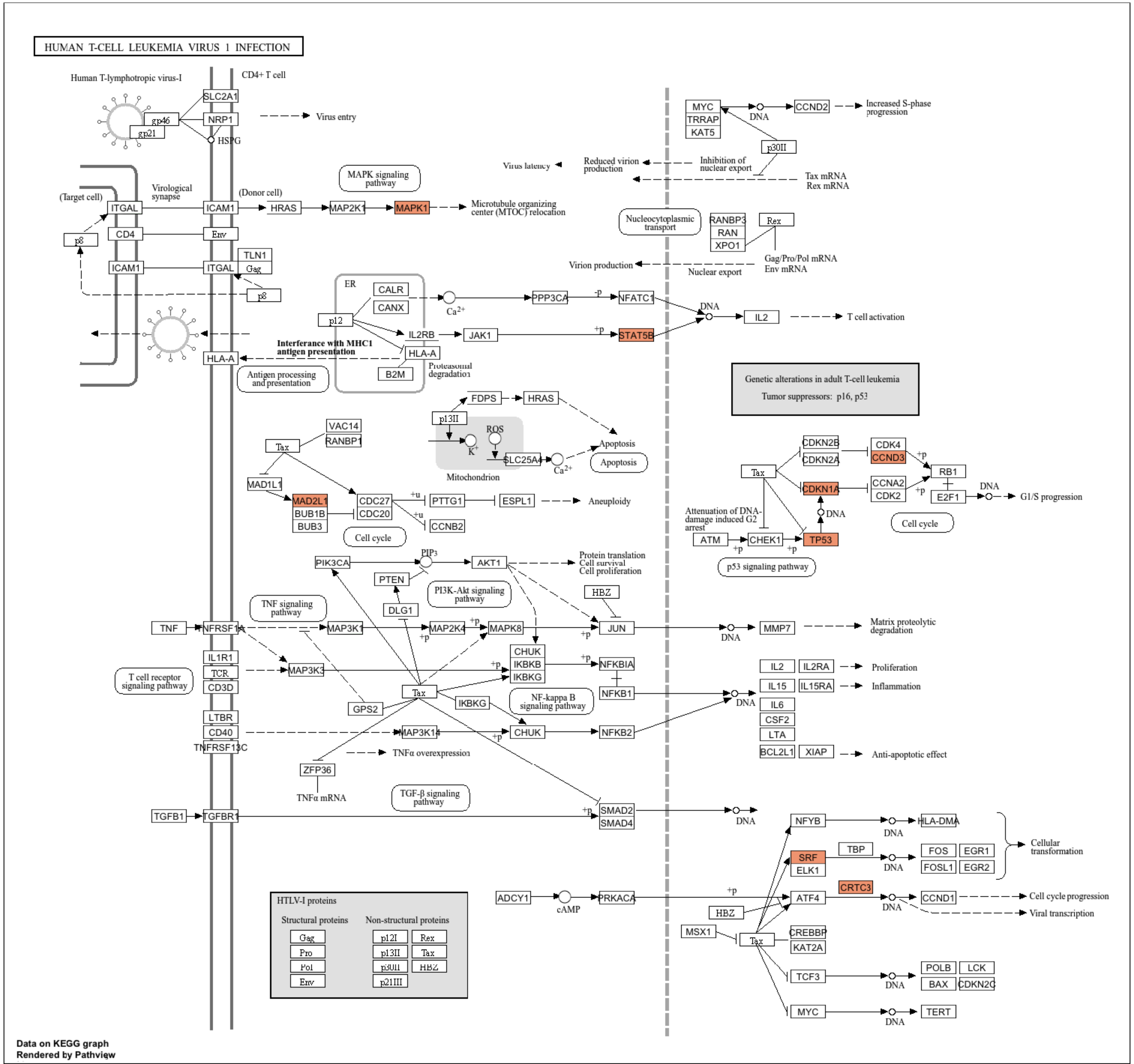

### miR-28-5p | Thyroid cancer (hsa05216)

targeted (Stage 3, ovarian-context validated targets): 4 on map / 4 in pathway gene set | p.adj = 0.002

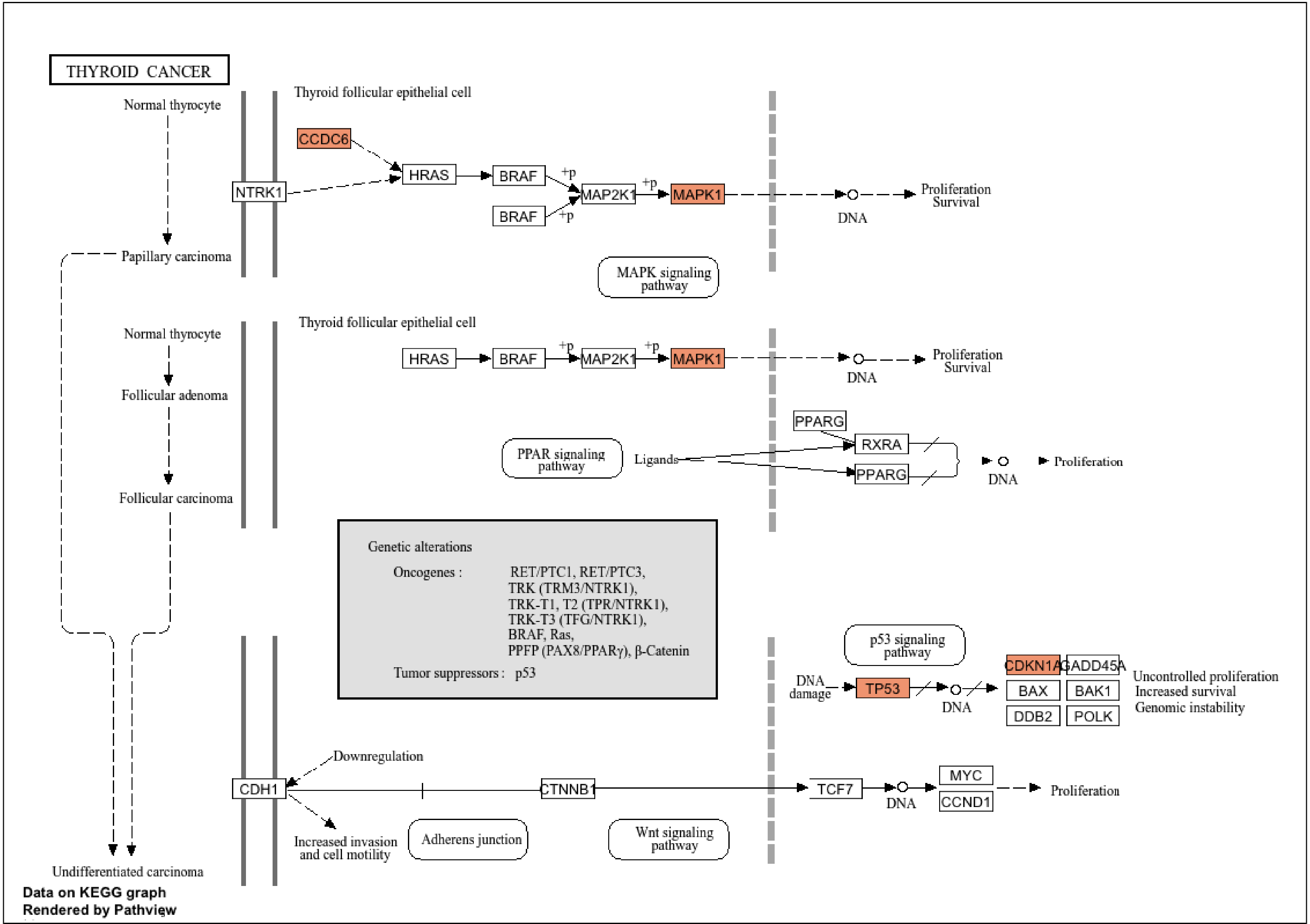

### miR-28-5p | Cellular senescence (hsa04218)

targeted (Stage 3, ovarian-context validated targets): 6 on map / 6 in pathway gene set | p.adj = 0.004

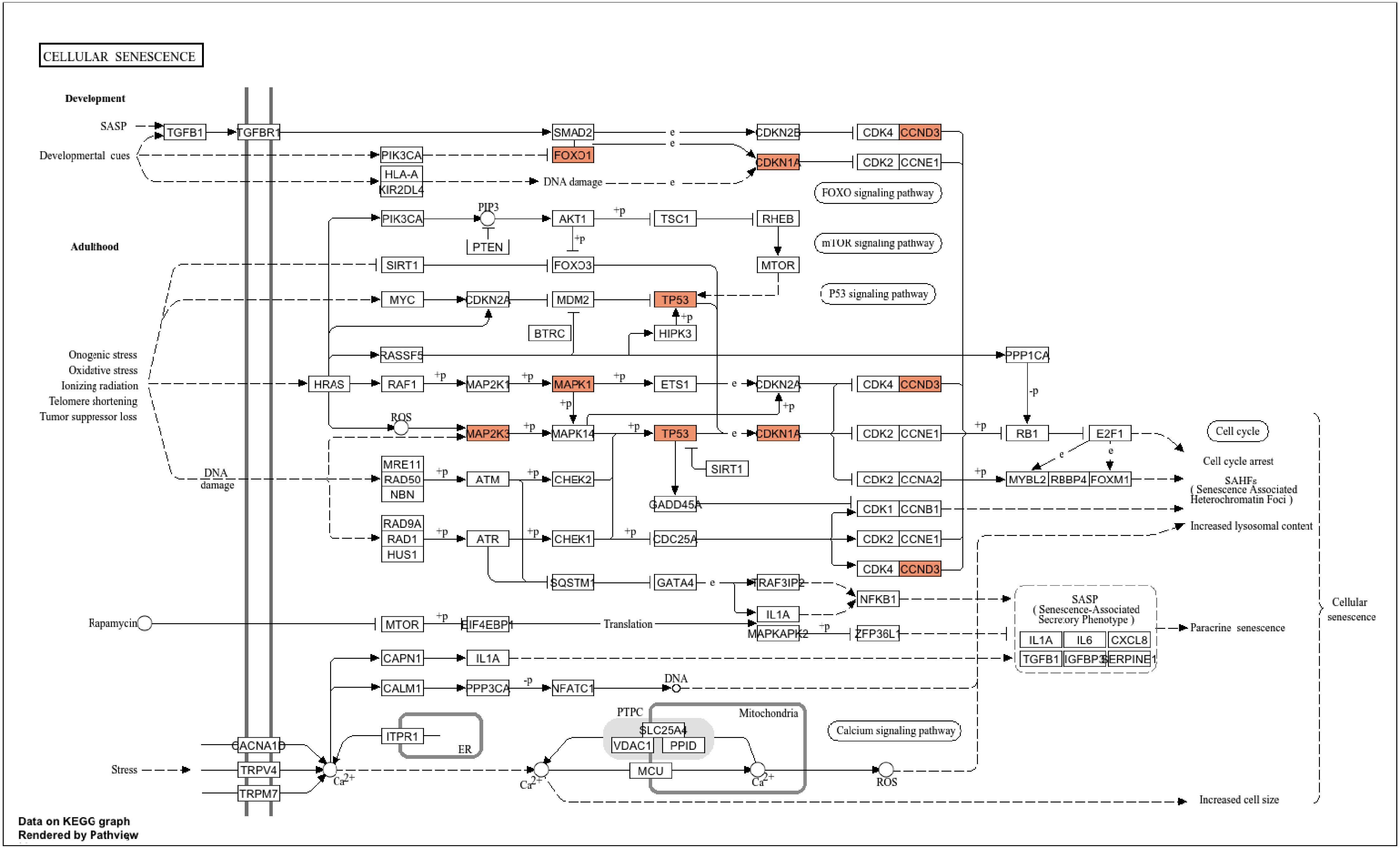

### miR-28-5p | Hepatitis B (hsa05161)

targeted (Stage 3, ovarian-context validated targets): 6 on map / 6 in pathway gene set | p.adj = 0.004

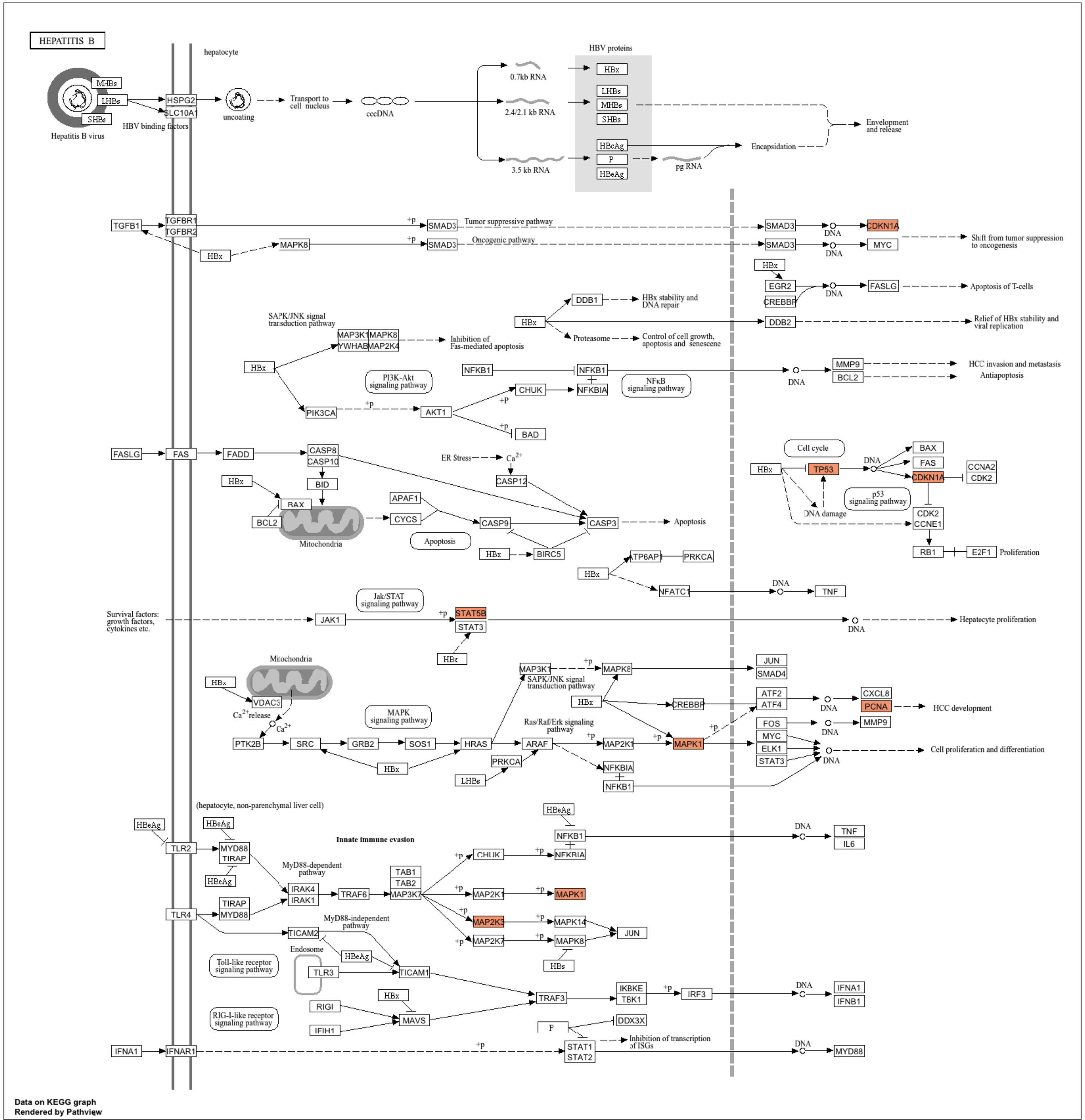

### miR-28-5p | Viral carcinogenesis (hsa05203)

targeted (Stage 3, ovarian-context validated targets): 6 on map / 6 in pathway gene set | p.adj = 0.0099

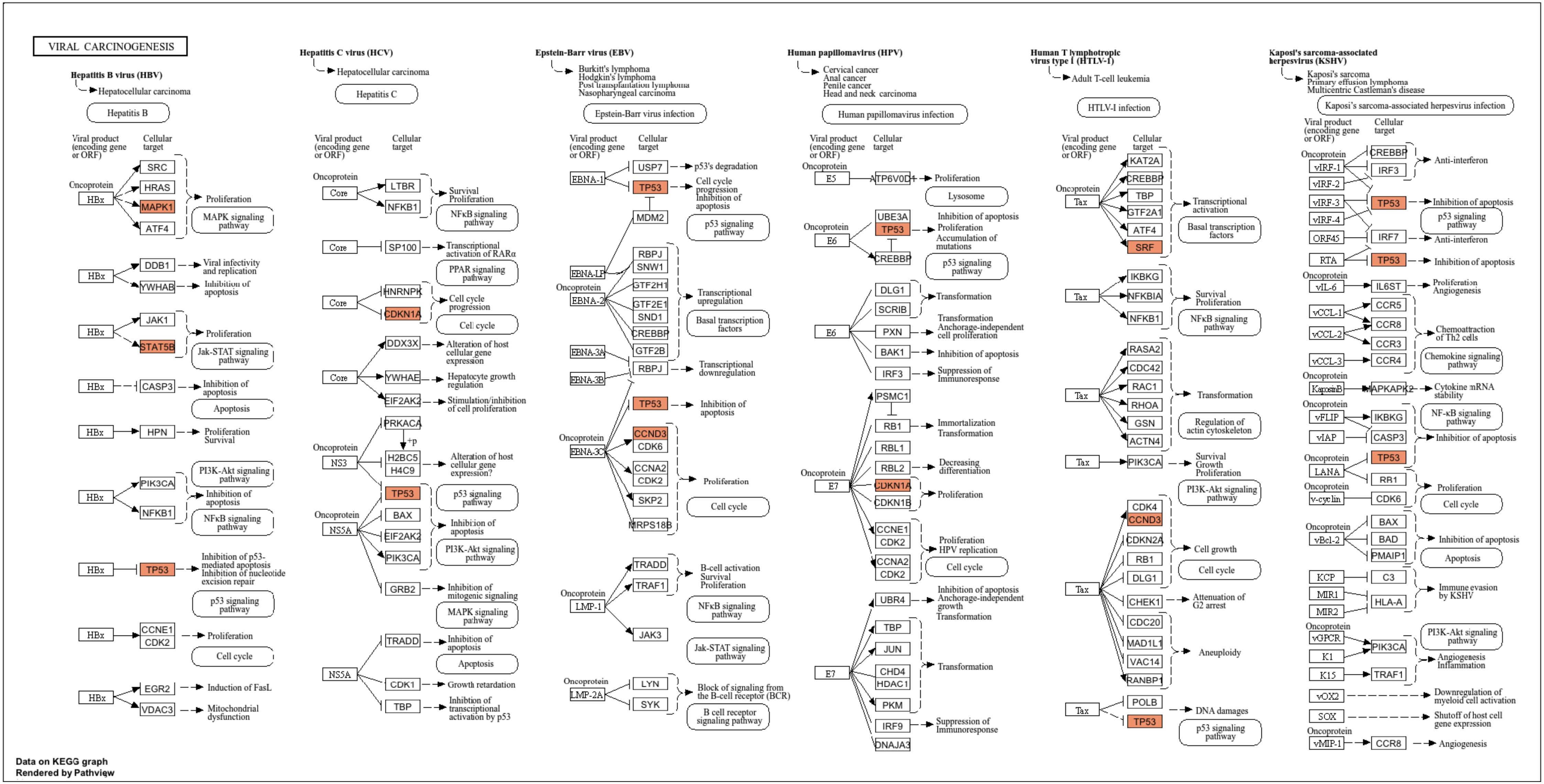

### miR-28-5p | Non-small cell lung cancer (hsa05223)

targeted (Stage 3, ovarian-context validated targets): 4 on map / 4 in pathway gene set | p.adj = 0.0099

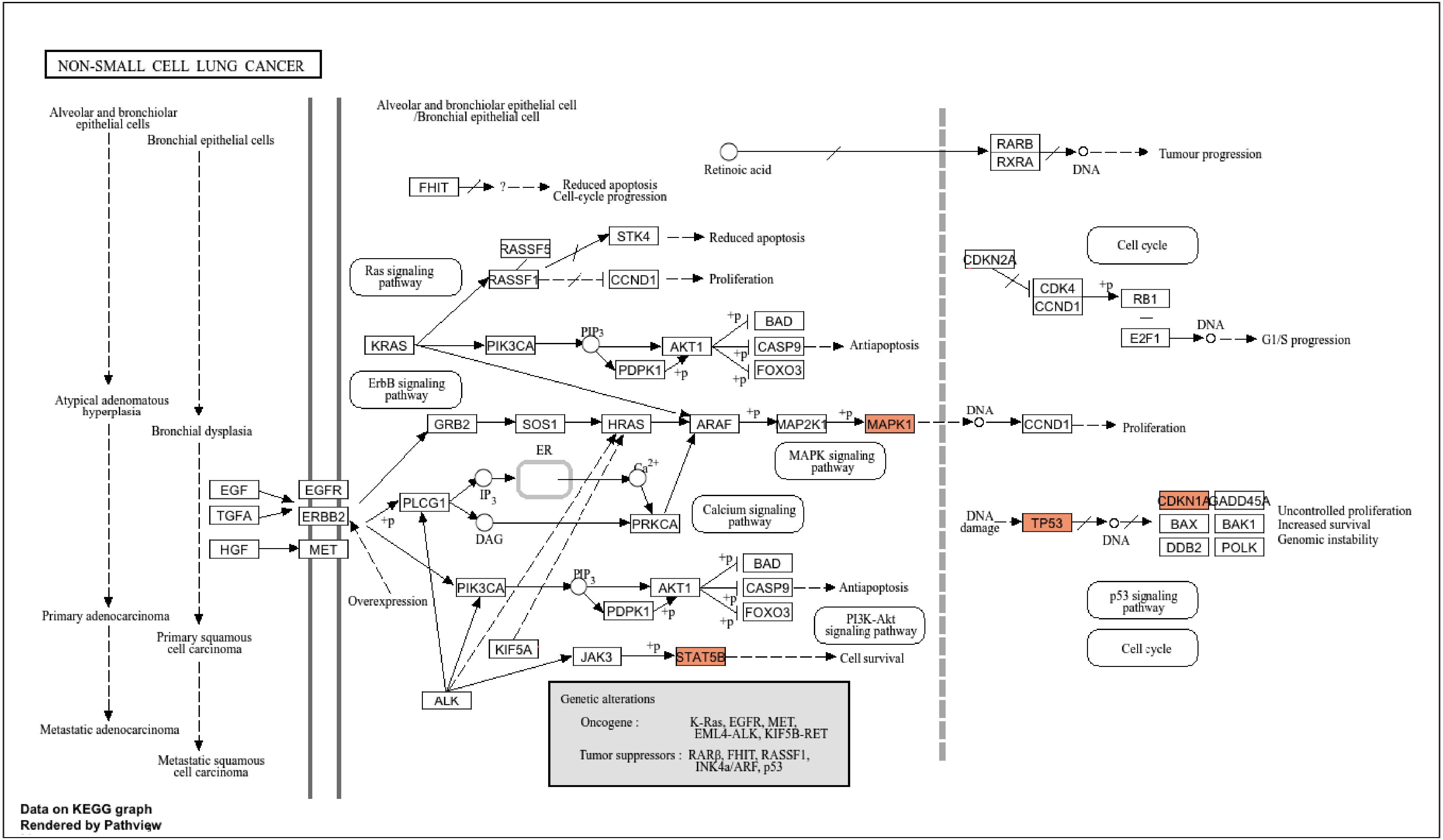

### miR-28-5p | Chronic myeloid leukemia (hsa05220)

targeted (Stage 3, ovarian-context validated targets): 4 on map / 4 in pathway gene set | p.adj = 0.01

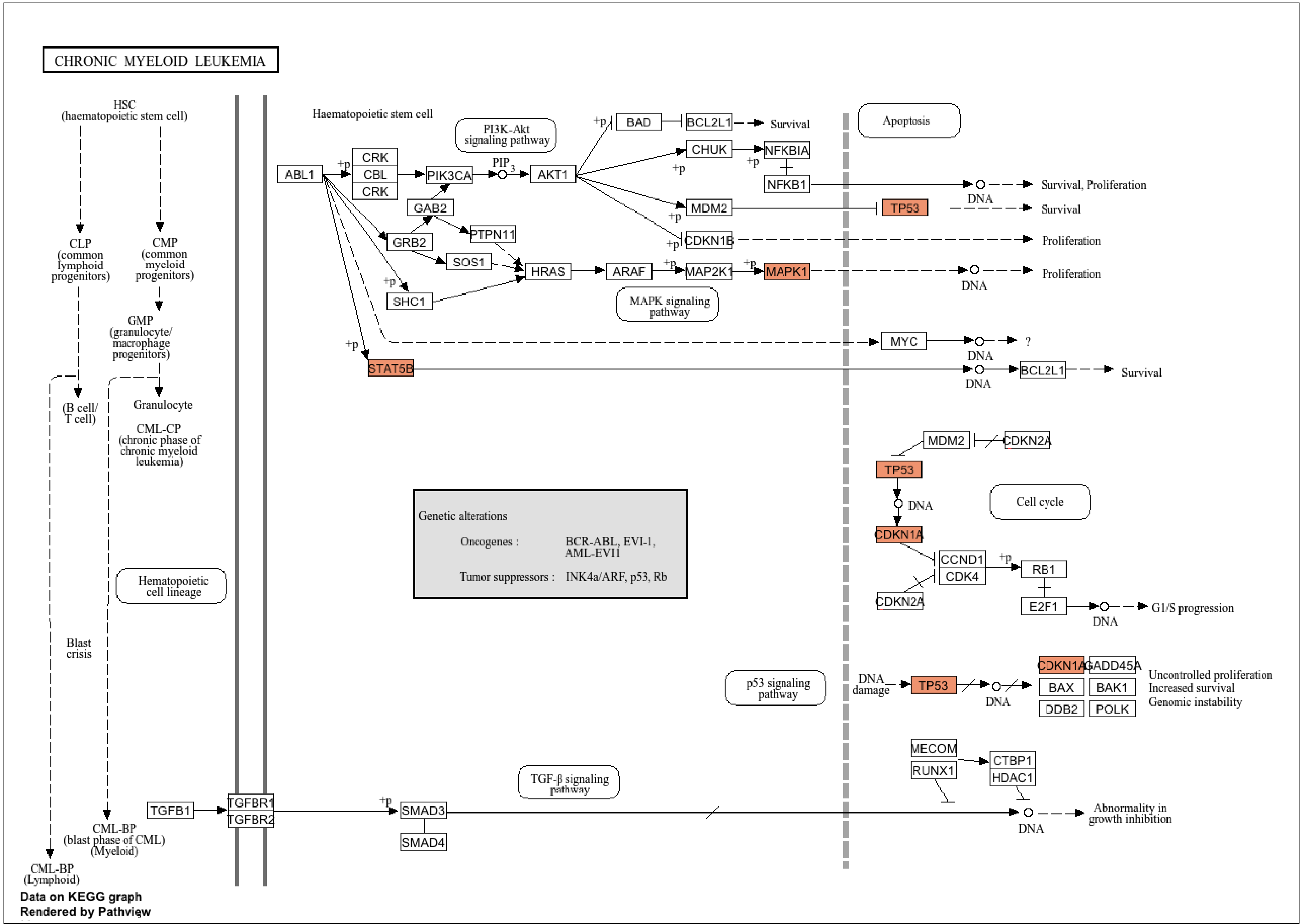

### miR-28-5p | Cell cycle (hsa04110)

targeted (Stage 3, ovarian-context validated targets): 5 on map / 5 in pathway gene set | p.adj = 0.016

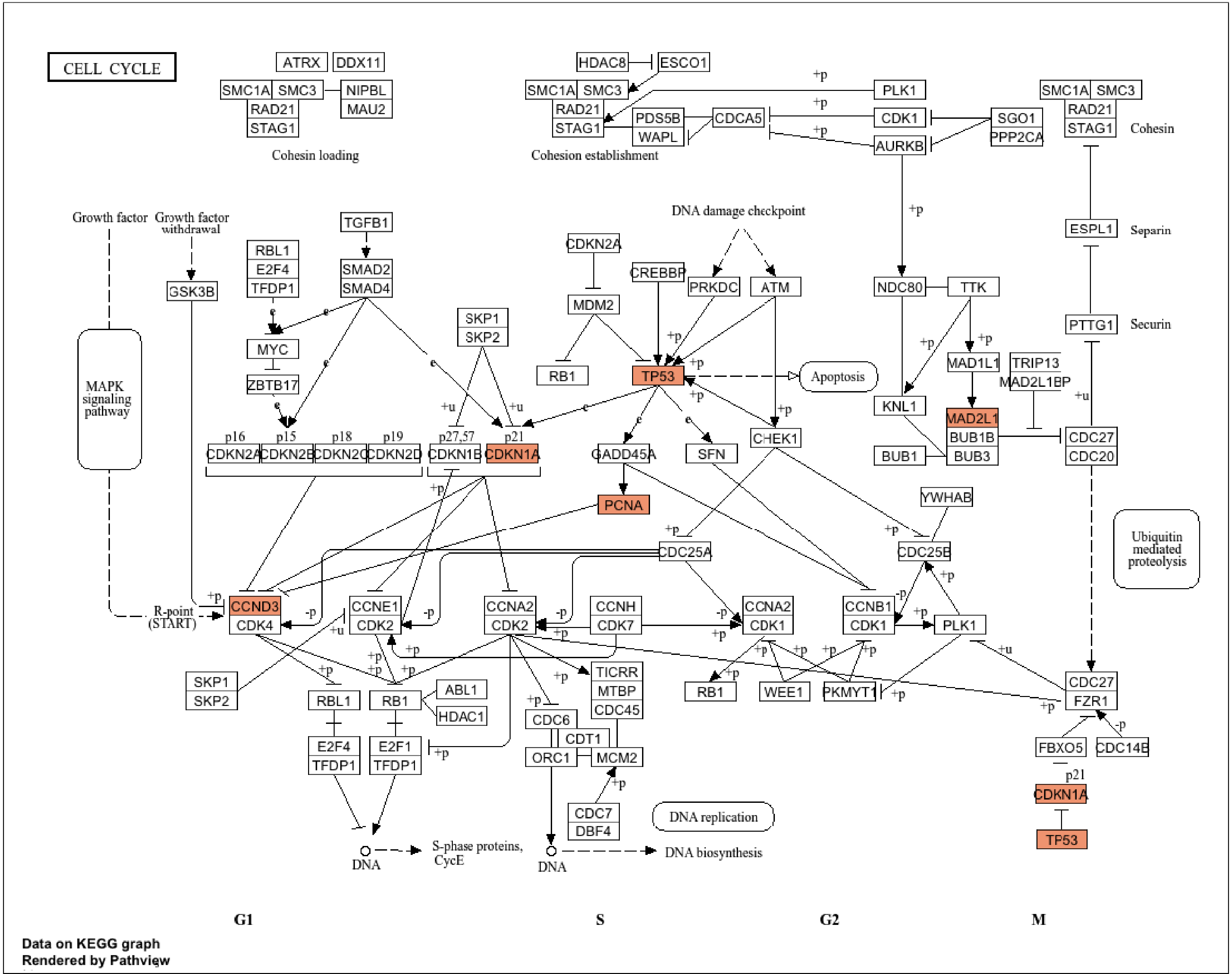

### miR-28-5p | Bladder cancer (hsa05219)

targeted (Stage 3, ovarian-context validated targets): 3 on map / 3 in pathway gene set | p.adj = 0.017

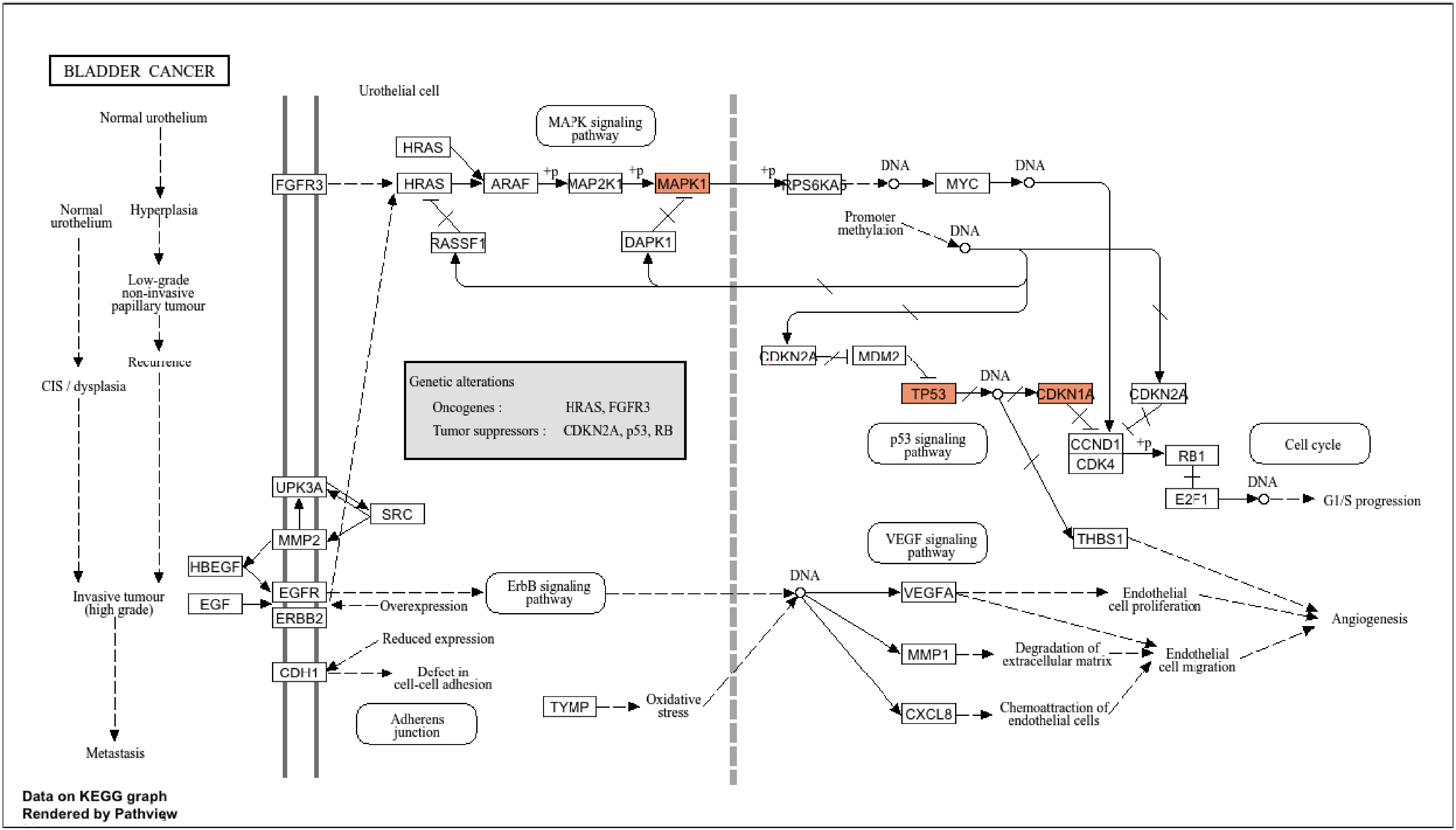

### miR-28-5p | Prostate cancer (hsa05215)

targeted (Stage 3, ovarian-context validated targets): 4 on map / 4 in pathway gene set | p.adj = 0.024

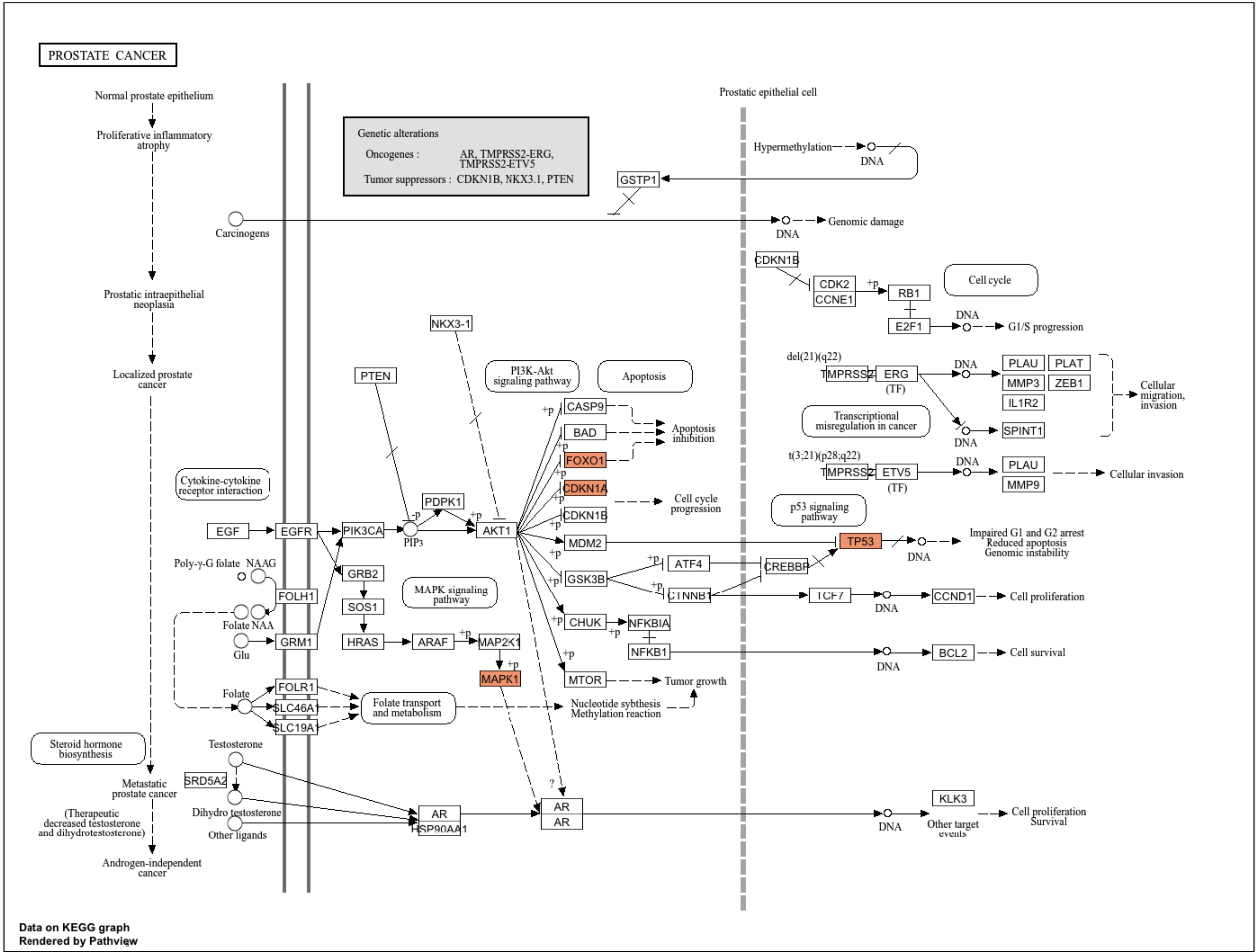

### miR-28-5p | Thyroid hormone signaling pathway (hsa04919)

targeted (Stage 3, ovarian-context validated targets): 4 on map / 4 in pathway gene set | p.adj = 0.037

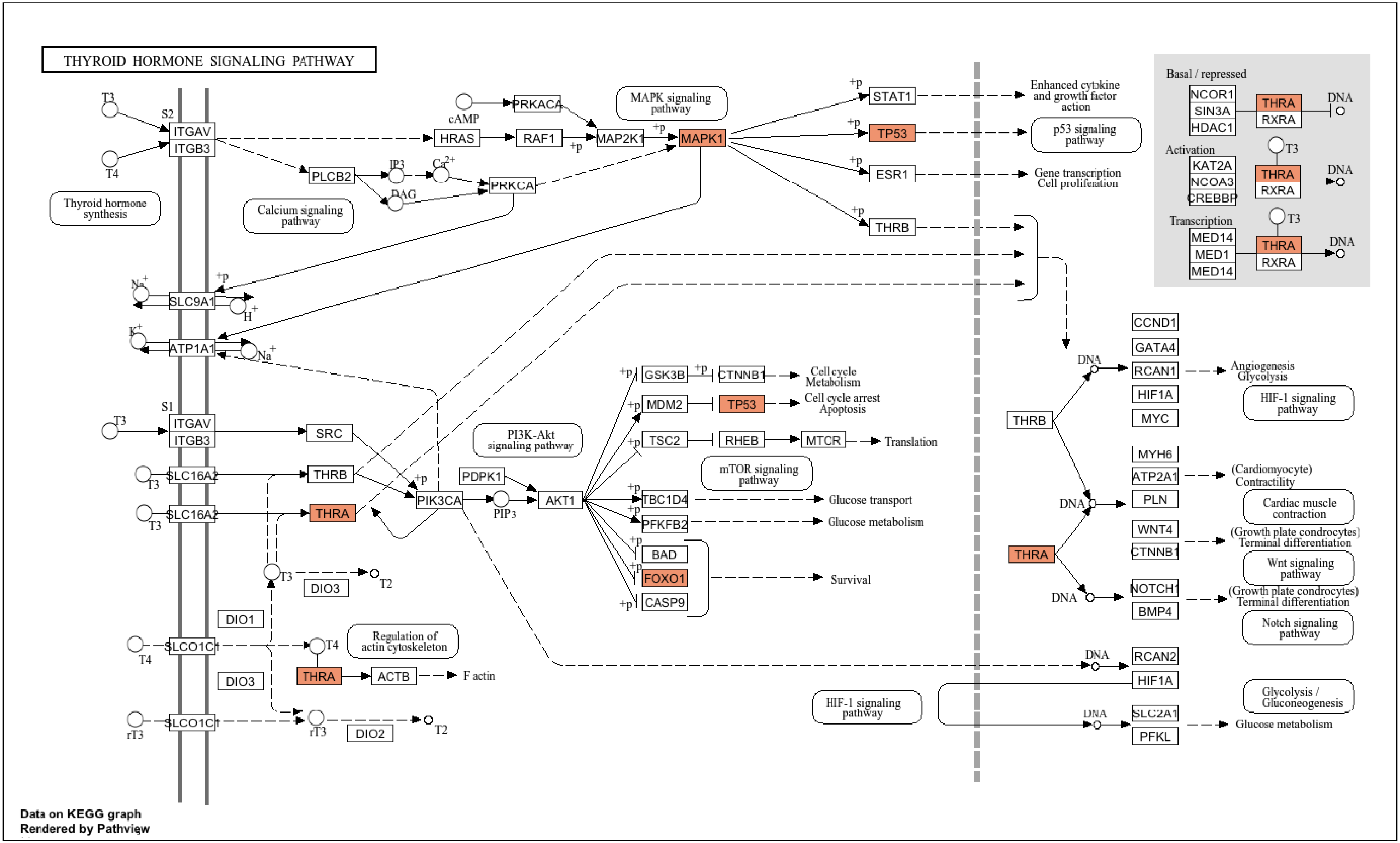

### miR-28-5p | Endometrial cancer (hsa05213)

targeted (Stage 3, ovarian-context validated targets): 3 on map / 3 in pathway gene set | p.adj = 0.037

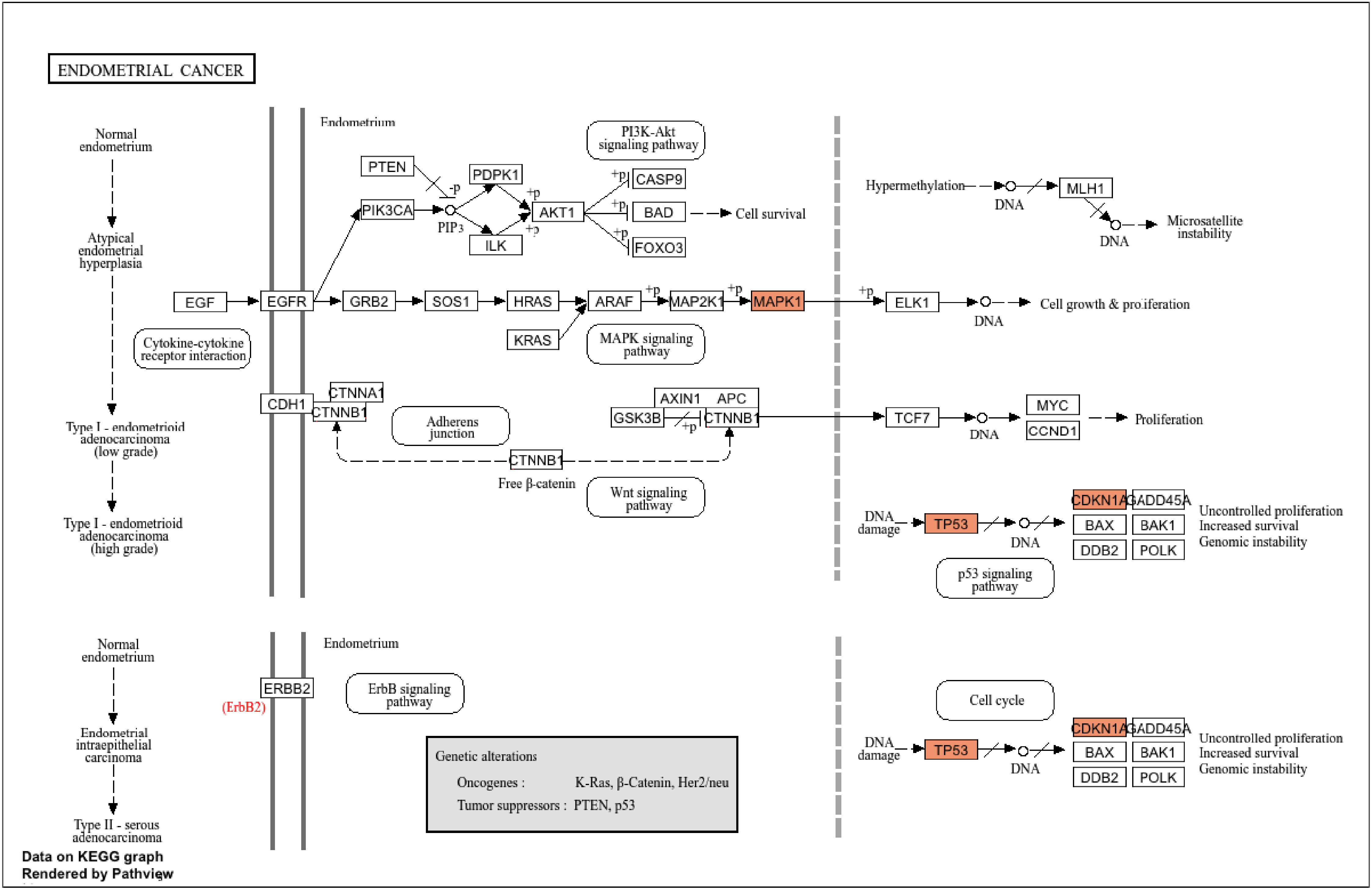

### hsa-miR-145-5p

Colorectal cancer | Cancer Gene Census class

**miR-145-5p | Bladder cancer (hsa05219) p.adj = 6.2e-09**

Oncogene (5)
Dual-role (1)
Tumor suppressor (0)
Unclassified target (4)

COSMIC CGC class of colorectal-context validated targets; white = not targeted

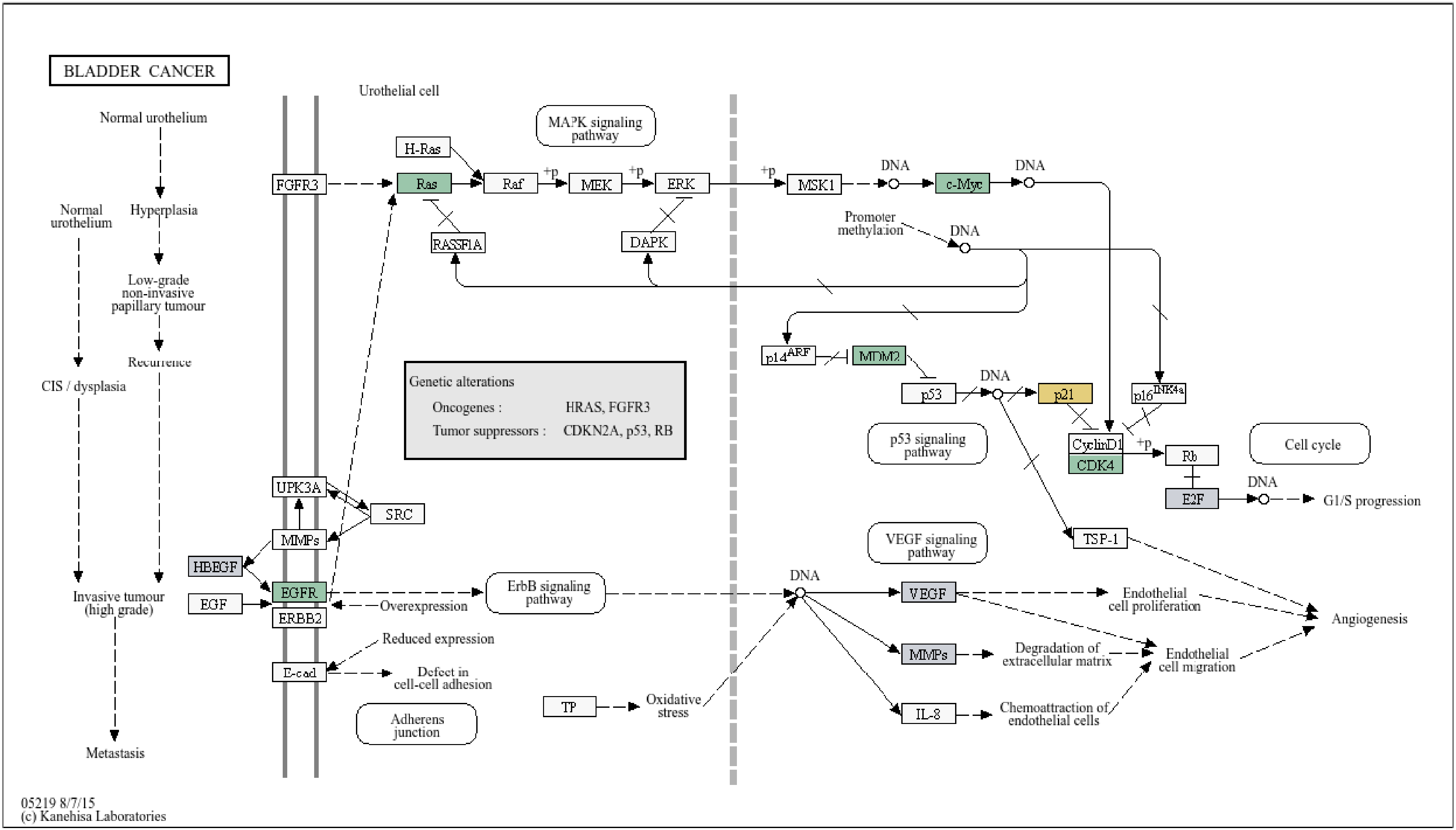

### miR-145-5p | MicroRNAs in cancer (hsa05206) p.adj = 5.2e-08

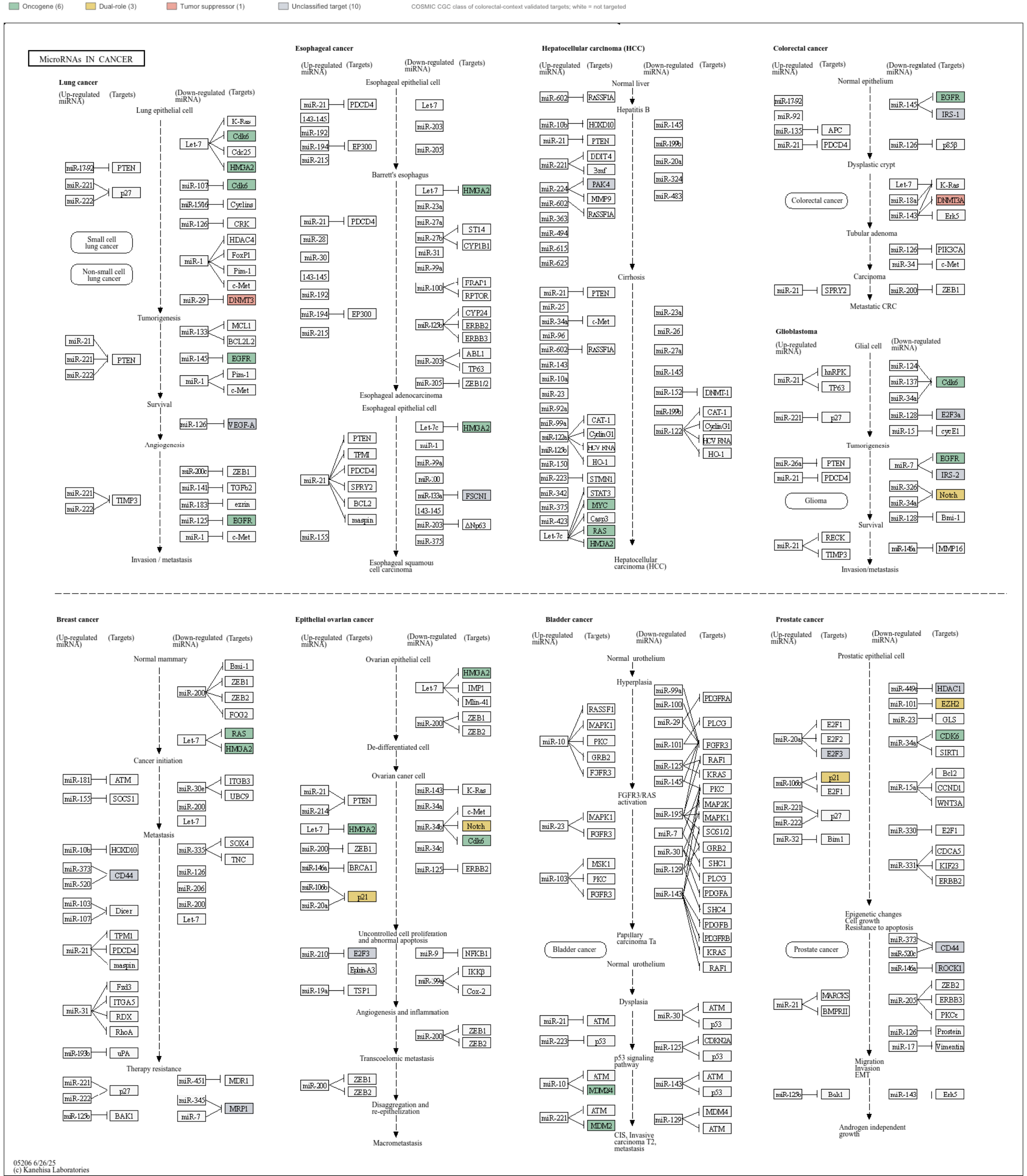

**miR-145-5p | Hepatocellular carcinoma (hsa05225) p.adj = 5.2e-08**

Oncogene (5) | Dual-role (1) | Tumor suppressor (3) | Unclassified target (6)

COSMIC CGC class of colorectal-context validated targets; white = not targeted

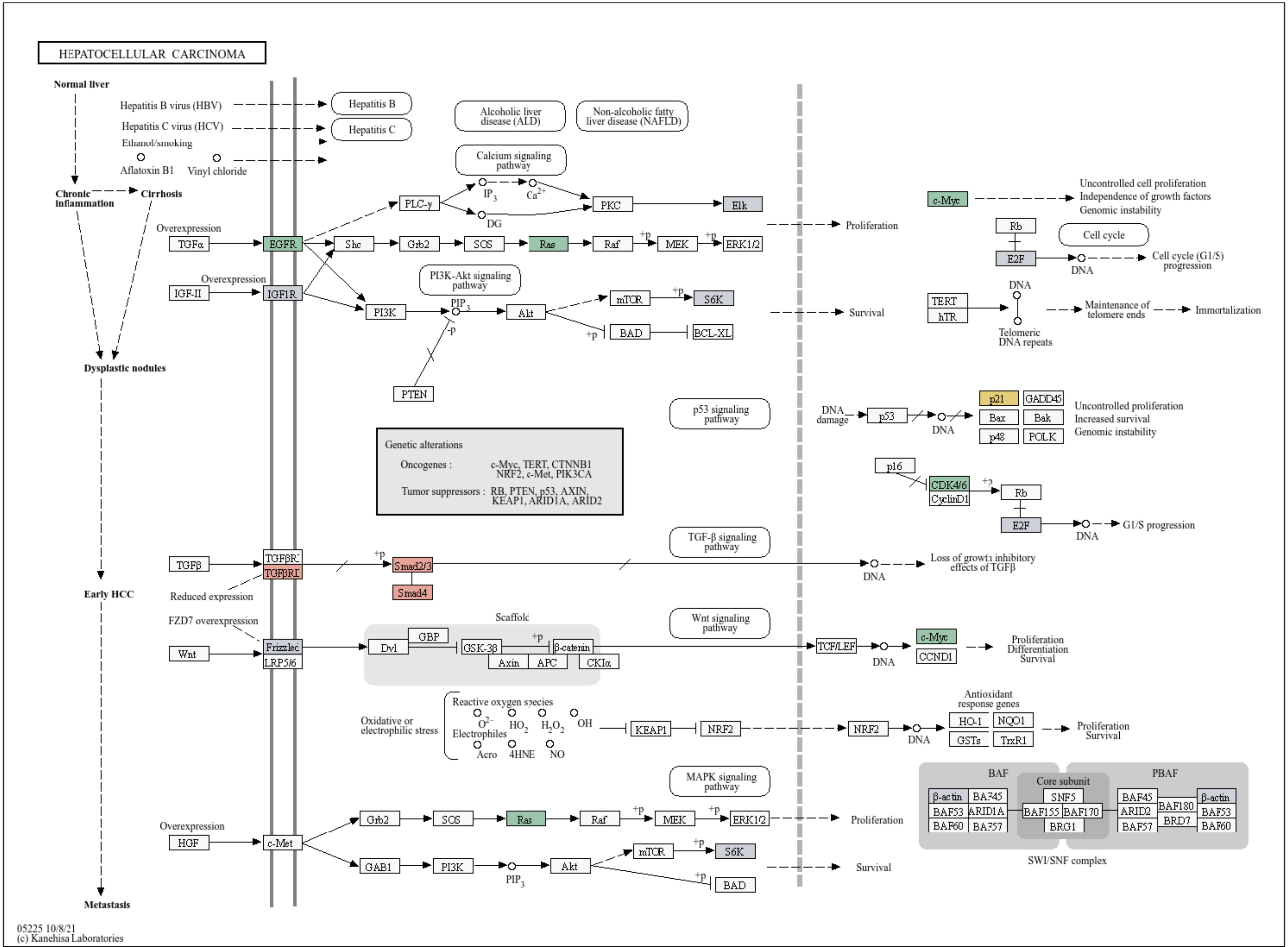

### miR-145-5p | Pancreatic cancer (hsa05212) p.adj = 5.2e-08

Oncogene (3) | Dual-role (1) | Tumor suppressor (3) | Unclassified target (4)

COSMIC CGC class of colorectal-context validated targets; white = not targeted

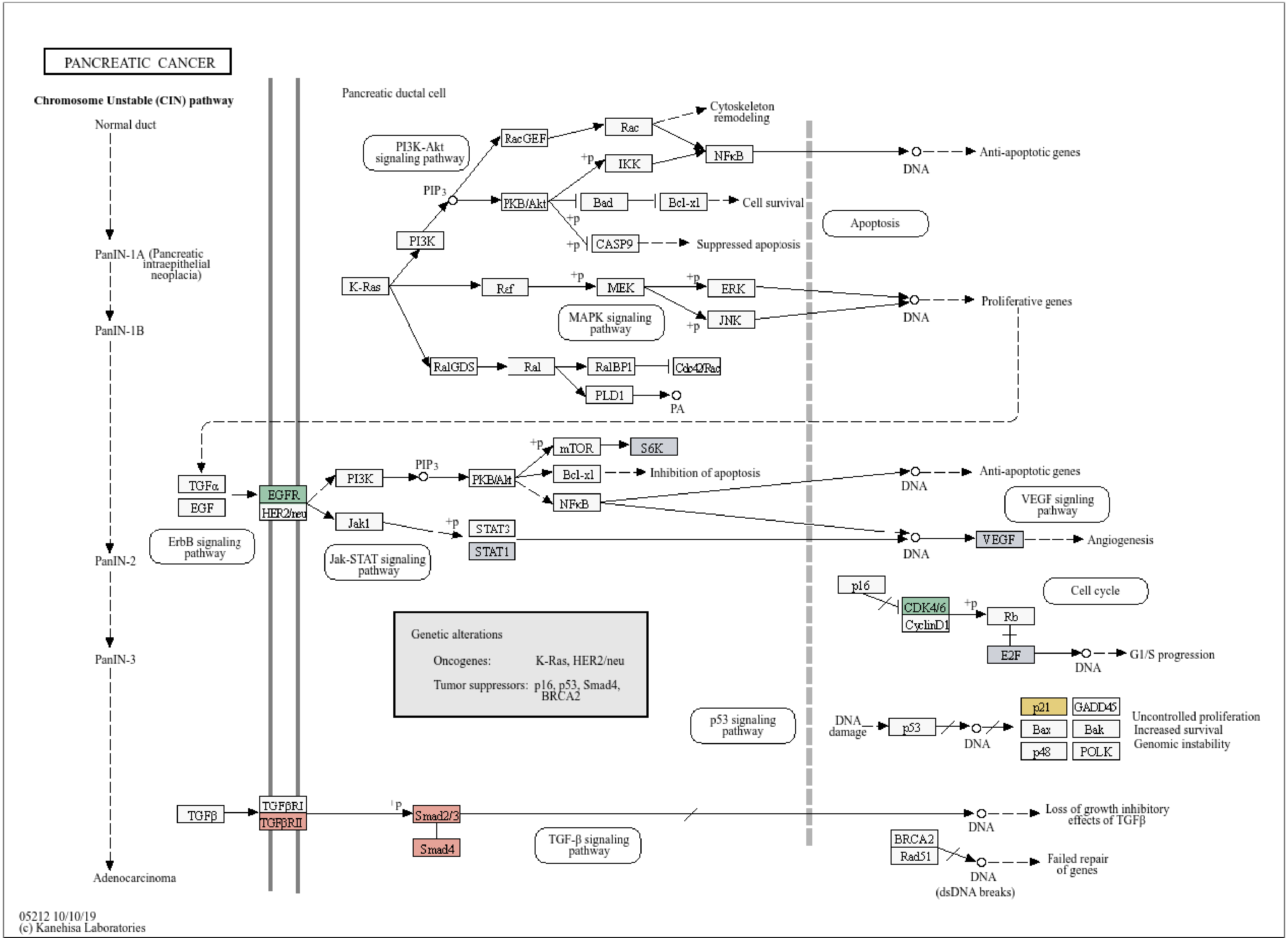

### miR-145-5p | Chronic myeloid leukemia (hsa05220) p.adj = 5.2e-08

Oncogene (5)  
Dual-role (1)  
Tumor suppressor (3)  
Unclassified target (2)  
COSMIC CGC class of colorectal-context validated targets; white = not targeted

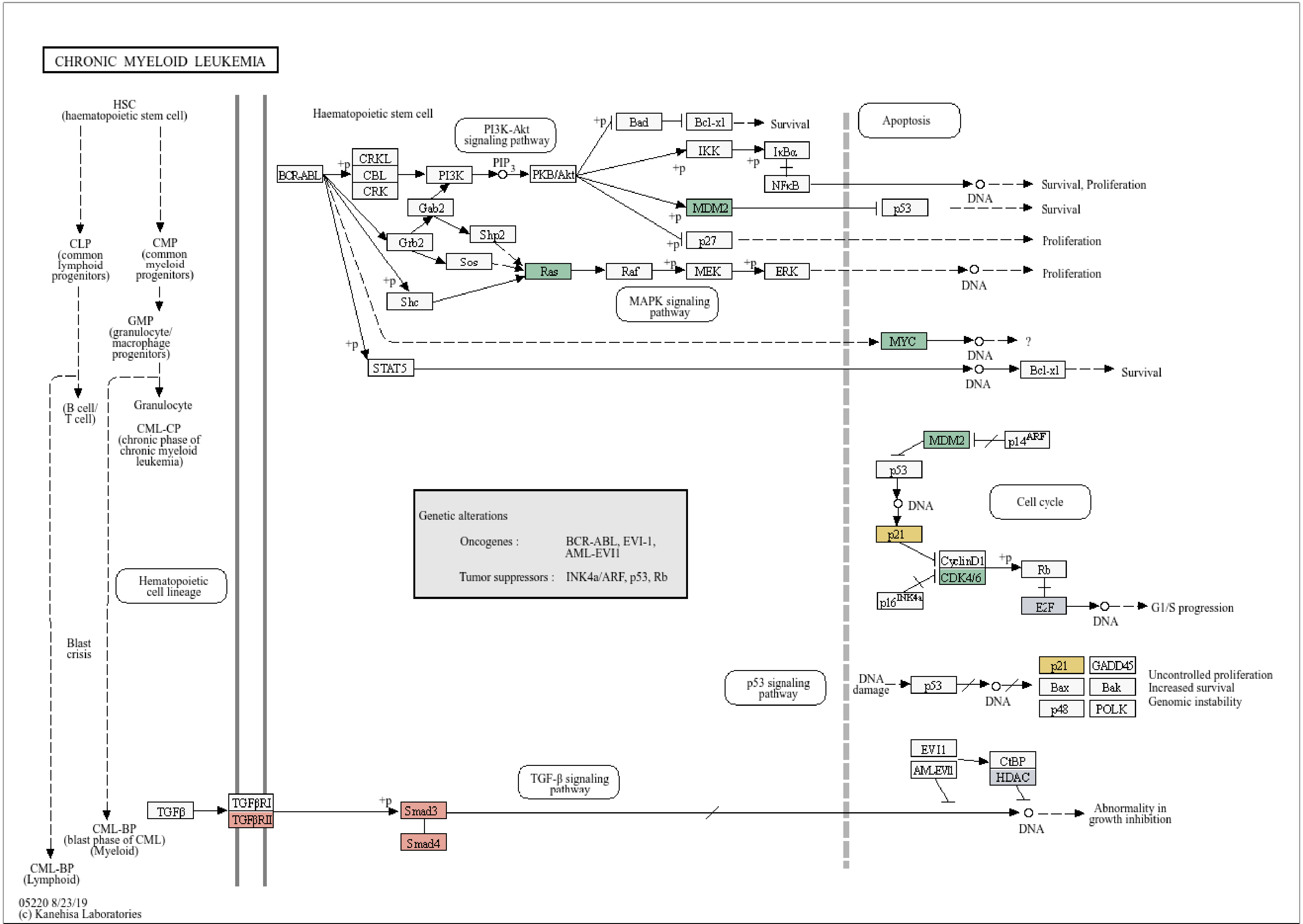

### miR-145-5p | Endocrine resistance (hsa01522) p.adj = 5.2e-08

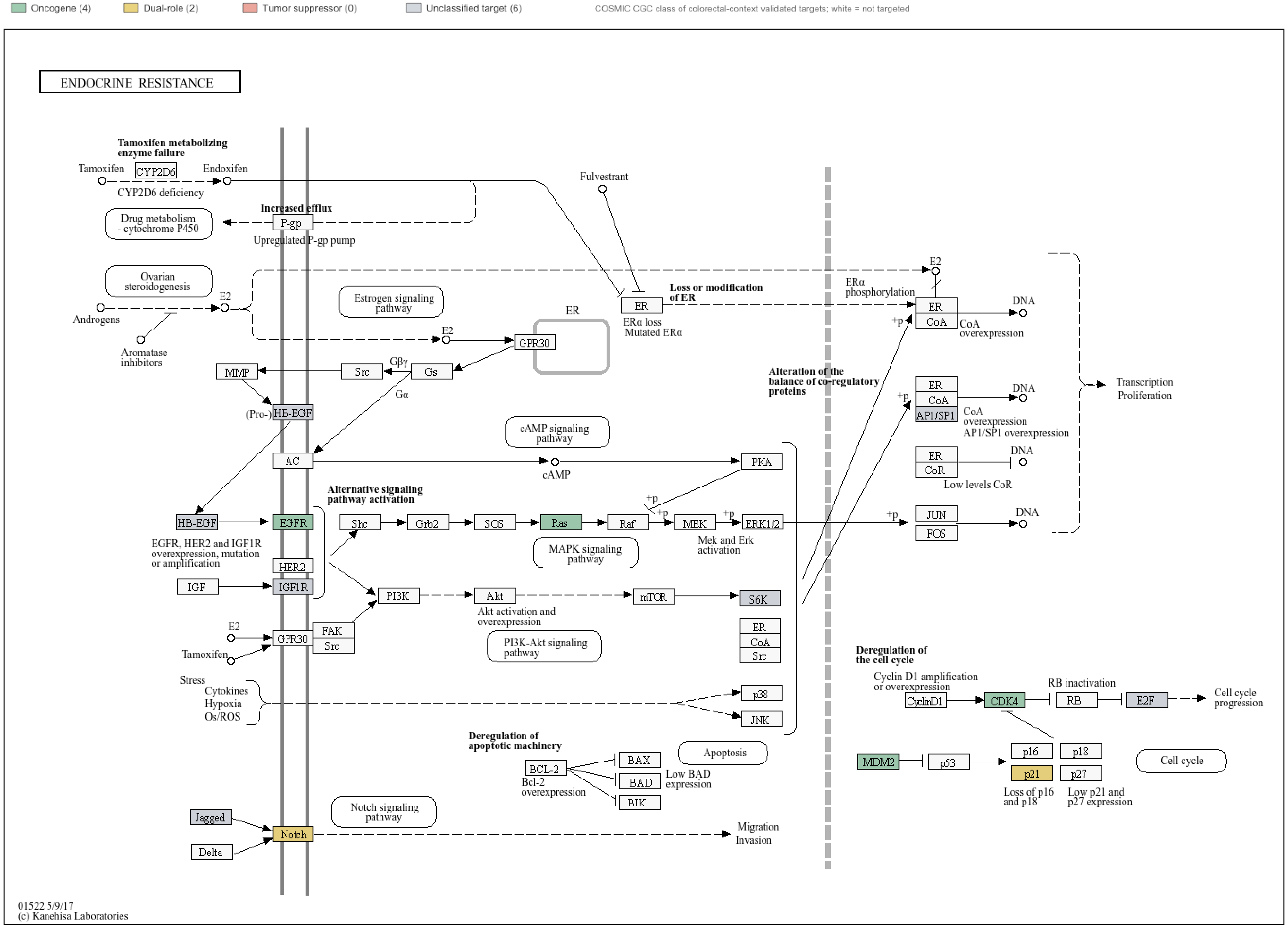

### miR-145-5p | Proteoglycans in cancer (hsa05205) p.adj = 5.2e-08

Oncogene (5) | Dual-role (1) | Tumor suppressor (0) | Unclassified target (10)

COSMIC CGC class of colorectal-context validated targets; white = not targeted

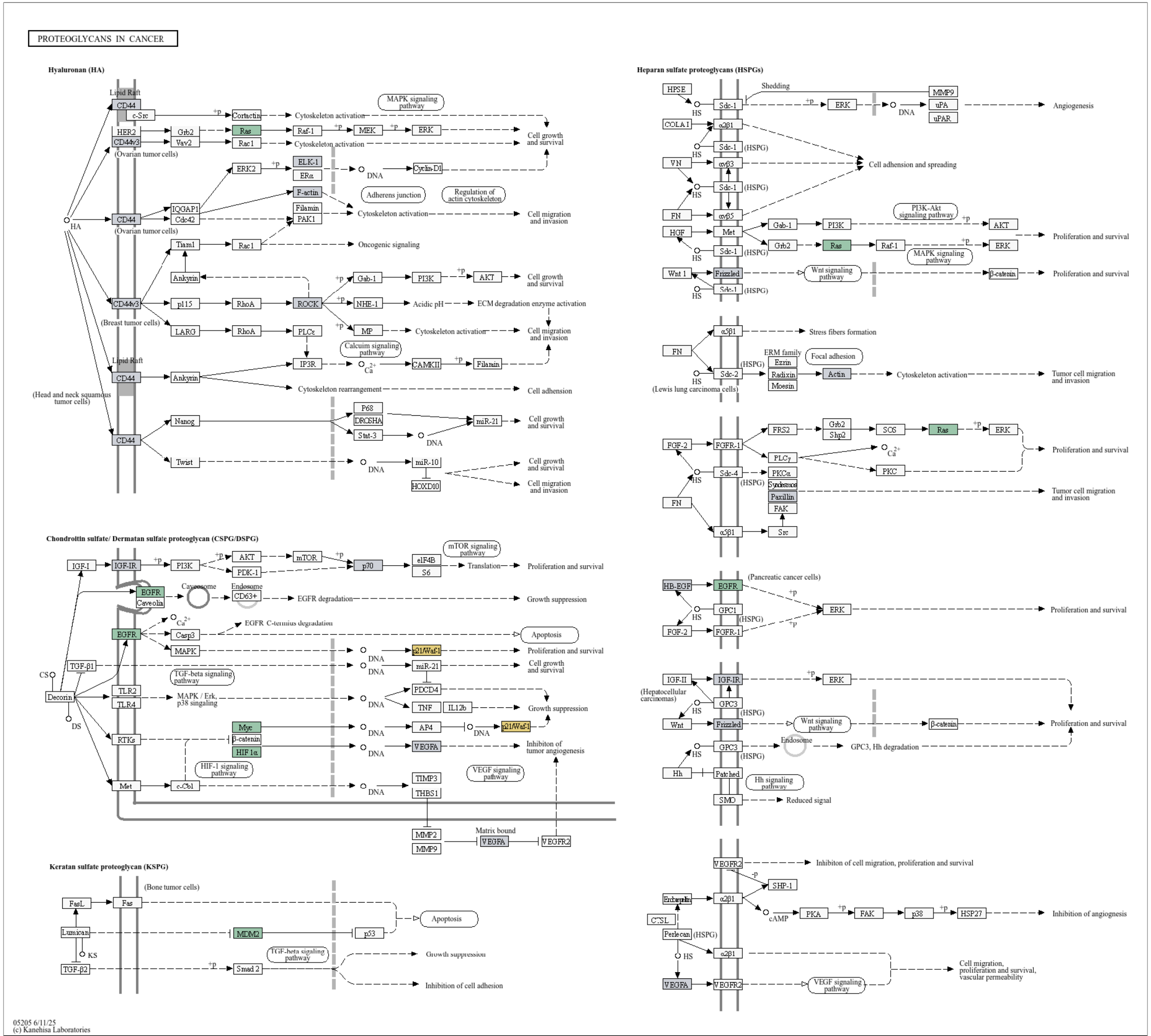

### miR-145-5p | Breast cancer (hsa05224) p.adj = 4.5e-07

Oncogene (5) | Dual-role (2) | Tumor suppressor (0) | Unclassified target (6)

COSMIC CGC class of colorectal-context validated targets; white = not targeted

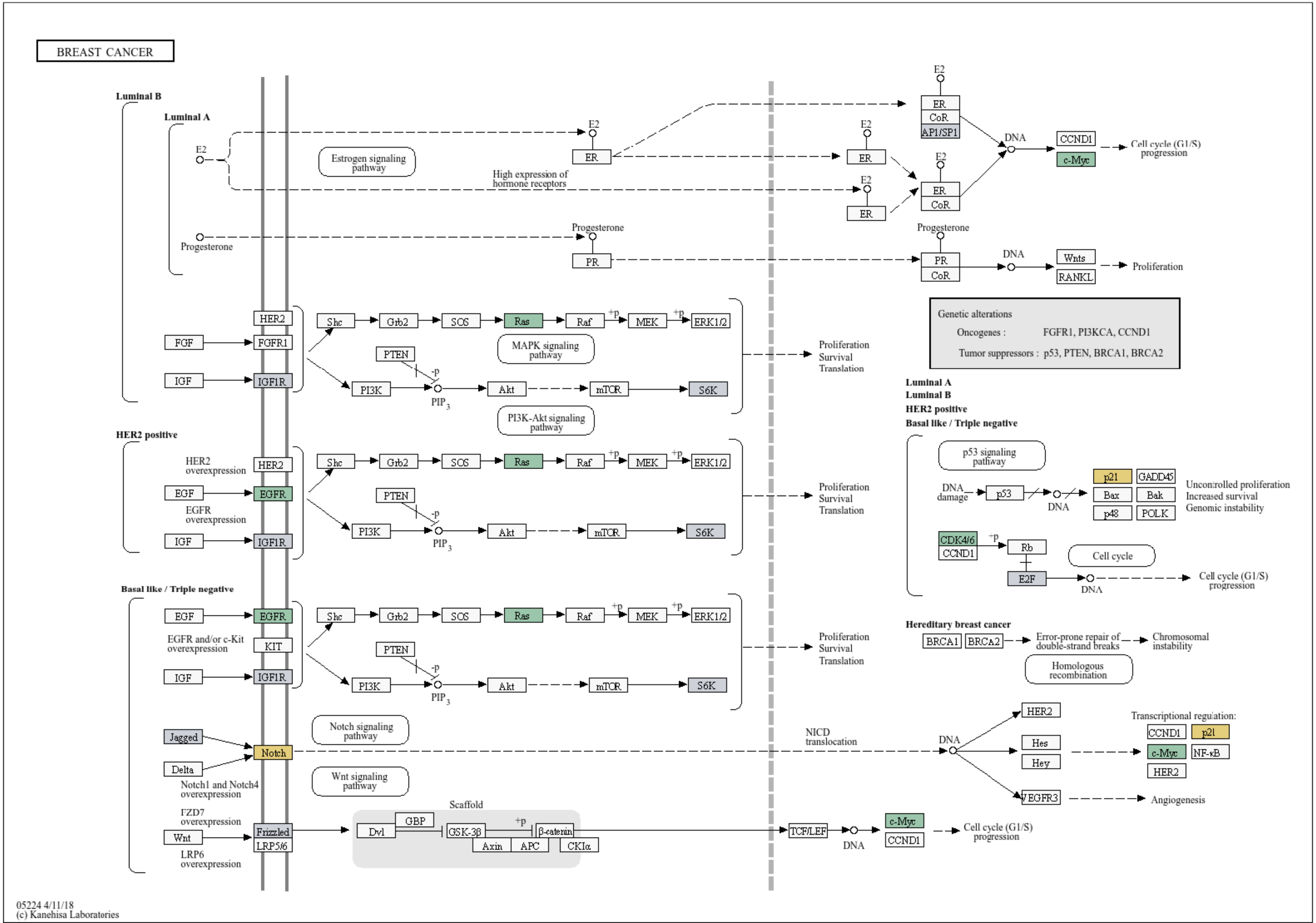

**miR-145-5p | Cellular senescence (hsa04218)   p.adj = 8.1e-07**

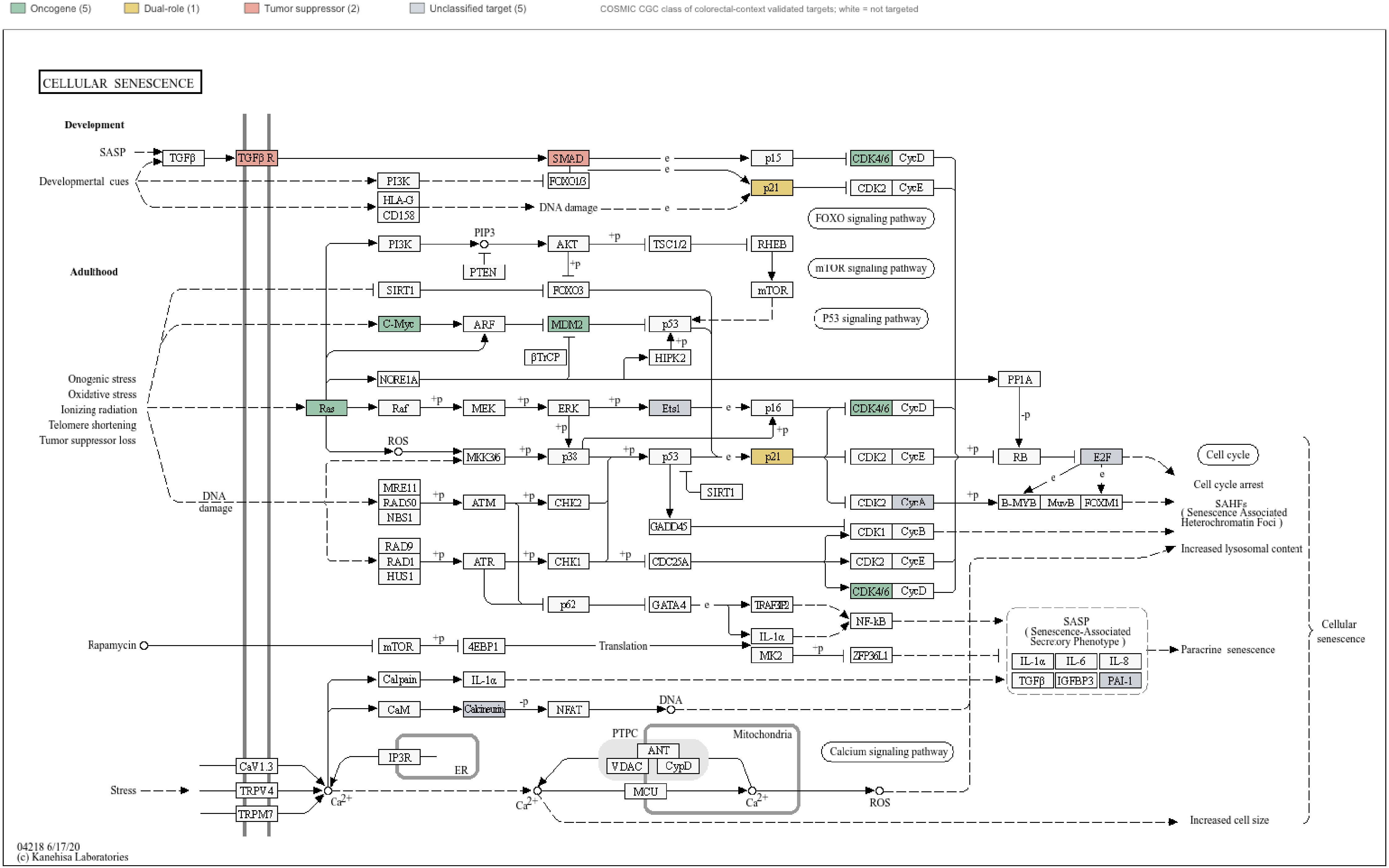

**miR-145-5p | Human T-cell leukemia virus 1 infection (hsa05166) p.adj = 1e-06**

Oncogene (3)
Dual-role (2)
Tumor suppressor (3)
Unclassified target (7)
COSMIC CGC class of colorectal-context validated targets; white = not targeted

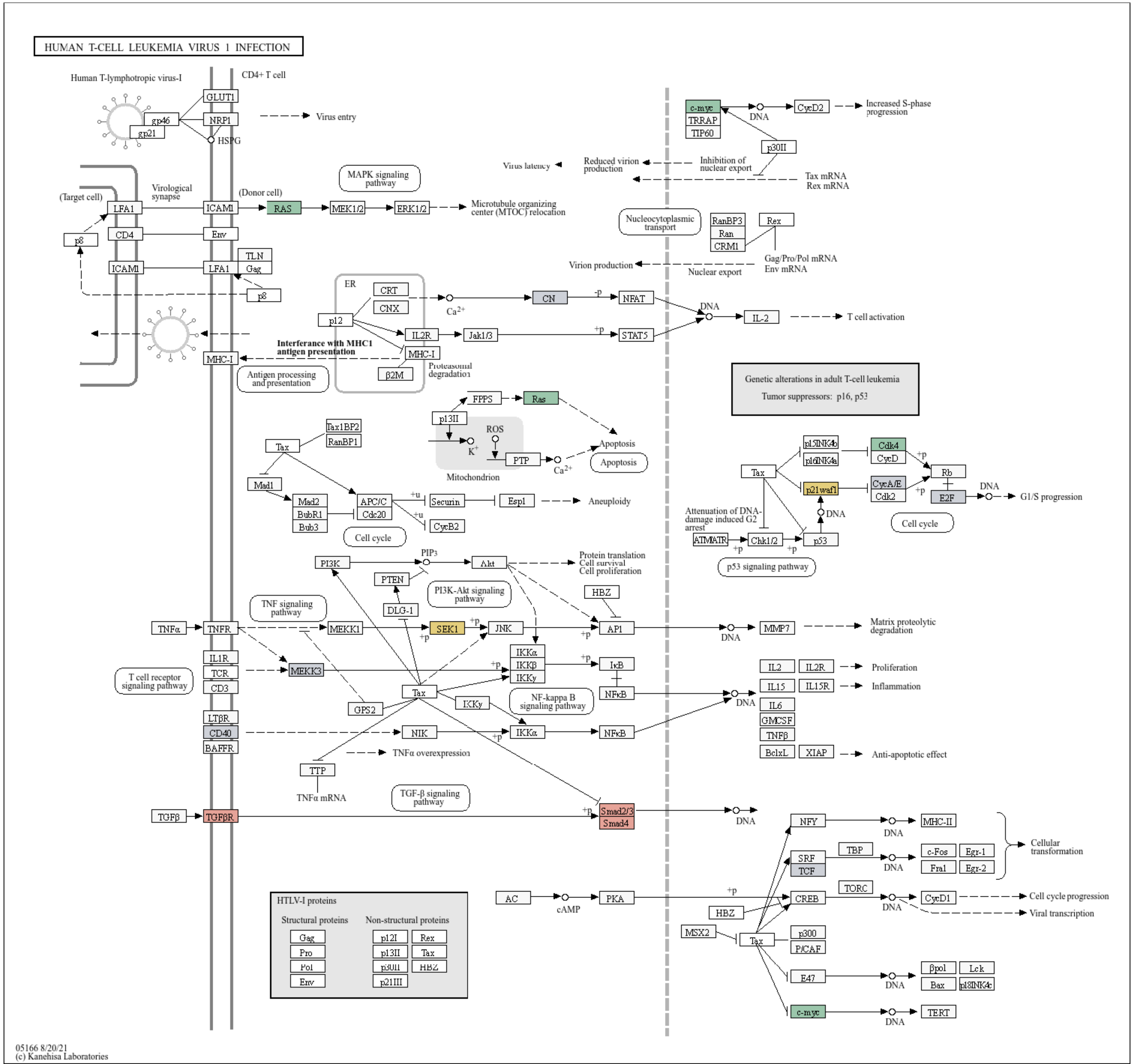

### hsa-miR-139-5p

Colorectal cancer | Cancer Gene Census class

### miR-139-5p | Breast cancer (hsa05224) p.adj = 1.9e-06

Oncogene (4) | Dual-role (2) | Tumor suppressor (0) | Unclassified target (3)

COSMIC CGC class of colorectal-context validated targets; white = not targeted. Split boxes (mixed classes): FOS

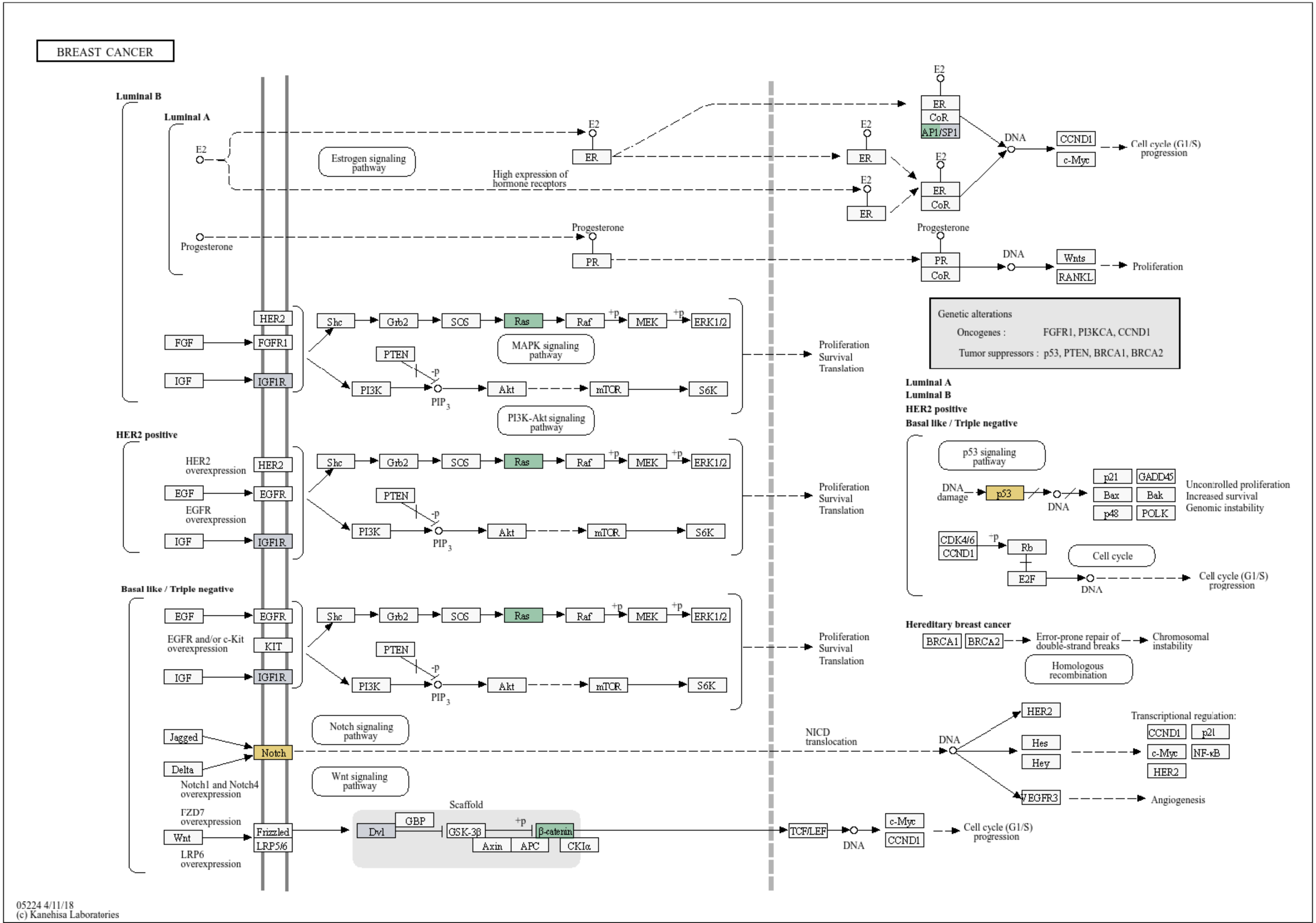

#### miR-139-5p | Prostate cancer (hsa05215) p.adj = 1.9e-06

Oncogene (3) | Dual-role (2) | Tumor suppressor (0) | Unclassified target (3)

COSMIC CGC class of colorectal-context validated targets; white = not targeted

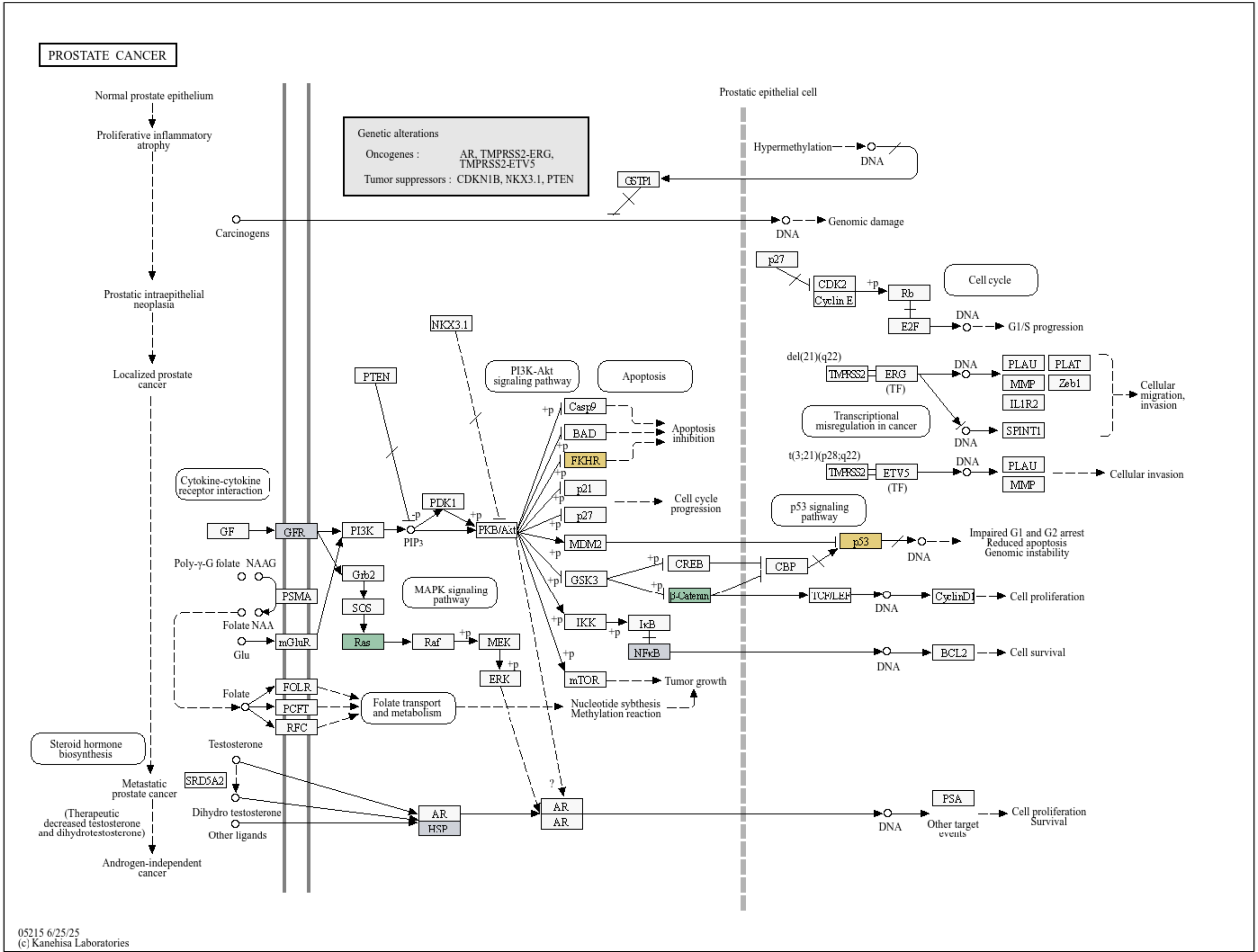

### miR-139-5p | Colorectal cancer (hsa05210) p.adj = 6.8e-06

Oncogene (4) | Dual-role (1) | Tumor suppressor (0) | Unclassified target (2)

COSMIC CGC class of colorectal-context validated targets; white = not targeted

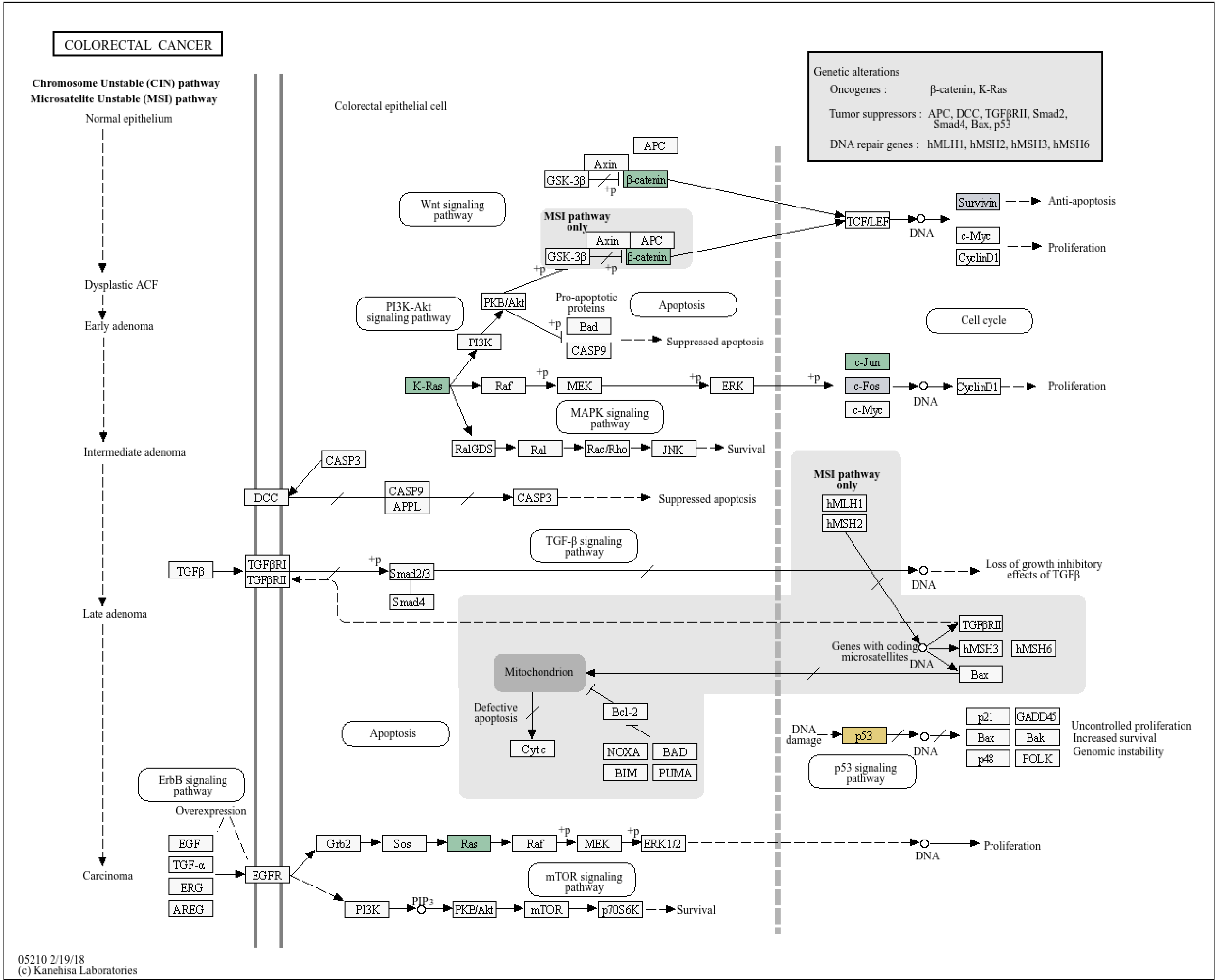

**miR-139-5p | Apoptosis (hsa04210) p.adj = 7.5e-06**

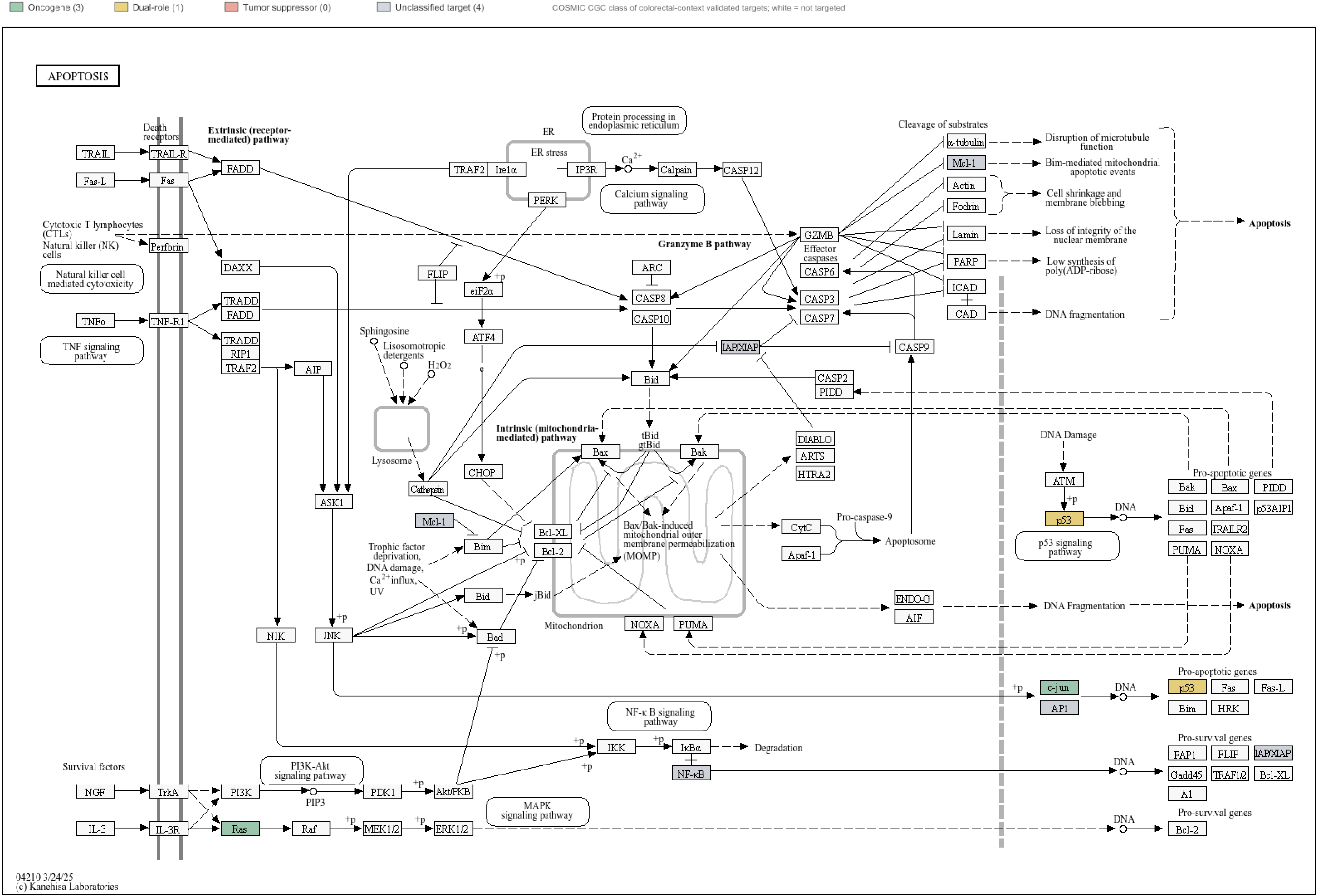

**miR-139-5p | Endocrine resistance (hsa01522) p.adj = 1e-05**

Oncogene (3)
Dual-role (2)
Tumor suppressor (0)
Unclassified target (2)

COSMIC CGC class of colorectal-context validated targets; white = not targeted. Split boxes (mixed classes): FOS

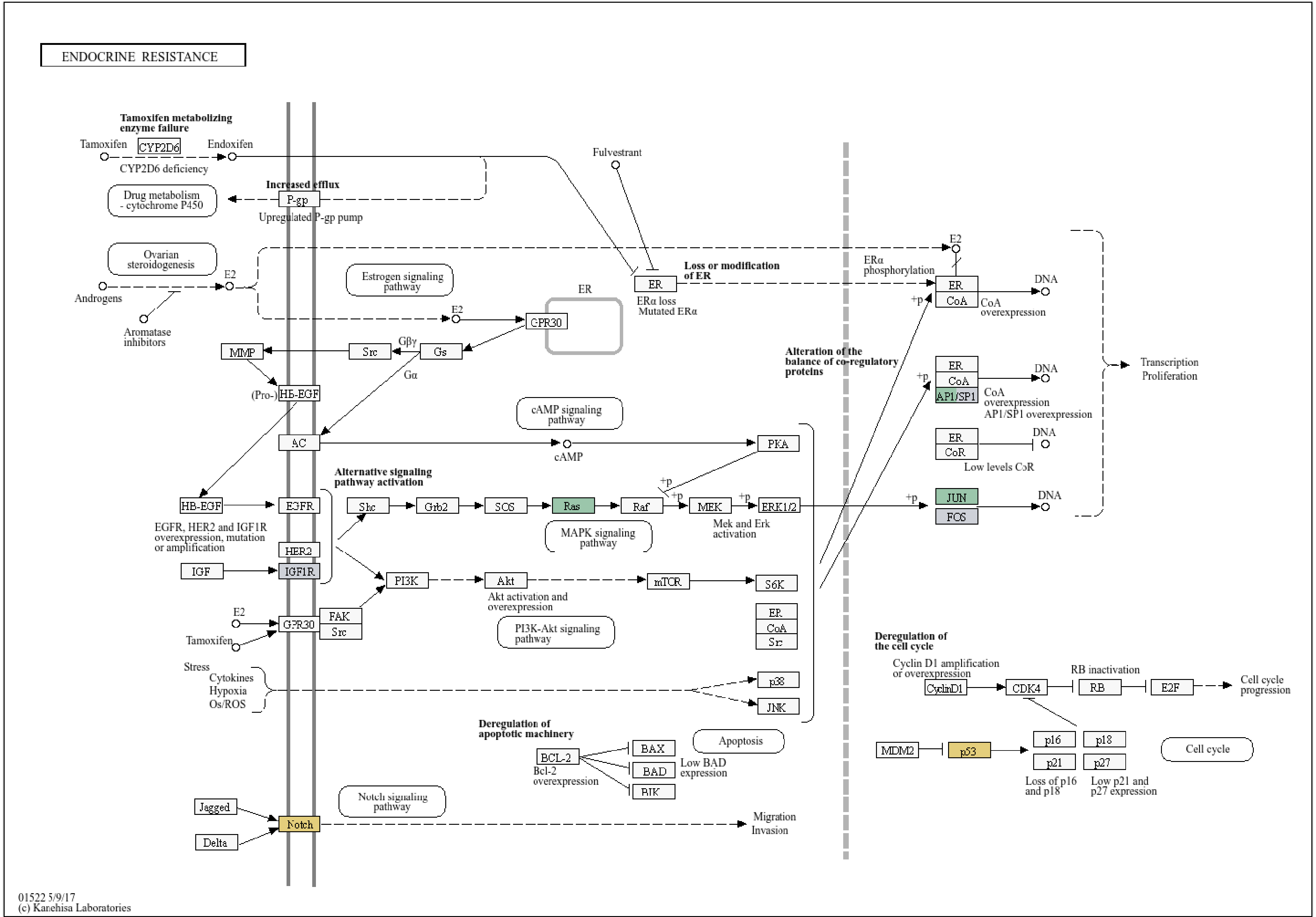

**miR-139-5p | Hepatocellular carcinoma (hsa05225) p.adj = 2.5e-05**

Oncogene (4) | Dual-role (1) | Tumor suppressor (1) | Unclassified target (2)

COSMIC CGC class of colorectal-context validated targets; white = not targeted

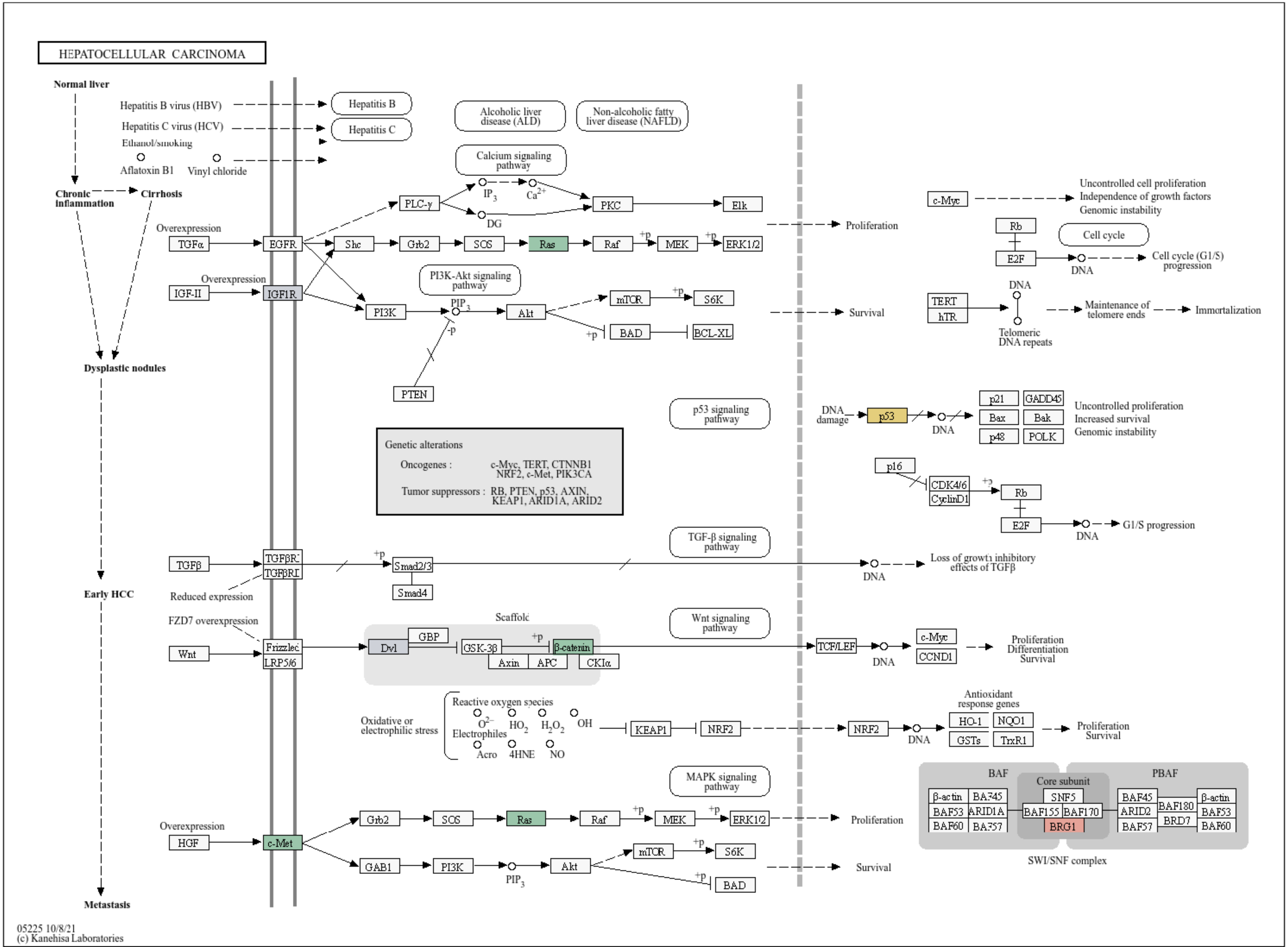

**miR-139-5p | Sphingolipid signaling pathway (hsa04071) p.adj = 3.5e-05**

Oncogene (2) | Dual-role (1) | Tumor suppressor (0) | Unclassified target (4)

COSMIC CGC class of colorectal-context validated targets; white = no

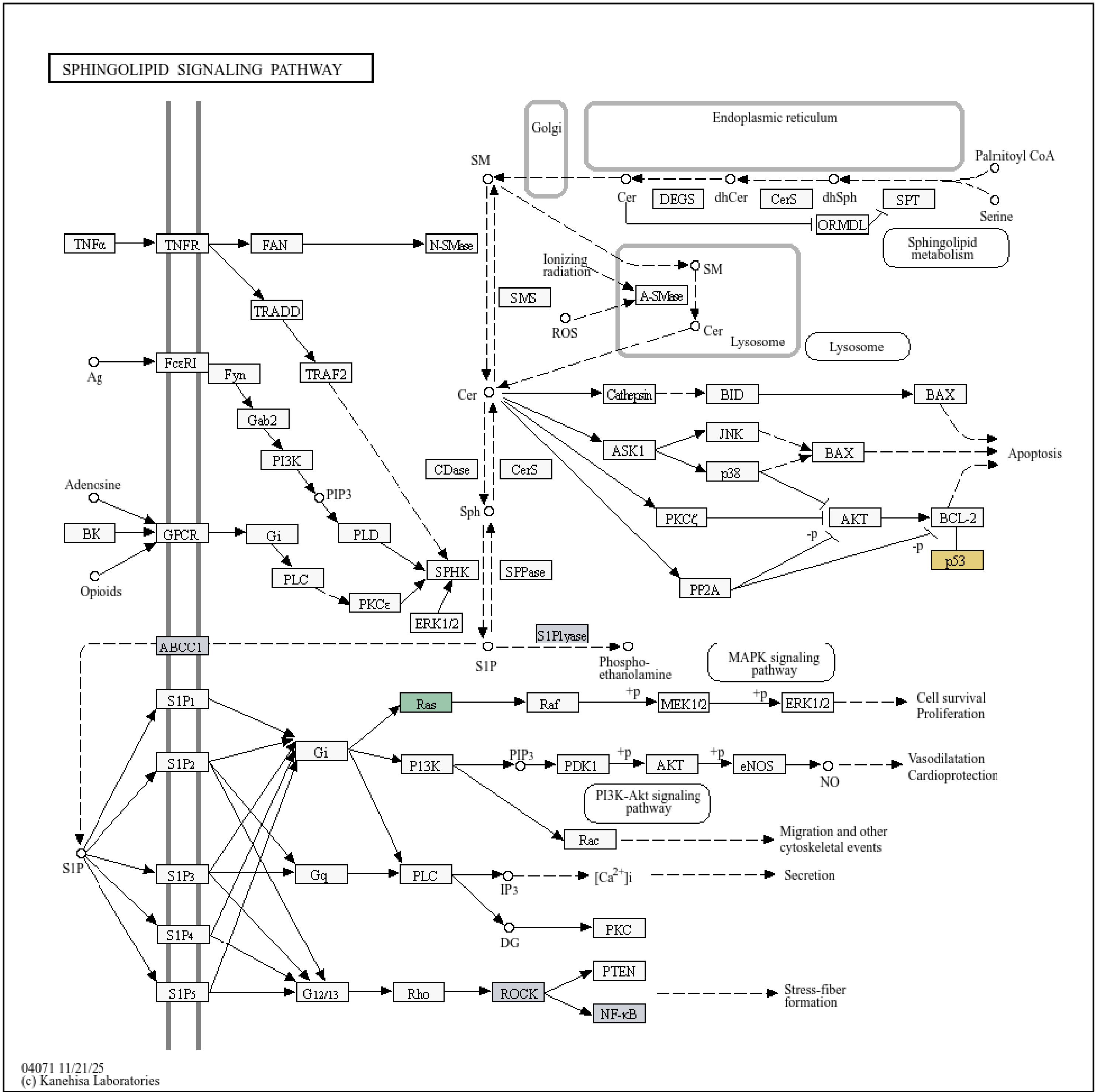

**miR-139-5p | Longevity regulating pathway (hsa04211) p.adj = 6.8e-05**

Oncogene (2) | Dual-role (2) | Tumor suppressor (0) | Unclassified target (2)

COSMIC CGC class of colorectal-context validated targets; white = not targeted

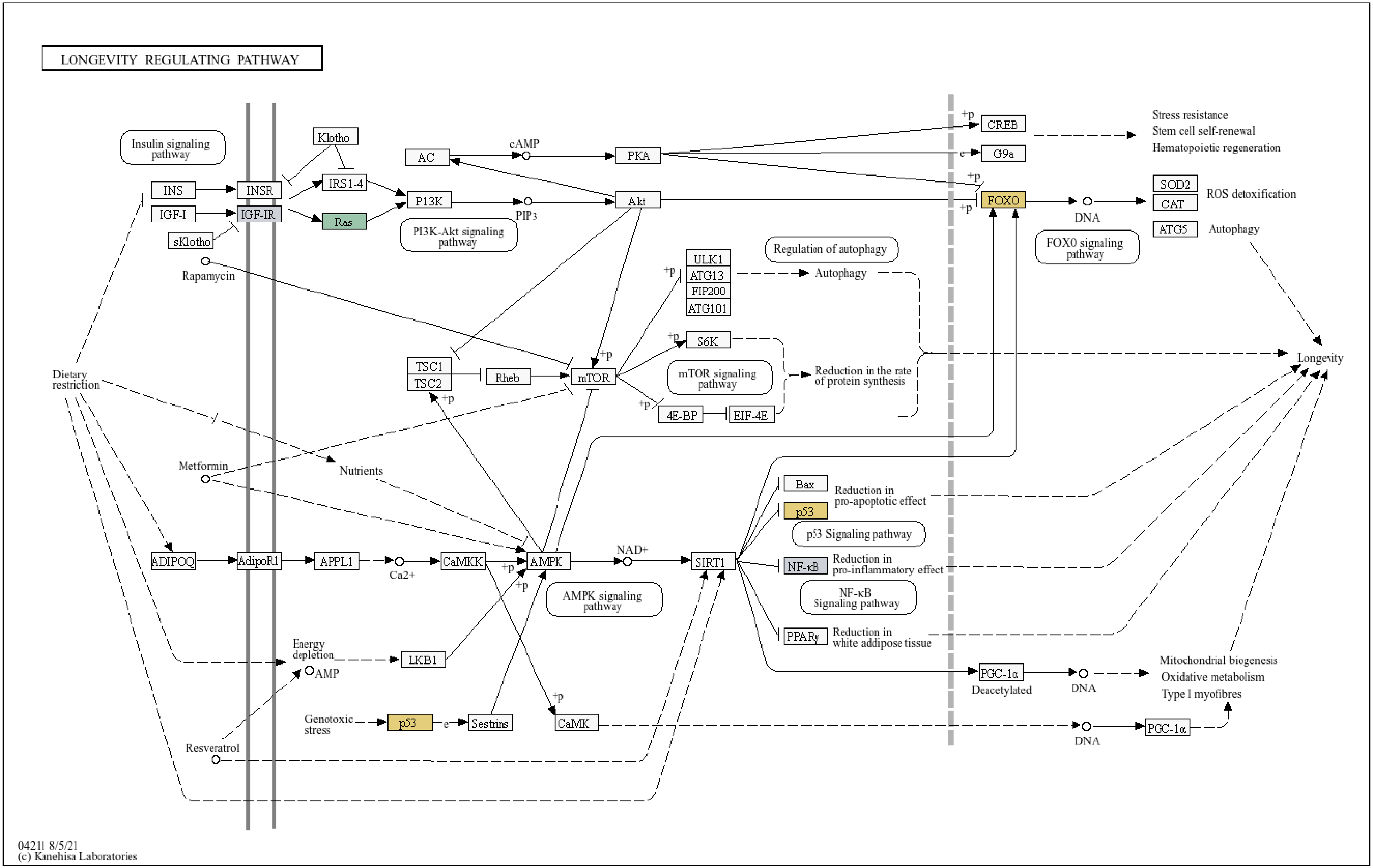

**miR-139-5p | Lipid and atherosclerosis (hsa05417) p.adj = 9.3e-05**

Oncogene (3) | Dual-role (1) | Tumor suppressor (0) | Unclassified target (4)

COSMIC CGC class of colorectal-context validated targets; white = not targeted. Split boxes (mixed classes): FOS

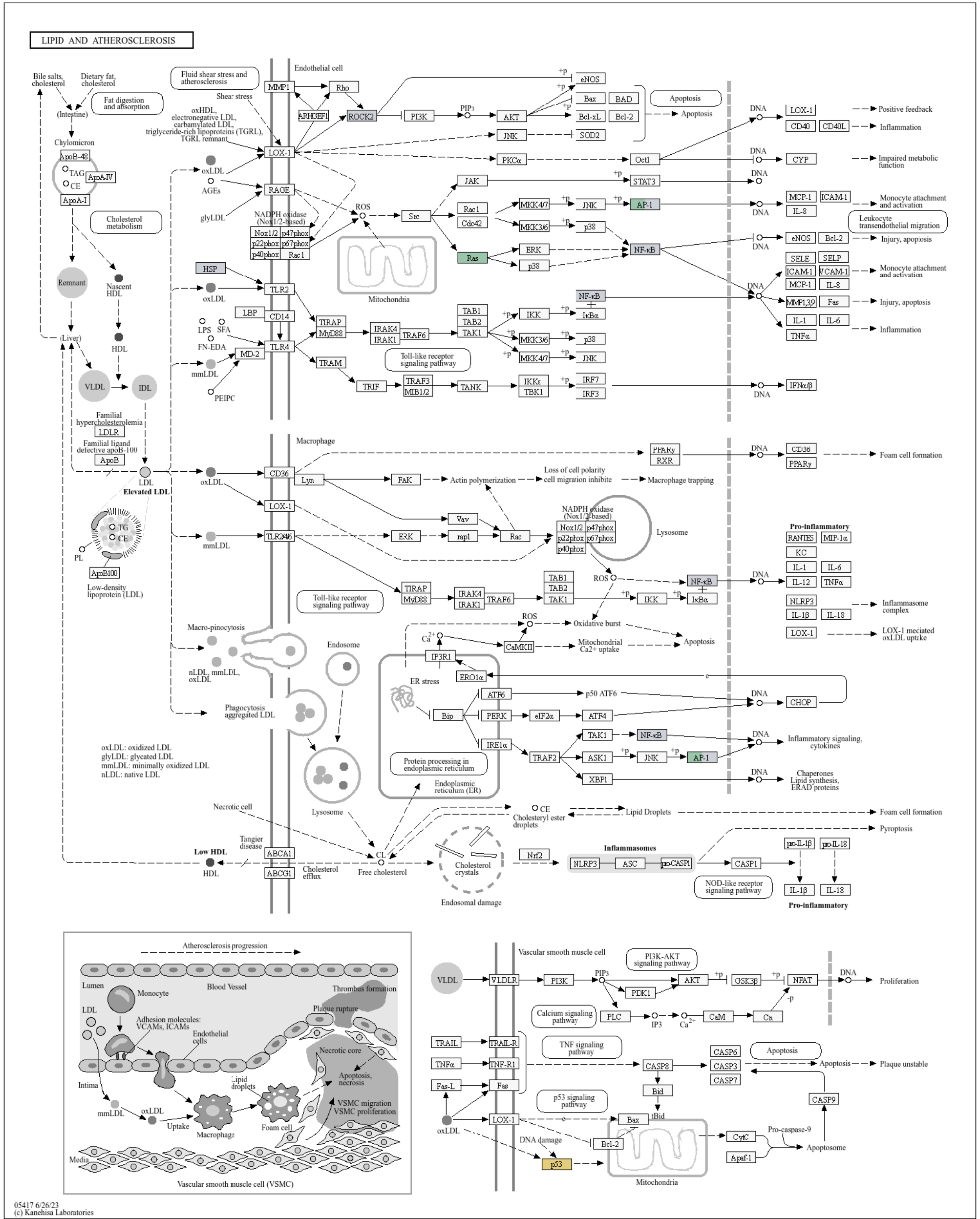

**miR-139-5p | Chemical carcinogenesis - receptor activation (hsa05207) p.adj = 9.3e-05**

Oncogene (3) | Dual-role (0) | Tumor suppressor (0) | Unclassified target (5)

COSMIC CGC class of colorectal-context validated targets; white = not targeted. Split boxes (mixed classes): FOS

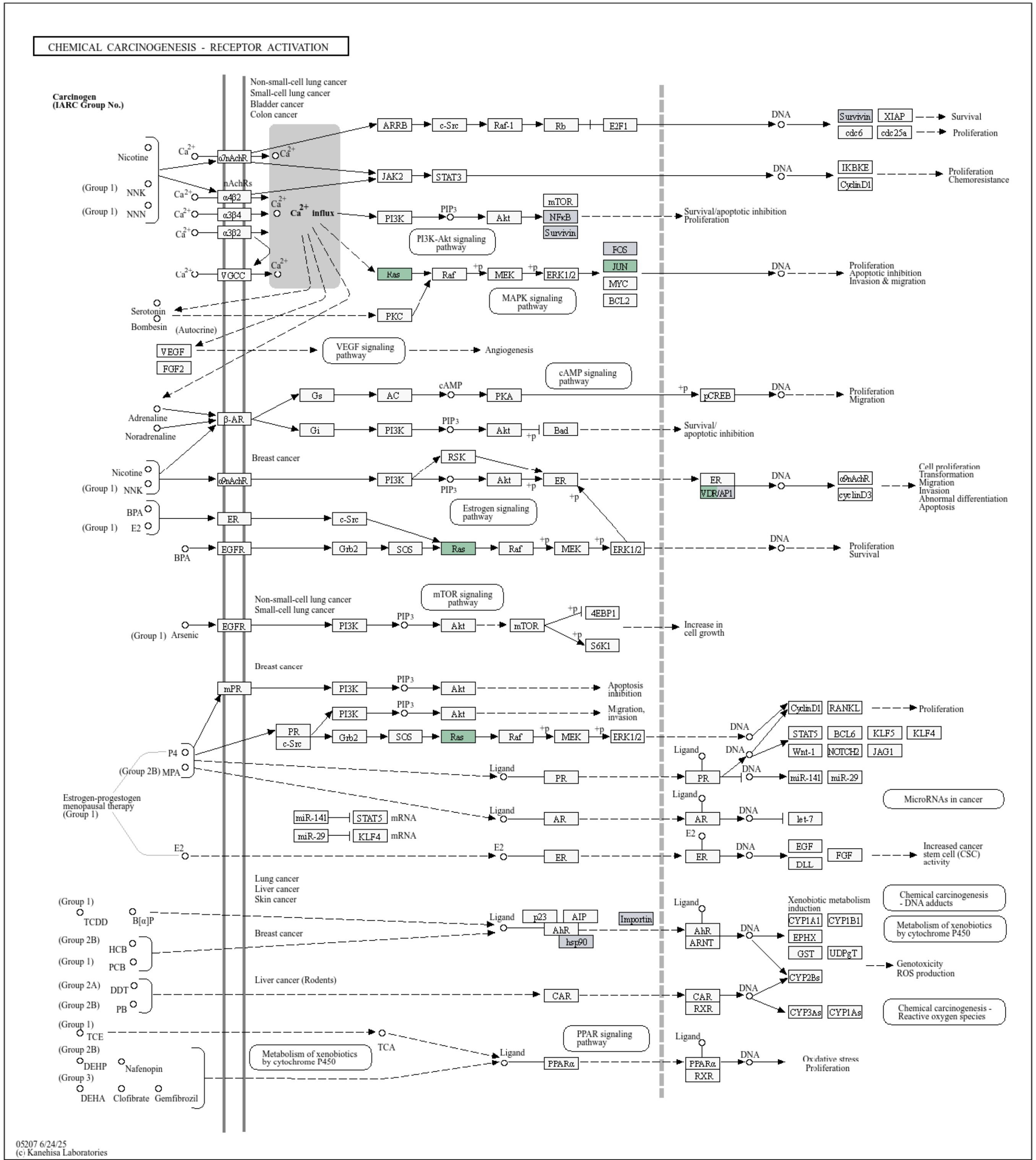

### hsa-miR-375

Colorectal cancer | Cancer Gene Census class

**miR-375 | HIF-1 signaling pathway (hsa04066) p.adj = 0.00039**

Oncogene (3)  Dual-role (0)  Tumor suppressor (0)  Unclassified target (9)

COSMIC CGC class of colorectal-context validated targets; white = not targeted. Split boxes (mixed classes): EGFR

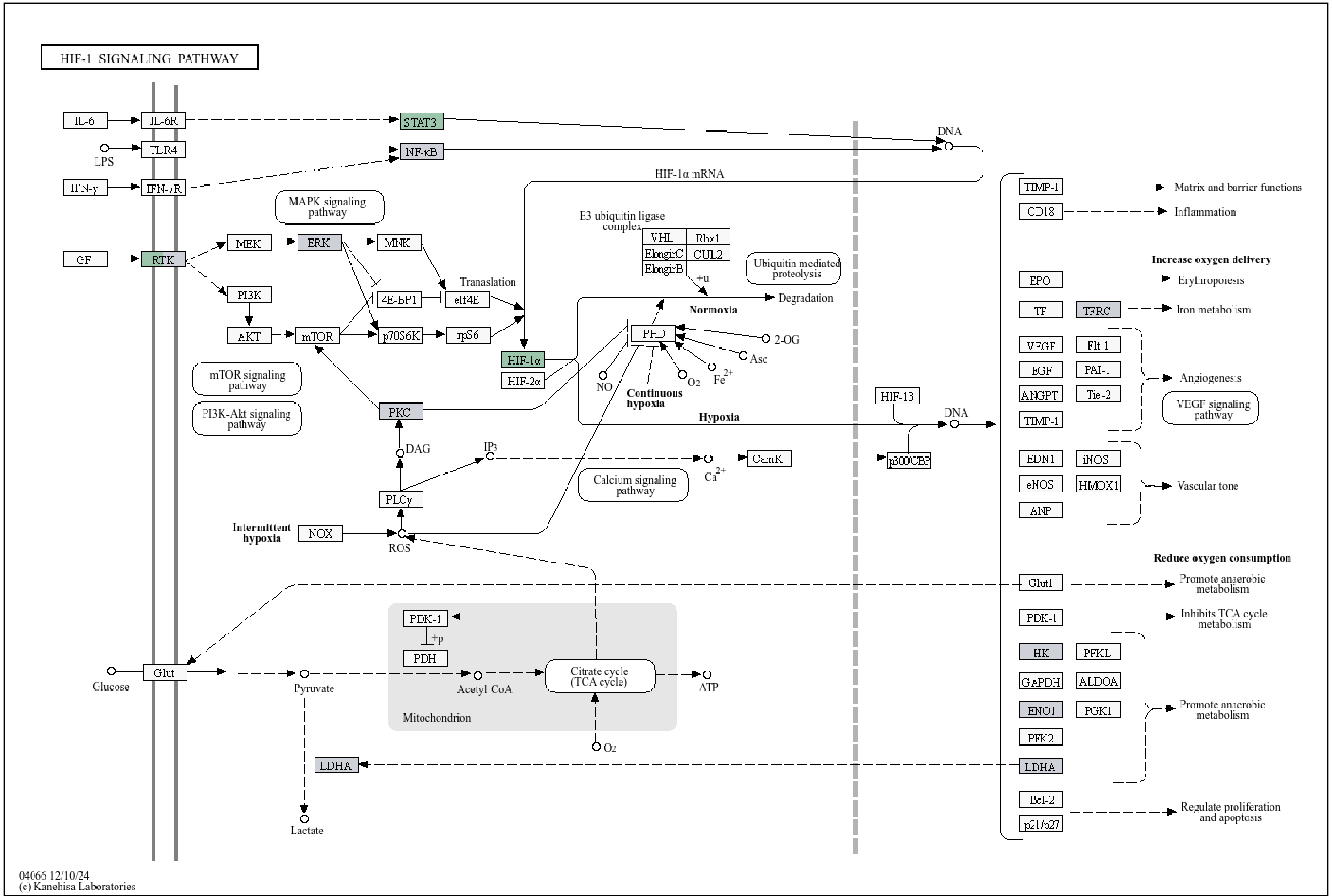

**miR-375 | Hepatitis C (hsa05160) p.adj = 0.0014**

Oncogene (3)
Dual-role (1)
Tumor suppressor (1)
Unclassified target (8)
COSMIC CGC class of colorectal-context validated targets; white = not targeted

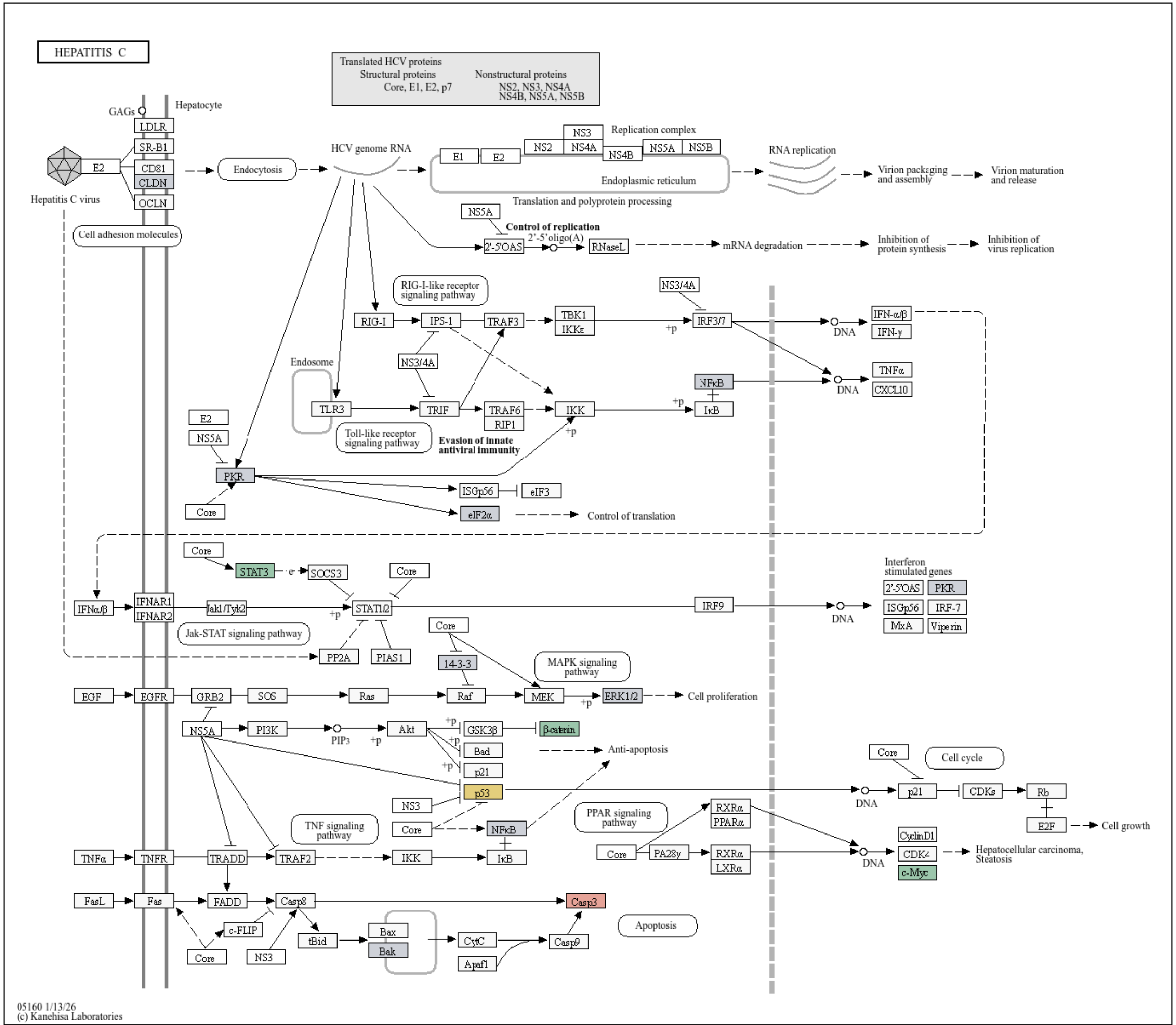

### miR-375 | Apoptosis (hsa04210) p.adj = 0.0014

Oncogene (0)
Dual-role (2)
Tumor suppressor (1)
Unclassified target (9)

COSMIC CGC class of colorectal-context validated targets; white = not targeted. Split boxes (mixed classes): BIRC2

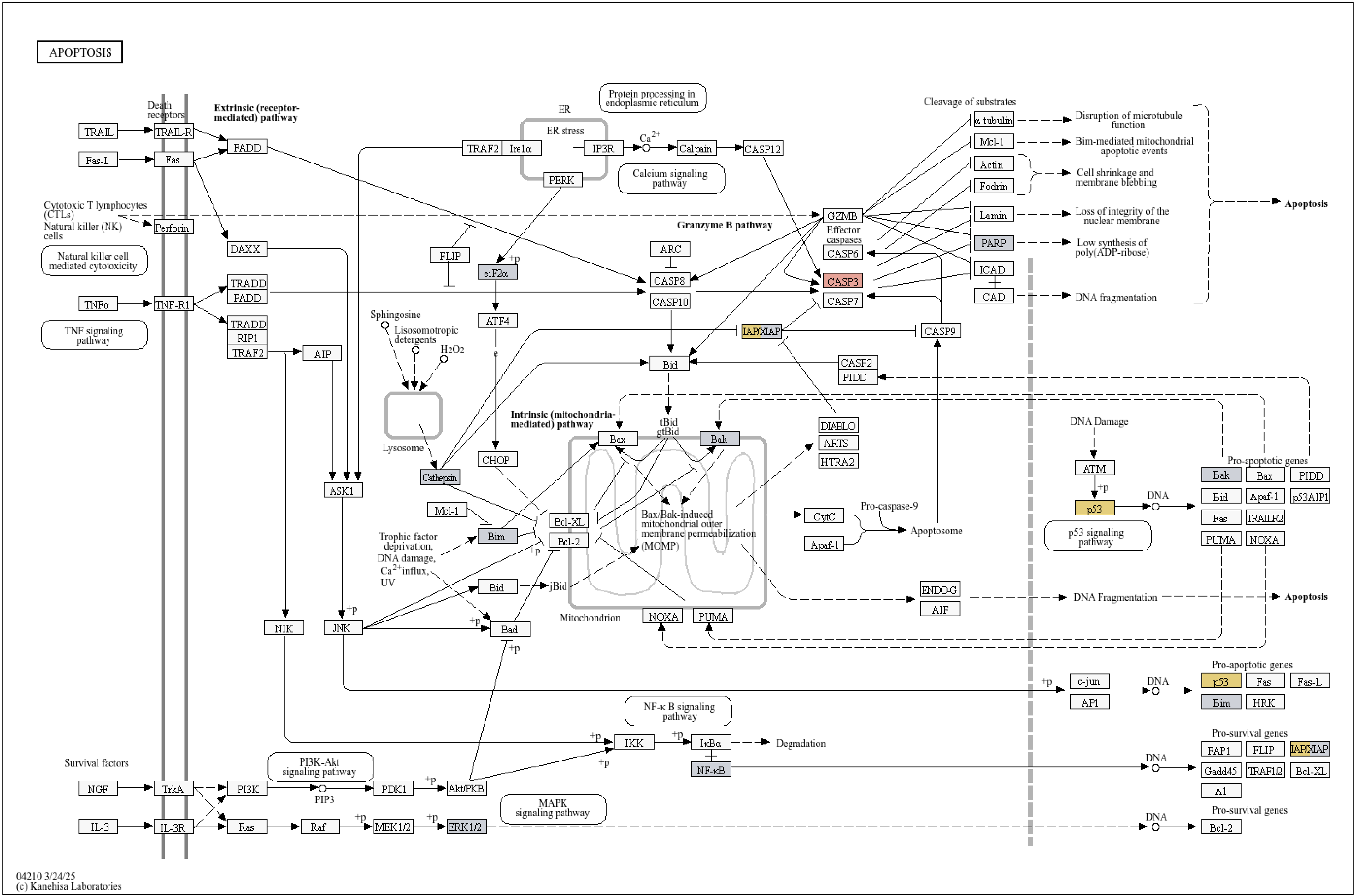

**miR-375 | Proteoglycans in cancer (hsa05205) p.adj = 0.0026**

Oncogene (5) | Dual-role (2) | Tumor suppressor (1) | Unclassified target (6)

COSMIC CGC class of colorectal-context validated targets; white = not targeted

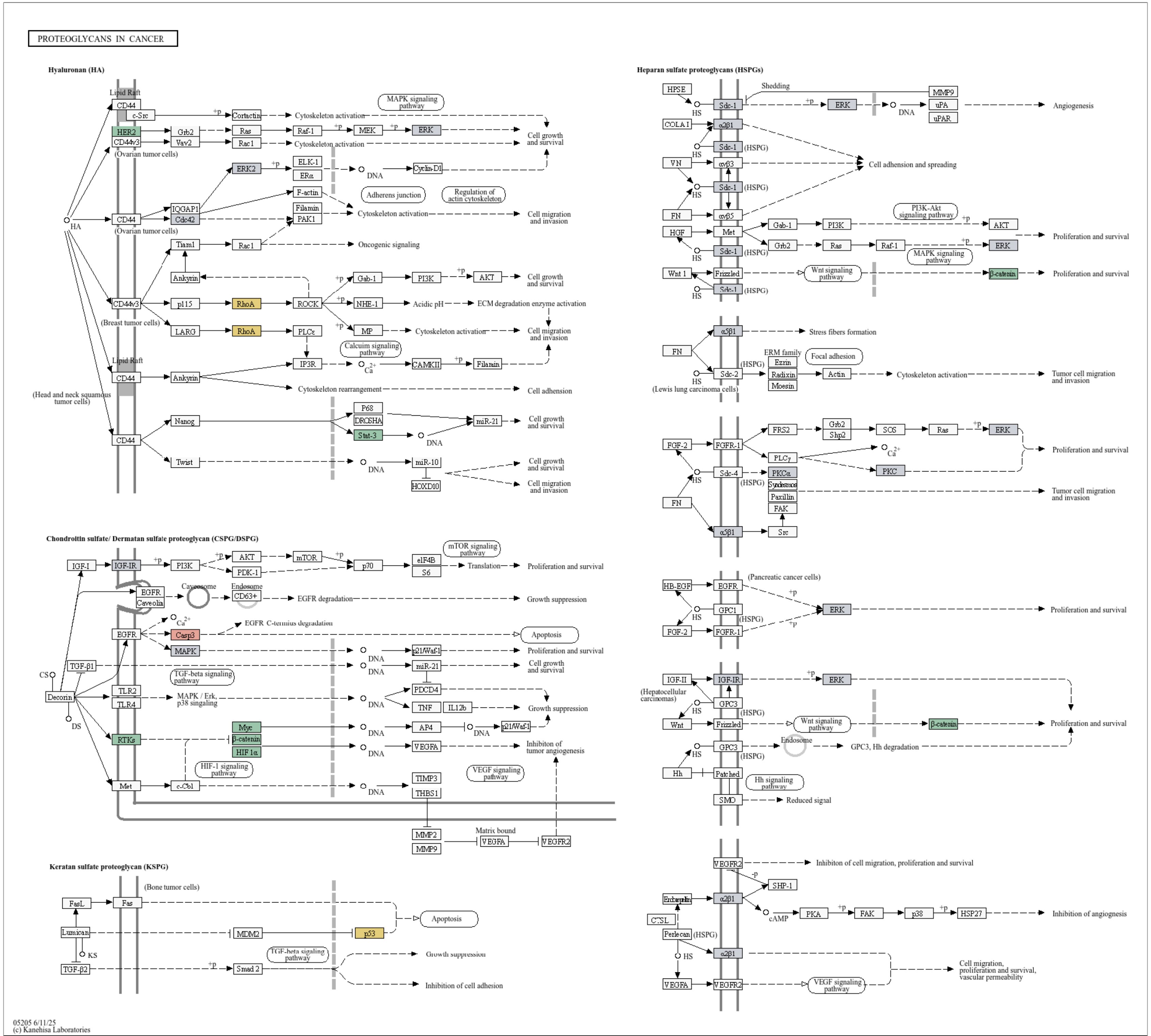

**miR-375 | Viral carcinogenesis (hsa05203) p.adj = 0.0026**

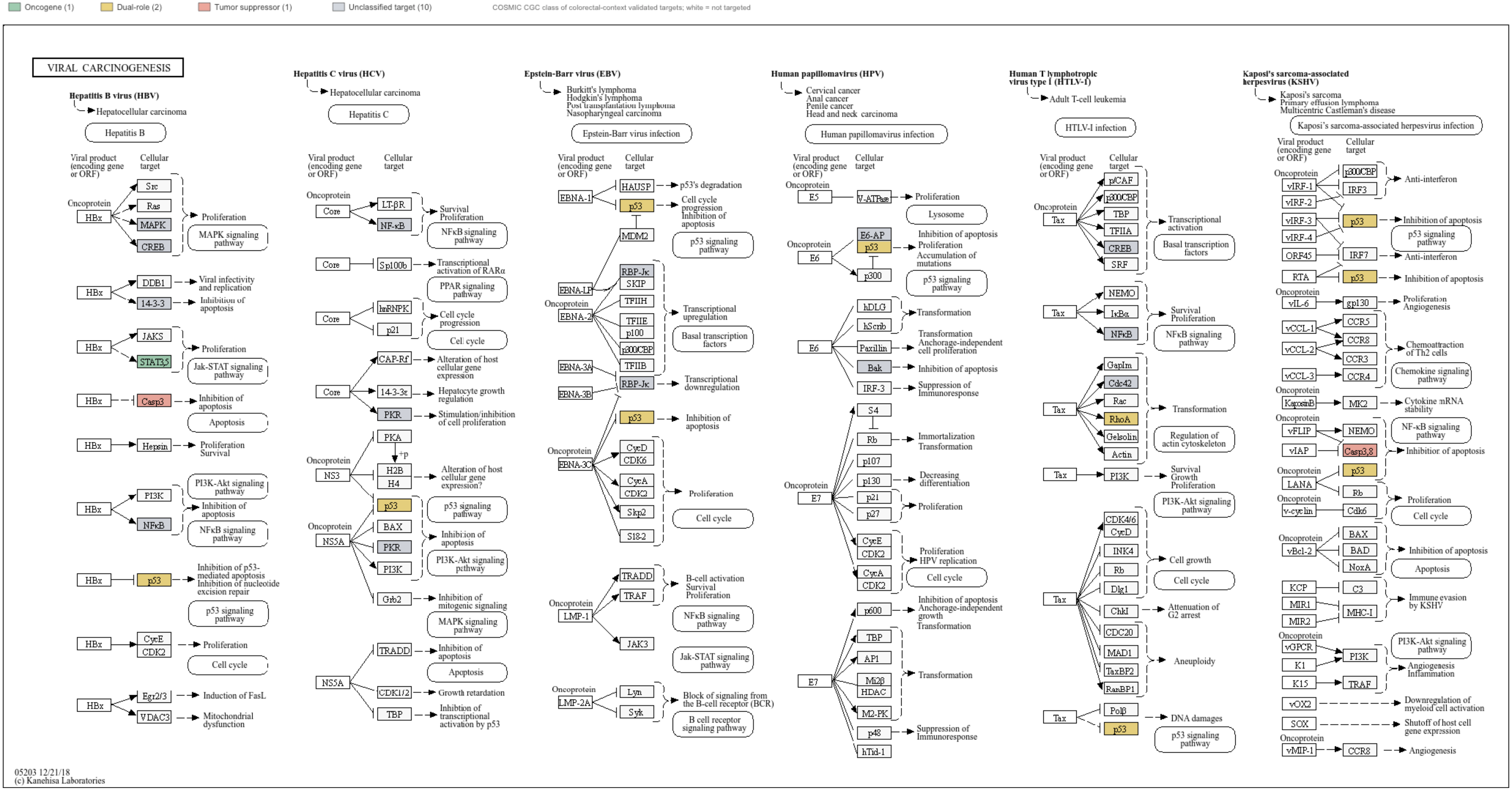

**miR-375 | Thyroid cancer (hsa05216) p.adj = 0.003**

Oncogene (2) | Dual-role (1) | Tumor suppressor (0) | Unclassified target (3)

COSMIC CGC class of colorectal-context validated targets; white = not targeted

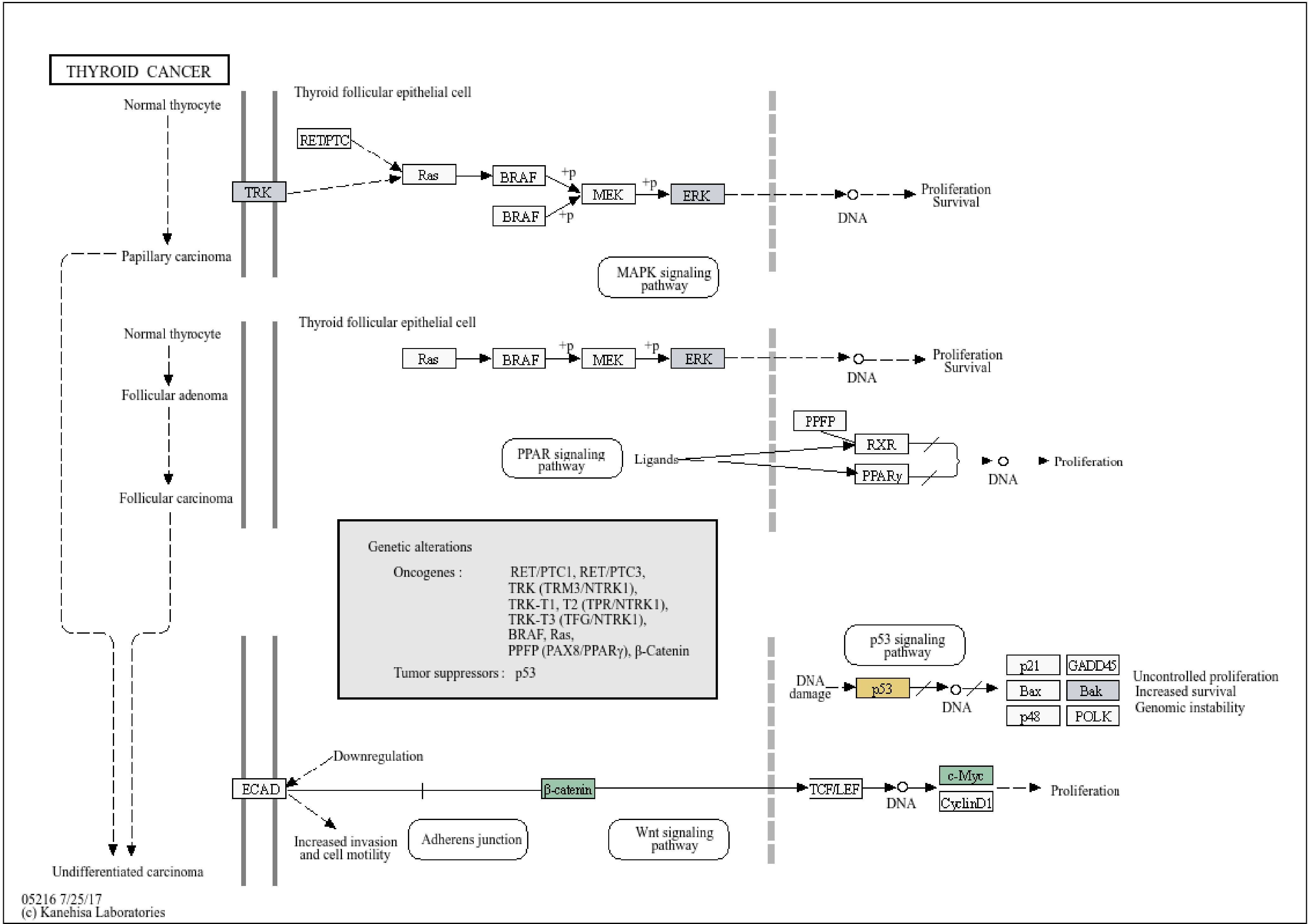

### miR-375 | Small cell lung cancer (hsa05222) p.adj = 0.003

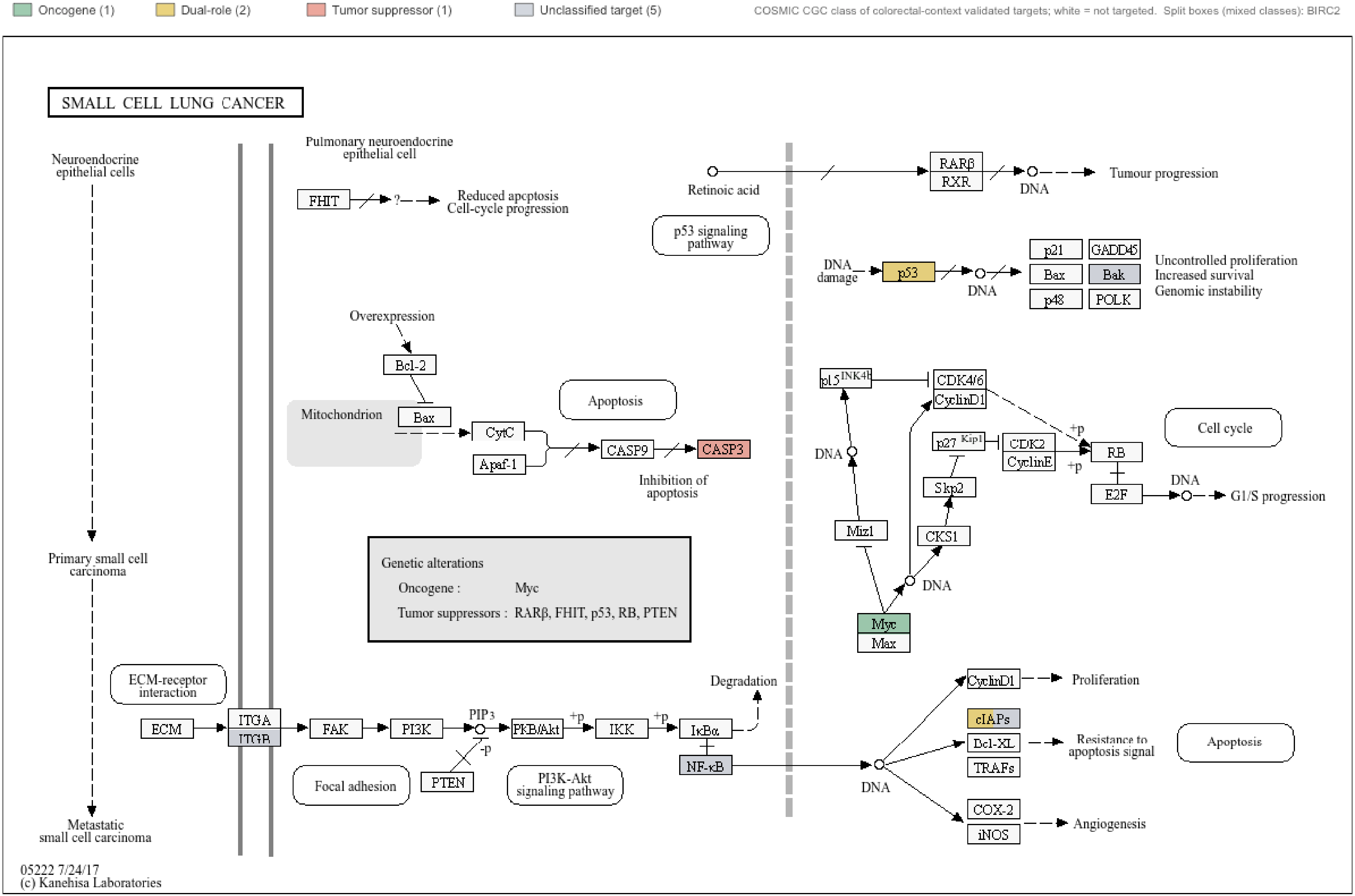

**miR-375 | Chemical carcinogenesis - receptor activation (hsa05207) p.adj = 0.003**

Oncogene (2) | Dual-role (1) | Tumor suppressor (0) | Unclassified target (11)

COSMIC CGC class of colorectal-context validated targets; white = not targeted

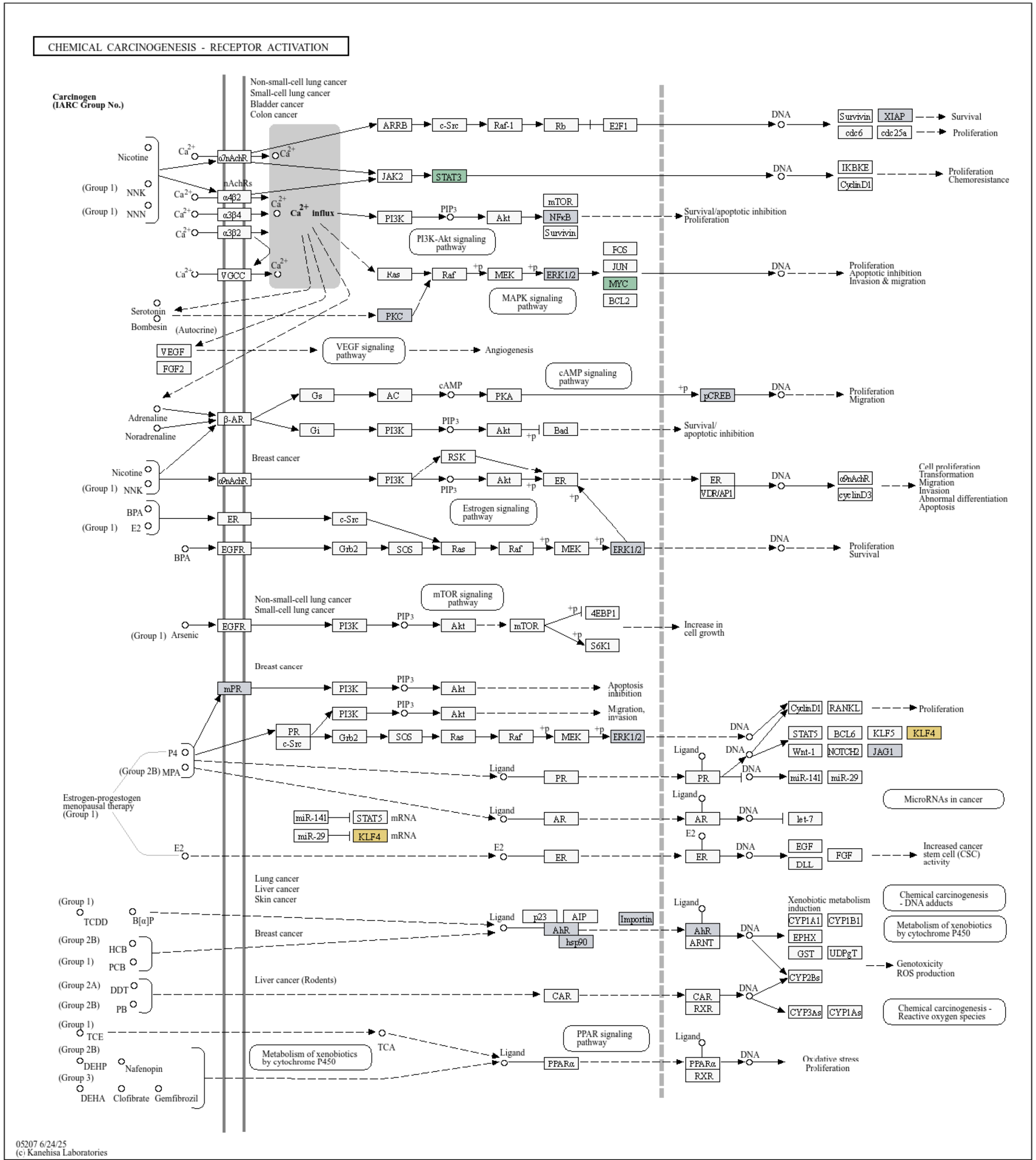

**miR-375 | TNF signaling pathway (hsa04668) p.adj = 0.0033**

Oncogene (0) | Dual-role (2) | Tumor suppressor (1) | Unclassified target (7)

COSMIC CGC class of colorectal-context validated targets; white = not targeted

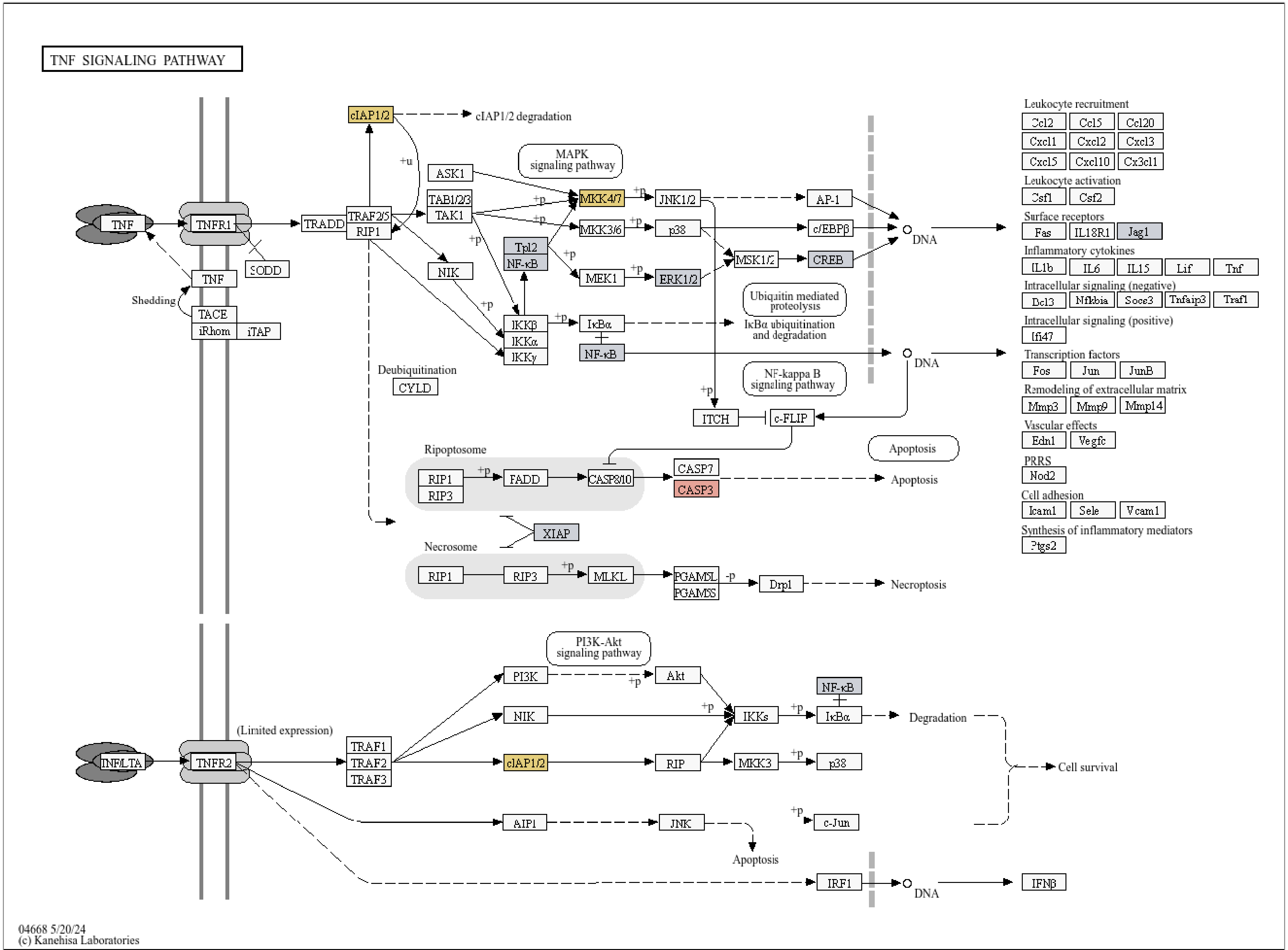

### miR-375 | Pancreatic cancer (hsa05212) p.adj = 0.0033

Oncogene (2) | Dual-role (1) | Tumor suppressor (0) | Unclassified target (5)

COSMIC CGC class of colorectal-context validated targets; white = not targeted

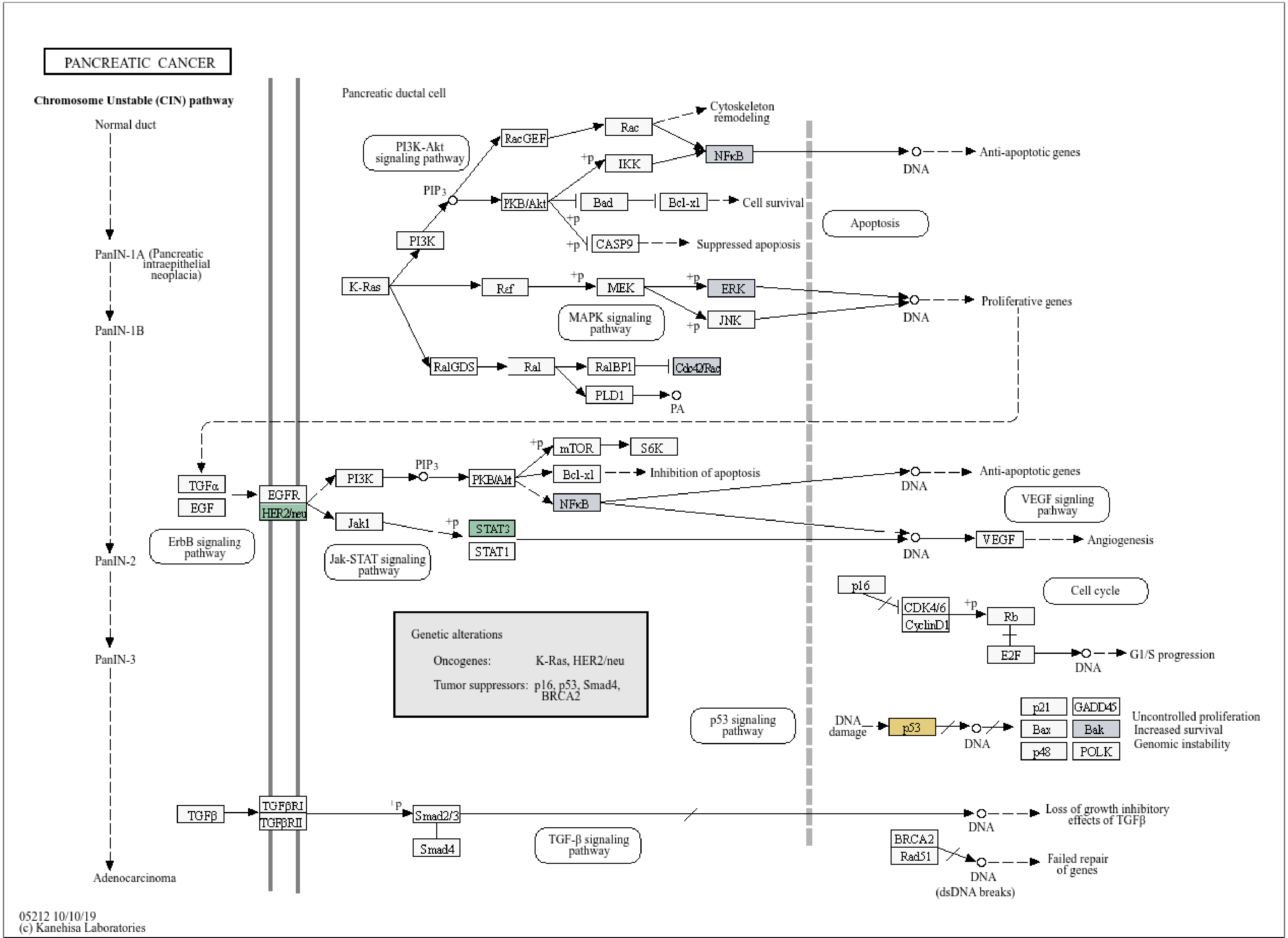

### hsa-miR-204-5p

Ovarian cancer | Cancer Gene Census class

**miR-204-5p | Hippo signaling pathway (hsa04390) p.adj = 0.00014**

Oncogene (1)
Dual-role (1)
Tumor suppressor (3)
Unclassified target (7)

COSMIC CGC class of ovarian-context validated targets; white = not targeted. Split boxes (mixed classes): [illegible]

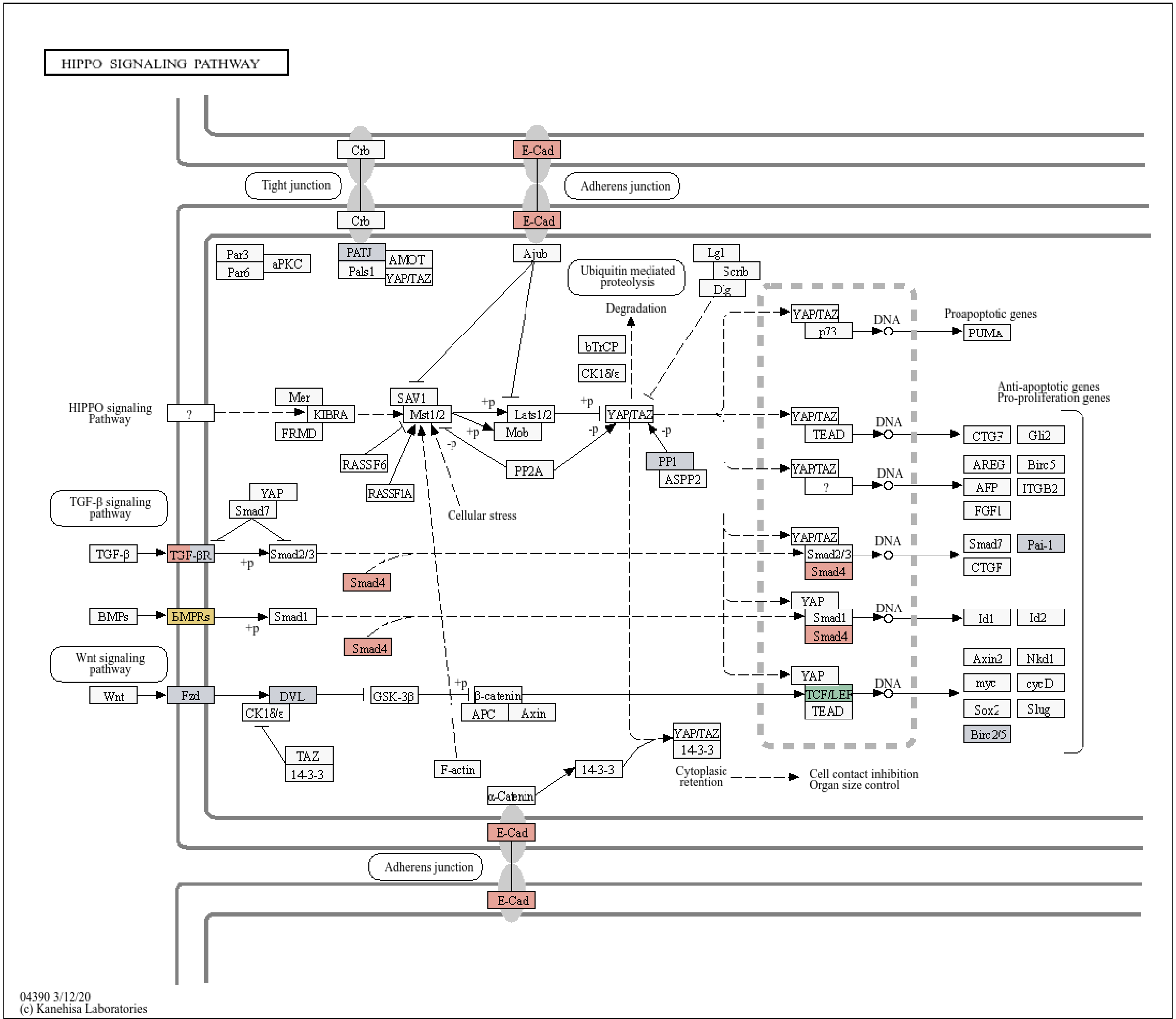

### miR-204-5p | MicroRNAs in cancer (hsa05206) p.adj = 0.00014

Oncogene (4)
Dual-role (1)
Tumor suppressor (0)
Unclassified target (12)

COSMIC CGC class of ovarian-context validated targets; white = not targeted

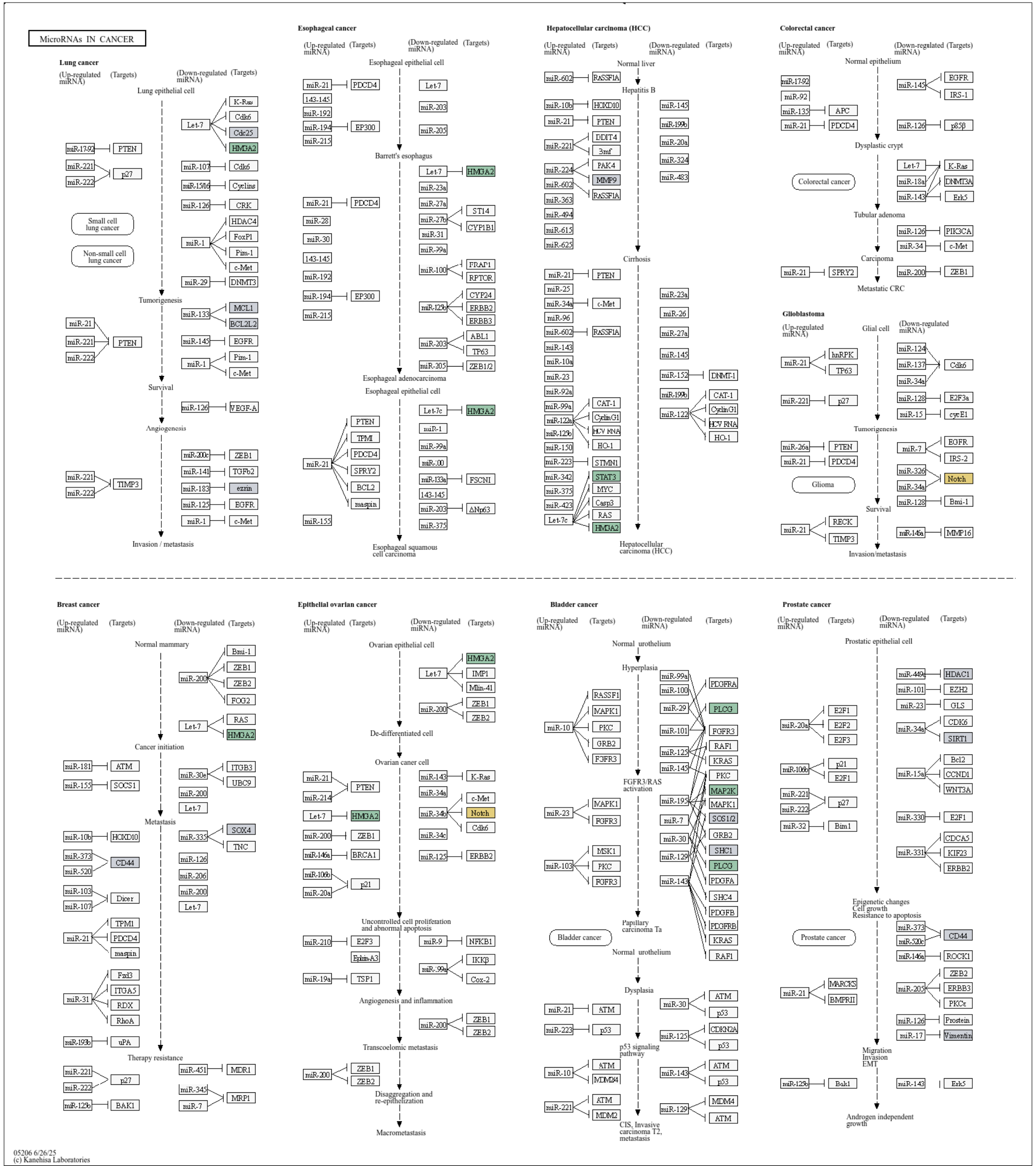

**miR-204-5p | Th17 cell differentiation (hsa04659) p.adj = 0.00014**

Oncogene (2)   Dual-role (0)   Tumor suppressor (2)   Unclassified target (6)

COSMIC CGC class of ovarian-context validated targets; white = not targeted. Split boxes (mixed classes): TGFBR1

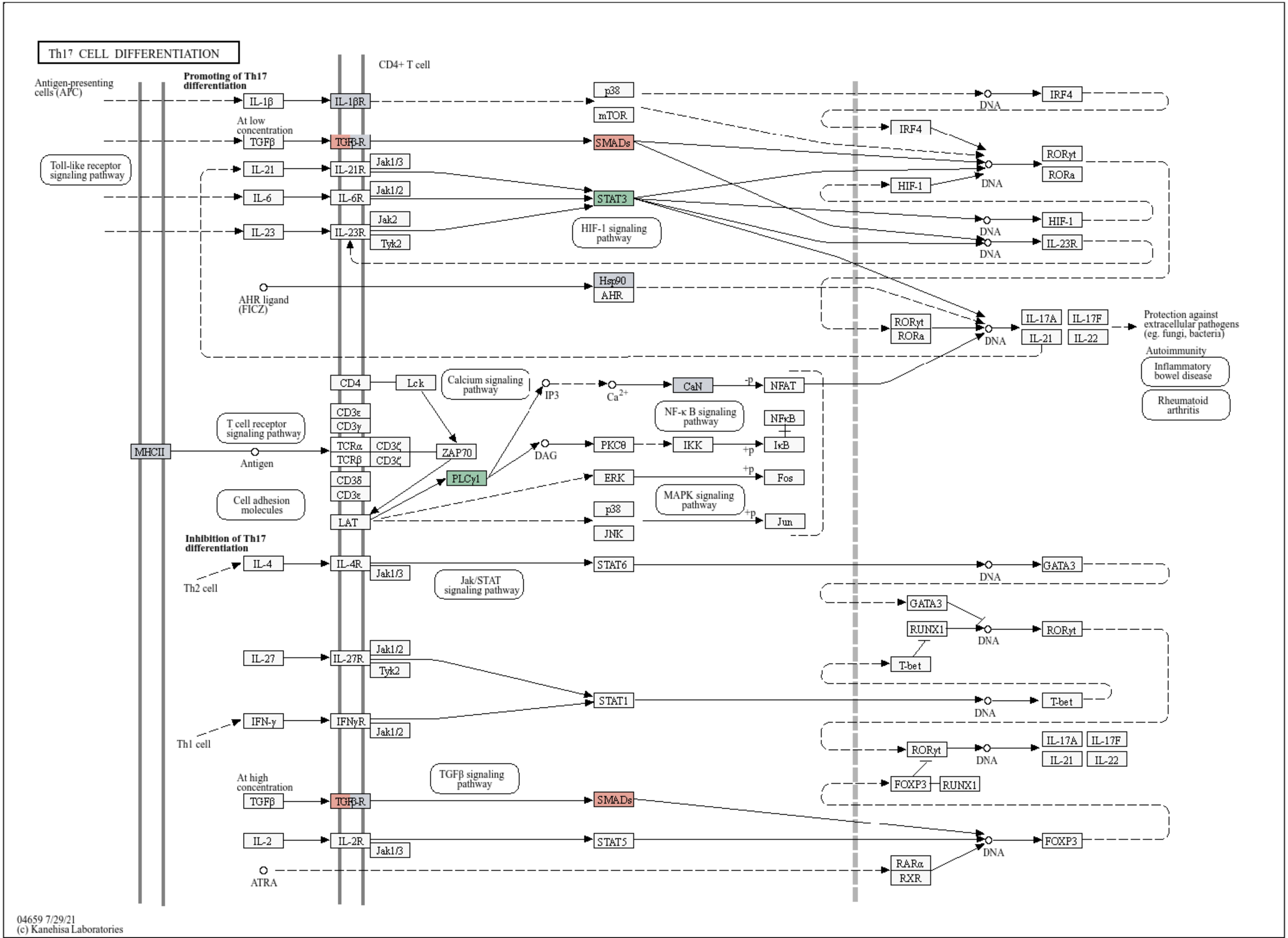

### miR-204-5p | AGE-RAGE signaling pathway in diabetic complications (hsa04933) p.adj = 0.00045

Oncogene (2)  Dual-role (0)  Tumor suppressor (2)  Unclassified target (5)

COSMIC CGC class of ovarian-context validated targets; white = not targeted

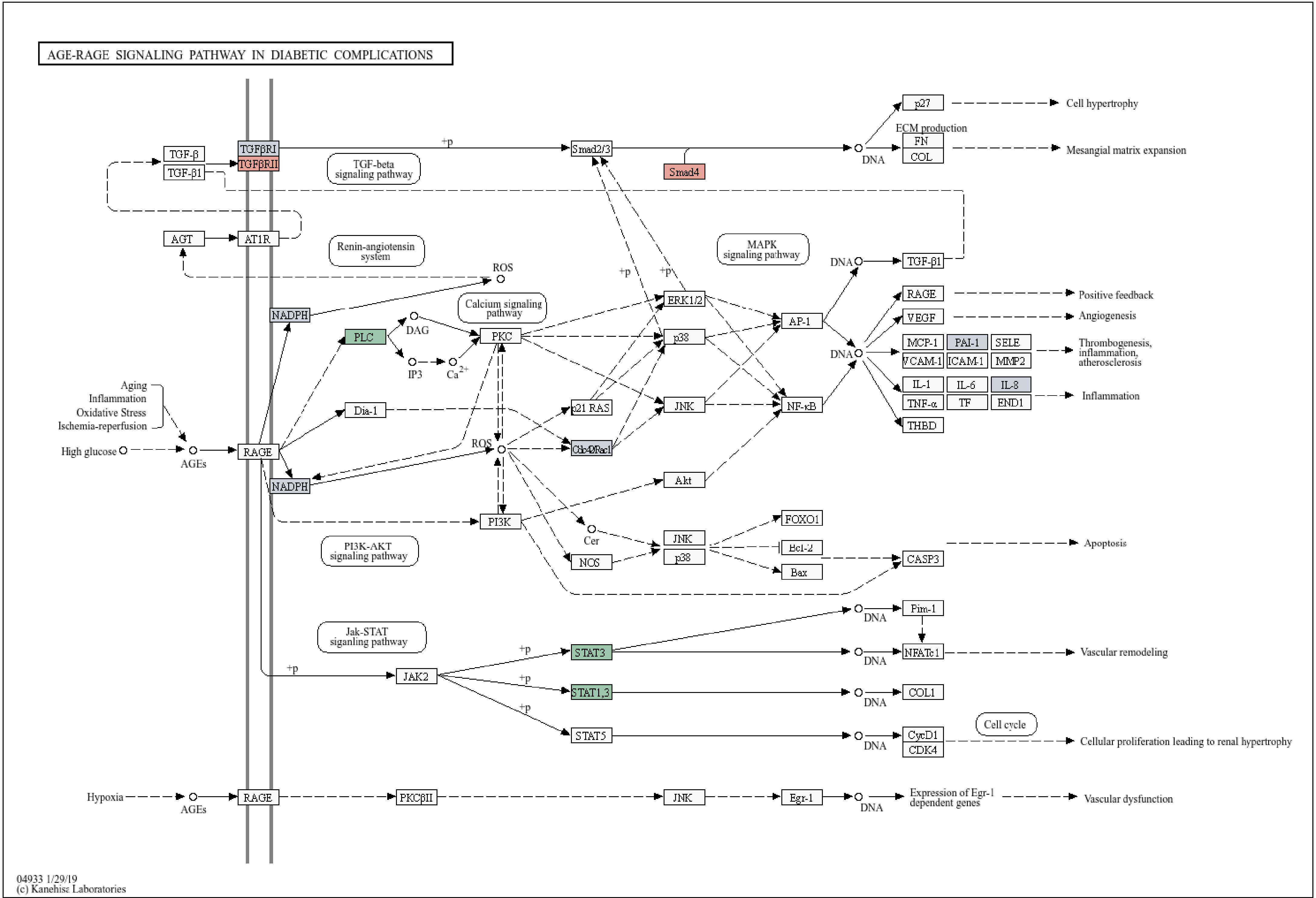

**miR-204-5p | Hepatitis B (hsa05161) p.adj = 0.00052**

Oncogene (3) | Dual-role (0) | Tumor suppressor (2) | Unclassified target (6)

COSMIC CGC class of ovarian-context validated targets; white = not targeted. Split boxes (mixed classes): CREB3

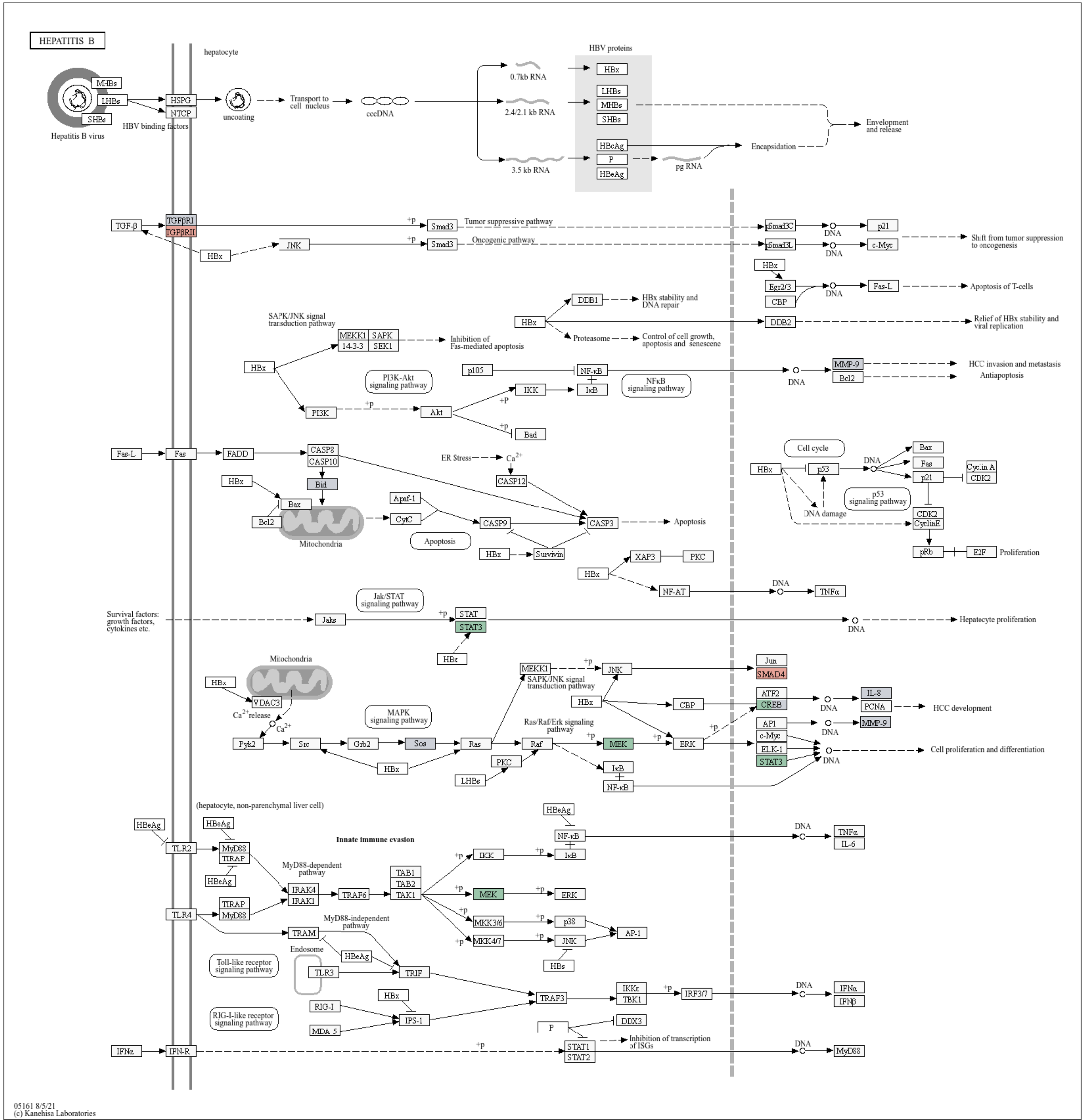

**miR-204-5p | Proteoglycans in cancer (hsa05205) p.adj = 0.00068**

Oncogene (3)   Dual-role (0)   Tumor suppressor (0)   Unclassified target (9)   COSMIC CGC class of ovarian-context validated targets; white = not targeted

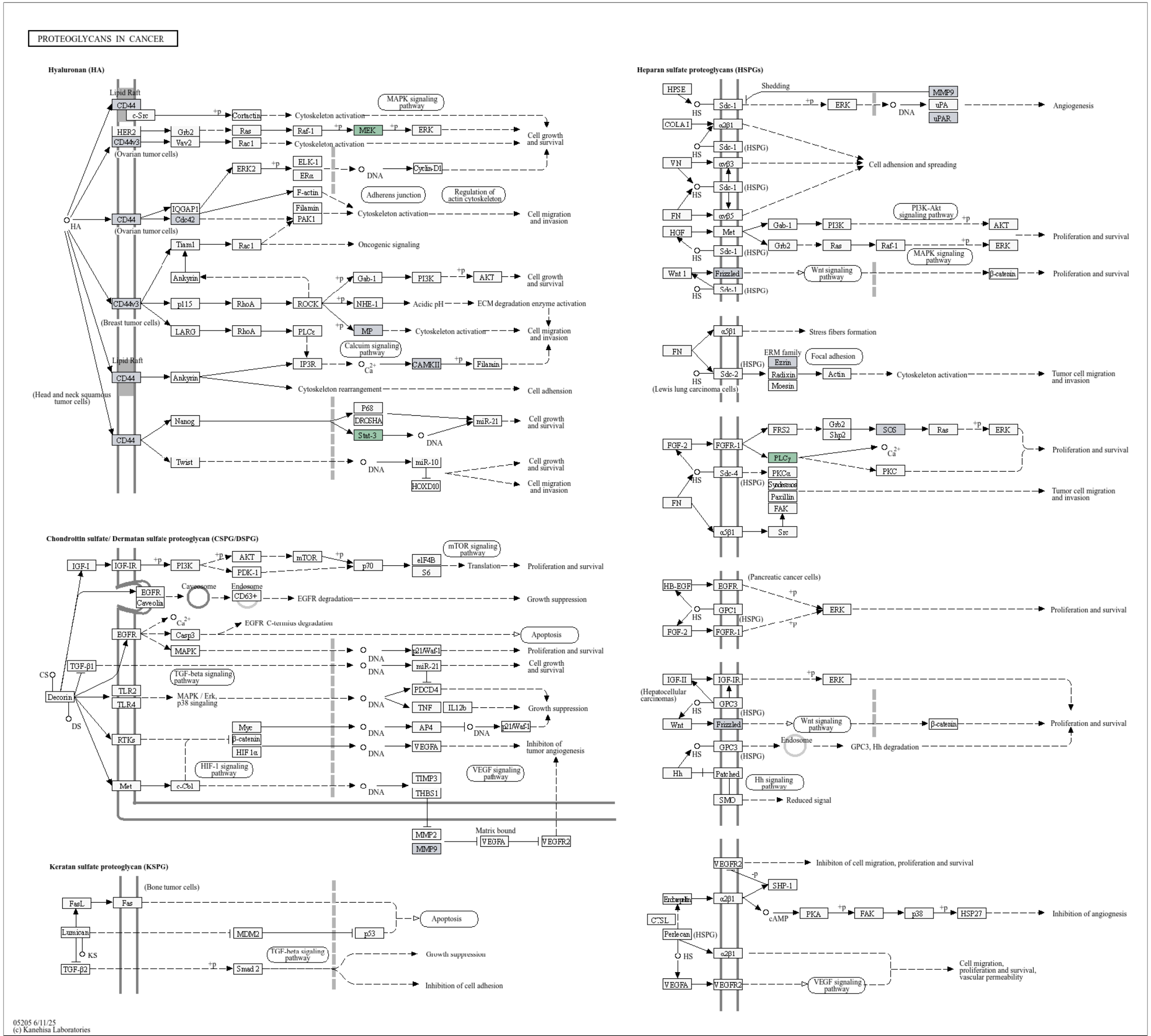

**miR-204-5p | Gastric cancer (hsa05226) p.adj = 0.001**

Oncogene (2)  Dual-role (0)  Tumor suppressor (3)  Unclassified target (5)  COSMIC CGC class of ovarian-context validated targets; white = not targeted

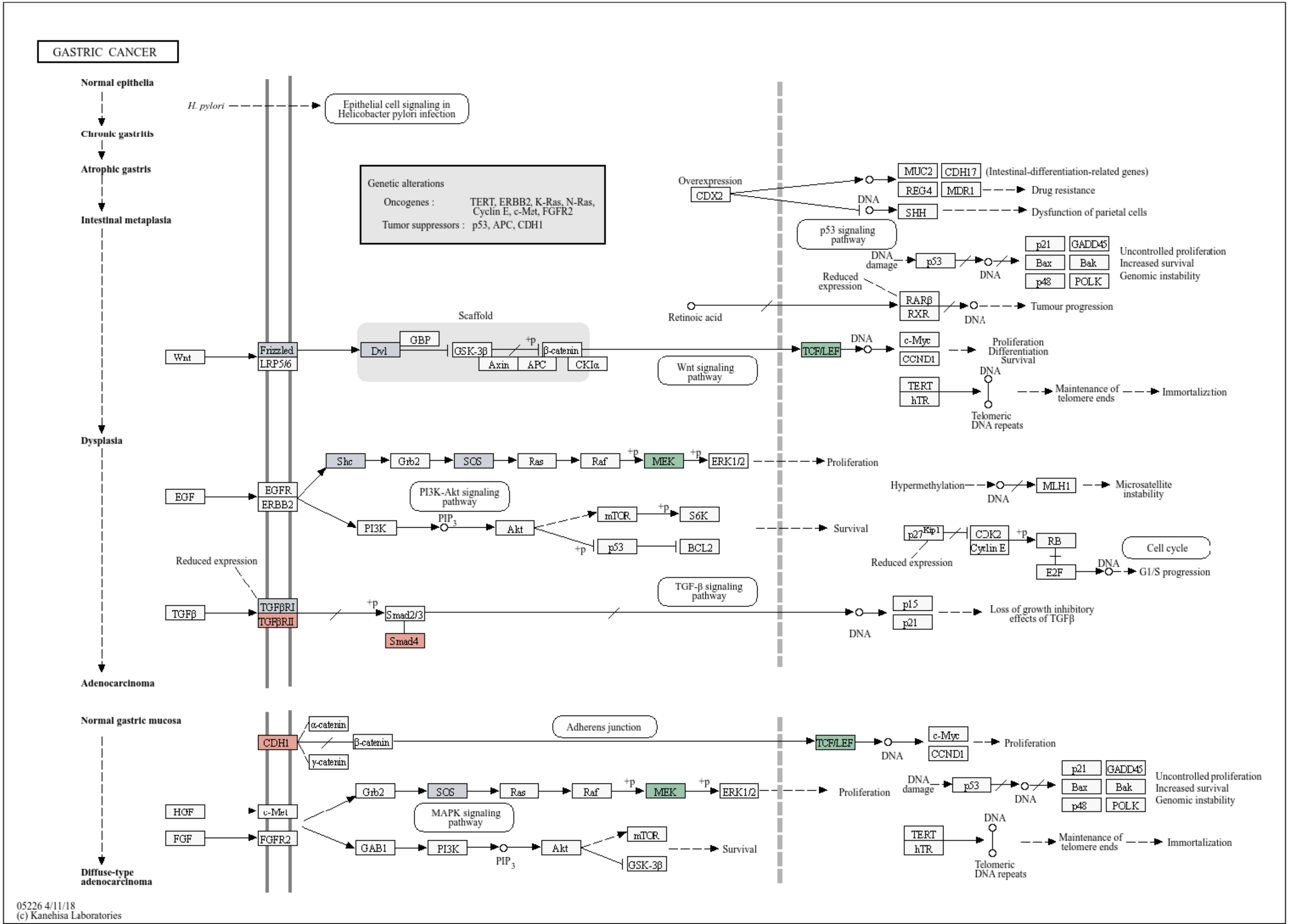

**miR-204-5p | Amphetamine addiction (hsa05031) p.adj = 0.001**

Oncogene (1)
Dual-role (0)
Tumor suppressor (0)
Unclassified target (6)

COSMIC CGC class of ovarian-context validated targets; white = not targeted. Split boxes (mixed classes): CREB3

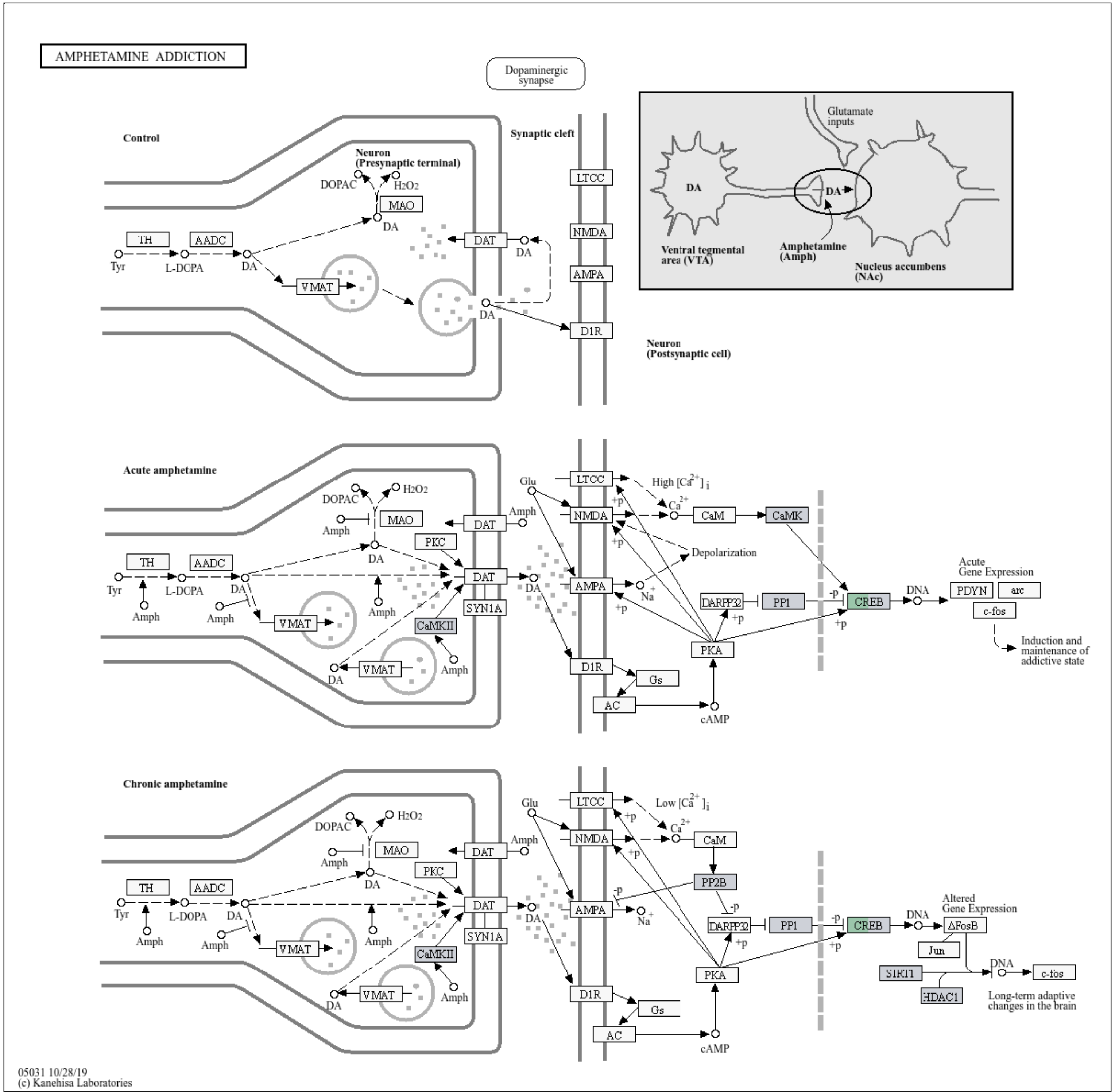

**miR-204-5p | Kaposi sarcoma-associated herpesvirus infection (hsa05167) p.adj = 0.0016**

Oncogene (5) | Dual-role (0) | Tumor suppressor (0) | Unclassified target (6)

COSMIC CGC class of ovarian-context validated targets; white = not targeted

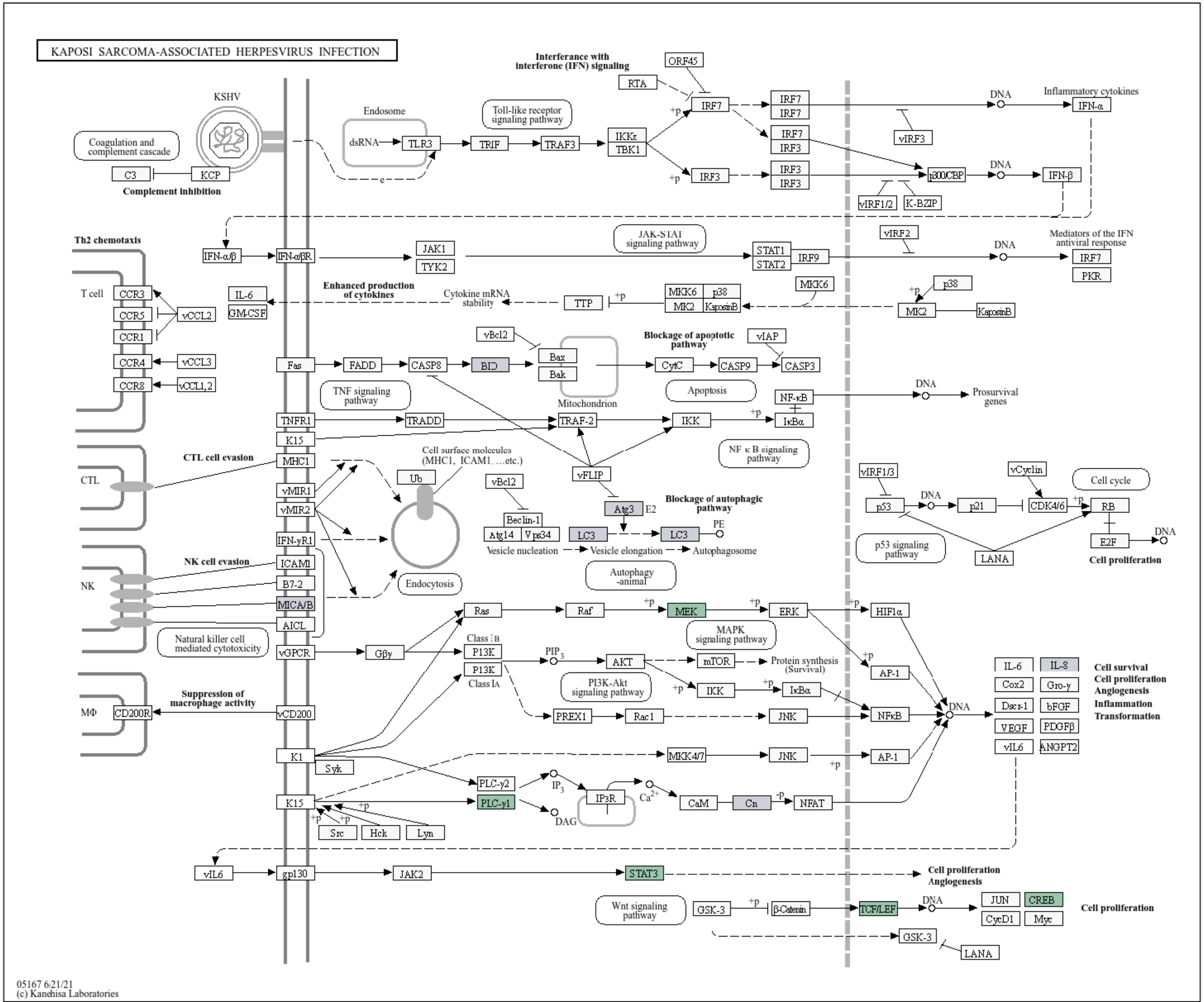

**miR-204-5p | Chronic myeloid leukemia (hsa05220) p.adj = 0.0017**

Oncogene (1) | Dual-role (0) | Tumor suppressor (2) | Unclassified target (4)

COSMIC CGC class of ovarian-context validated targets; white = not targeted

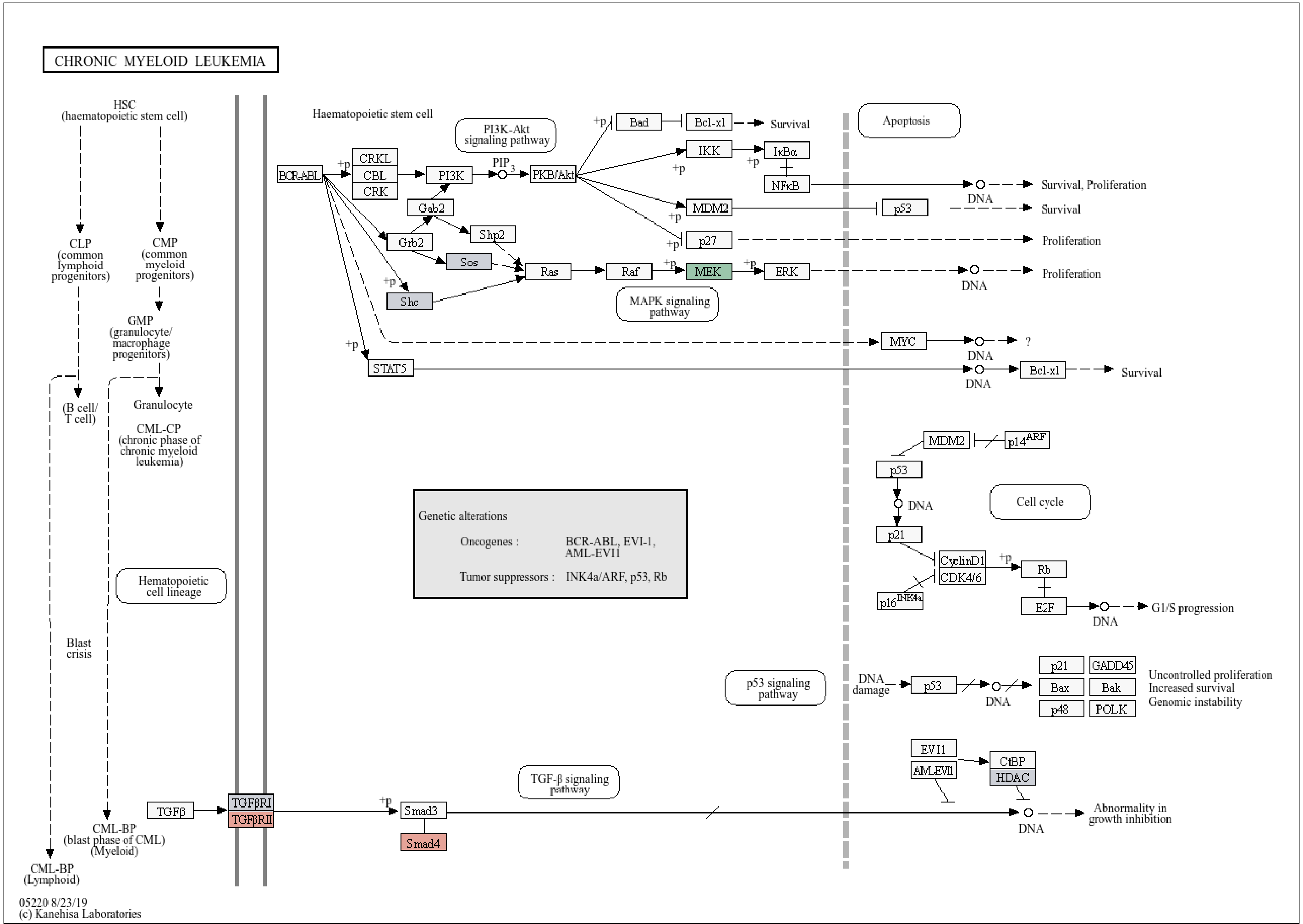

### hsa-miR-34a-5p

Ovarian cancer | Cancer Gene Census class

**miR-34a-5p | Apoptosis (hsa04210) p.adj = 2.3e-15**

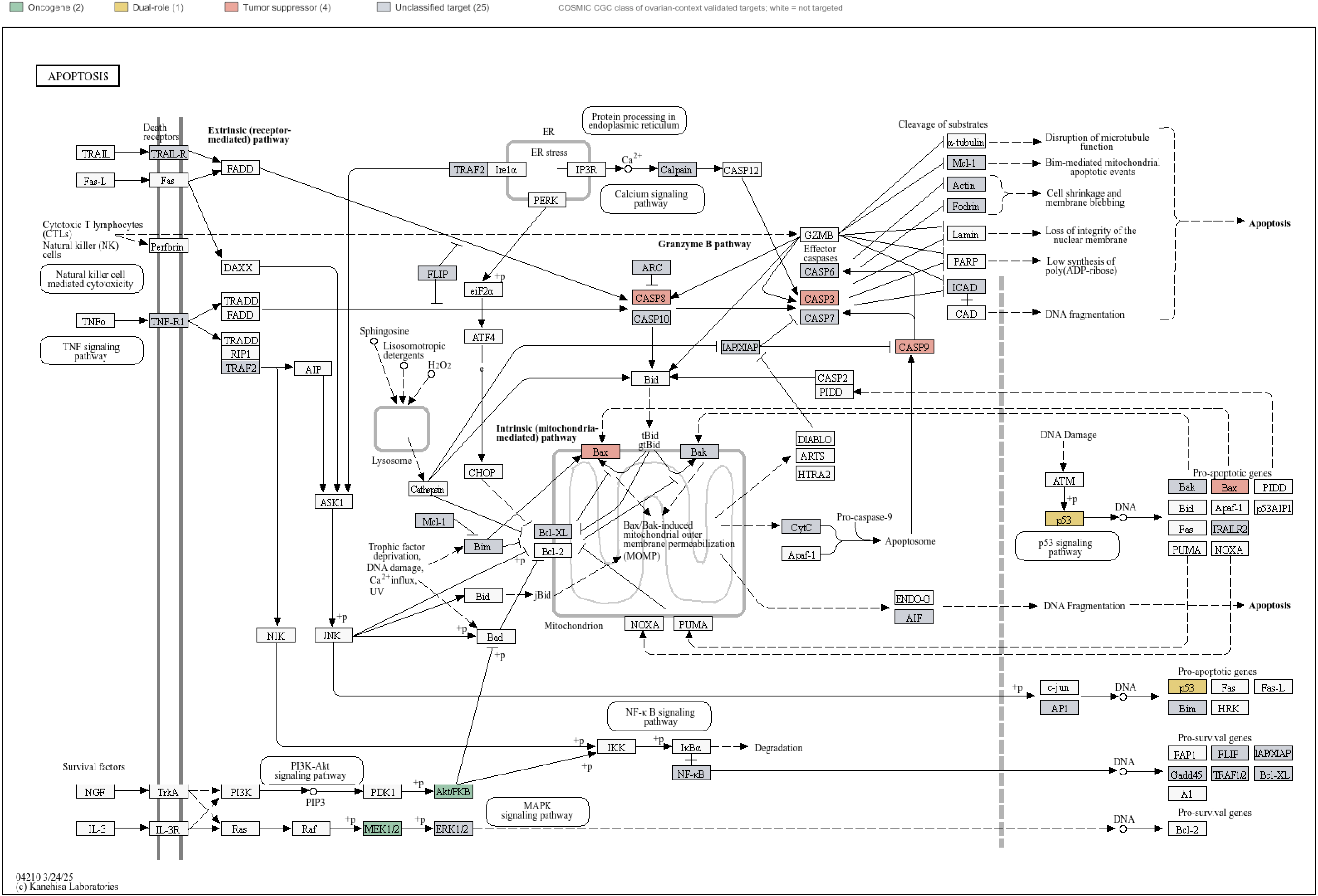

### miR-34a-5p | Pancreatic cancer (hsa05212) p.adj = 1.7e-12

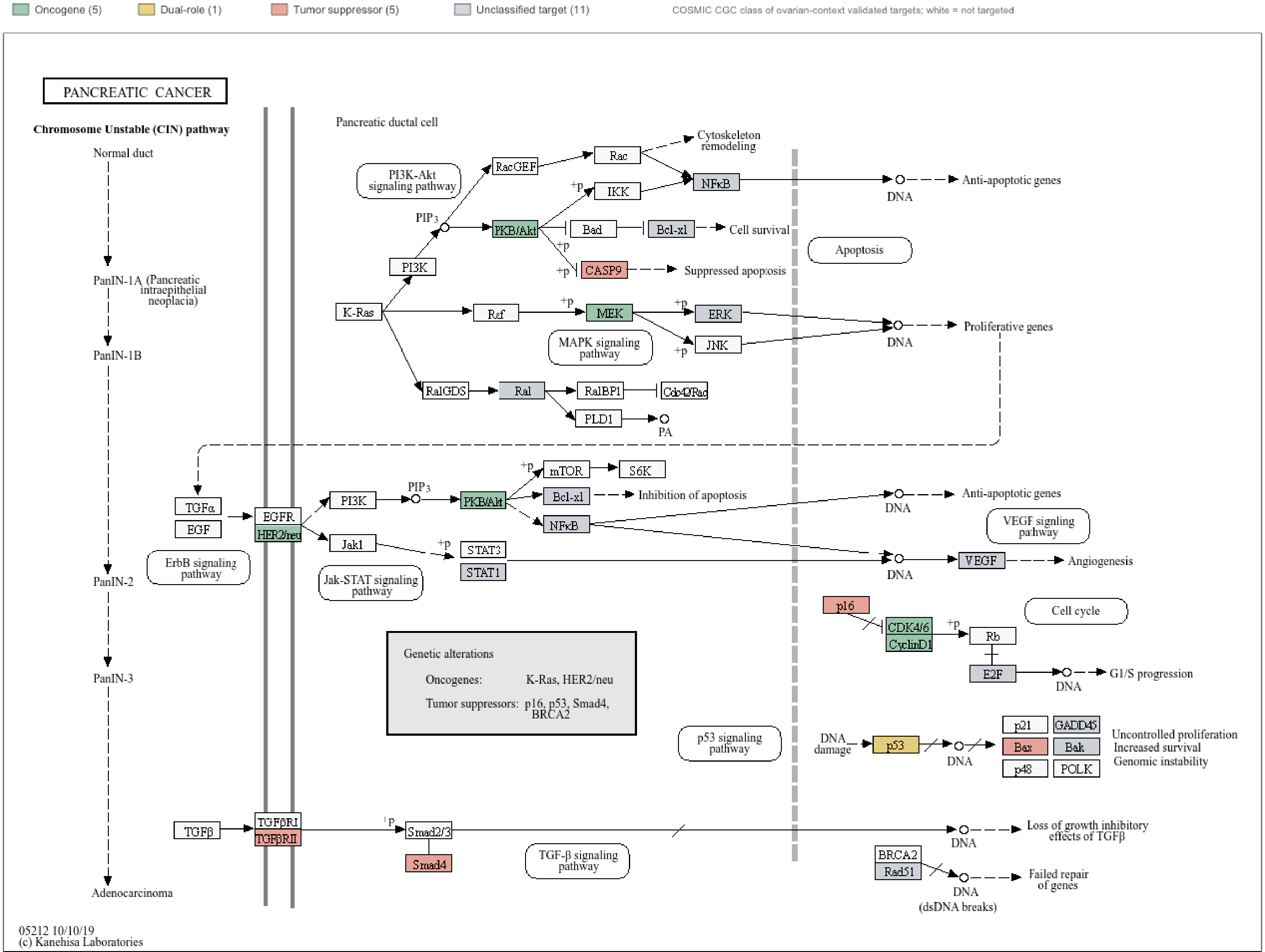

**miR-34a-5p | Colorectal cancer (hsa05210) p.adj = 1.8e-12**

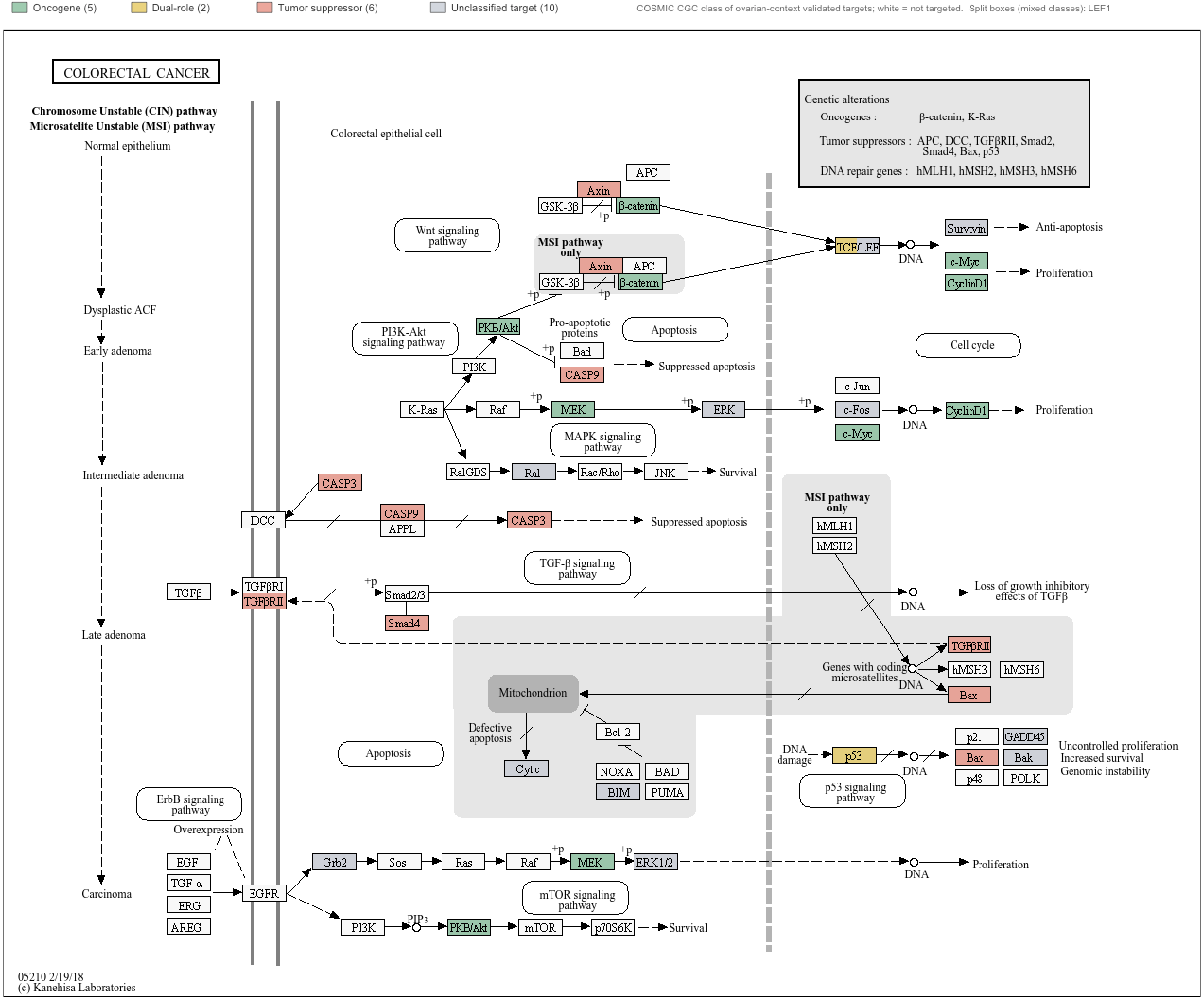

**miR-34a-5p | Apoptosis - multiple species (hsa04215) p.adj = 3.3e-12**

Oncogene (1) | Dual-role (0) | Tumor suppressor (4) | Unclassified target (10)

COSMIC CGC class of ovarian-context validated targets; white = not targeted

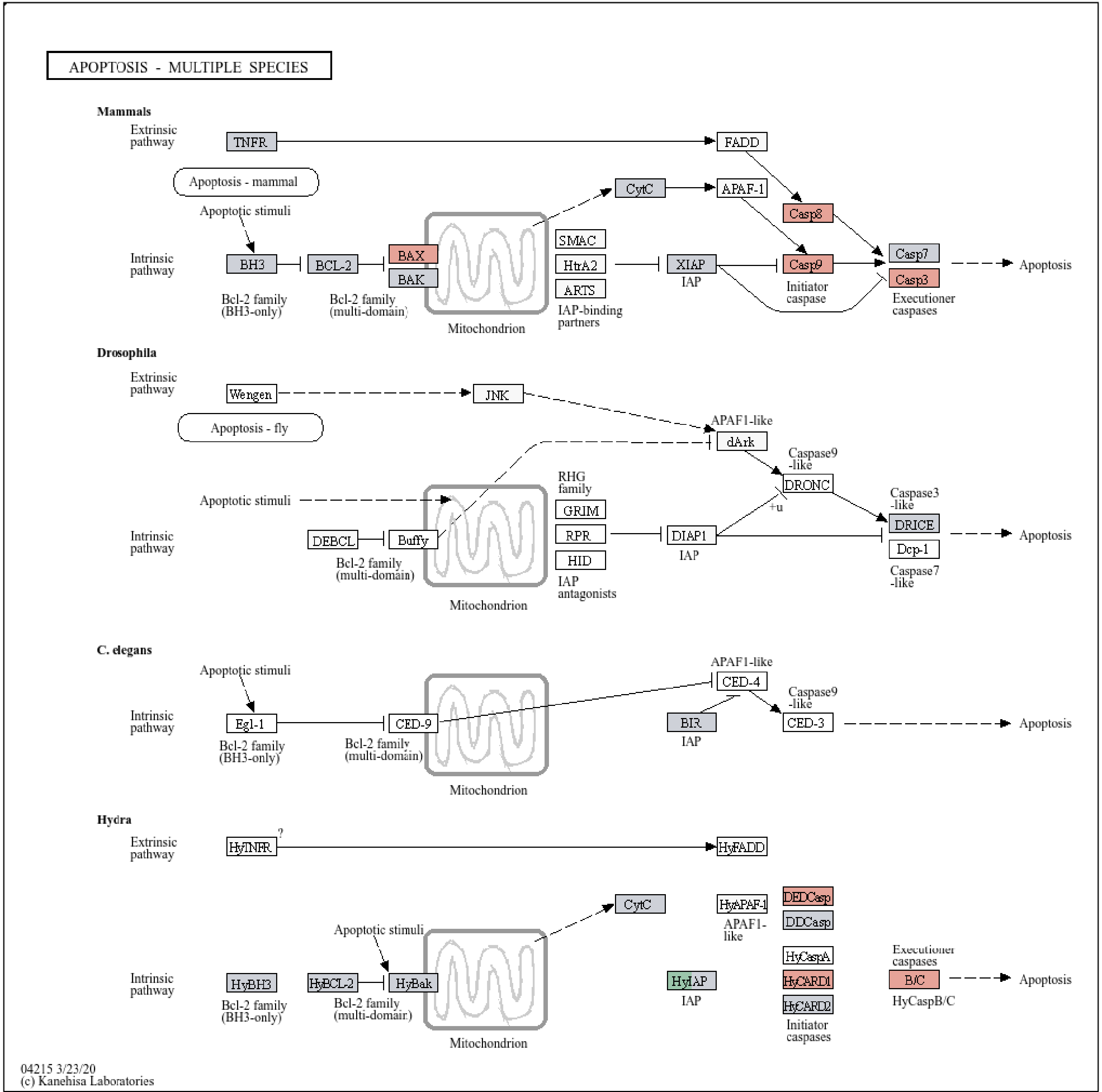

### miR-34a-5p | Chronic myeloid leukemia (hsa05220) p.adj = 8.3e-11

Oncogene (5)  Dual-role (1)  Tumor suppressor (5)  Unclassified target (9)

COSMIC CGC class of ovarian-context validated targets; white = not targeted

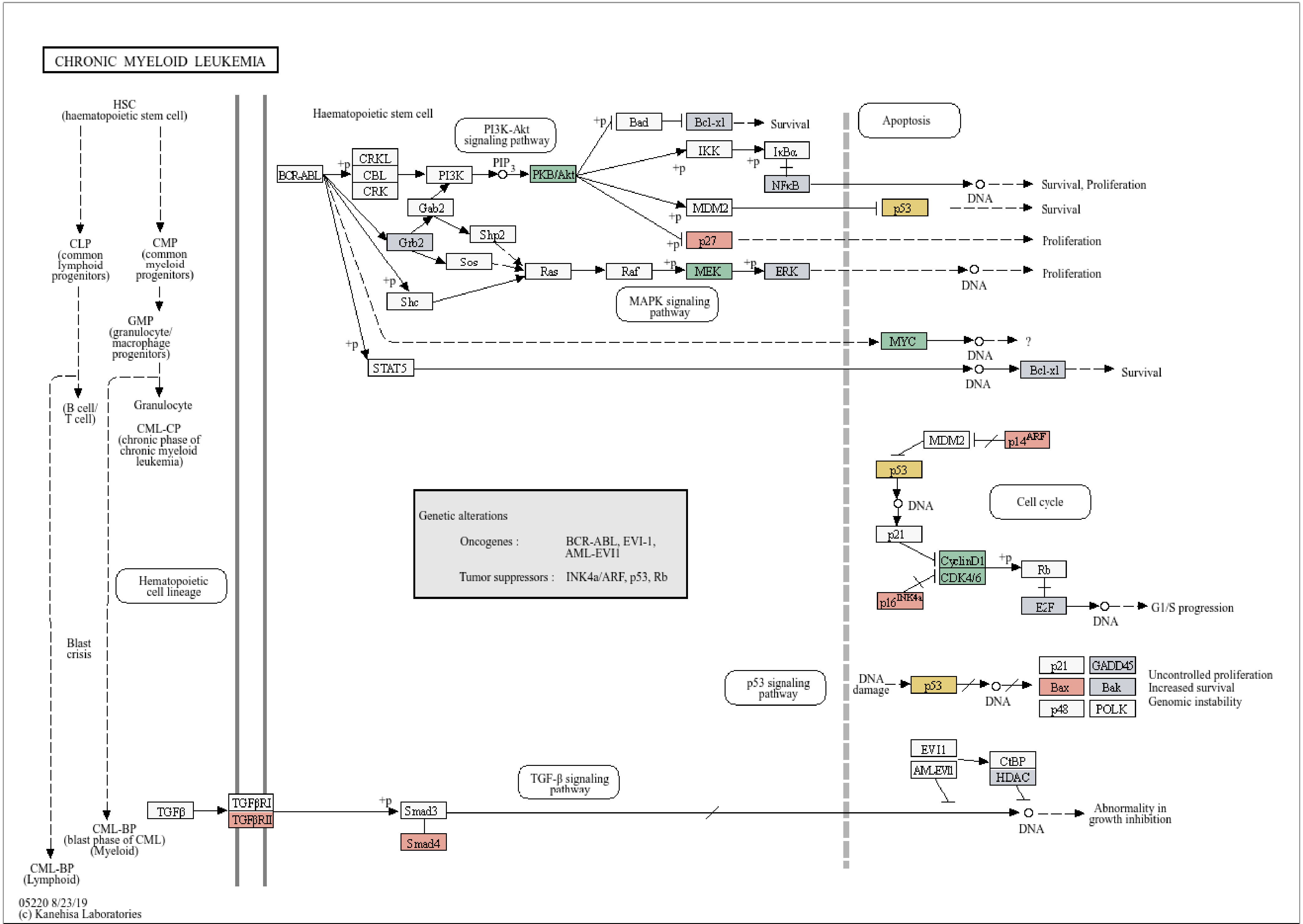

**miR-34a-5p | Endocrine resistance (hsa01522) p.adj = 1.6e-10**

Oncogene (6)   Dual-role (3)   Tumor suppressor (4)   Unclassified target (9)   COSMIC CGC class of ovarian-context validated targets; white = not targeted

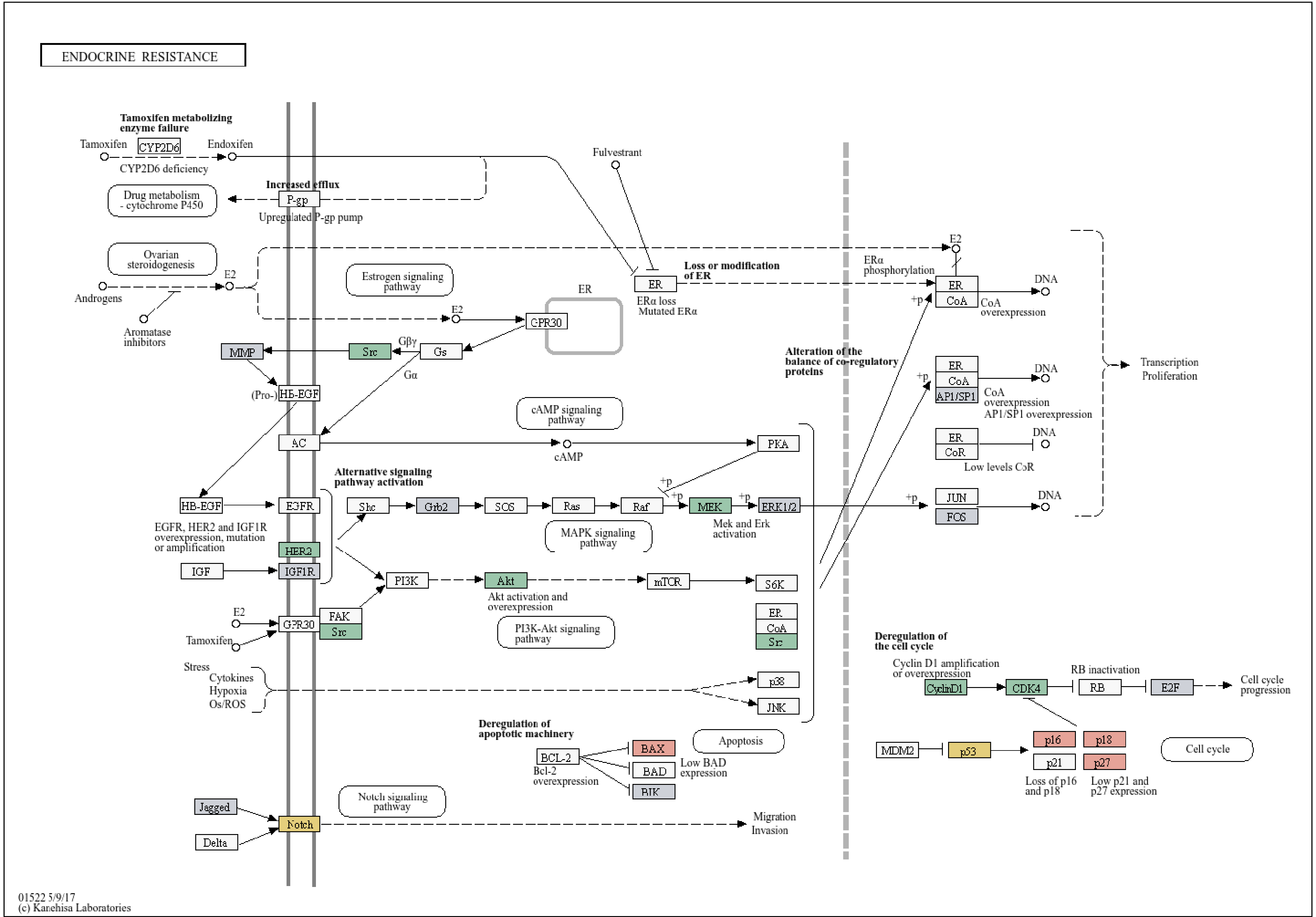

**miR-34a-5p | Small cell lung cancer (hsa05222) p.adj = 3e-10**

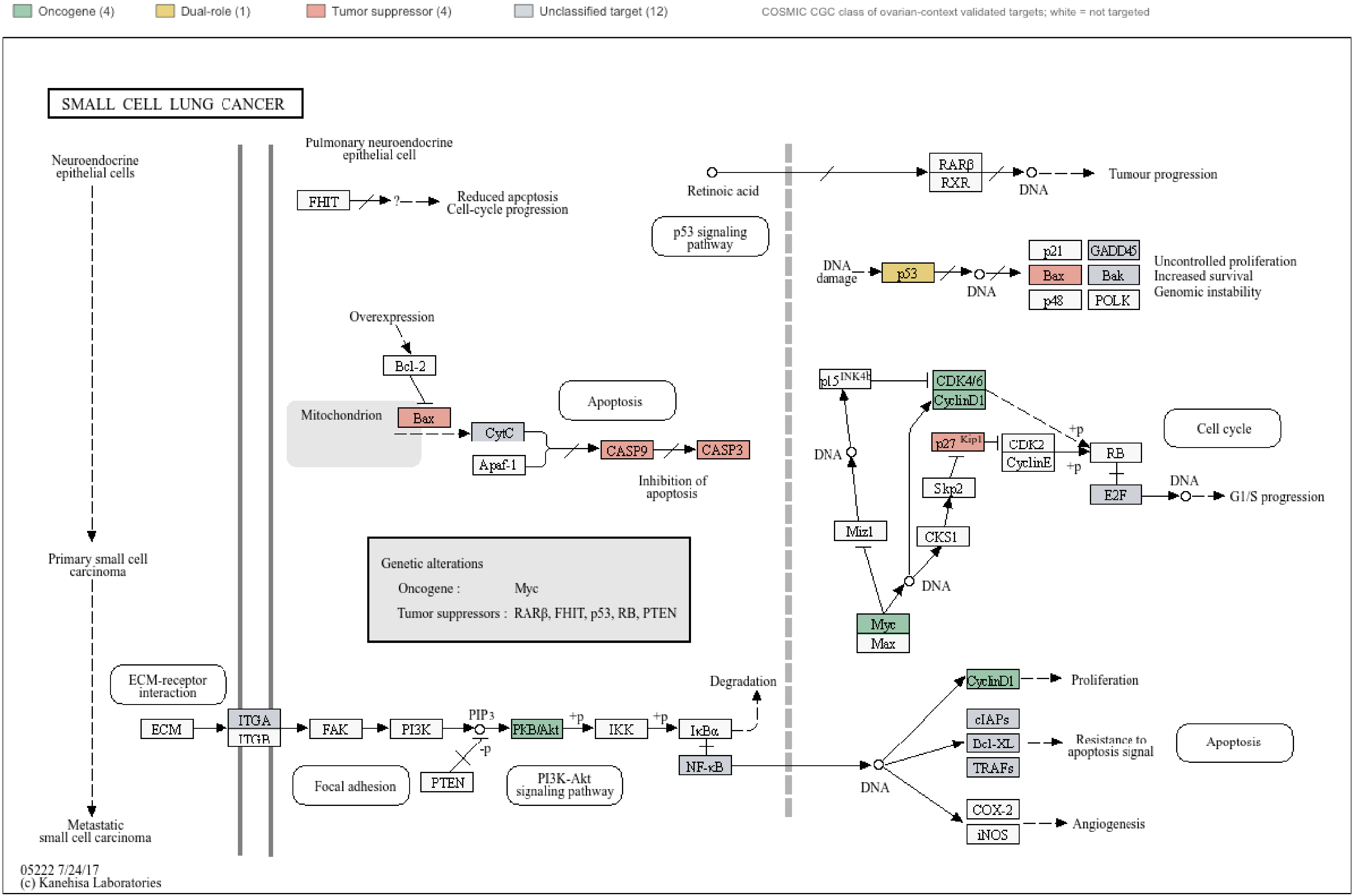

**miR-34a-5p | Hepatocellular carcinoma (hsa05225) p.adj = 3e-10**

Oncogene (7) | Dual-role (2) | Tumor suppressor (6) | Unclassified target (13)

COSMIC CGC class of ovarian-context validated targets; white = not targeted. Split boxes (mixed classes): LEF1

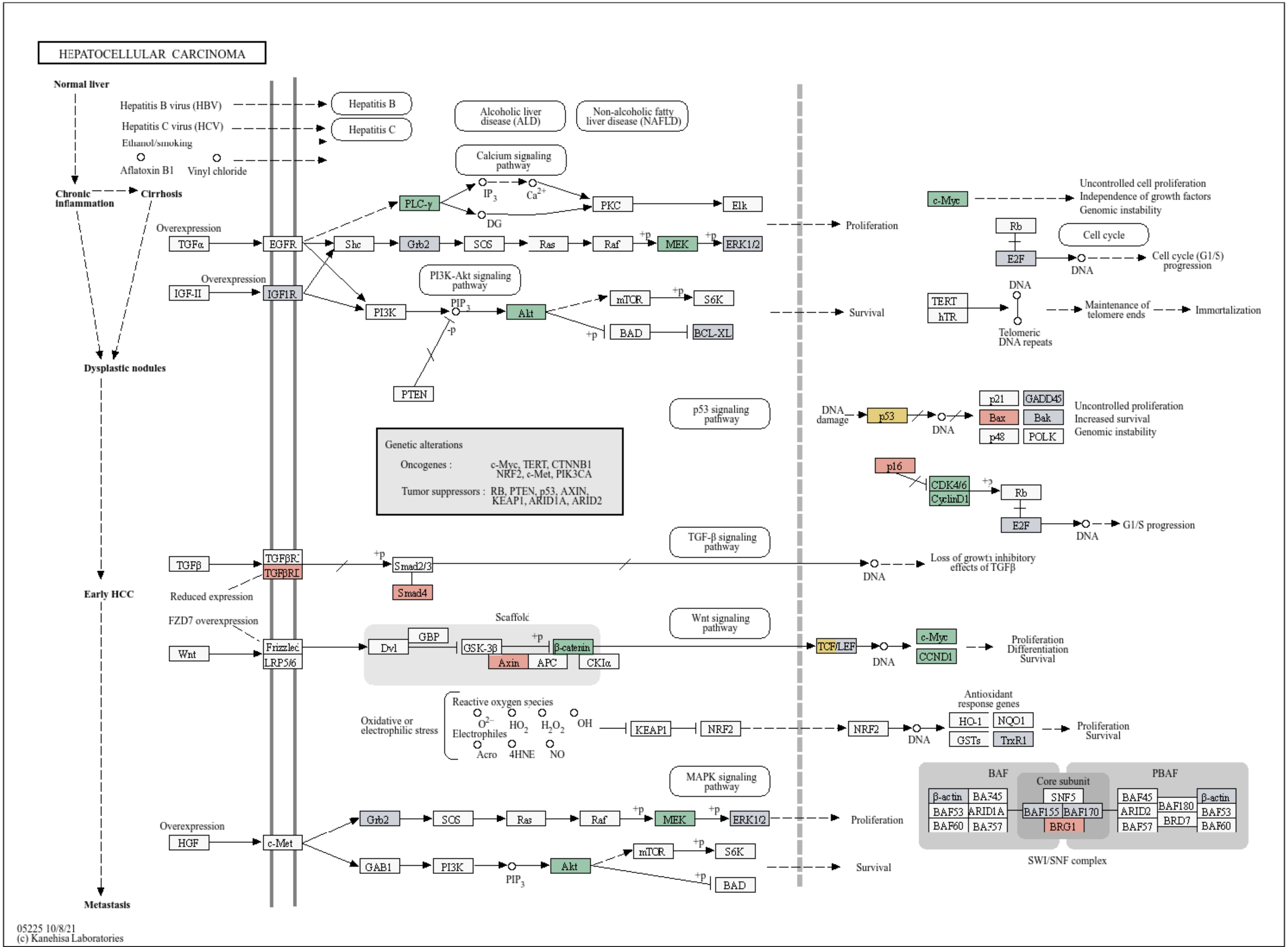

**miR-34a-5p | Kaposi sarcoma-associated herpesvirus infection (hsa05167) p.adj = 3e-10**

Oncogene (8)
Dual-role (2)
Tumor suppressor (4)
Unclassified target (16)

COSMIC CGC class of ovarian-context validated targets; white = not targeted. Split boxes (mixed classes): LEF1

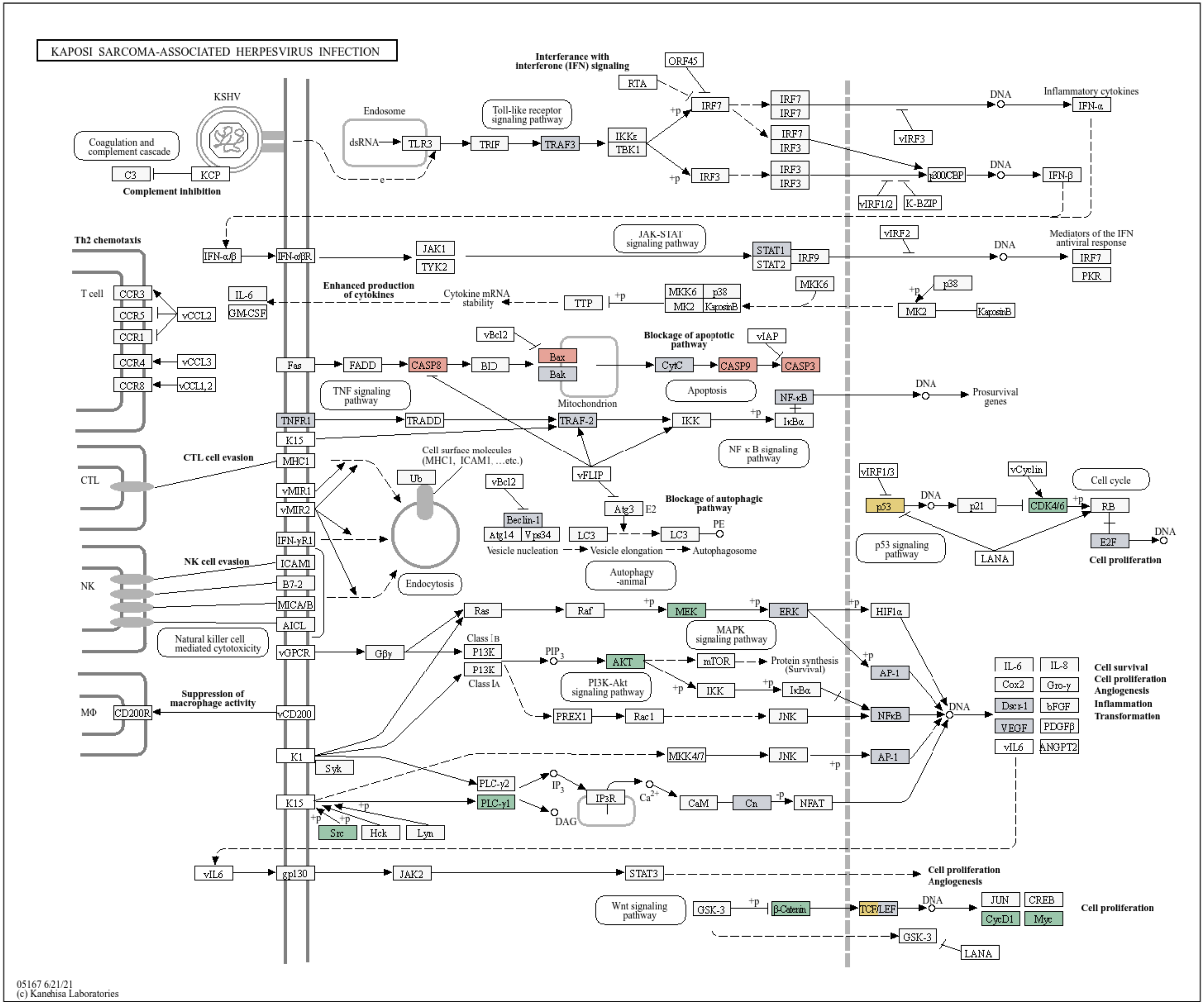

**miR-34a-5p | Salmonella infection (hsa05132) p.adj = 3e-10**

Oncogene (4) | Dual-role (1) | Tumor suppressor (3) | Unclassified target (26)

COSMIC CGC class of ovarian-context validated targets; white = not targeted. Split boxes (mixed classes): LEF1, BAK1

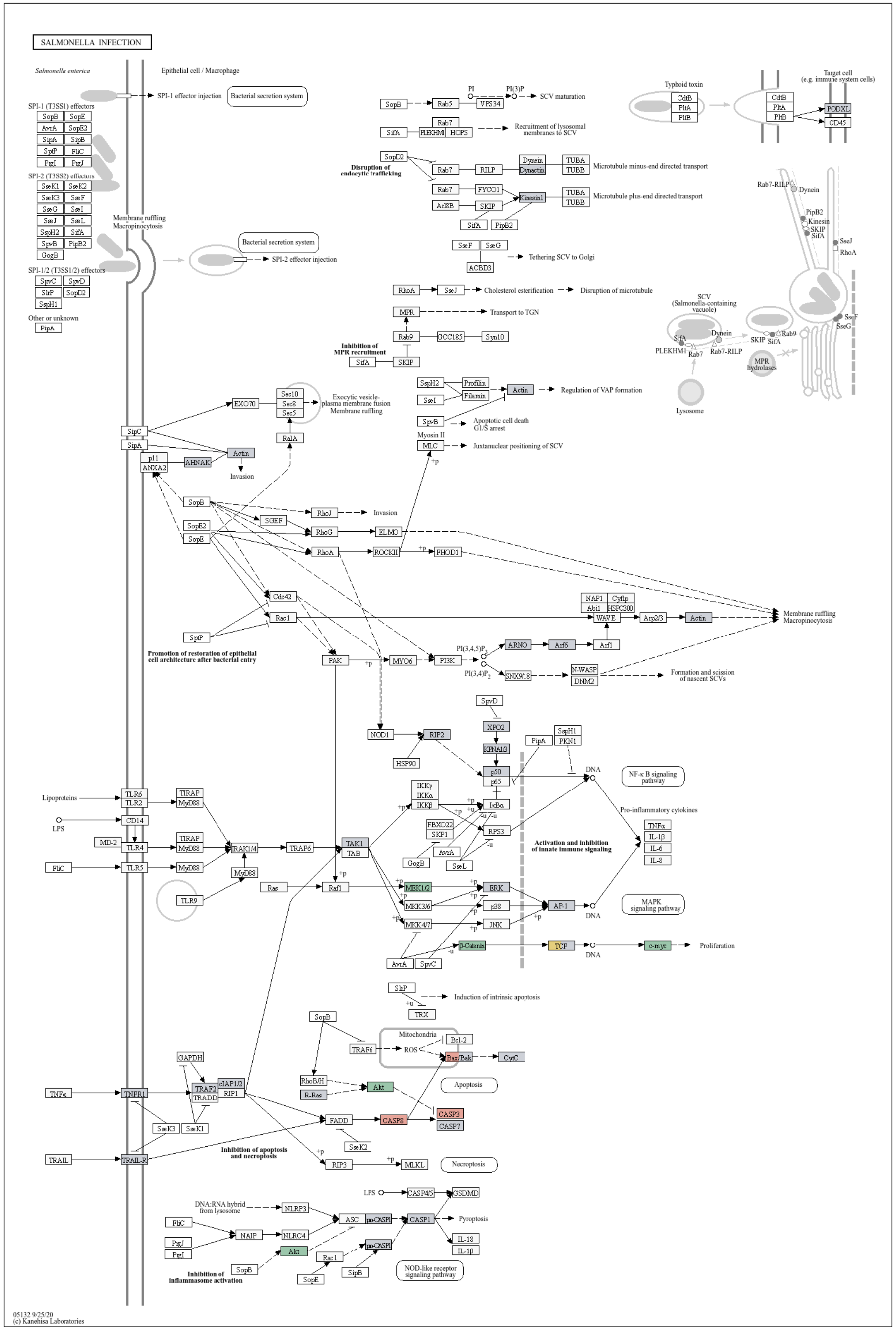

### hsa-miR-146a-5p

Ovarian cancer | Cancer Gene Census class

**miR-146a-5p | Human papillomavirus infection (hsa05165) p.adj = 1.1e-08**

Oncogene (2) | Dual-role (3) | Tumor suppressor (1) | Unclassified target (13)

COSMIC CGC class of ovarian-context validated targets; white = not targeted

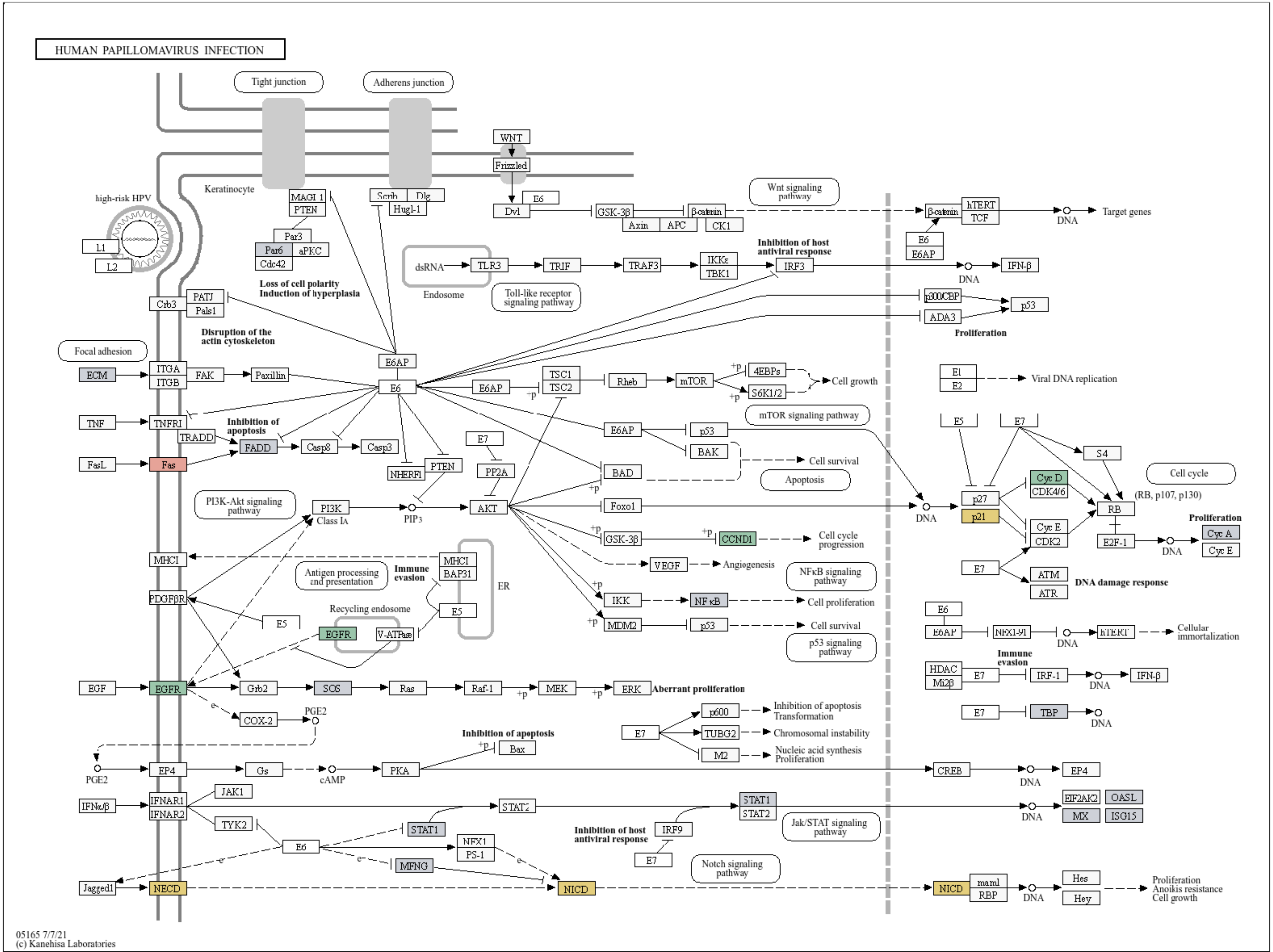

**miR-146a-5p | Hepatitis B (hsa05161) p.adj = 1.1e-08**

Oncogene (1) Dual-role (1) Tumor suppressor (2) Unclassified target (10)

COSMIC CGC class of ovarian-context validated targets; white = not targeted

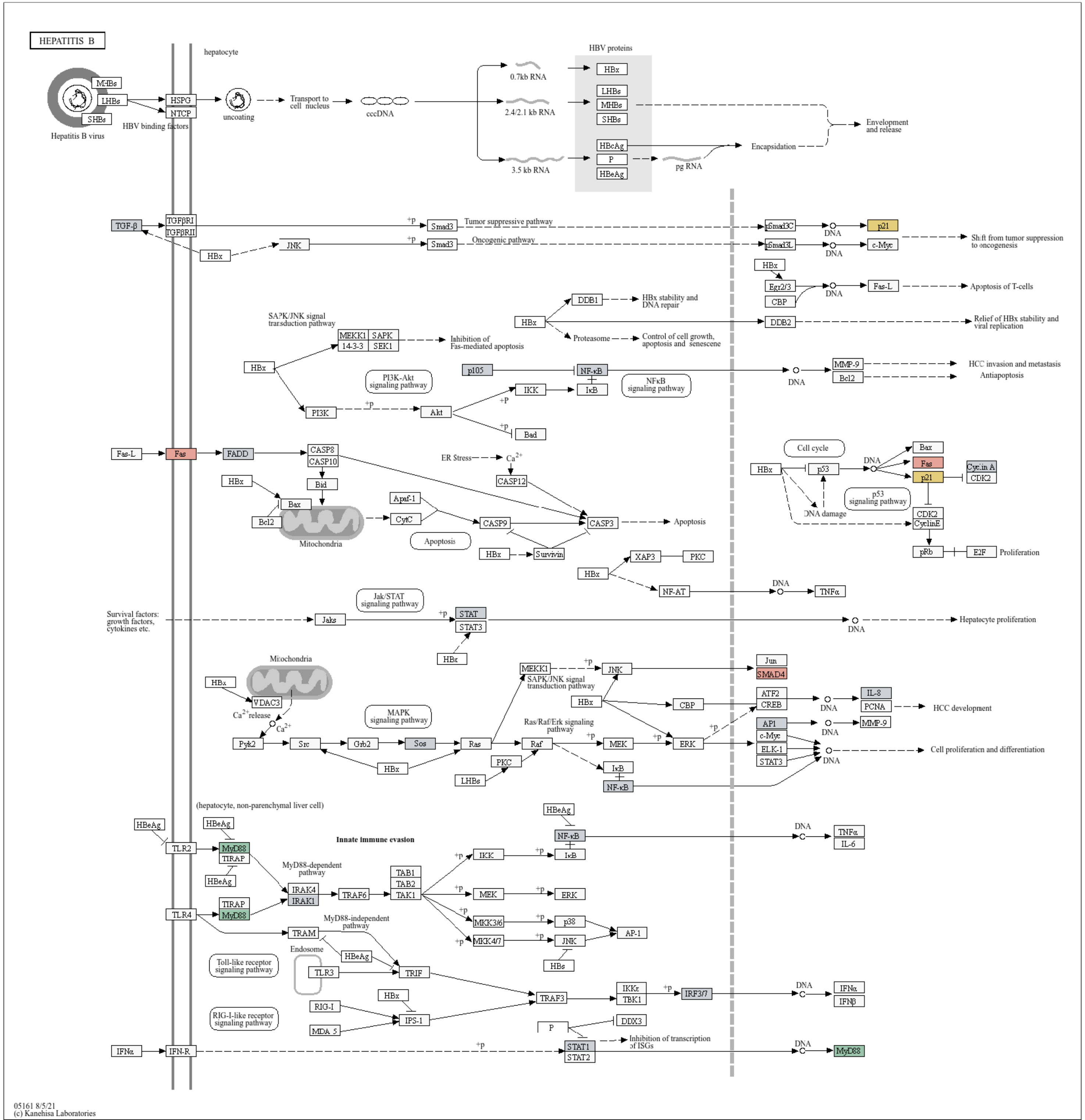

**miR-146a-5p | Toll-like receptor signaling pathway (hsa04620) p.adj = 1.1e-08**

Oncogene (2) | Dual-role (0) | Tumor suppressor (0) | Unclassified target (10)

COSMIC CGC class of ovarian-context validated targets; white = not targeted

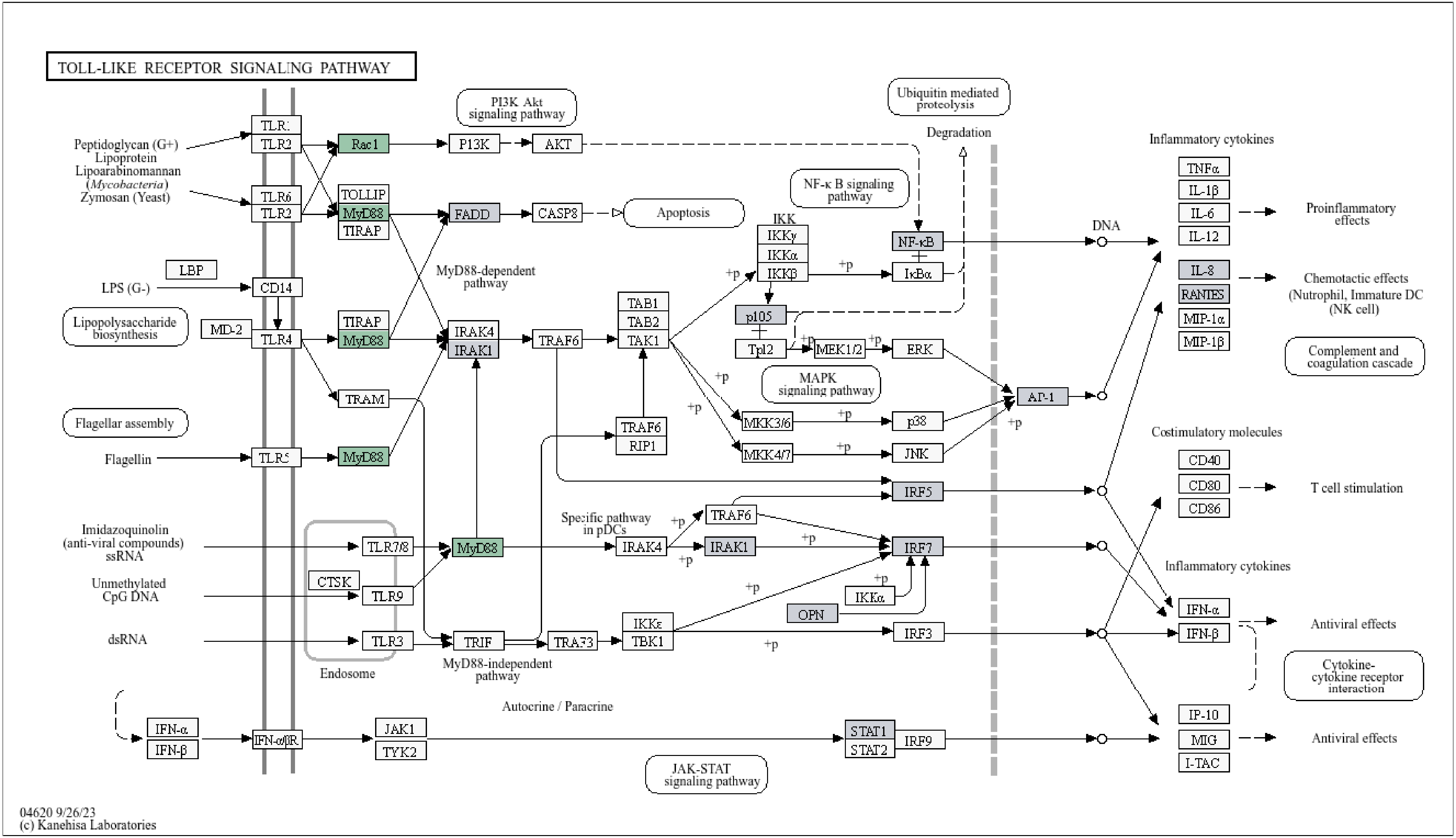

**miR-146a-5p | Human cytomegalovirus infection (hsa05163) p.adj = 4.1e-07**

Oncogene (4) | Dual-role (2) | Tumor suppressor (1) | Unclassified target (7)

COSMIC CGC class of ovarian-context validated targets; white = not targeted

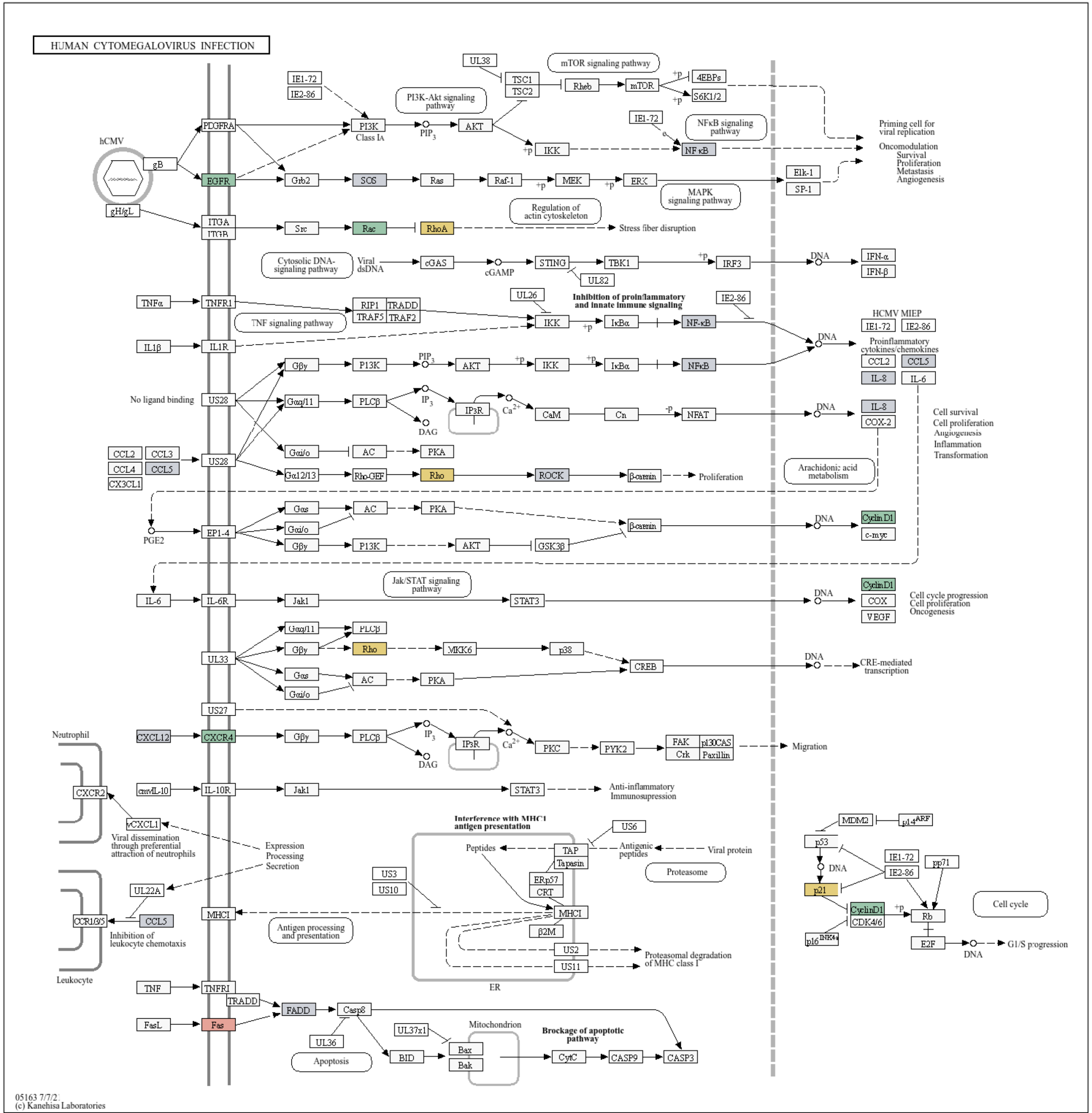

**miR-146a-5p | Hepatitis C (hsa05160) p.adj = 4.1e-07**

Oncogene (2) | Dual-role (1) | Tumor suppressor (1) | Unclassified target (8)

COSMIC CGC class of ovarian-context validated targets; white = not targeted

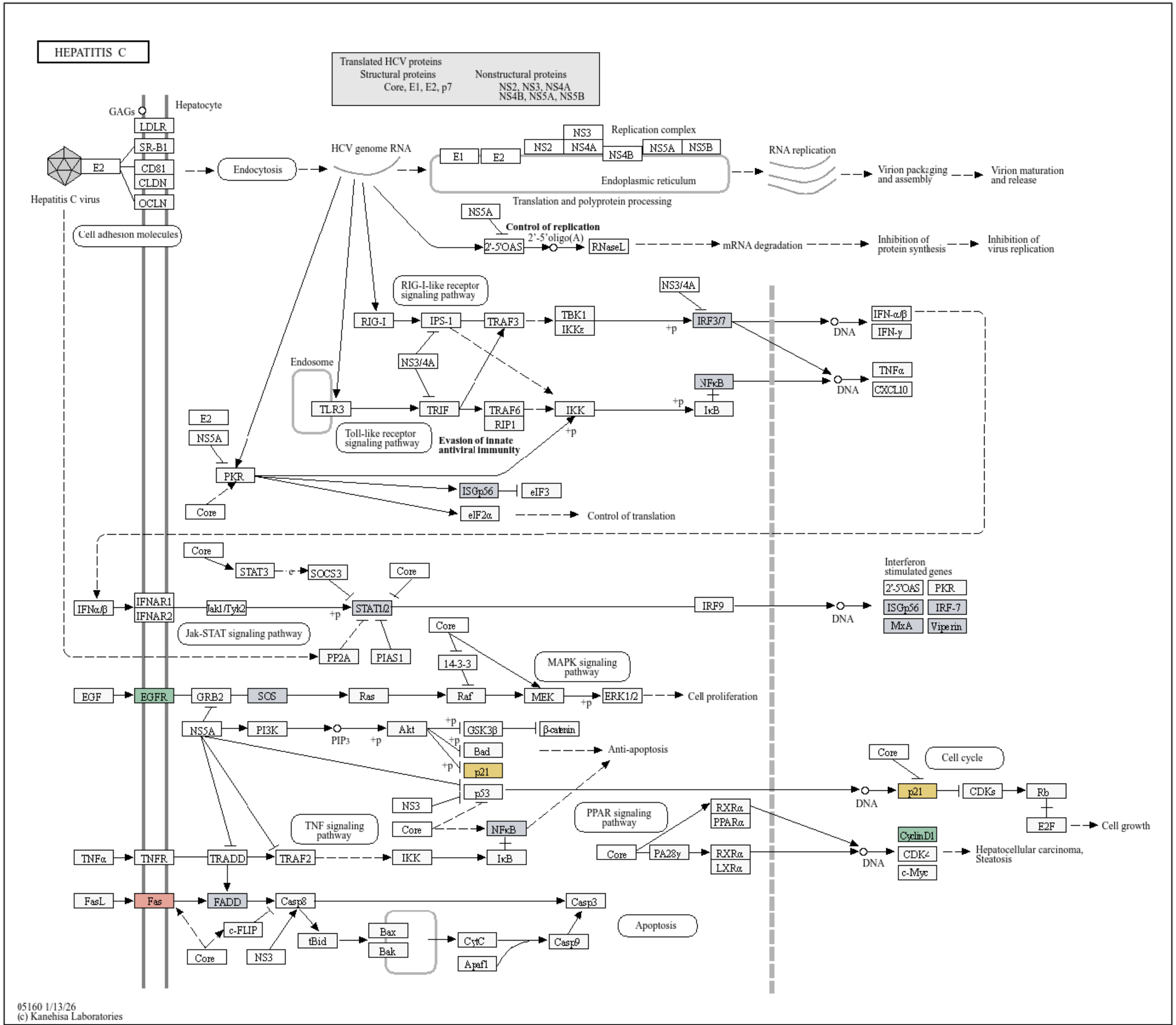

**miR-146a-5p | Pathogenic Escherichia coli infection (hsa05130) p.adj = 6.5e-07**

Oncogene (2)   Dual-role (1)   Tumor suppressor (1)   Unclassified target (9)

COSMIC CGC class of ovarian-context validated targets; white = not targeted

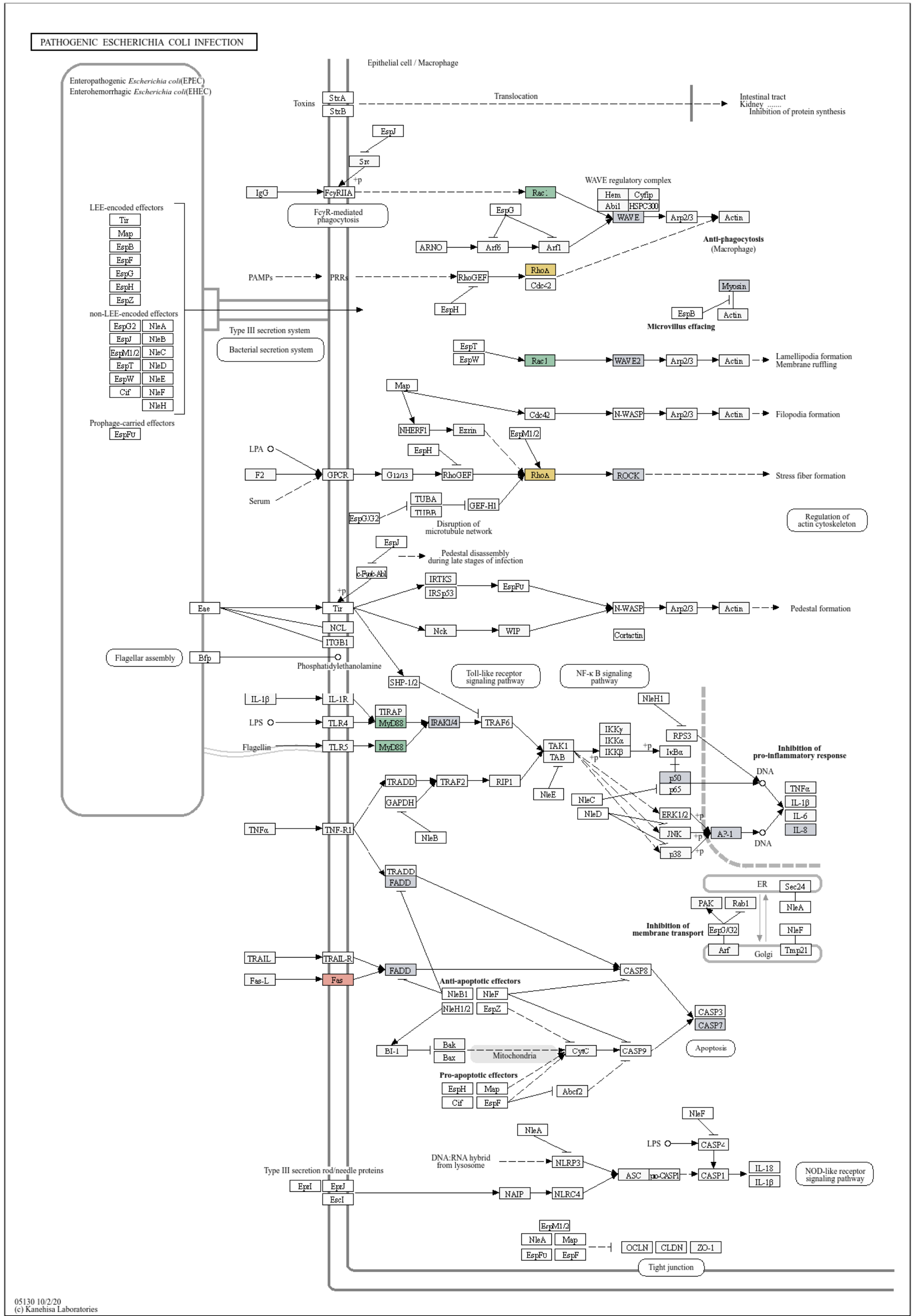

**miR-146a-5p | Epstein-Barr virus infection (hsa05169) p.adj = 6.7e-07**

Oncogene (3)   Dual-role (1)   Tumor suppressor (1)   Unclassified target (8)   COSMIC CGC class of ovarian-context validated targets; white = not targeted

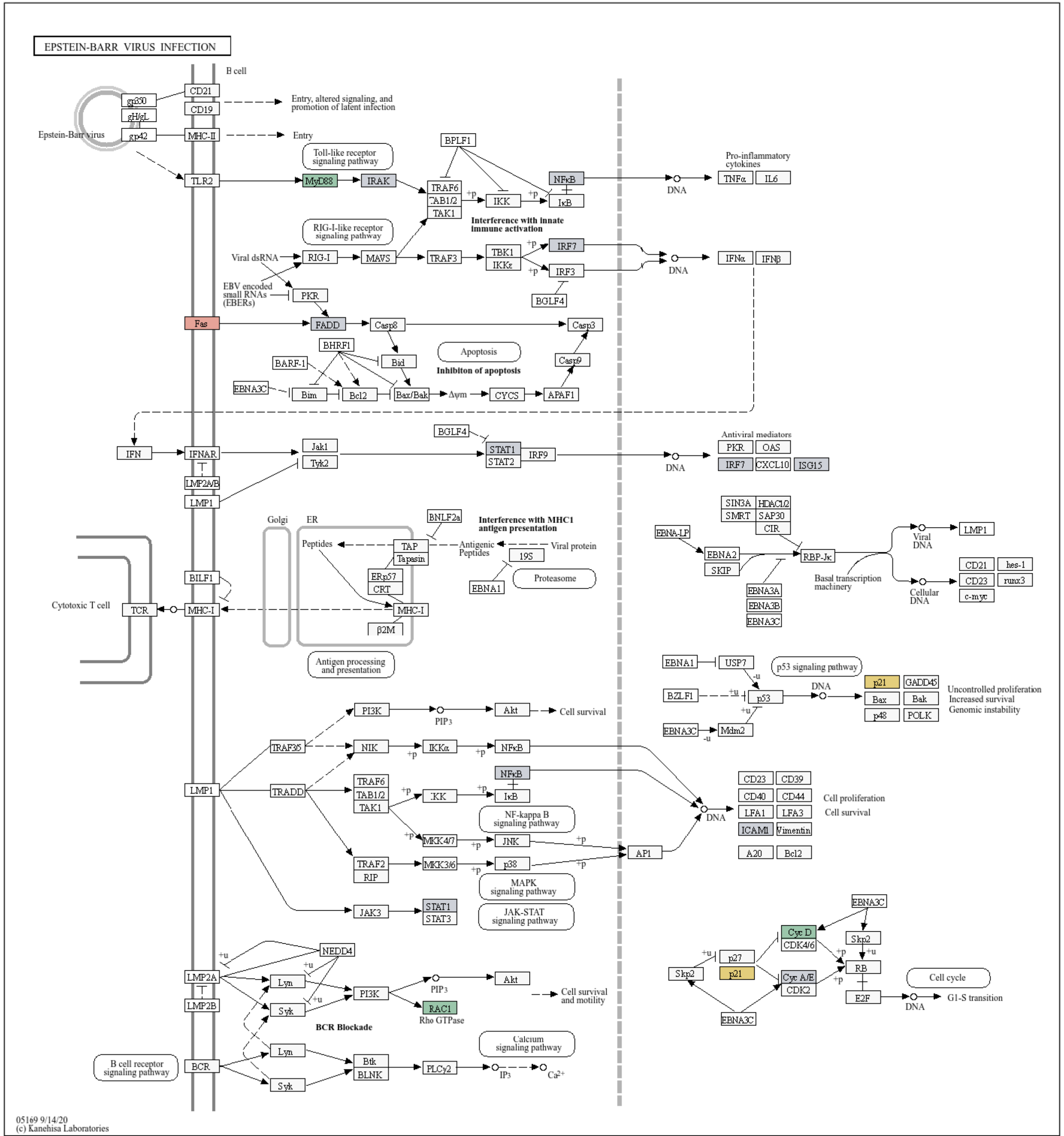

**miR-146a-5p | Measles (hsa05162) p.adj = 6.7e-07**

Oncogene (2) | Dual-role (0) | Tumor suppressor (1) | Unclassified target (8)

COSMIC CGC class of ovarian-context validated targets; white = not targeted

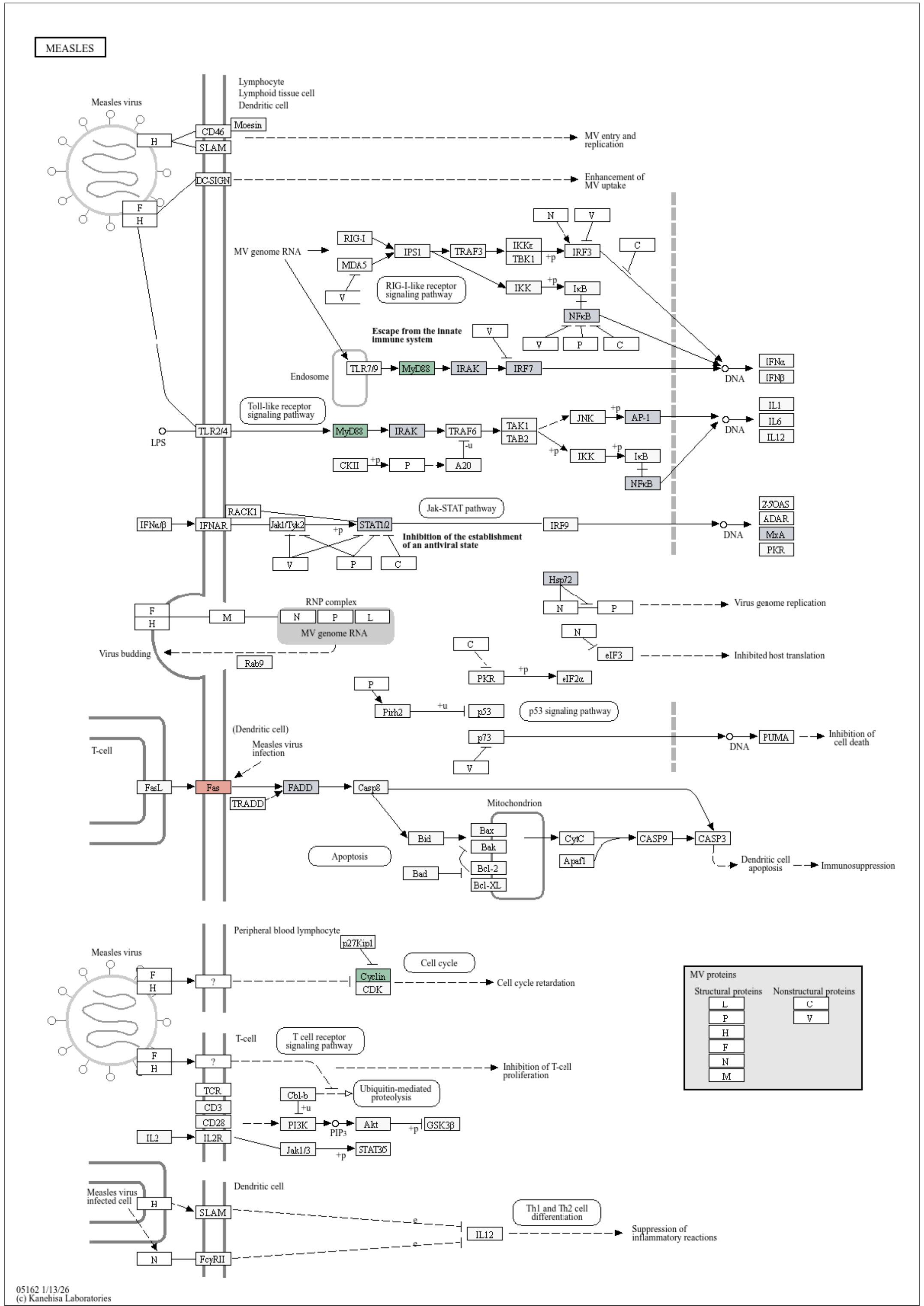

**miR-146a-5p | Lipid and atherosclerosis (hsa05417) p.adj = 1e-06**

Oncogene (2) | Dual-role (1) | Tumor suppressor (1) | Unclassified target (9)

COSMIC CGC class of ovarian-context validated targets; white = not targeted

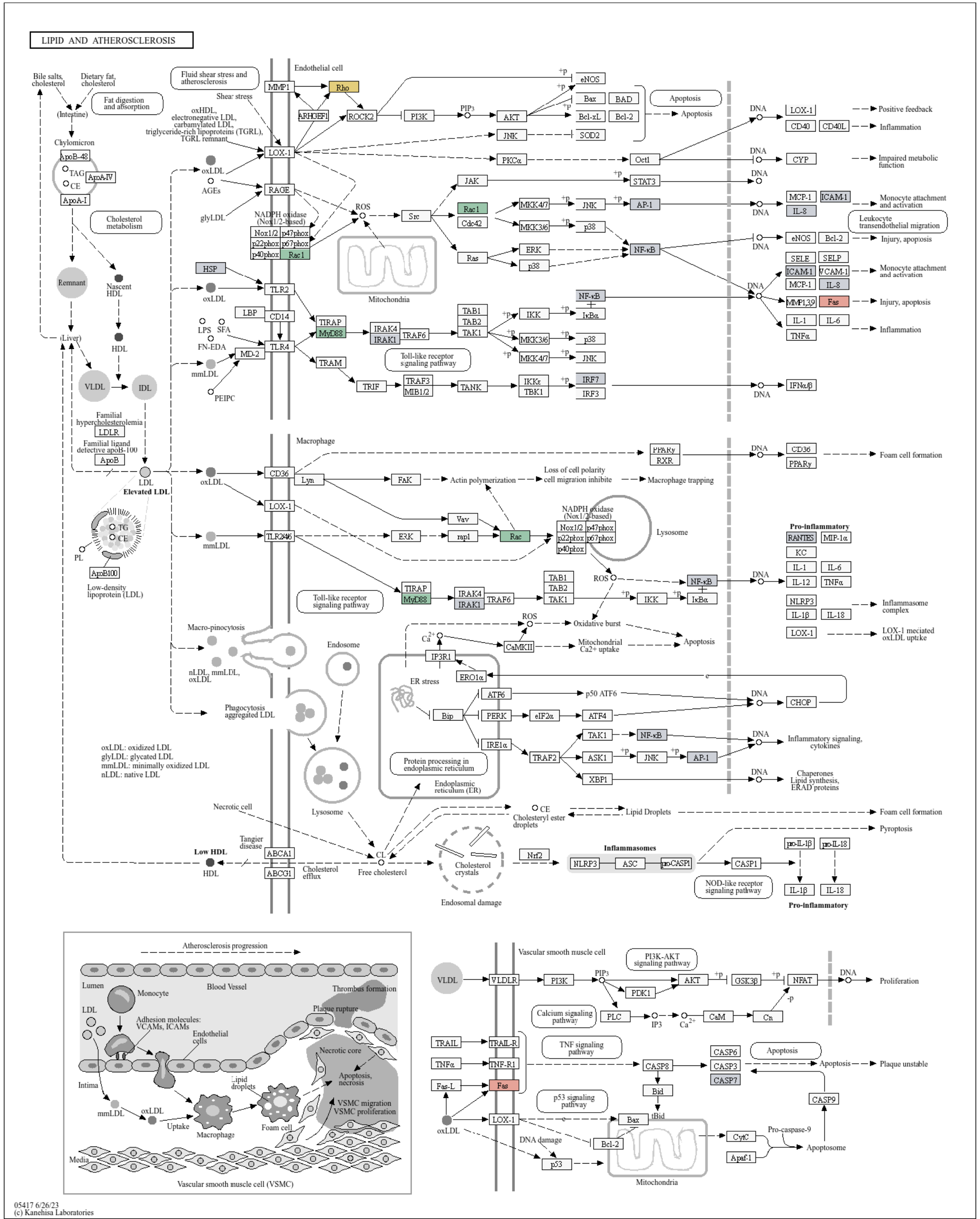

**miR-146a-5p | Colorectal cancer (hsa05210) p.adj = 1.3e-06**

Oncogene (3)  Dual-role (2)  Tumor suppressor (1)  Unclassified target (3)

COSMIC CGC class of ovarian-context validated targets; white = not targeted. Split boxes (mixed classes): RHOA

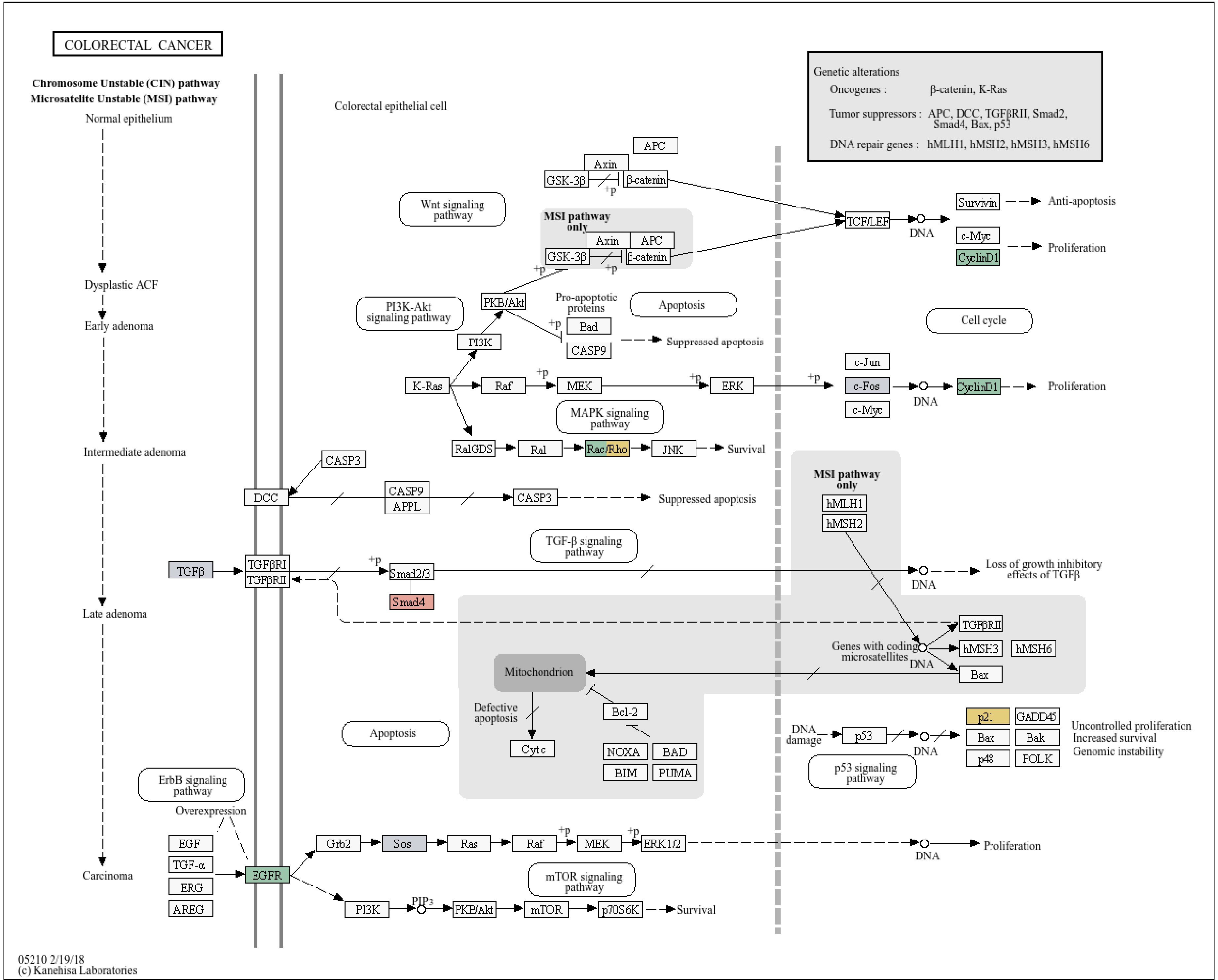

### hsa-miR-29b-3p

Ovarian cancer | Cancer Gene Census class

**miR-29b-3p | Integrin signaling (hsa04518) p.adj = 2.7e-12**

Oncogene (3) | Dual-role (0) | Tumor suppressor (1) | Unclassified target (15)

COSMIC CGC class of ovarian-context validated targets; [illegible]

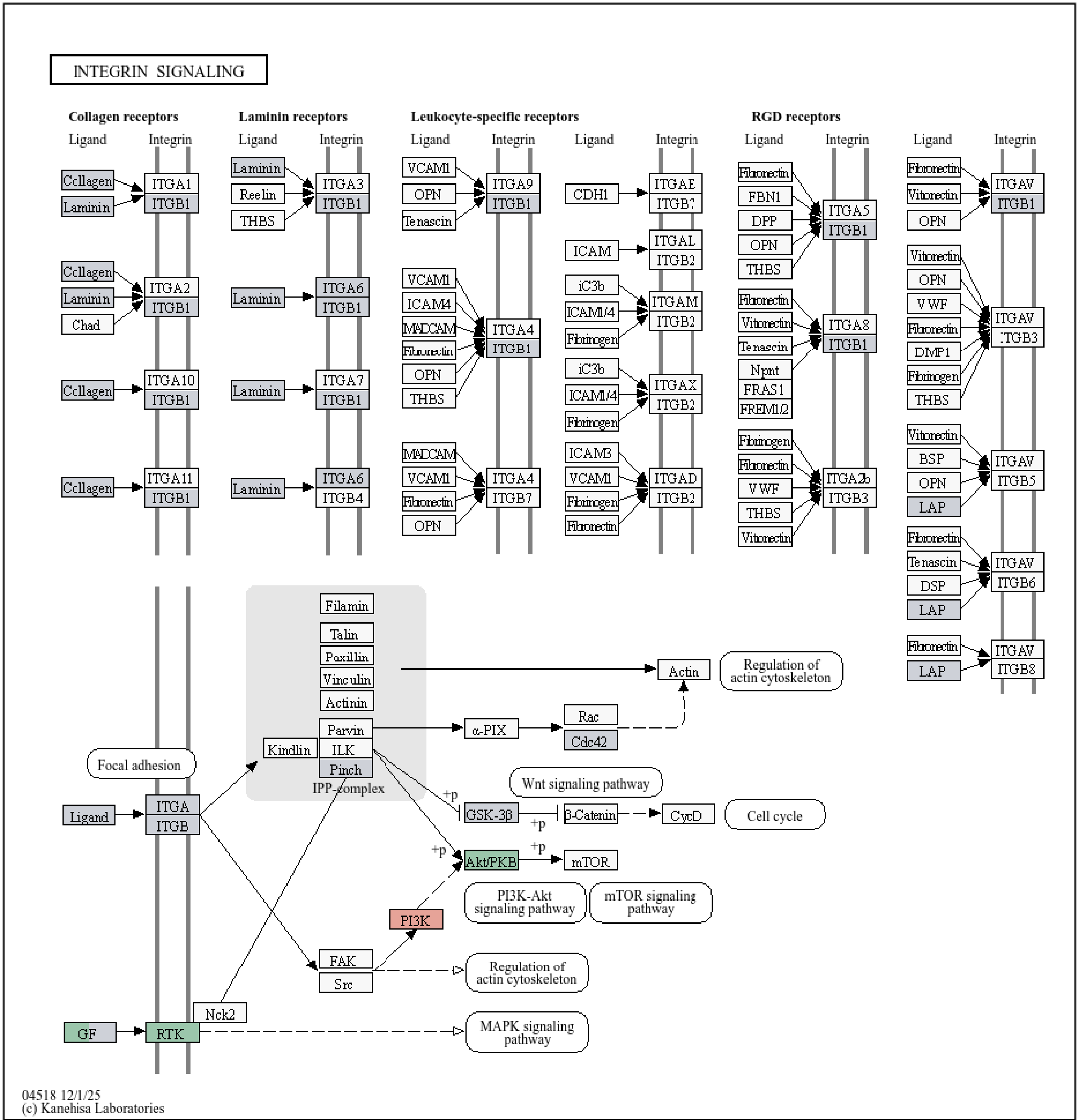

**miR-29b-3p | Focal adhesion (hsa04510) p.adj = 2.1e-10**

Oncogene (3) | Dual-role (0) | Tumor suppressor (2) | Unclassified target (14)

COSMIC CGC class of ovarian-context validated targets; white = not targeted. Split boxes (mixed classes): EGF

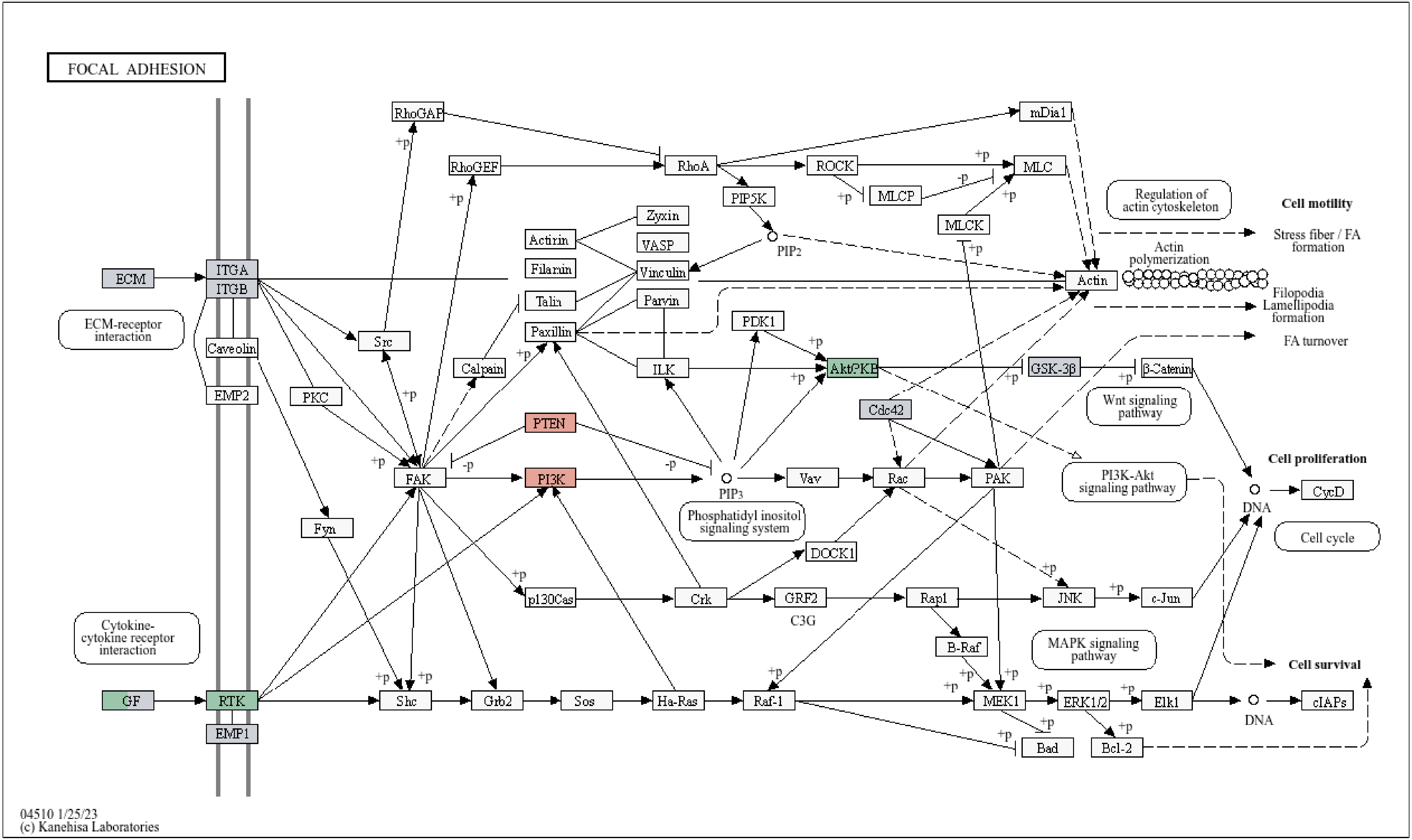

**miR-29b-3p | PI3K-Akt signaling pathway (hsa04151) p.adj = 2.4e-10**

Oncogene (6)
Dual-role (1)
Tumor suppressor (2)
Unclassified target (15)

COSMIC CGC class of ovarian-context validated targets; white = not targeted. Split boxes (mixed classes): EFNA4-EFNA3

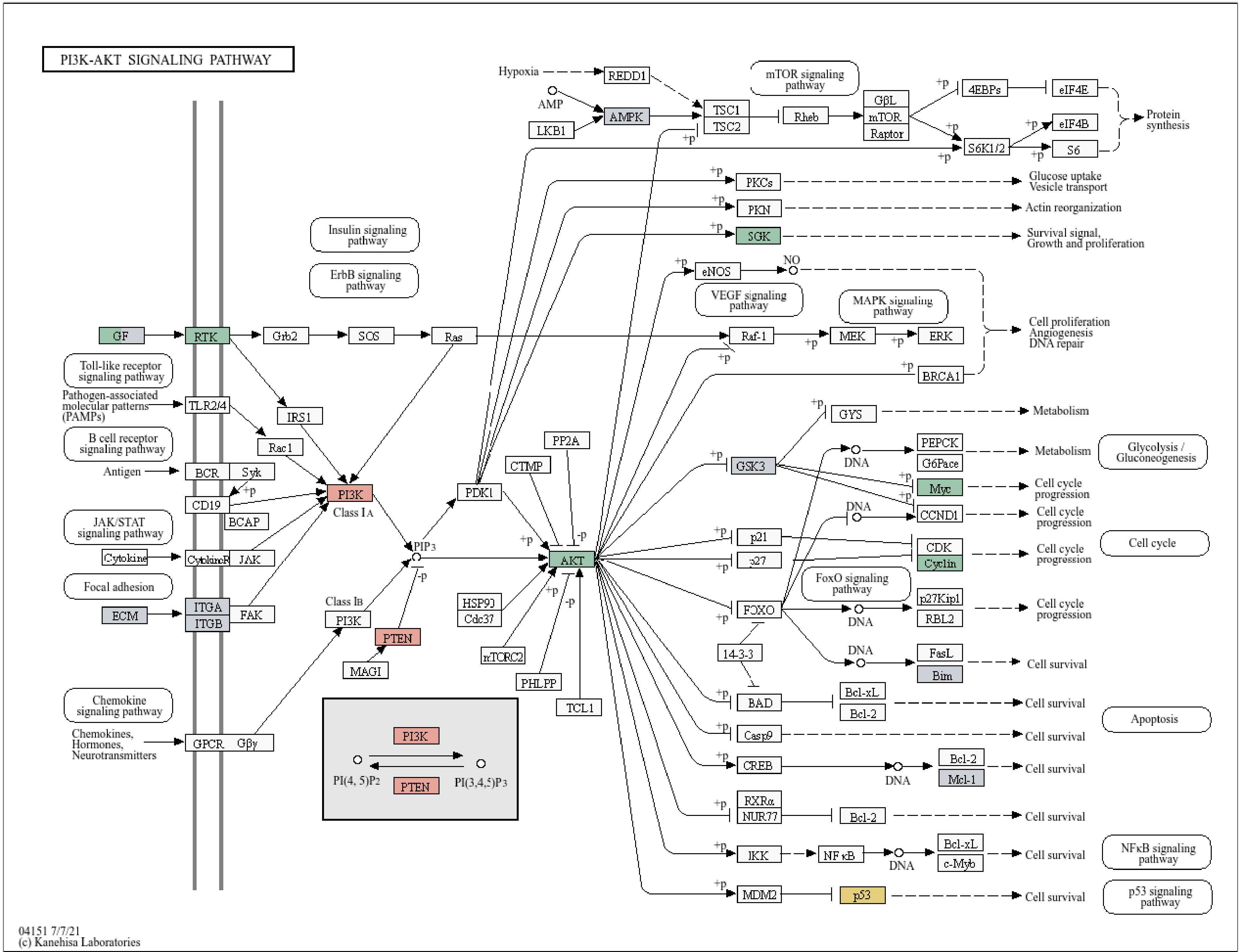

**miR-29b-3p | Small cell lung cancer (hsa05222)   p.adj = 4.1e-08**

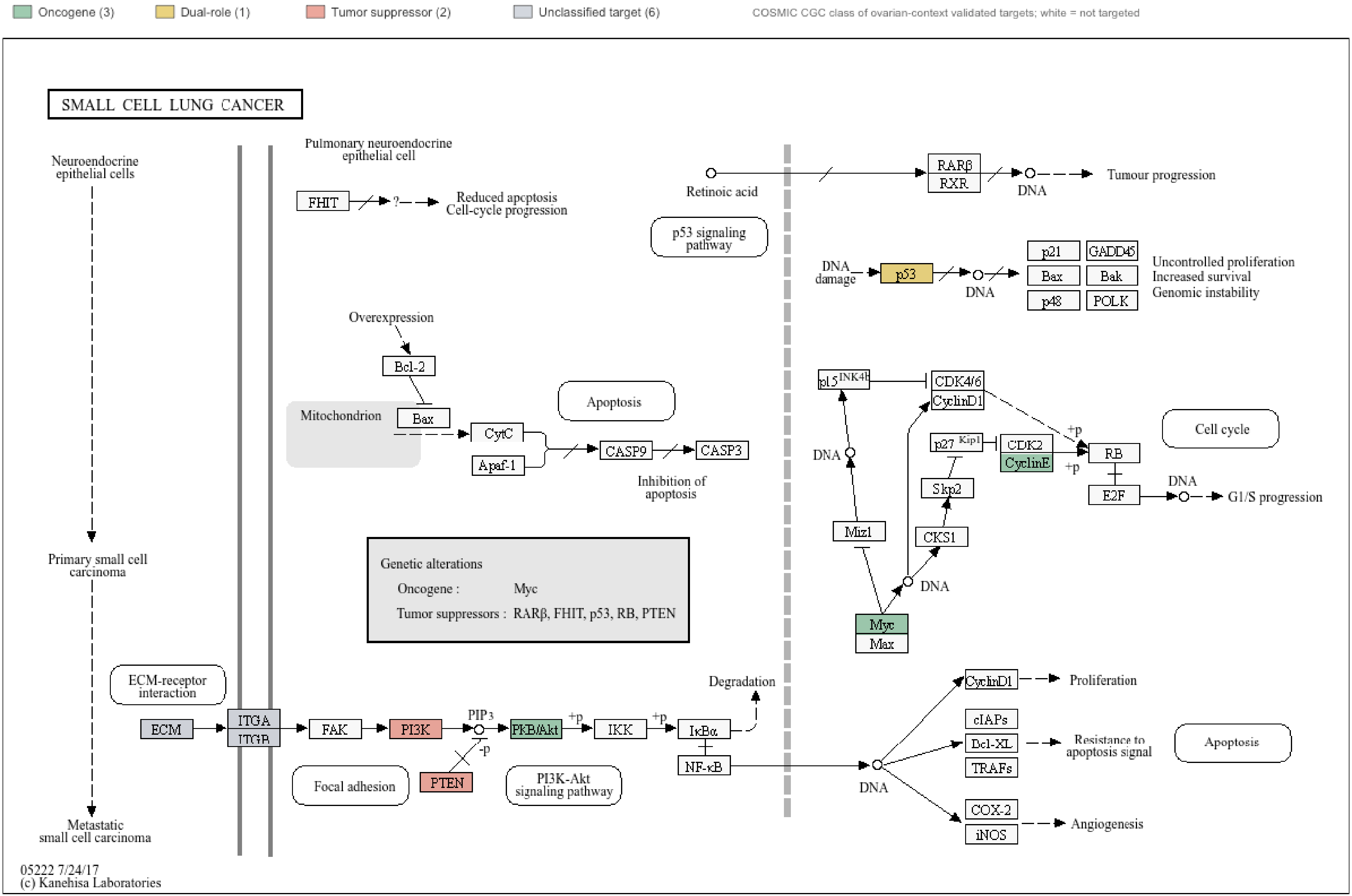

**miR-29b-3p | Human papillomavirus infection (hsa05165) p.adj = 6.2e-08**

Oncogene (3) | Dual-role (2) | Tumor suppressor (3) | Unclassified target (12)

COSMIC CGC class of ovarian-context validated targets; white = not targeted

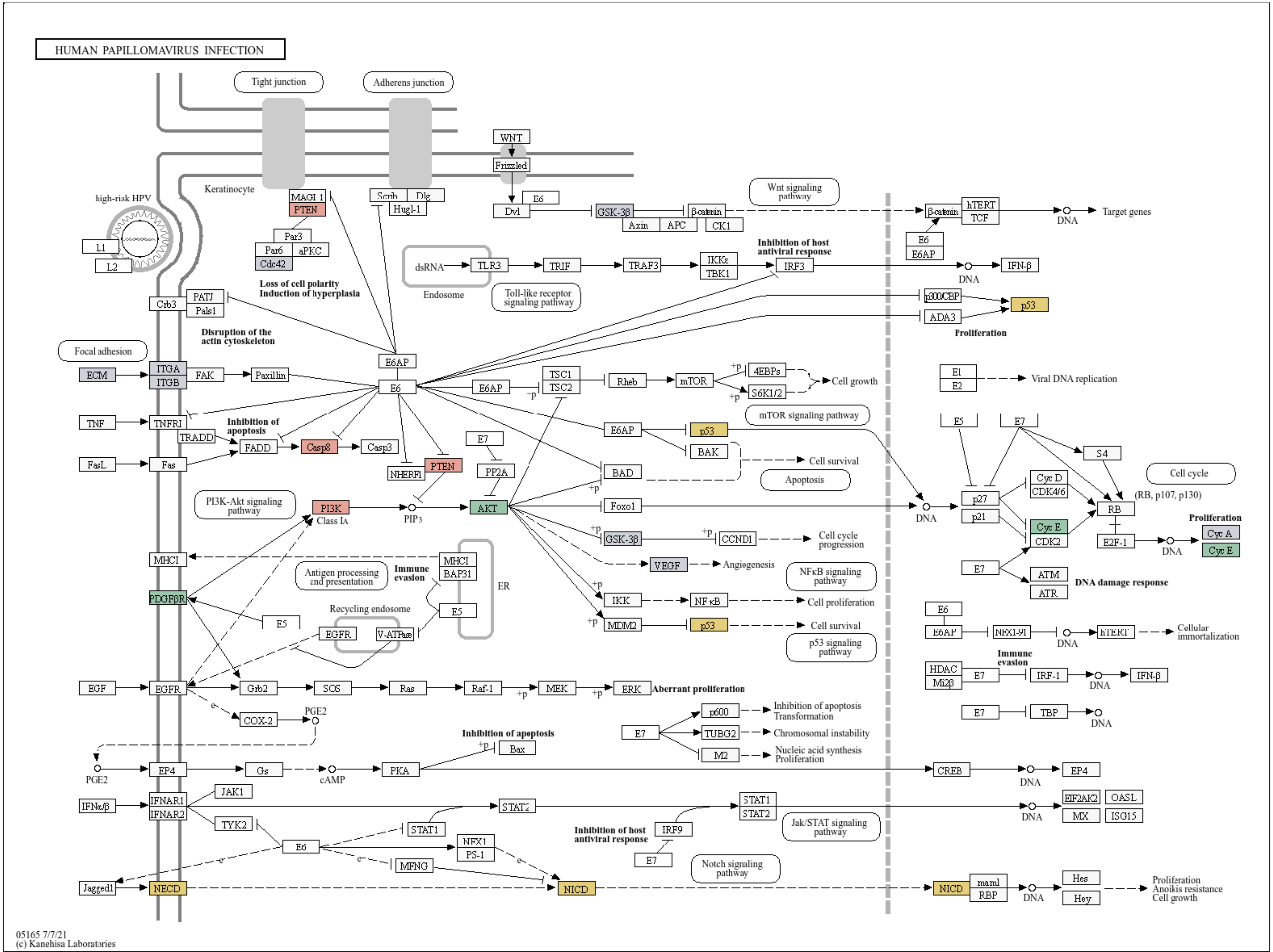

**miR-29b-3p | AGE-RAGE signaling pathway in diabetic complications (hsa04933) p.adj = 6.2e-08**

Oncogene (2)
Dual-role (0)
Tumor suppressor (2)
Unclassified target (8)

COSMIC CGC class of ovarian-context validated targets; white = not targeted

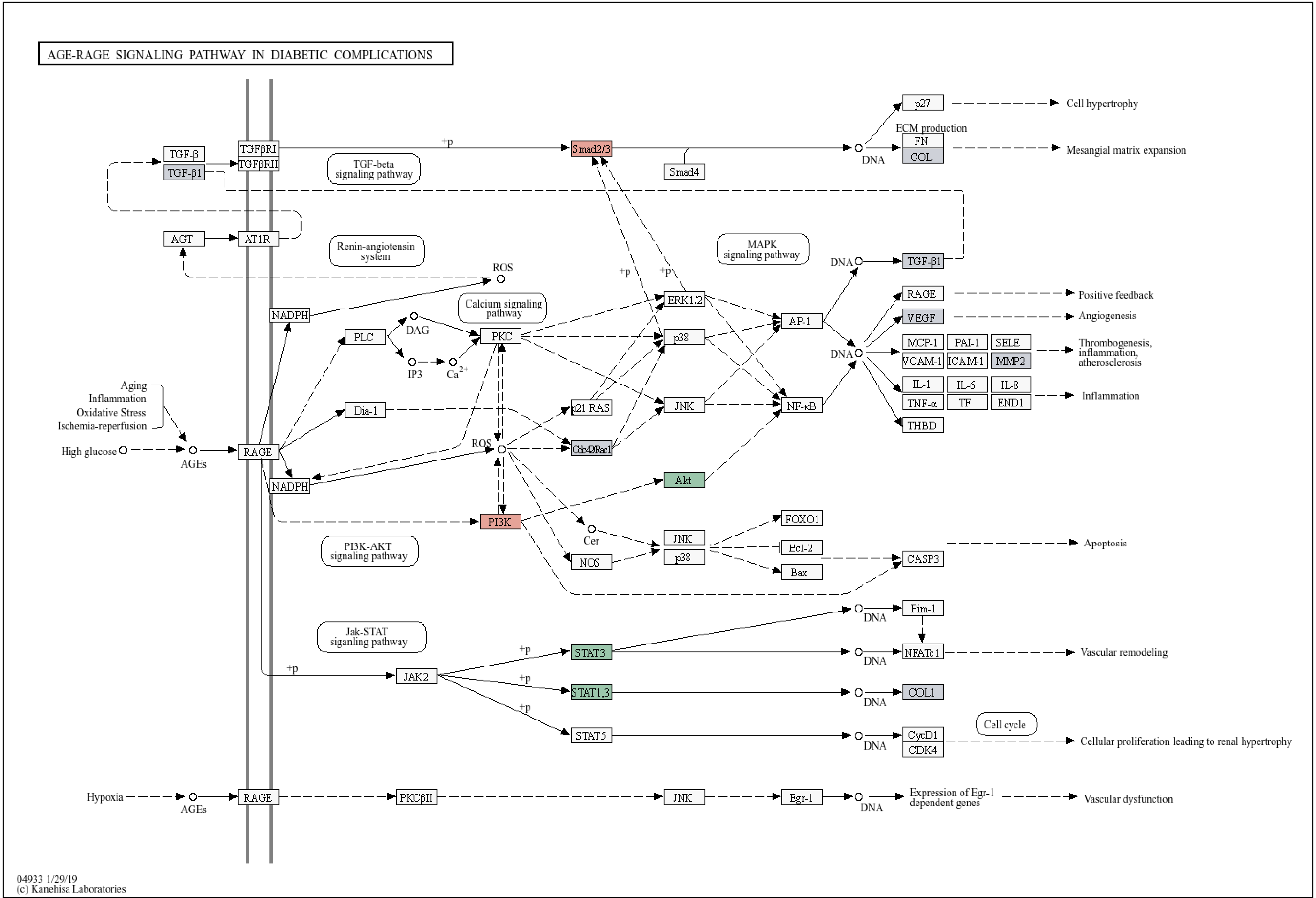

**miR-29b-3p | EGFR tyrosine kinase inhibitor resistance (hsa01521) p.adj = 6.2e-08**

Oncogene (4)  Dual-role (0)  Tumor suppressor (2)  Unclassified target (5)

COSMIC CGC class of ovarian-context validated targets; white = not targeted. Split boxes (mixed classes): PDGFA

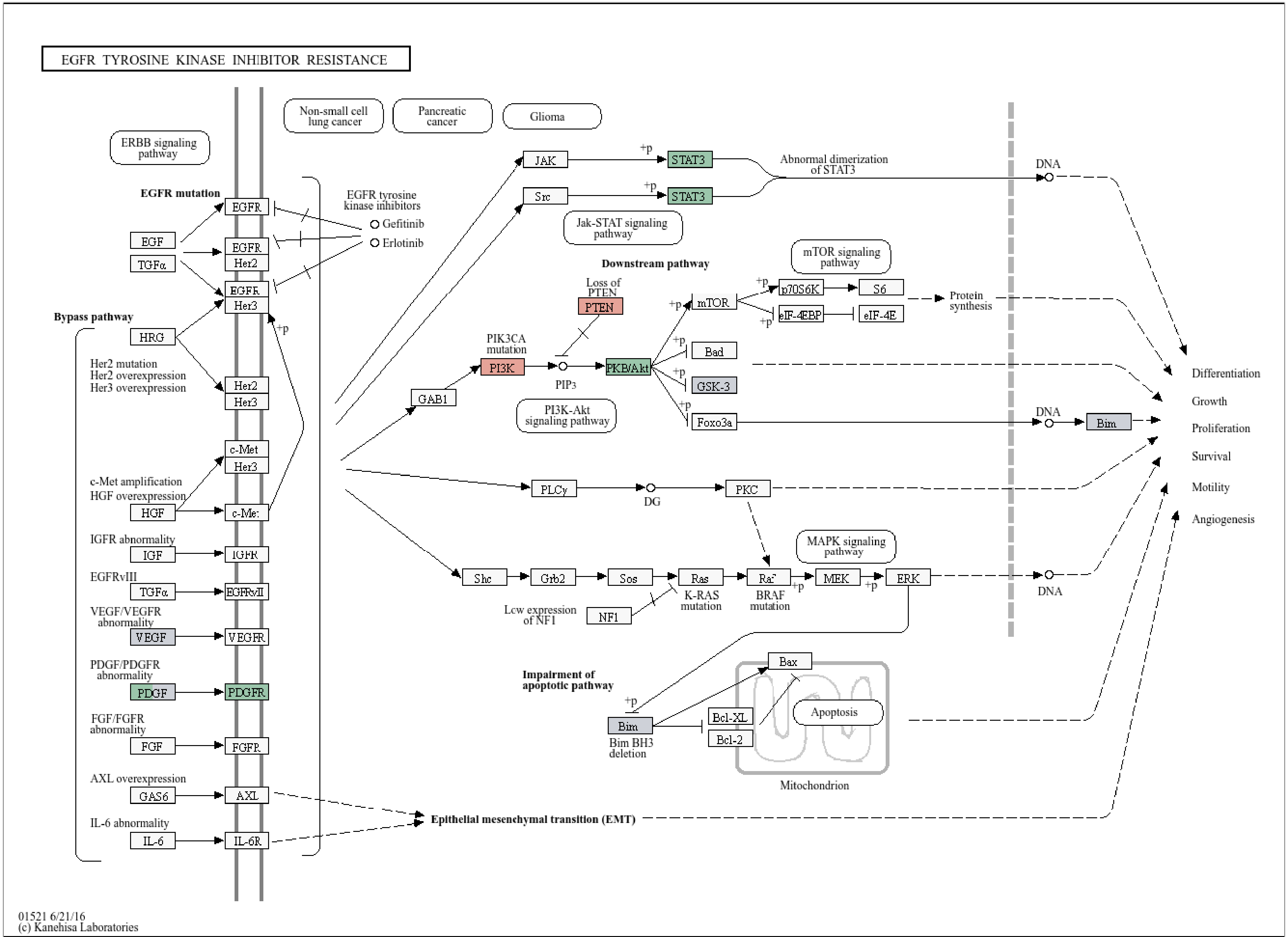

### miR-29b-3p | MicroRNAs in cancer (hsa05206) p.adj = 9.8e-07

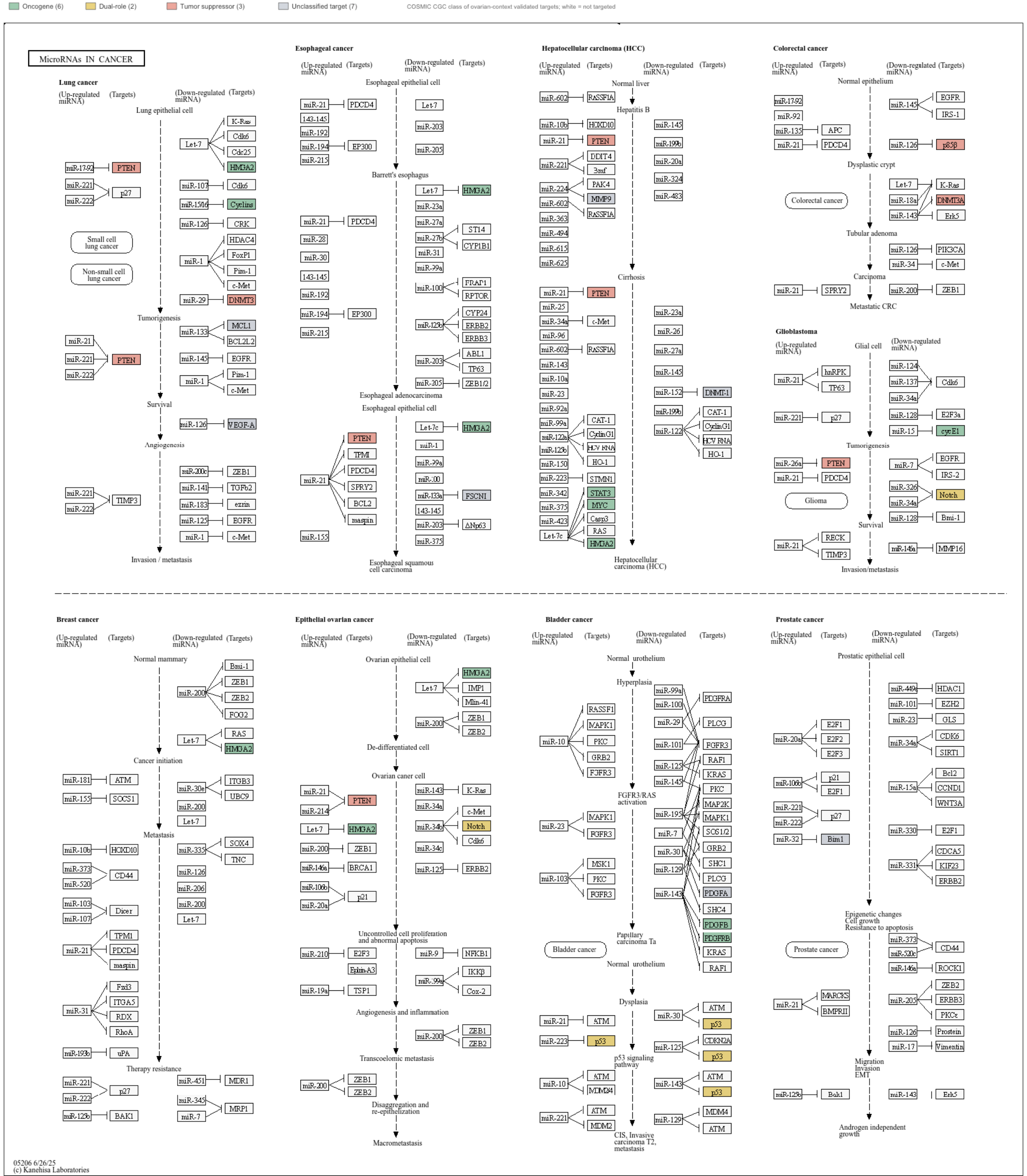

**miR-29b-3p | Prostate cancer (hsa05215) p.adj = 9.9e-07**

Oncogene (4) | Dual-role (1) | Tumor suppressor (2) | Unclassified target (4)

COSMIC CGC class of ovarian-context validated targets; white = not targeted. Split boxes (mixed classes): EGF

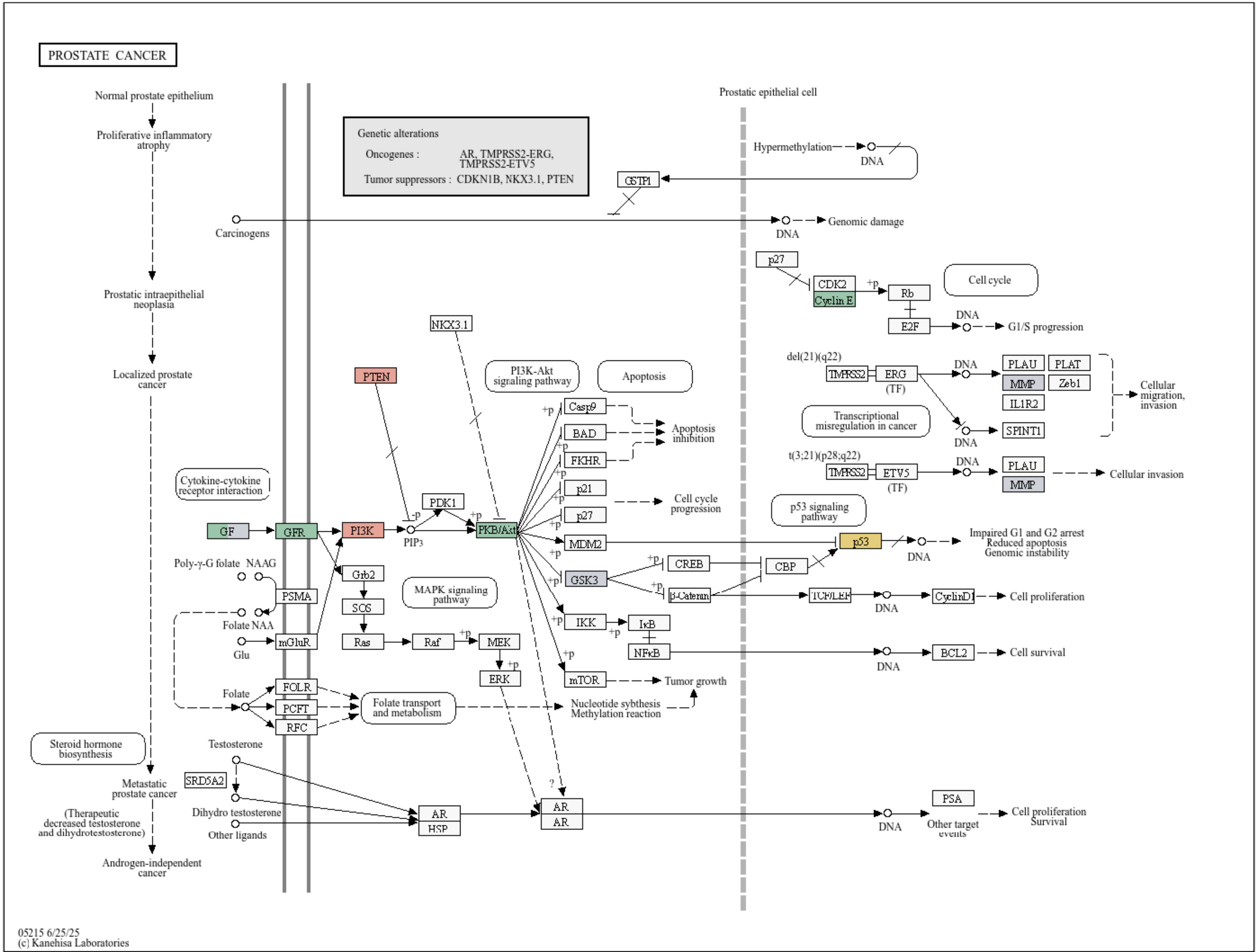

**miR-29b-3p | Hepatitis B (hsa05161) p.adj = 1.2e-06**

Oncogene (4) | Dual-role (1) | Tumor suppressor (3) | Unclassified target (5)

COSMIC CGC class of ovarian-context validated targets; white = not targeted

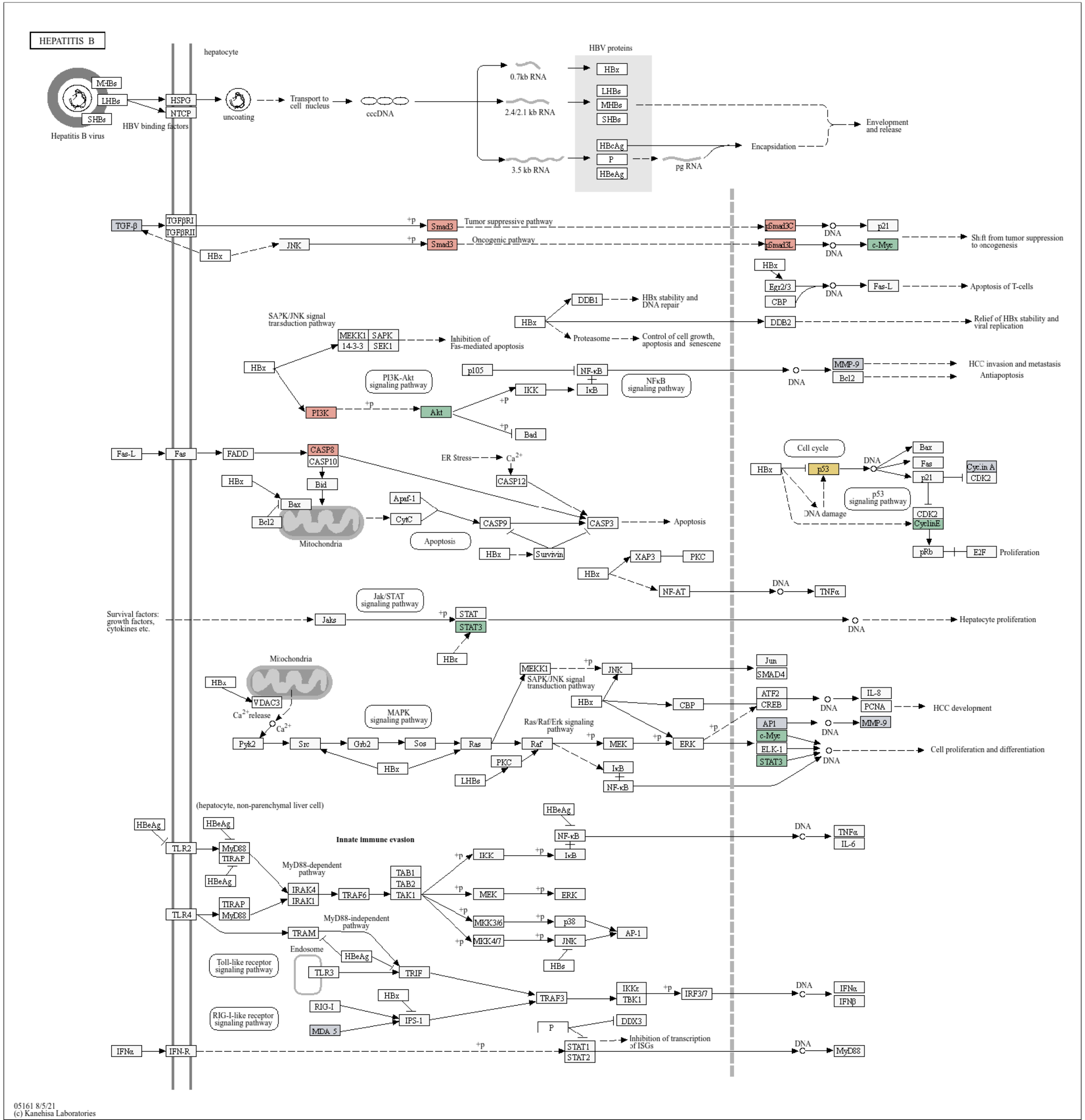

### hsa-miR-28-5p

Ovarian cancer | Cancer Gene Census class

**miR-28-5p | Human T-cell leukemia virus 1 infection (hsa05166) p.adj = 0.0012**

Oncogene (2) | Dual-role (3) | Tumor suppressor (0) | Unclassified target (3)

COSMIC CGC class of ovarian-context validated targets; white = not targeted

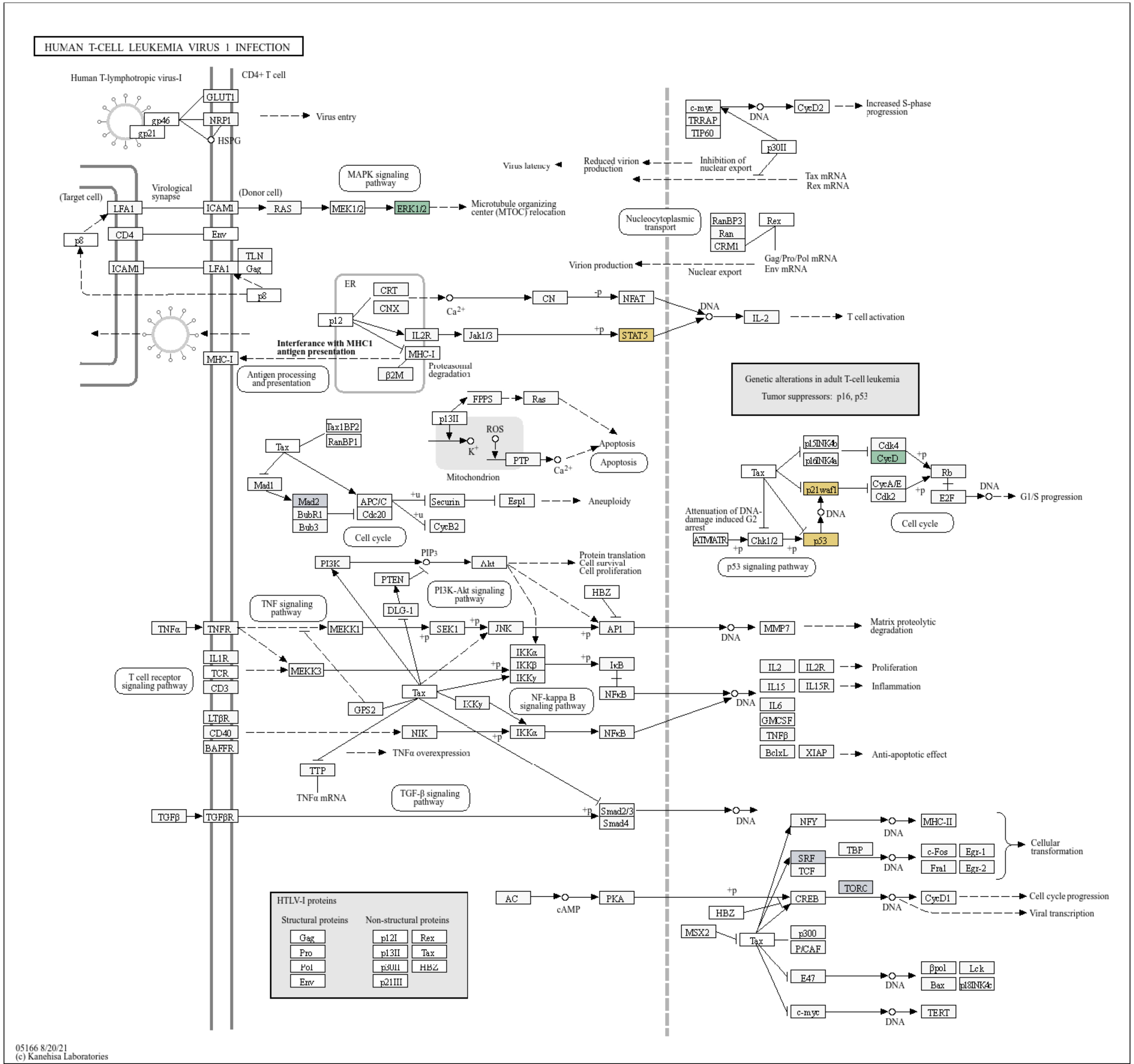

### miR-28-5p | Thyroid cancer (hsa05216) p.adj = 0.002

Oncogene (1) | Dual-role (2) | Tumor suppressor (1) | Unclassified target (0)

COSMIC CGC class of ovarian-context validated targets; white = not targeted

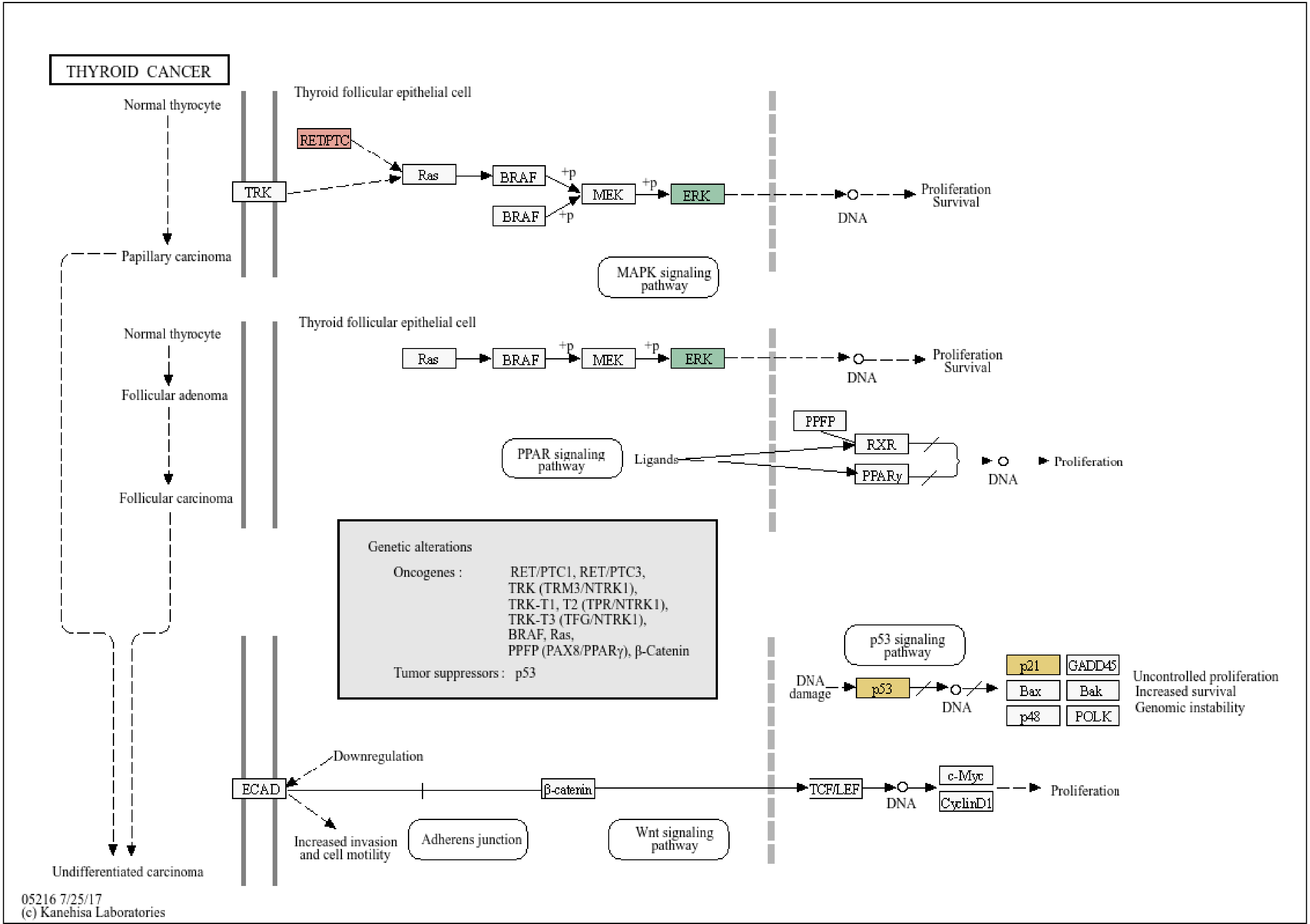

**miR-28-5p | Cellular senescence (hsa04218) p.adj = 0.004**

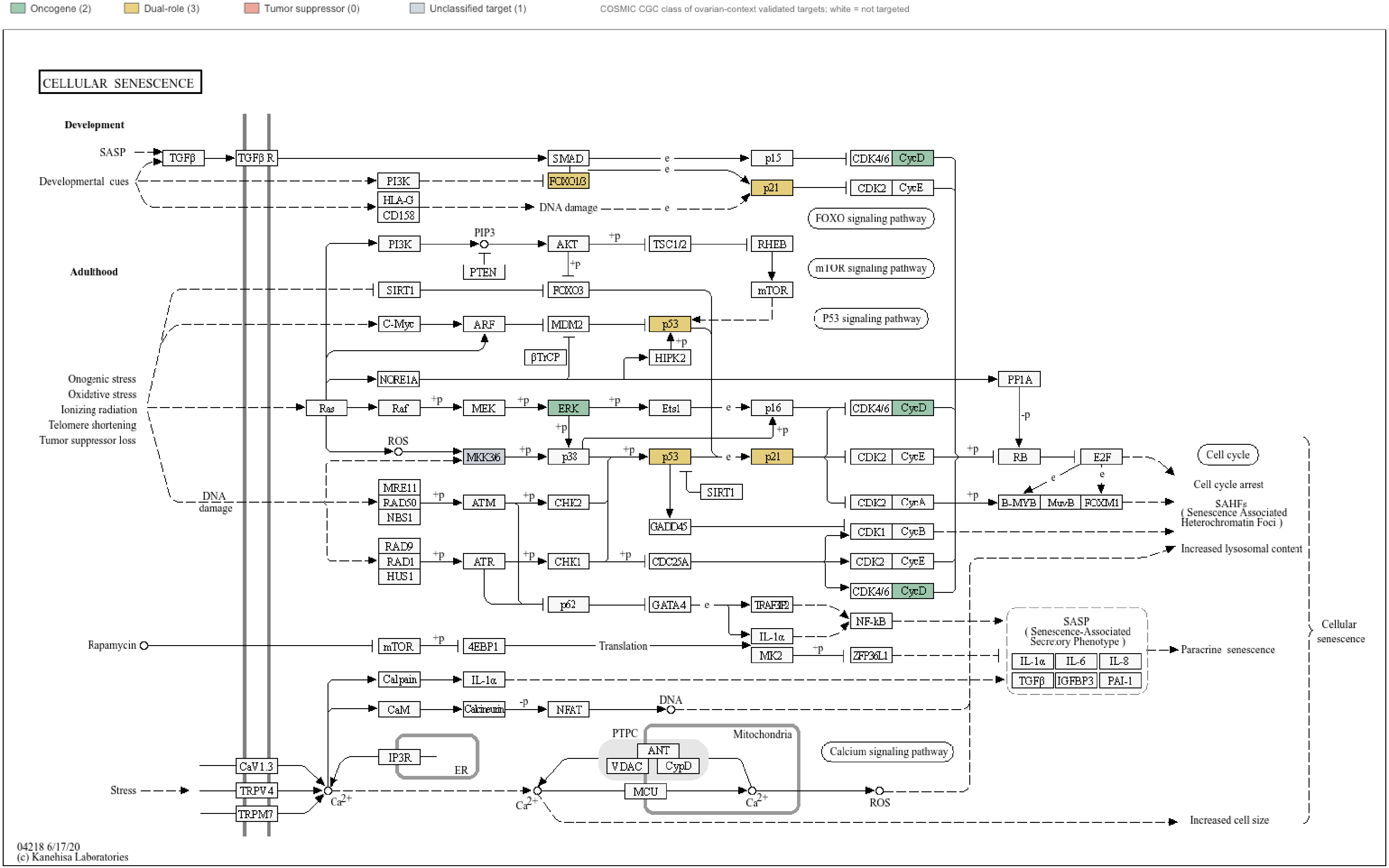

**miR-28-5p | Hepatitis B (hsa05161) p.adj = 0.004**

Oncogene (1)  Dual-role (3)  Tumor suppressor (0)  Unclassified target (2)

COSMIC CGC class of ovarian-context validated targets; white = not targeted

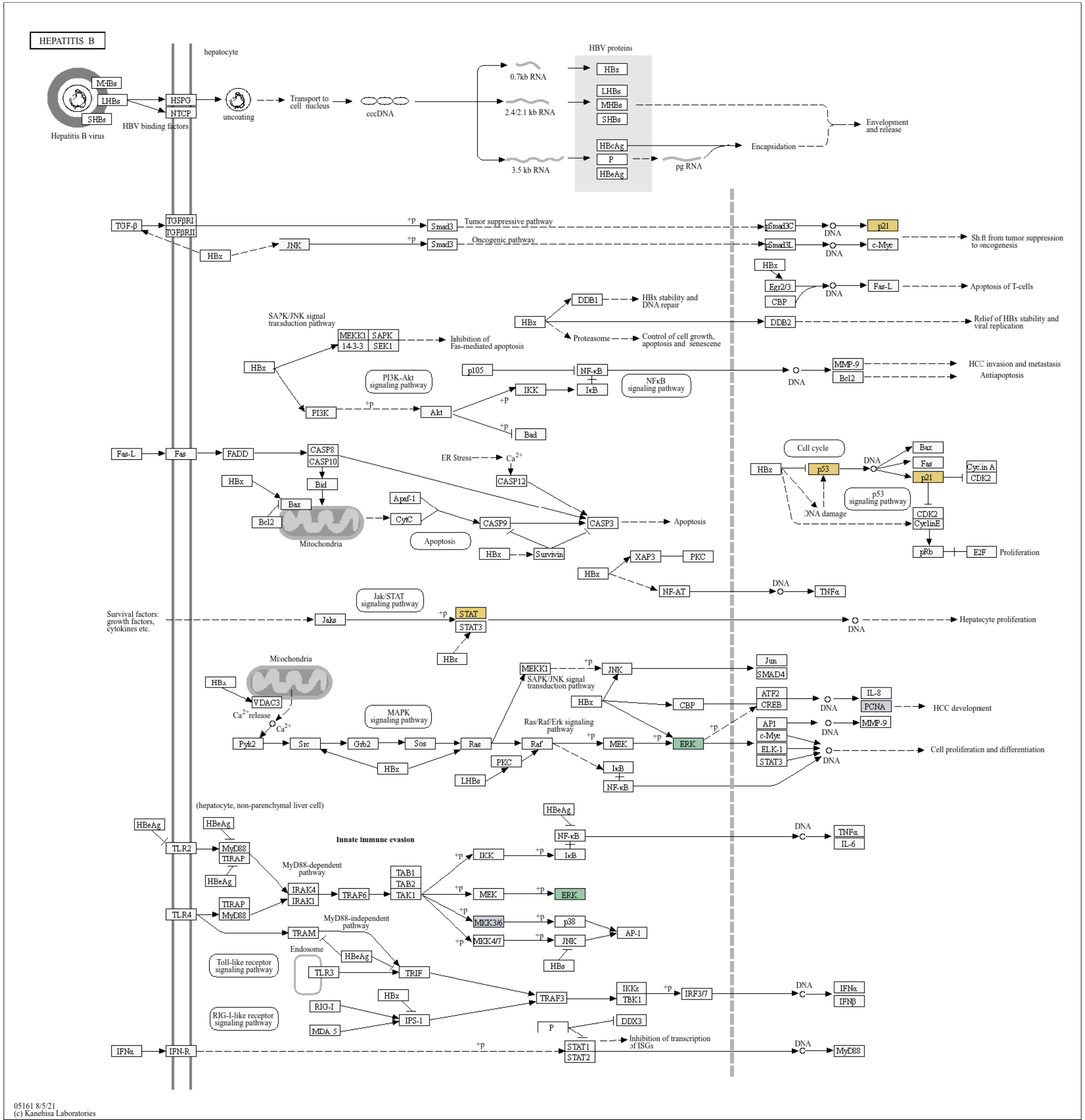

**miR-28-5p | Viral carcinogenesis (hsa05203) p.adj = 0.0099**

Oncogene (2) | Dual-role (3) | Tumor suppressor (0) | Unclassified target (1)

COSMIC CGC class of ovarian-context validated targets; white = not targeted

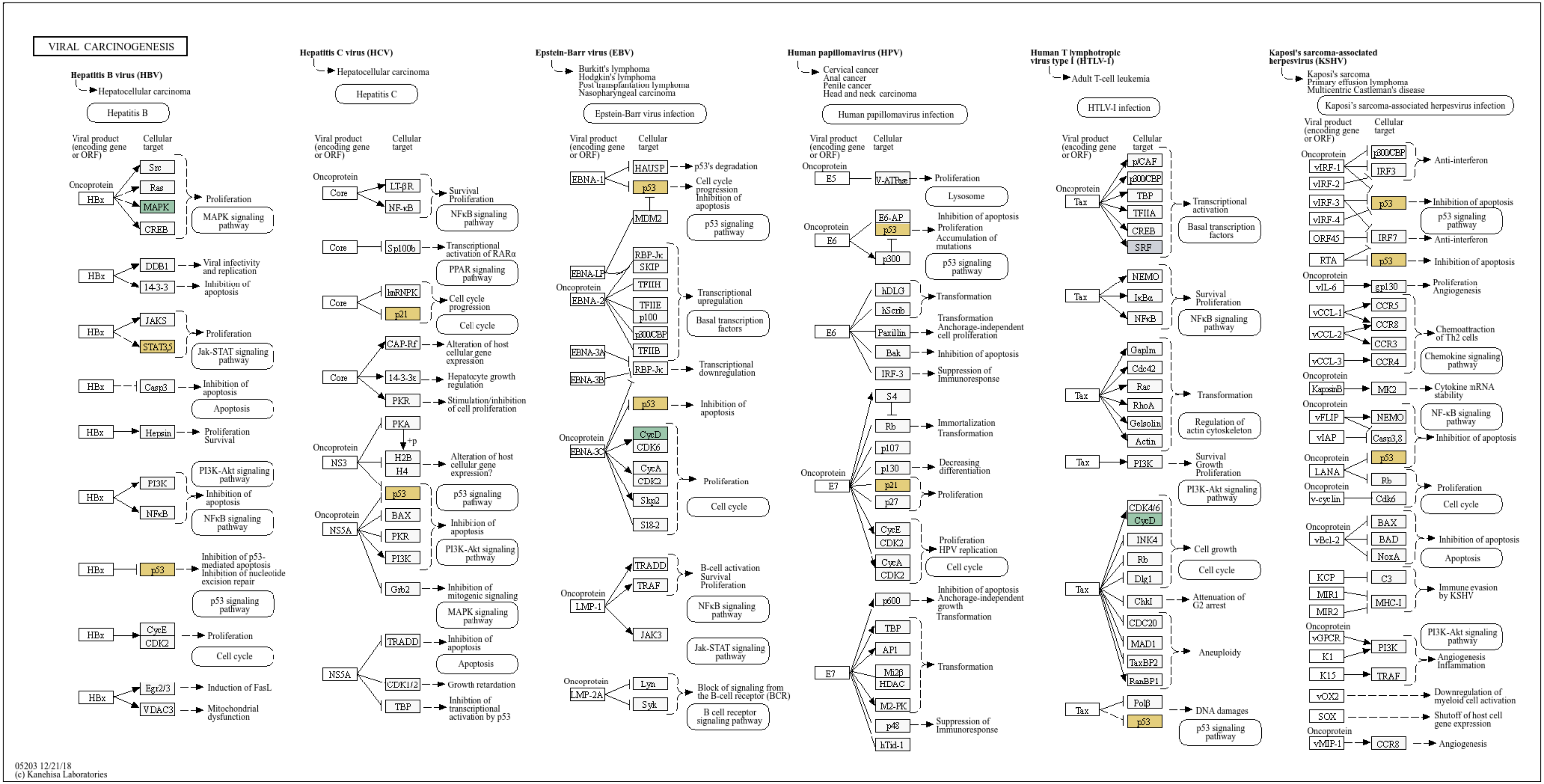

**miR-28-5p | Non-small cell lung cancer (hsa05223) p.adj = 0.0099**

Oncogene (1)   Dual-role (3)   Tumor suppressor (0)   Unclassified target (0)   COSMIC CGC class of ovarian-context validated targets; white = not targeted

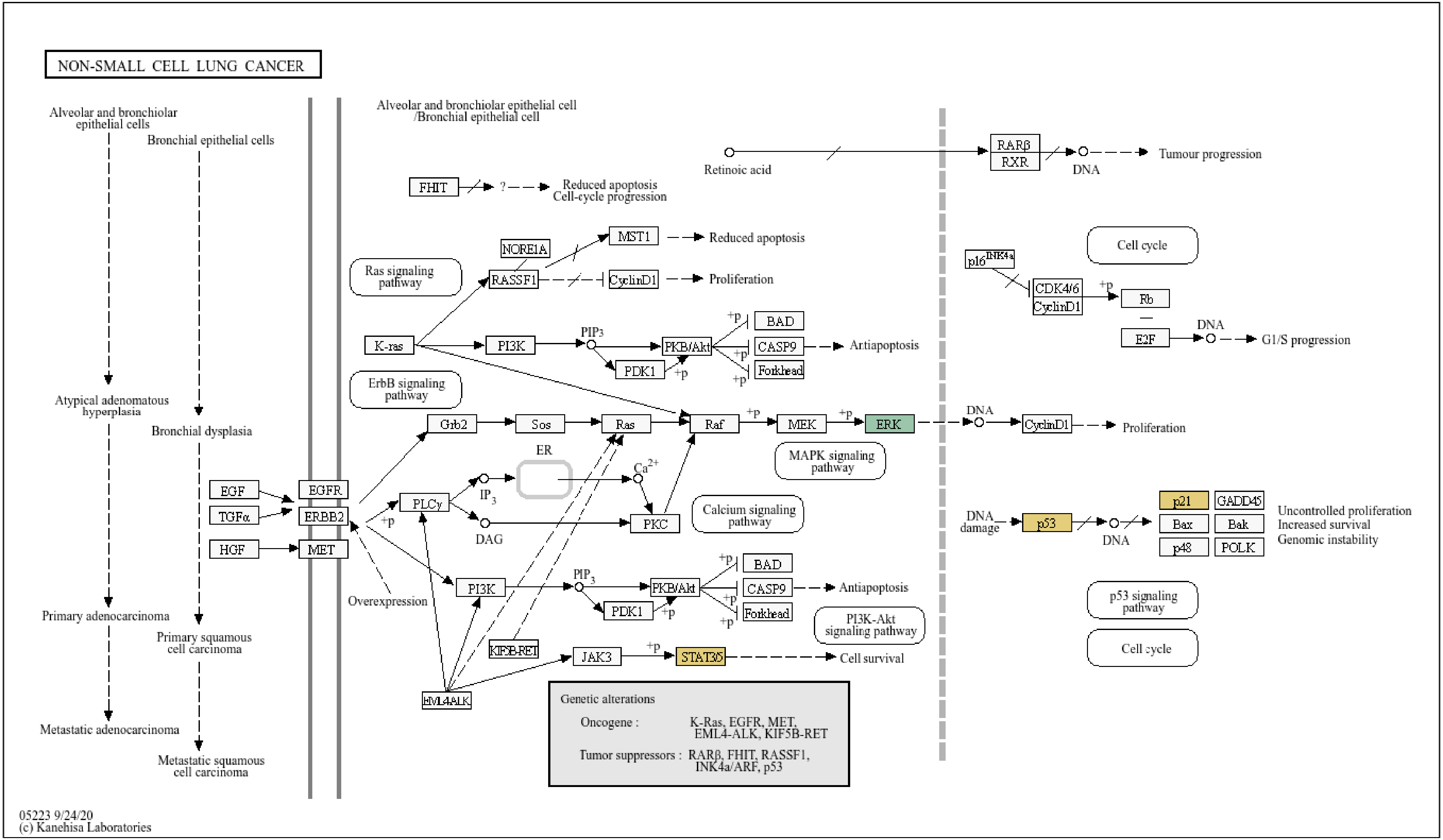

**miR-28-5p | Chronic myeloid leukemia (hsa05220) p.adj = 0.01**

Oncogene (1) | Dual-role (3) | Tumor suppressor (0) | Unclassified target (0)

COSMIC CGC class of ovarian-context validated targets; white = not targeted

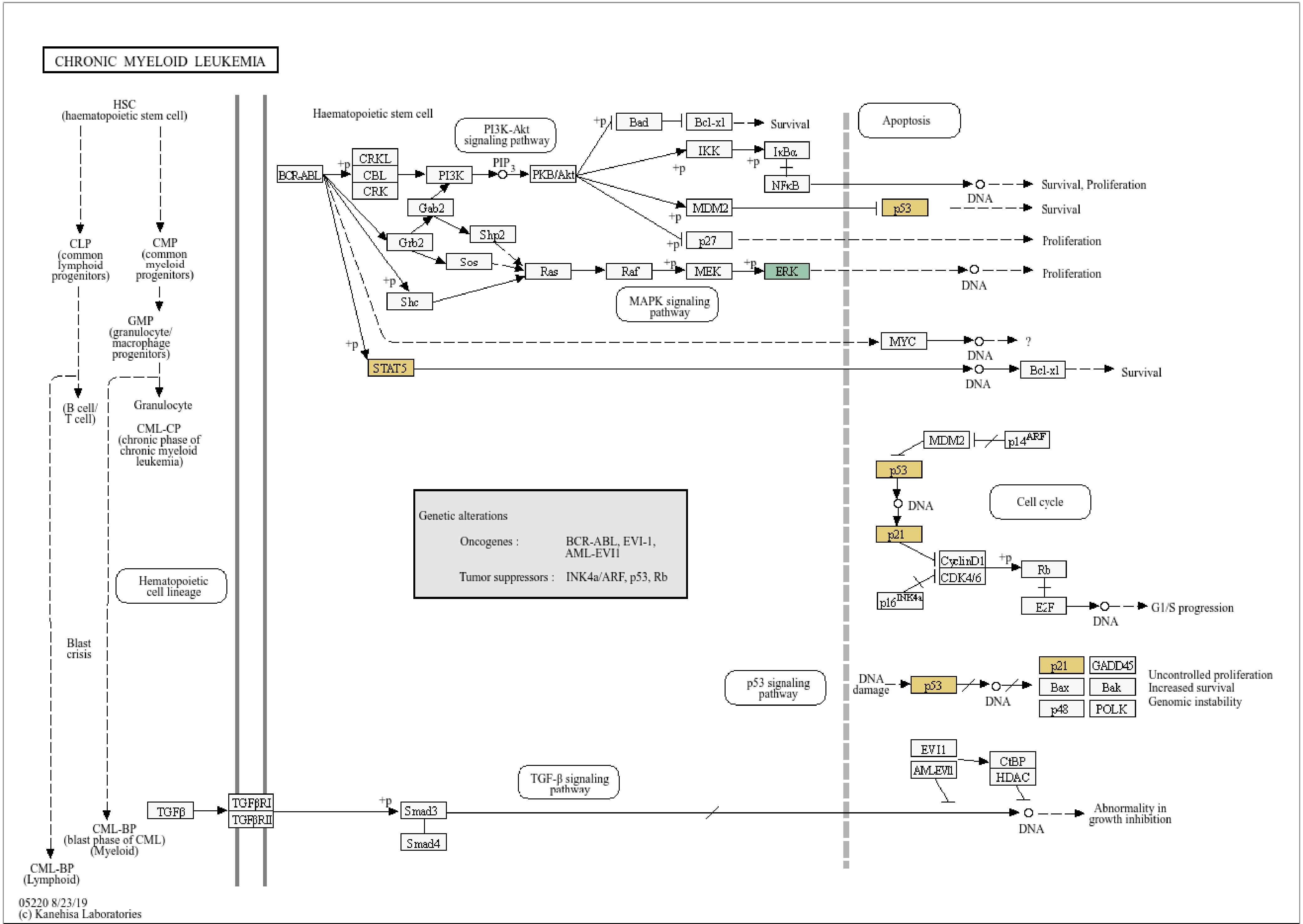

**miR-28-5p | Cell cycle (hsa04110) p.adj = 0.016**

Oncogene (1)
Dual-role (2)
Tumor suppressor (0)
Unclassified target (2)

COSMIC CGC class of ovarian-context validated targets; white = not targeted

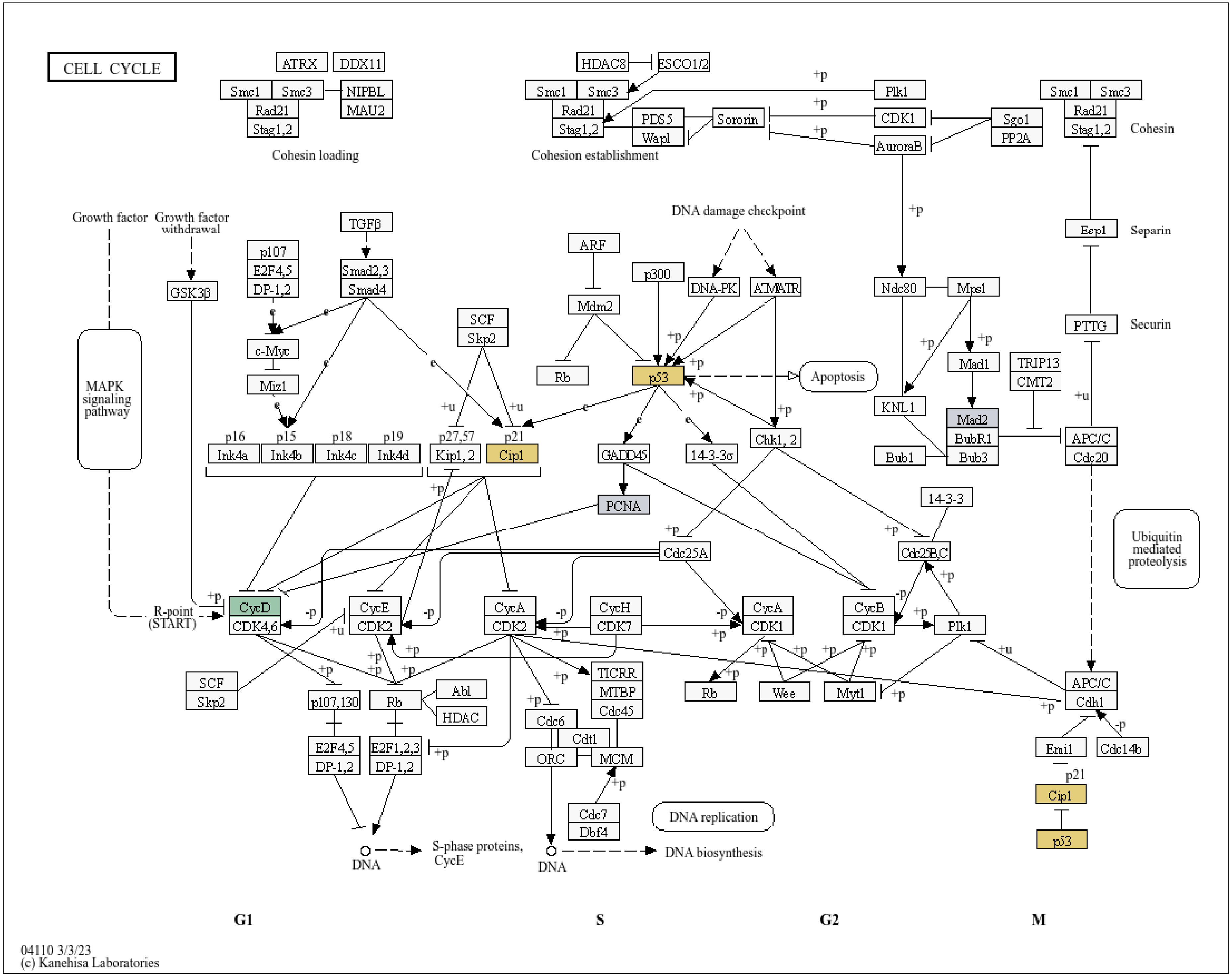

#### miR-28-5p | Bladder cancer (hsa05219) p.adj = 0.017

Oncogene (1) | Dual-role (2) | Tumor suppressor (0) | Unclassified target (0)

COSMIC CGC class of ovarian-context validated targets; white = not targeted

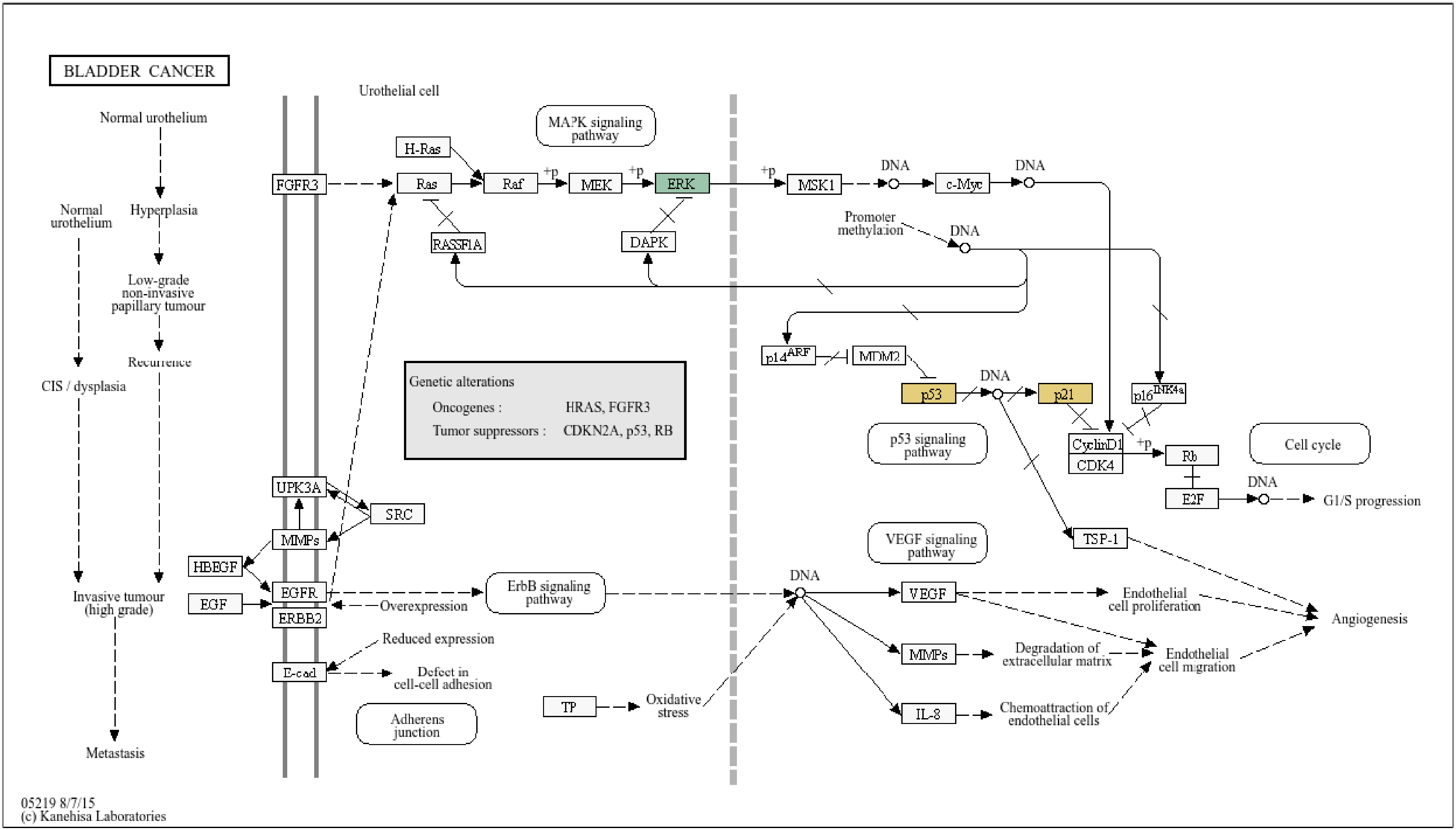

### miR-28-5p | Prostate cancer (hsa05215) p.adj = 0.024

Oncogene (1) | Dual-role (3) | Tumor suppressor (0) | Unclassified target (0)

COSMIC CGC class of ovarian-context validated targets; white = not targeted

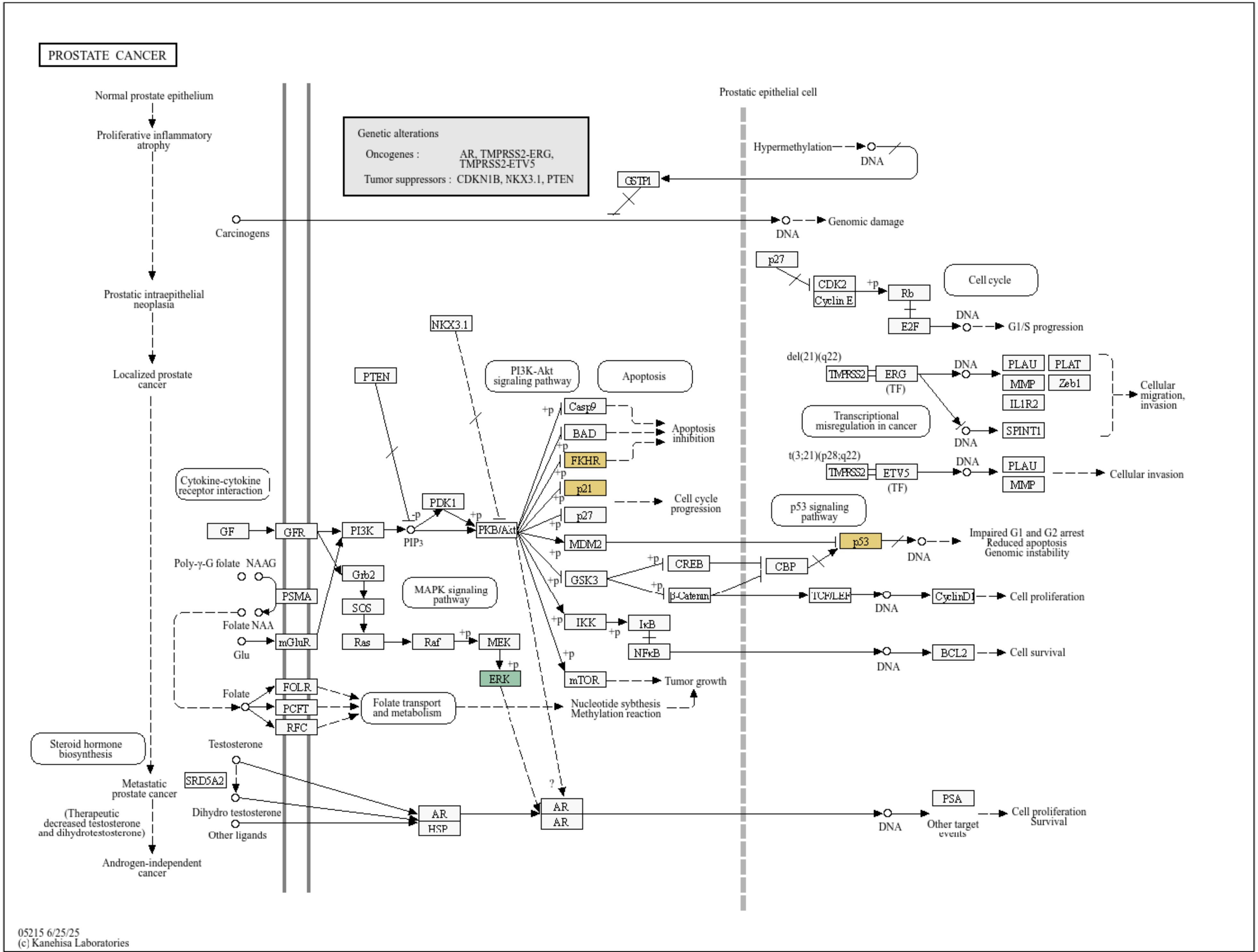

### miR-28-5p | Thyroid hormone signaling pathway (hsa04919) p.adj = 0.037

Oncogene (1)
Dual-role (2)
Tumor suppressor (0)
Unclassified target (1)

COSMIC CGC class of ovarian-context validated targets; white = not targeted

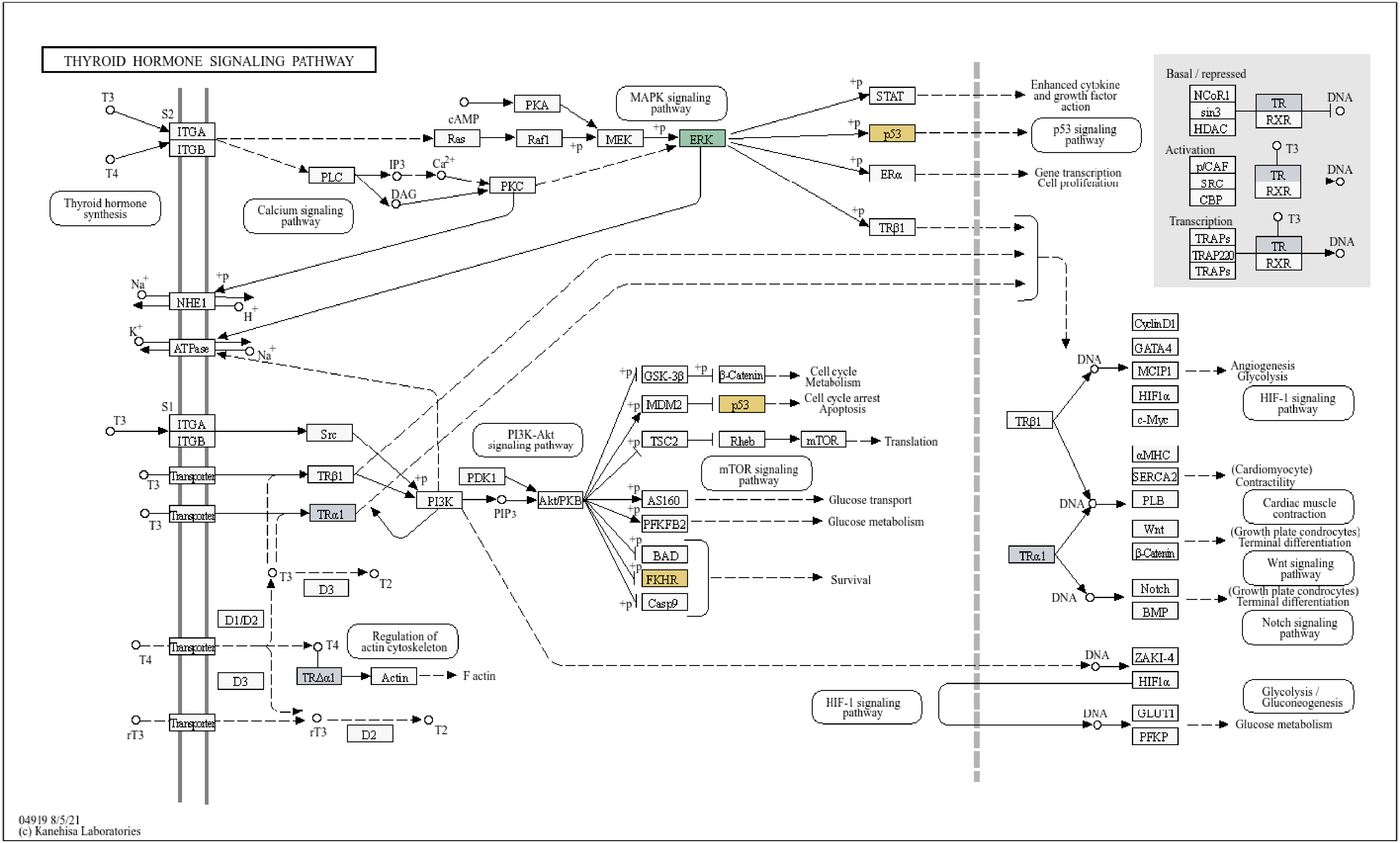

### miR-28-5p | Endometrial cancer (hsa05213) p.adj = 0.037

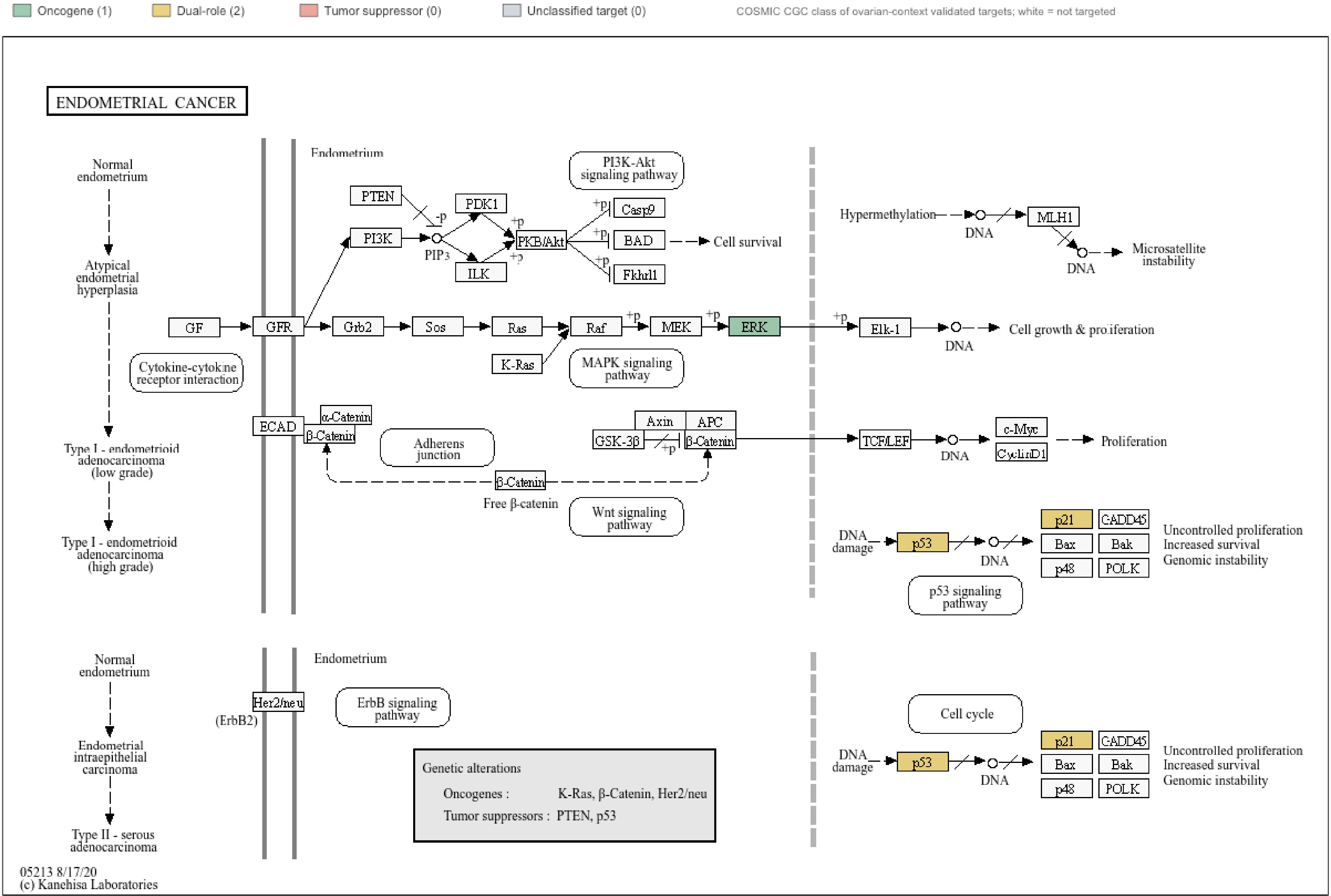
