## Supplementary Figures for "An *in-silico* pipeline for miRNA therapeutic identification, ranking and functional assessment in solid tumour cancers"

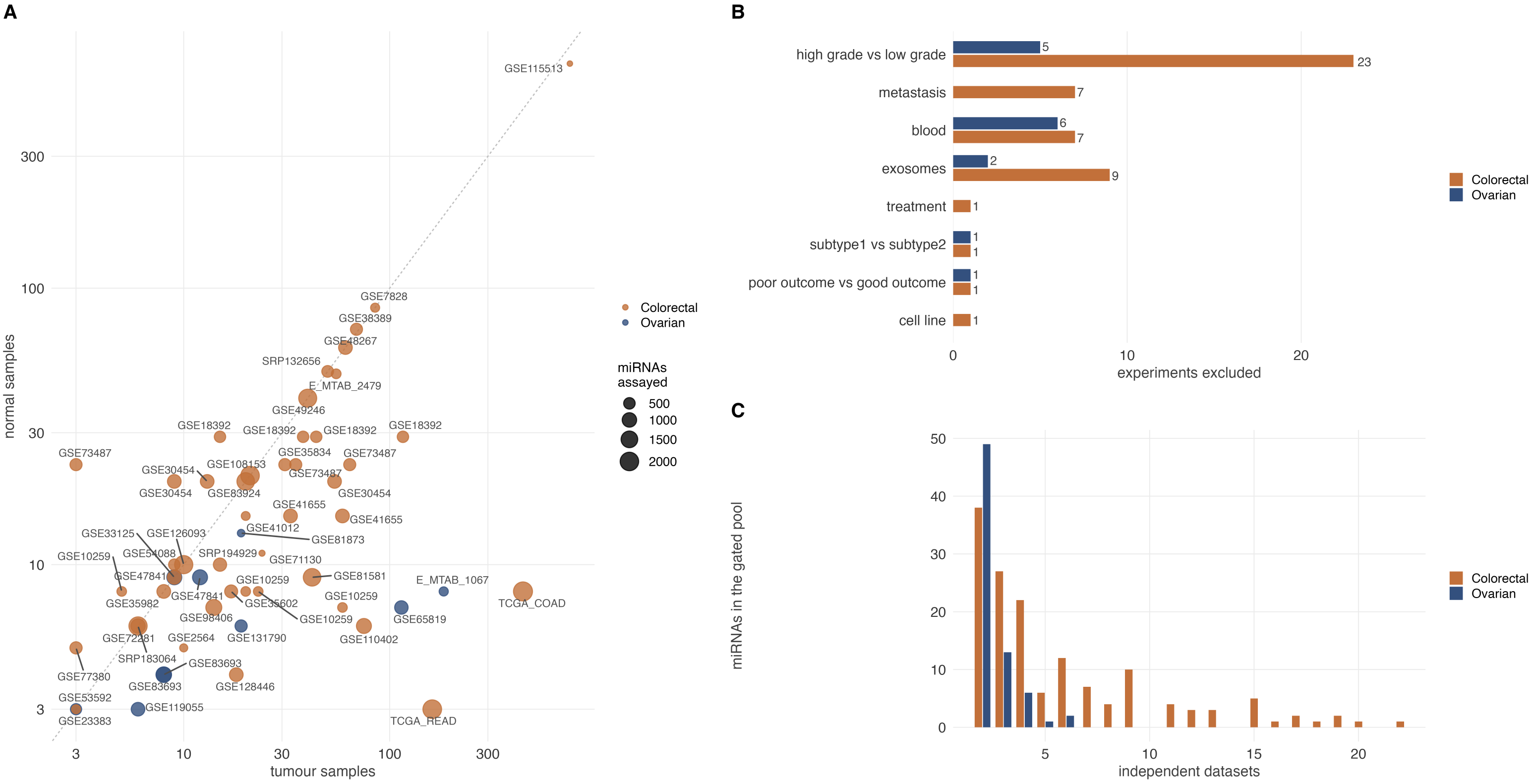

A
normal samples
300
100
30
10
3
3
10
30
100
300
tumour samples
GSE115513
GSE7828
GSE38389
GSE48267
SRP132656
E_MTAB_2479
GSE49246
GSE18392
GSE18392
GSE18392
GSE18392
GSE73487
GSE35834
GSE73487
GSE73487
GSE108153
GSE30454
GSE30454
GSE83924
GSE30454
GSE41655
GSE41655
GSE41012
GSE81873
GSE33125
GSE126093
GSE10259
GSE54088
SRP194929
GSE71130
GSE47841
GSE47841
GSE81581
GSE10259
GSE35602
GSE10259
GSE10259
GSE35982
GSE98406
E_MTAB_1067
TCGA_COAD
GSE65819
GSE110402
GSE72281
GSE2564
GSE131790
SRP183064
GSE83693
GSE83693
GSE128446
GSE77380
GSE53592
GSE23383
GSE119055
TCGA_READ
Colorectal
Ovarian
miRNAs assayed
500
1000
1500
2000
B
high grade vs low grade
5
23
metastasis
7
blood
6
7
exosomes
2
9
treatment
1
subtype1 vs subtype2
1
1
poor outcome vs good outcome
1
1
cell line
1
0
10
20
experiments excluded
Colorectal
Ovarian
C
miRNAs in the gated pool
50
40
30
20
10
0
5
10
15
20
independent datasets
Colorectal
Ovarian

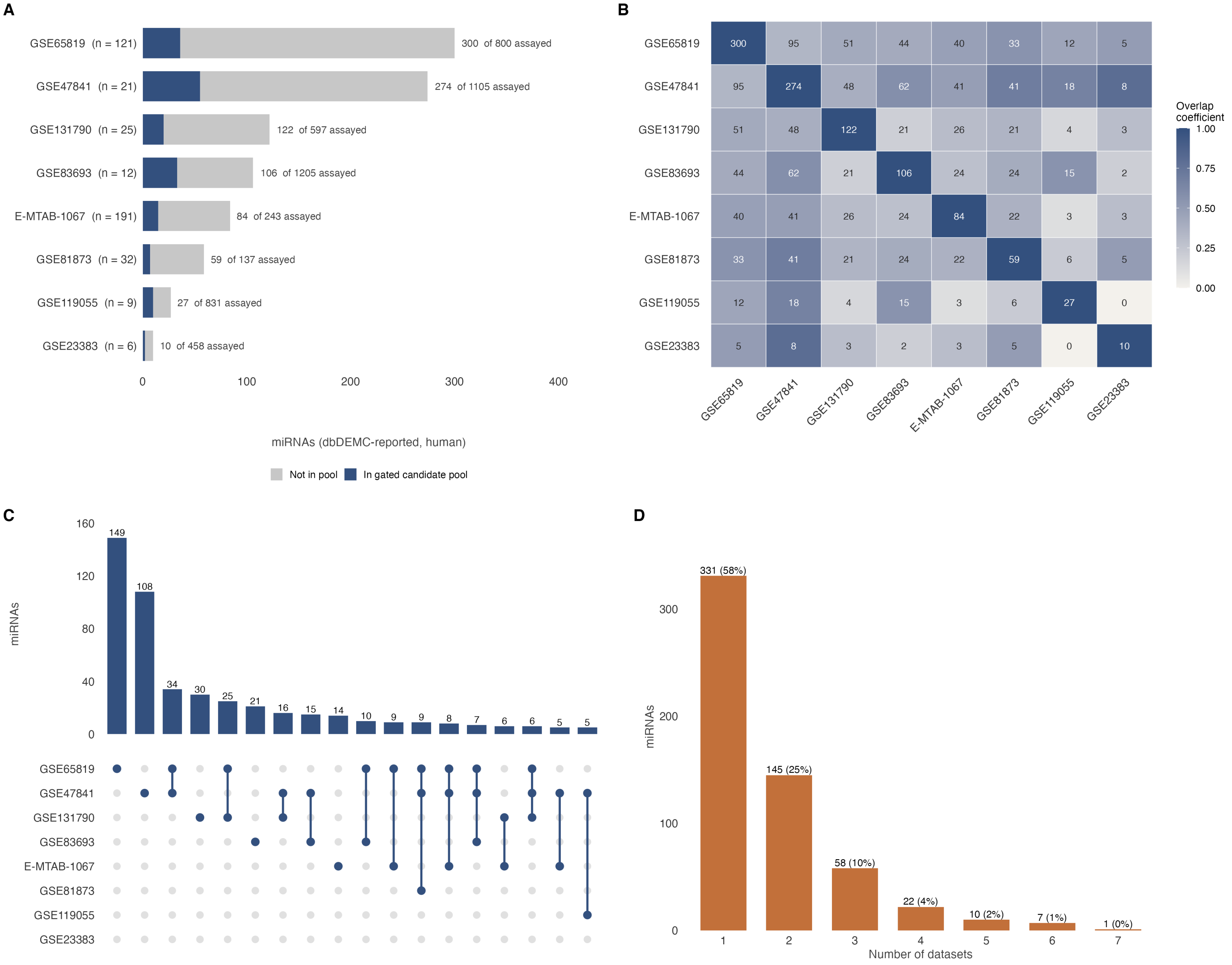

A
GSE65819 (n = 121) 300 of 800 assayed
GSE47841 (n = 21) 274 of 1105 assayed
GSE131790 (n = 25) 122 of 597 assayed
GSE83693 (n = 12) 106 of 1205 assayed
E-MTAB-1067 (n = 191) 84 of 243 assayed
GSE81873 (n = 32) 59 of 137 assayed
GSE119055 (n = 9) 27 of 831 assayed
GSE23383 (n = 6) 10 of 458 assayed
0 100 200 300 400
miRNAs (dbDEMC-reported, human)
Not in pool
In gated candidate pool
B
GSE65819 300 95 51 44 40 33 12 5
GSE47841 95 274 48 62 41 41 18 8
GSE131790 51 48 122 21 26 21 4 3
GSE83693 44 62 21 106 24 24 15 2
E-MTAB-1067 40 41 26 24 84 22 3 3
GSE81873 33 41 21 24 22 59 6 5
GSE119055 12 18 4 15 3 6 27 0
GSE23383 5 8 3 2 3 5 0 10
GSE65819 GSE47841 GSE131790 GSE83693 E-MTAB-1067 GSE81873 GSE119055 GSE23383
Overlap coefficient
1.00
0.75
0.50
0.25
0.00
C
miRNAs
160
120
80
40
0
149 108 34 30 25 21 16 15 14 10 9 9 8 7 6 6 5 5
GSE65819
GSE47841
GSE131790
GSE83693
E-MTAB-1067
GSE81873
GSE119055
GSE23383
D
miRNAs
300
200
100
0
331 (58%)
145 (25%)
58 (10%)
22 (4%)
10 (2%)
7 (1%)
1 (0%)
1 2 3 4 5 6 7
Number of datasets

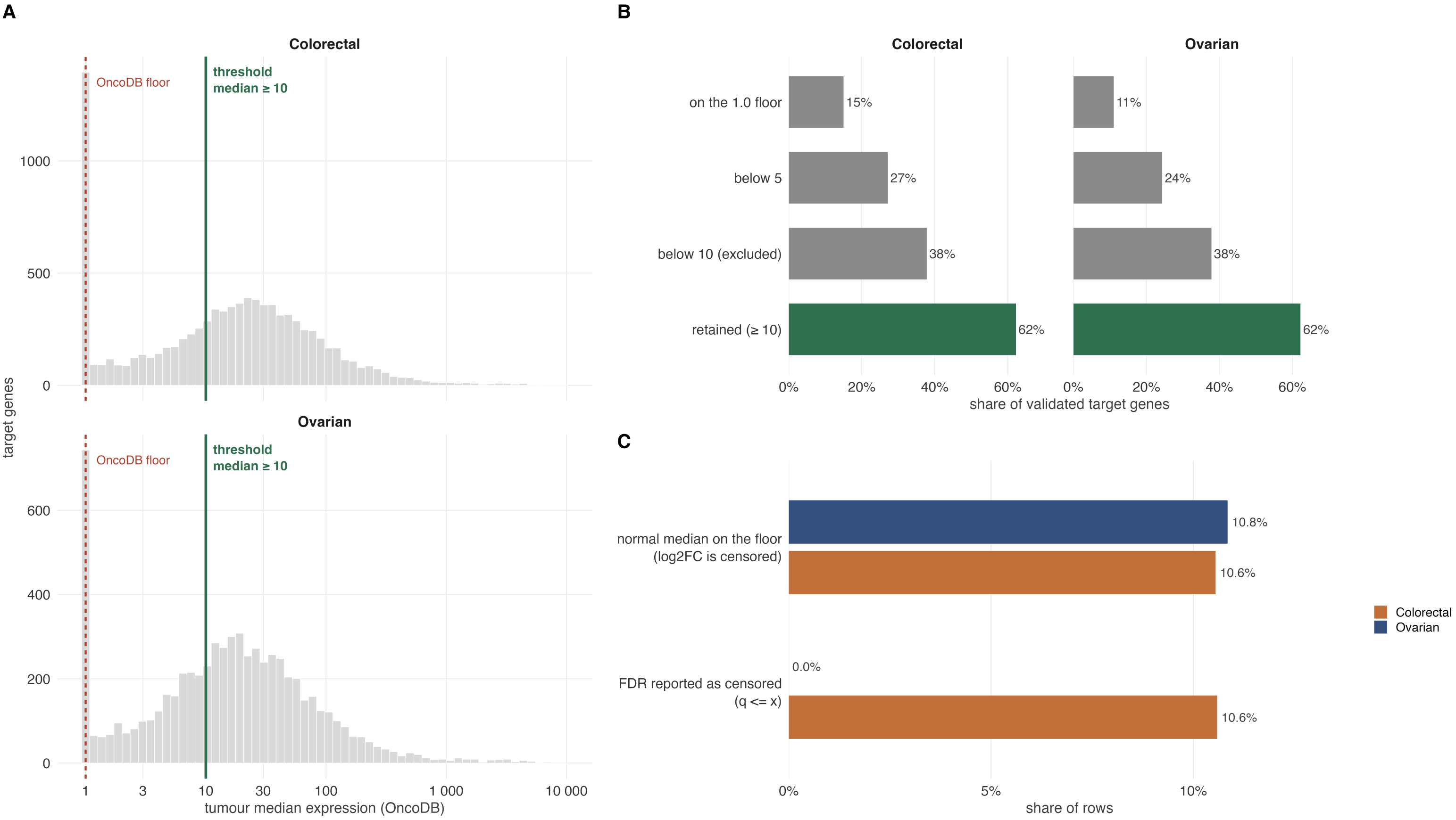


A
target genes
Colorectal
OncoDB floor
threshold
median ≥ 10
0
500
1000
Ovarian
OncoDB floor
threshold
median ≥ 10
0
200
400
600
1
3
10
30
100
1 000
10 000
tumour median expression (OncoDB)
B
Colorectal
Ovarian
on the 1.0 floor
15%
11%
below 5
27%
24%
below 10 (excluded)
38%
38%
retained (≥ 10)
62%
62%
0%
20%
40%
60%
0%
20%
40%
60%
share of validated target genes
C
normal median on the floor
(log2FC is censored)
10.8%
10.6%
FDR reported as censored
(q <= x)
0.0%
10.6%
0%
5%
10%
share of rows
Colorectal
Ovarian

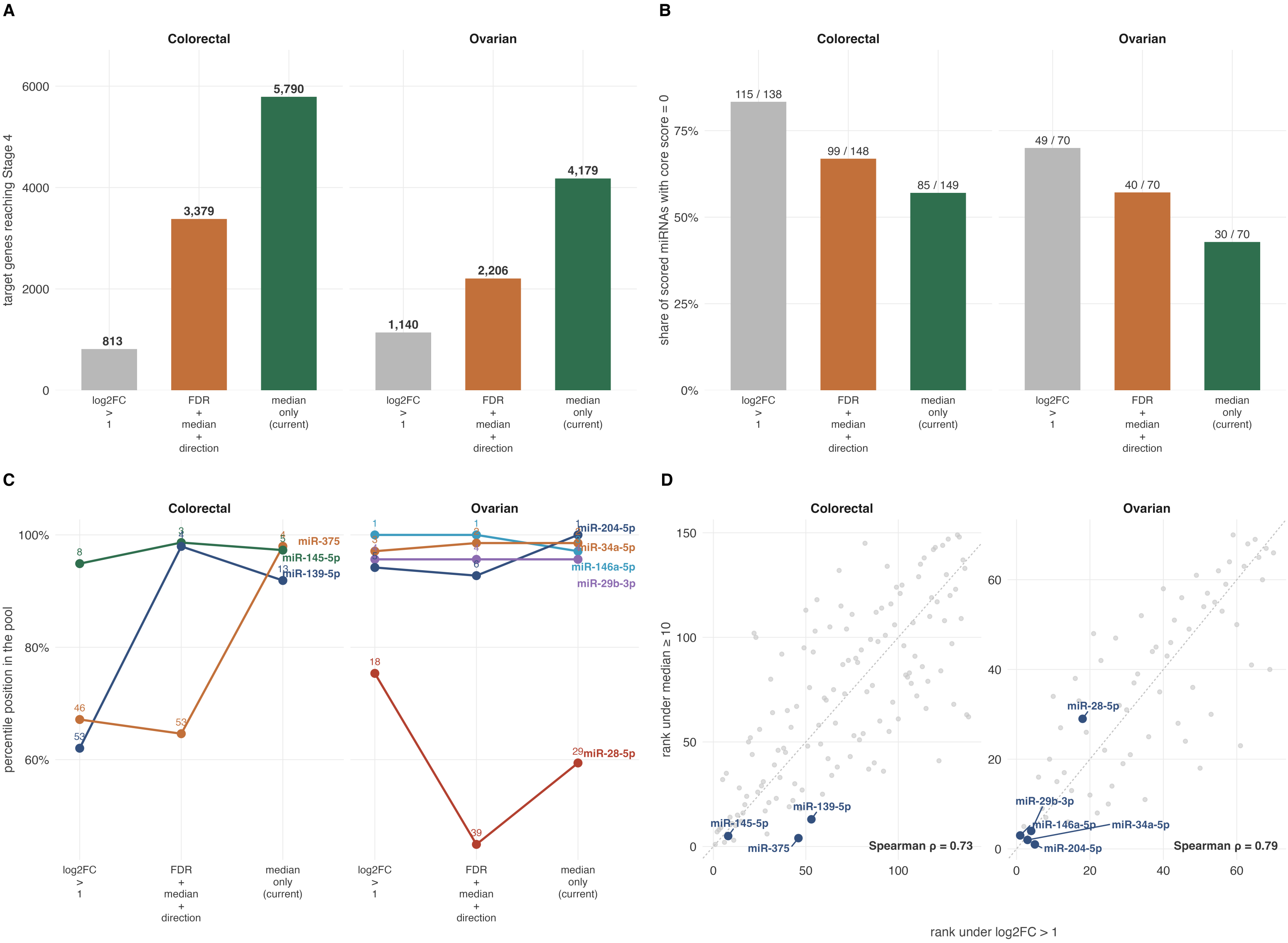

A
target genes reaching Stage 4
6000
4000
2000
0
Colorectal
813
3,379
5,790
log2FC > 1
FDR + median + direction
median only (current)
Ovarian
1,140
2,206
4,179
log2FC > 1
FDR + median + direction
median only (current)
B
share of scored miRNAs with core score = 0
75%
50%
25%
0%
Colorectal
115 / 138
99 / 148
85 / 149
log2FC > 1
FDR + median + direction
median only (current)
Ovarian
49 / 70
40 / 70
30 / 70
log2FC > 1
FDR + median + direction
median only (current)
C
percentile position in the pool
100%
80%
60%
Colorectal
8
46
53
3
4
53
4
5
13
miR-375
miR-145-5p
miR-139-5p
log2FC > 1
FDR + median + direction
median only (current)
Ovarian
1
3
4
5
18
1
2
4
6
39
1
2
3
4
29
miR-204-5p
miR-34a-5p
miR-146a-5p
miR-29b-3p
miR-28-5p
log2FC > 1
FDR + median + direction
median only (current)
D
rank under median ≥ 10
Colorectal
150
100
50
0
miR-145-5p
miR-139-5p
miR-375
Spearman ρ = 0.73
0
50
100
Ovarian
60
40
20
0
miR-28-5p
miR-29b-3p
miR-146a-5p
miR-34a-5p
miR-204-5p
Spearman ρ = 0.79
0
20
40
60
rank under log2FC > 1

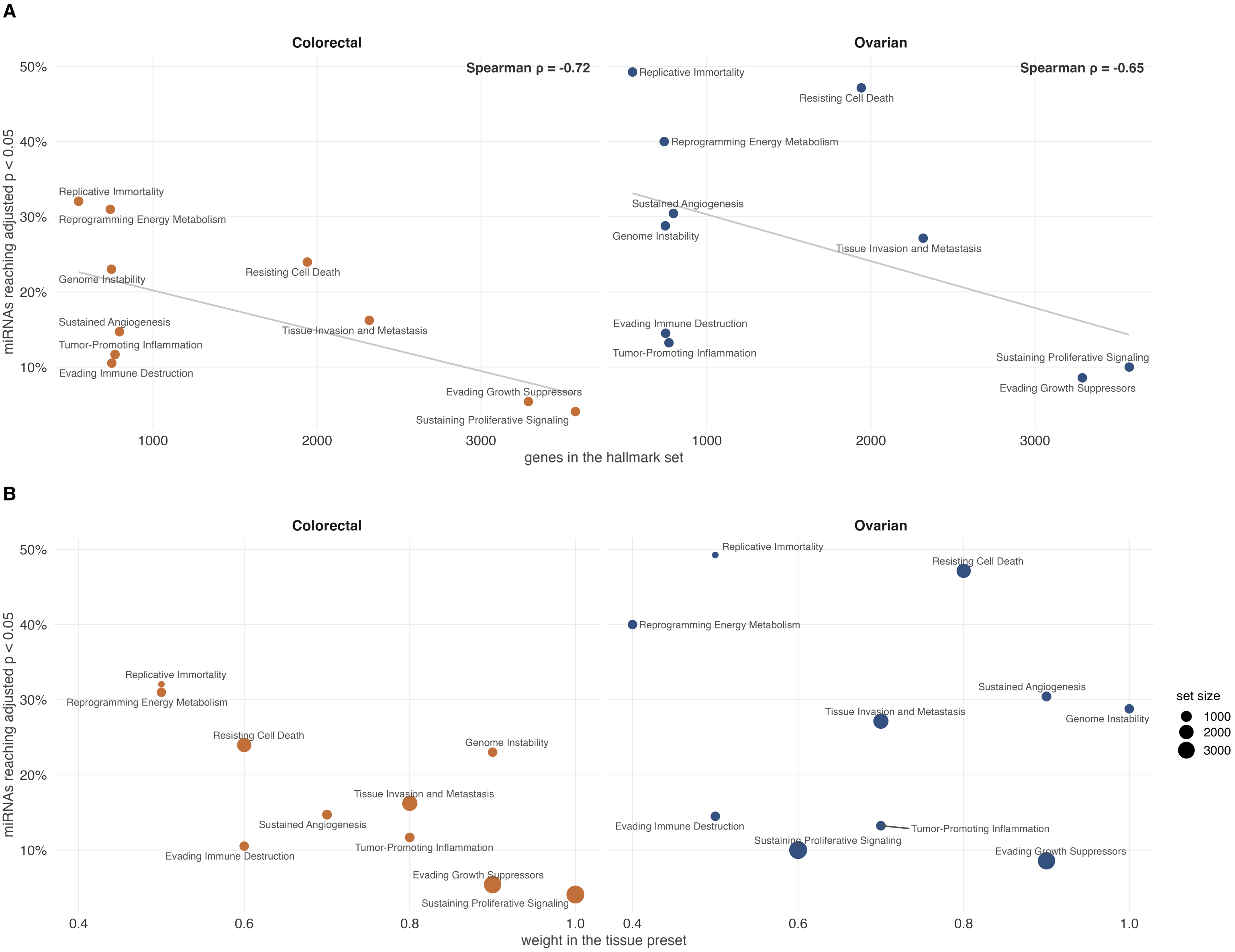

A
Colorectal
Spearman ρ = -0.72
miRNAs reaching adjusted p < 0.05
50%
40%
30%
20%
10%
Replicative Immortality
Reprogramming Energy Metabolism
Genome Instability
Resisting Cell Death
Sustained Angiogenesis
Tissue Invasion and Metastasis
Tumor-Promoting Inflammation
Evading Immune Destruction
Evading Growth Suppressors
Sustaining Proliferative Signaling
1000
2000
3000
Ovarian
Spearman ρ = -0.65
Replicative Immortality
Resisting Cell Death
Reprogramming Energy Metabolism
Sustained Angiogenesis
Genome Instability
Tissue Invasion and Metastasis
Evading Immune Destruction
Tumor-Promoting Inflammation
Sustaining Proliferative Signaling
Evading Growth Suppressors
1000
2000
3000
genes in the hallmark set
B
Colorectal
miRNAs reaching adjusted p < 0.05
50%
40%
30%
20%
10%
Replicative Immortality
Reprogramming Energy Metabolism
Resisting Cell Death
Genome Instability
Tissue Invasion and Metastasis
Sustained Angiogenesis
Tumor-Promoting Inflammation
Evading Immune Destruction
Evading Growth Suppressors
Sustaining Proliferative Signaling
0.4
0.6
0.8
1.0
Ovarian
Replicative Immortality
Resisting Cell Death
Reprogramming Energy Metabolism
Sustained Angiogenesis
Tissue Invasion and Metastasis
Genome Instability
Evading Immune Destruction
Tumor-Promoting Inflammation
Sustaining Proliferative Signaling
Evading Growth Suppressors
0.4
0.6
0.8
1.0
weight in the tissue preset
set size
1000
2000
3000

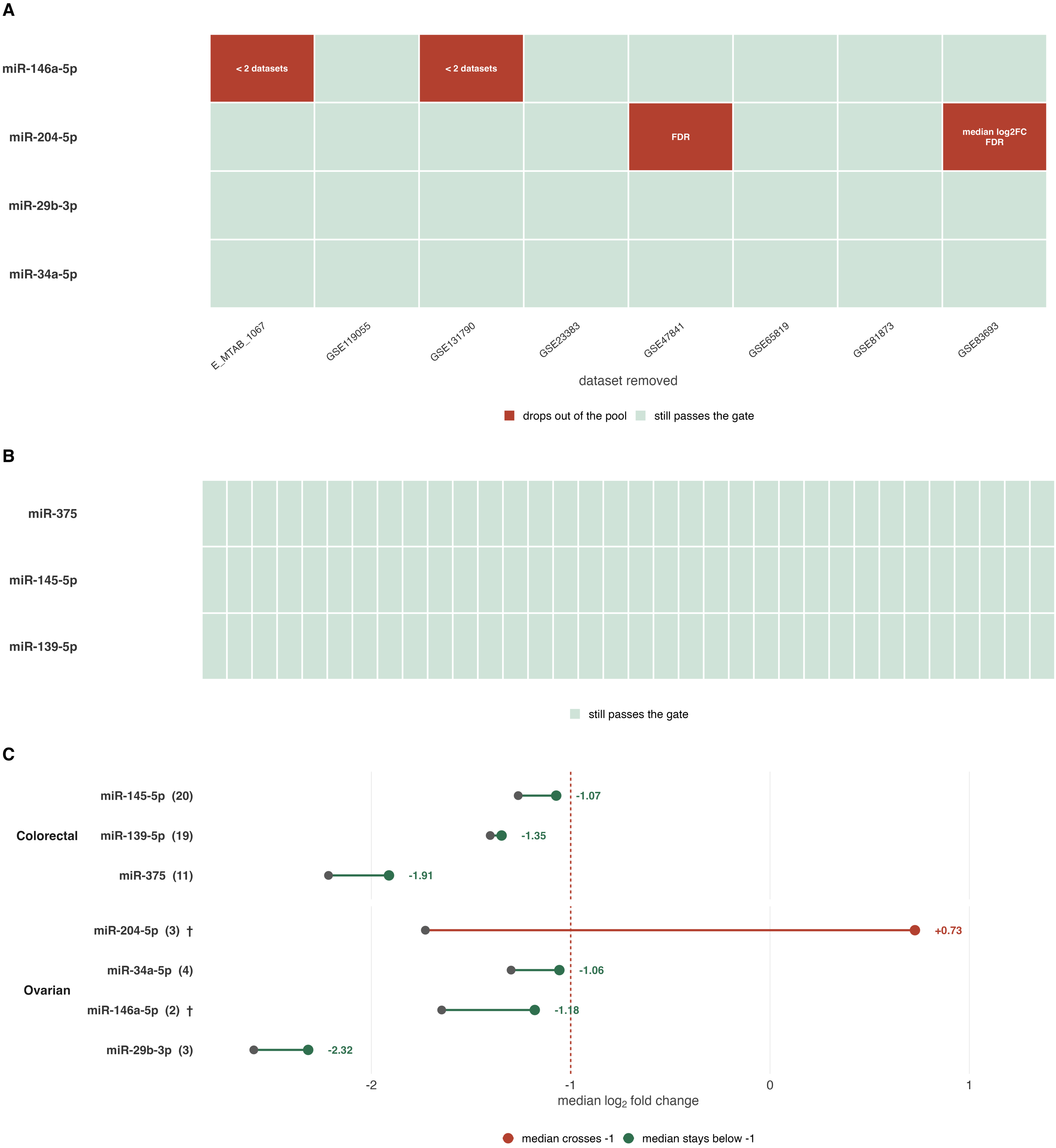

A
miR-146a-5p
miR-204-5p
miR-29b-3p
miR-34a-5p
< 2 datasets
< 2 datasets
FDR
median log2FC FDR
E_MTAB_1067
GSE119055
GSE131790
GSE23383
GSE47841
GSE65819
GSE81873
GSE83693
dataset removed
drops out of the pool
still passes the gate
B
miR-375
miR-145-5p
miR-139-5p
still passes the gate
C
Colorectal
miR-145-5p (20)
-1.07
miR-139-5p (19)
-1.35
miR-375 (11)
-1.91
Ovarian
miR-204-5p (3) †
+0.73
miR-34a-5p (4)
-1.06
miR-146a-5p (2) †
-1.18
miR-29b-3p (3)
-2.32
-2
-1
0
1
median $log_2$ fold change
median crosses -1
median stays below -1

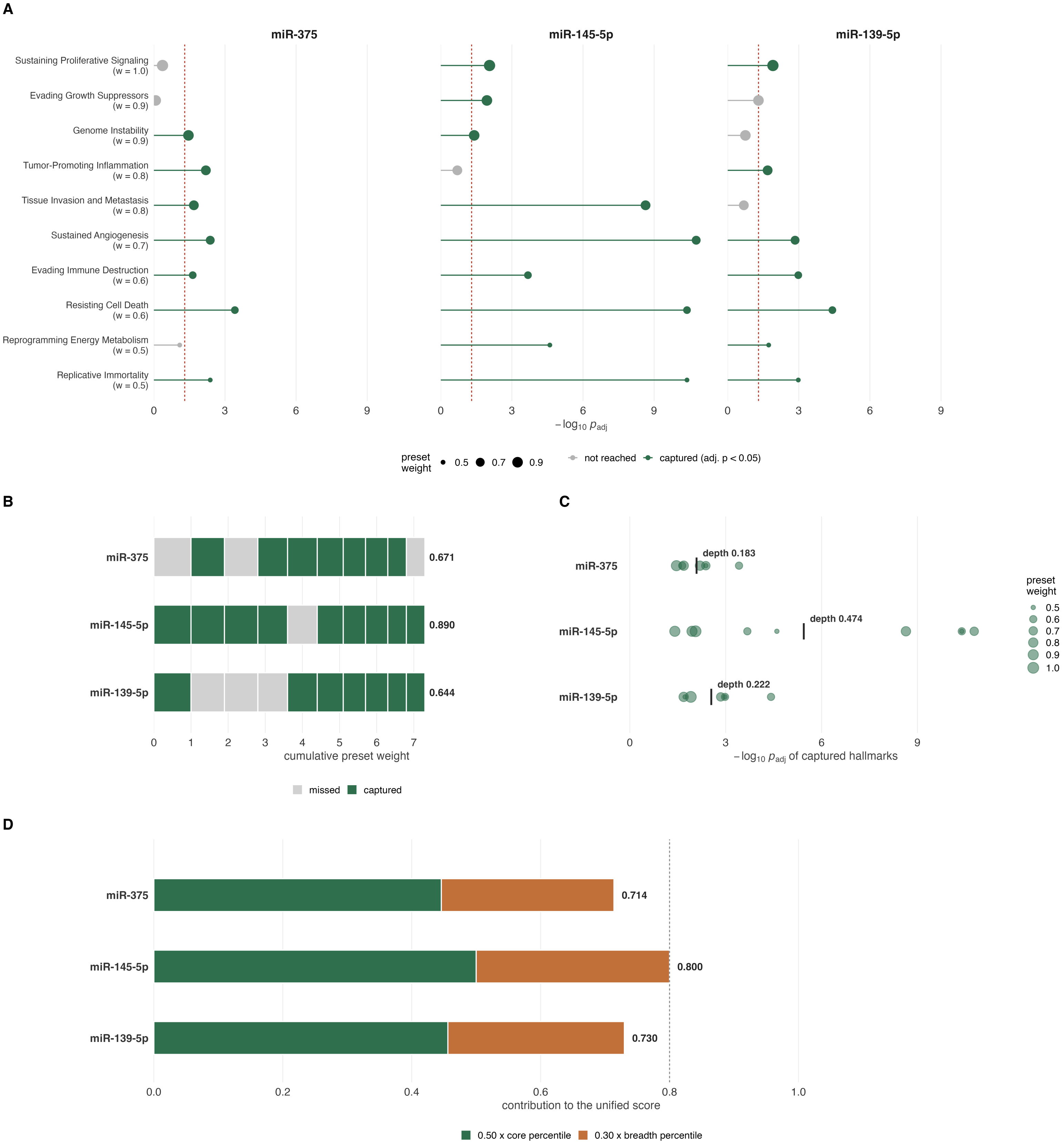

A
miR-375
miR-145-5p
miR-139-5p
Sustaining Proliferative Signaling (w = 1.0)
Evading Growth Suppressors (w = 0.9)
Genome Instability (w = 0.9)
Tumor-Promoting Inflammation (w = 0.8)
Tissue Invasion and Metastasis (w = 0.8)
Sustained Angiogenesis (w = 0.7)
Evading Immune Destruction (w = 0.6)
Resisting Cell Death (w = 0.6)
Reprogramming Energy Metabolism (w = 0.5)
Replicative Immortality (w = 0.5)
0 3 6 9
0 3 6 9
0 3 6 9
$-\log_{10} p_{adj}$
preset weight
0.5 0.7 0.9
not reached
captured (adj. p < 0.05)
B
miR-375 0.671
miR-145-5p 0.890
miR-139-5p 0.644
0 1 2 3 4 5 6 7
cumulative preset weight
missed
captured
C
miR-375 depth 0.183
miR-145-5p depth 0.474
miR-139-5p depth 0.222
0 3 6 9
$-\log_{10} p_{adj}$ of captured hallmarks
preset weight
0.5
0.6
0.7
0.8
0.9
1.0
D
miR-375 0.714
miR-145-5p 0.800
miR-139-5p 0.730
0.0 0.2 0.4 0.6 0.8 1.0
contribution to the unified score
0.50 x core percentile
0.30 x breadth percentile

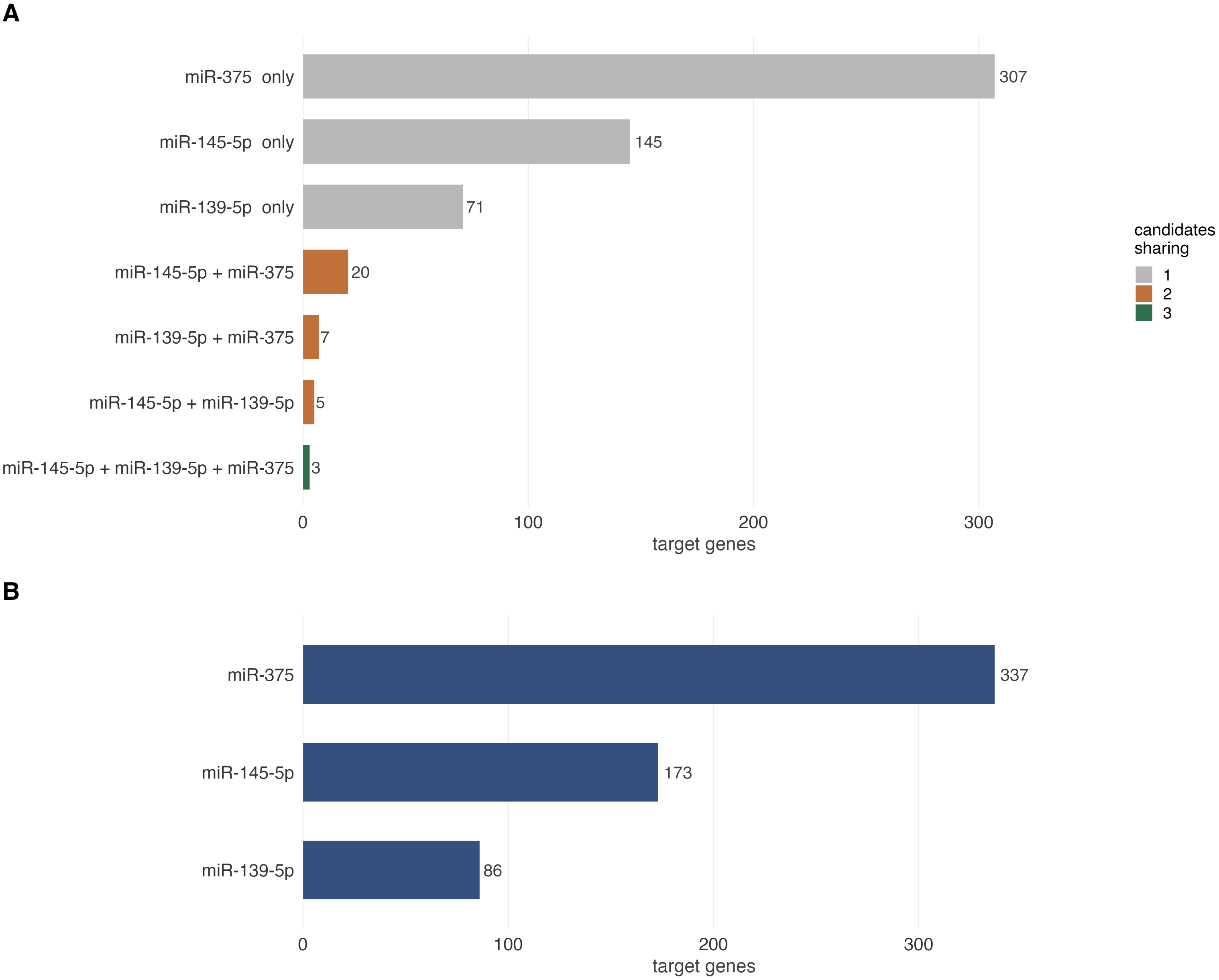

A
miR-375 only 307
miR-145-5p only 145
miR-139-5p only 71
miR-145-5p + miR-375 20
miR-139-5p + miR-375 7
miR-145-5p + miR-139-5p 5
miR-145-5p + miR-139-5p + miR-375 3
0 100 200 300
target genes
candidates sharing
1
2
3
B
miR-375 337
miR-145-5p 173
miR-139-5p 86
0 100 200 300
target genes

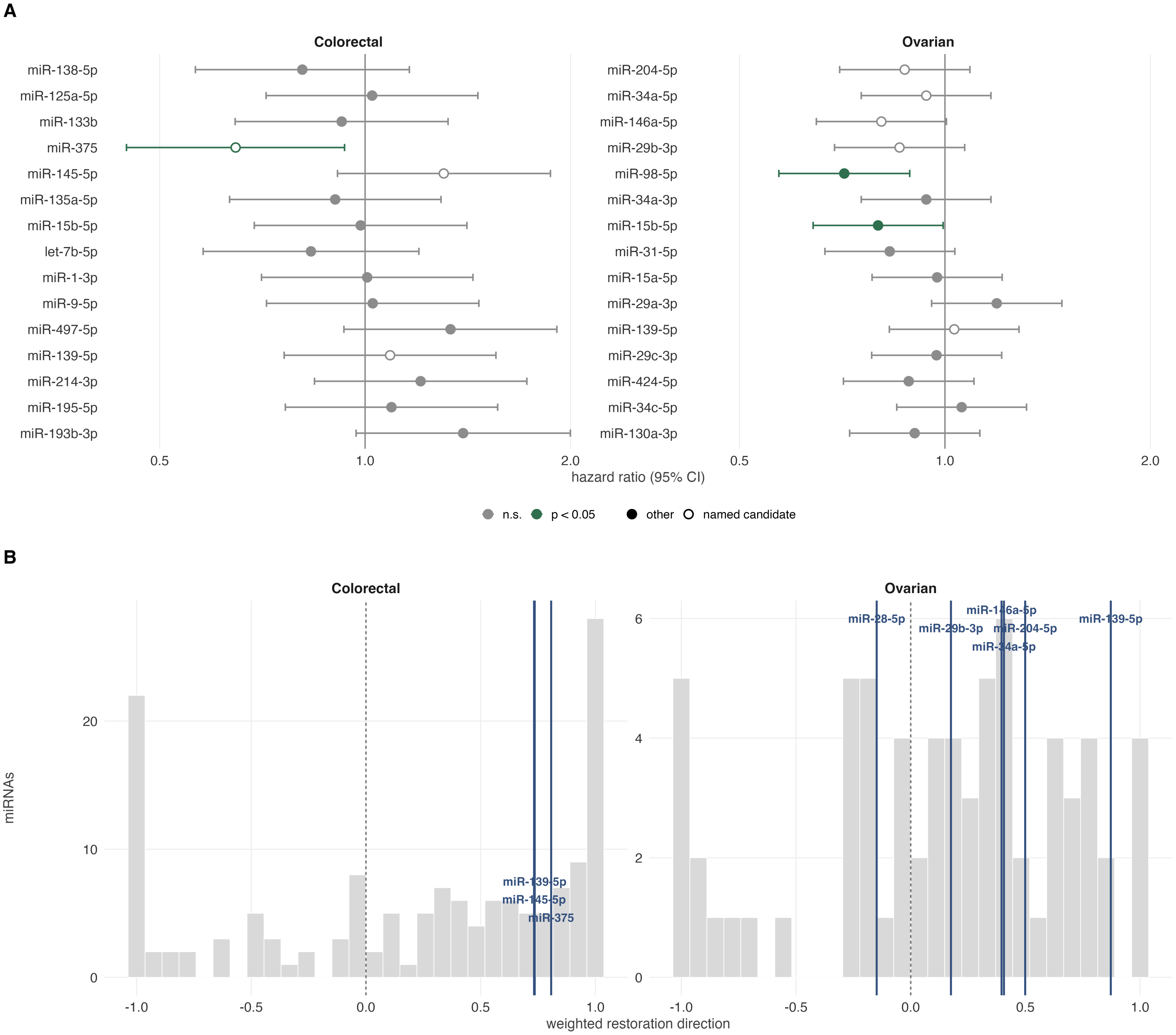

A
Colorectal
miR-138-5p
miR-125a-5p
miR-133b
miR-375
miR-145-5p
miR-135a-5p
miR-15b-5p
let-7b-5p
miR-1-3p
miR-9-5p
miR-497-5p
miR-139-5p
miR-214-3p
miR-195-5p
miR-193b-3p
0.5 1.0 2.0
Ovarian
miR-204-5p
miR-34a-5p
miR-146a-5p
miR-29b-3p
miR-98-5p
miR-34a-3p
miR-15b-5p
miR-31-5p
miR-15a-5p
miR-29a-3p
miR-139-5p
miR-29c-3p
miR-424-5p
miR-34c-5p
miR-130a-3p
0.5 1.0 2.0
hazard ratio (95% CI)
n.s.
p < 0.05
other
named candidate
B
miRNAs
Colorectal
20
10
0
miR-139-5p
miR-145-5p
miR-375
-1.0 -0.5 0.0 0.5 1.0
Ovarian
6
4
2
0
miR-28-5p
miR-29b-3p
miR-146a-5p
miR-204-5p
miR-34a-5p
miR-139-5p
-1.0 -0.5 0.0 0.5 1.0
weighted restoration direction

### Ovarian

| | core | breadth | restoration | HR | datasets | UNIFIED |
|---|---|---|---|---|---|---|
| **1. miR-204-5p** | **0.552** | **99%** | **+0.50** | **0.87** | **3** | **0.939** |
| **2. miR-34a-5p** | **0.786** | **100%** | **+0.41** | **0.94** | **4** | **0.928** |
| **3. miR-146a-5p** | **0.484** | **96%** | **+0.40** | **0.81** | **2** | **0.927** |
| **4. miR-29b-3p** | **0.482** | **97%** | **+0.18** | **0.86** | **3** | **0.899** |
| 5. miR-98-5p | 0.319 | 87% | +0.67 | 0.71 | 2 | 0.886 |
| 6. miR-34a-3p | 0.421 | 94% | +0.41 | 0.94 | 2 | 0.885 |
| 7. miR-15b-5p | 0.401 | 91% | +0.20 | 0.80 | 5 | 0.875 |
| 8. miR-31-5p | 0.319 | 89% | -0.17 | 0.83 | 2 | 0.828 |
| 9. miR-15a-5p | 0.312 | 90% | +0.32 | 0.97 | 3 | 0.810 |
| 10. miR-139-5p | 0.295 | 86% | +0.87 | 1.03 | 3 | 0.809 |
| 11. miR-29a-3p | 0.412 | 93% | +0.09 | 1.19 | 4 | 0.784 |
| 12. miR-29c-3p | 0.228 | 81% | +0.33 | 0.97 | 6 | 0.760 |
| 13. miR-424-5p | 0.198 | 83% | +0.29 | 0.89 | 4 | 0.754 |
| 14. miR-34c-5p | 0.238 | 79% | +0.63 | 1.06 | 2 | 0.750 |
| 15. miR-130a-3p | 0.186 | 84% | +0.10 | 0.90 | 2 | 0.730 |
| 16. miR-708-5p | 0.190 | 73% | +0.14 | 0.78 | 2 | 0.728 |
| 17. miR-192-5p | 0.278 | 77% | -0.24 | 0.96 | 2 | 0.723 |
| 18. miR-486-5p | 0.159 | 76% | +0.49 | 0.93 | 2 | 0.713 |
| 19. miR-193a-3p | 0.200 | 80% | +0.60 | 1.19 | 4 | 0.705 |
| 20. miR-34b-3p | 0.175 | 70% | +0.76 | 1.00 | 2 | 0.696 |
| 21. miR-100-5p | 0.218 | 71% | -0.02 | 0.95 | 6 | 0.695 |
| 22. miR-503-5p | 0.132 | 69% | +0.57 | 0.86 | 2 | 0.686 |
| 23. miR-370-3p | 0.224 | 74% | -0.57 | 1.05 | 2 | 0.660 |
| 24. miR-509-3-5p | 0.095 | 64% | +0.78 | 0.92 | 2 | 0.656 |
| 25. miR-145-3p | 0.151 | 67% | +0.61 | 1.03 | 2 | 0.655 |

### Colorectal

| | core | breadth | restoration | HR | datasets | UNIFIED |
|---|---|---|---|---|---|---|
| 1. miR-138-5p | 0.242 | 96% | +0.58 | 0.81 | 9 | 0.928 |
| 2. miR-125a-5p | 0.214 | 97% | +0.96 | 1.02 | 13 | 0.909 |
| 3. miR-133b | 0.195 | 93% | +0.81 | 0.92 | 15 | 0.898 |
| **4. miR-375** | **0.123** | **89%** | **+0.81** | **0.65** | **11** | **0.883** |
| **5. miR-145-5p** | **0.422** | **100%** | **+0.73** | **1.30** | **20** | **0.881** |
| 6. miR-135a-5p | 0.135 | 90% | +0.87 | 0.90 | 4 | 0.866 |
| 7. miR-15b-5p | 0.187 | 97% | +0.14 | 0.98 | 3 | 0.865 |
| 8. let-7b-5p | 0.170 | 93% | +0.10 | 0.83 | 6 | 0.863 |
| 9. miR-1-3p | 0.172 | 92% | +0.62 | 1.01 | 18 | 0.863 |
| 10. miR-9-5p | 0.176 | 95% | +0.47 | 1.03 | 7 | 0.859 |
| 11. miR-497-5p | 0.235 | 98% | +0.53 | 1.33 | 19 | 0.853 |
| 12. miR-214-3p | 0.191 | 95% | +0.67 | 1.21 | 7 | 0.846 |
| **13. miR-139-5p** | **0.143** | **91%** | **+0.74** | **1.09** | **19** | **0.839** |
| 14. miR-195-5p | 0.159 | 94% | +0.40 | 1.09 | 22 | 0.832 |
| 15. miR-193b-3p | 0.274 | 99% | -0.09 | 1.39 | 6 | 0.828 |
| 16. miR-125b-5p | 0.235 | 99% | +0.05 | 1.40 | 12 | 0.826 |
| 17. miR-486-5p | 0.057 | 83% | +0.94 | 0.82 | 11 | 0.824 |
| 18. miR-133a-3p | 0.122 | 89% | +0.61 | 1.05 | 17 | 0.817 |
| 19. miR-30a-5p | 0.143 | 91% | +0.11 | 1.02 | 15 | 0.817 |
| 20. miR-378a-3p | 0.053 | 81% | +0.76 | 0.79 | 15 | 0.803 |
| 21. miR-30a-3p | 0.075 | 84% | +0.90 | 1.02 | 15 | 0.801 |
| 22. miR-132-3p | 0.078 | 87% | +0.23 | 0.92 | 6 | 0.795 |
| 23. miR-455-3p | 0.080 | 86% | -0.02 | 0.86 | 7 | 0.794 |
| 24. miR-145-3p | 0.094 | 88% | +0.91 | 1.30 | 11 | 0.791 |
| 25. miR-326 | 0.107 | 87% | +0.83 | 1.27 | 4 | 0.788 |

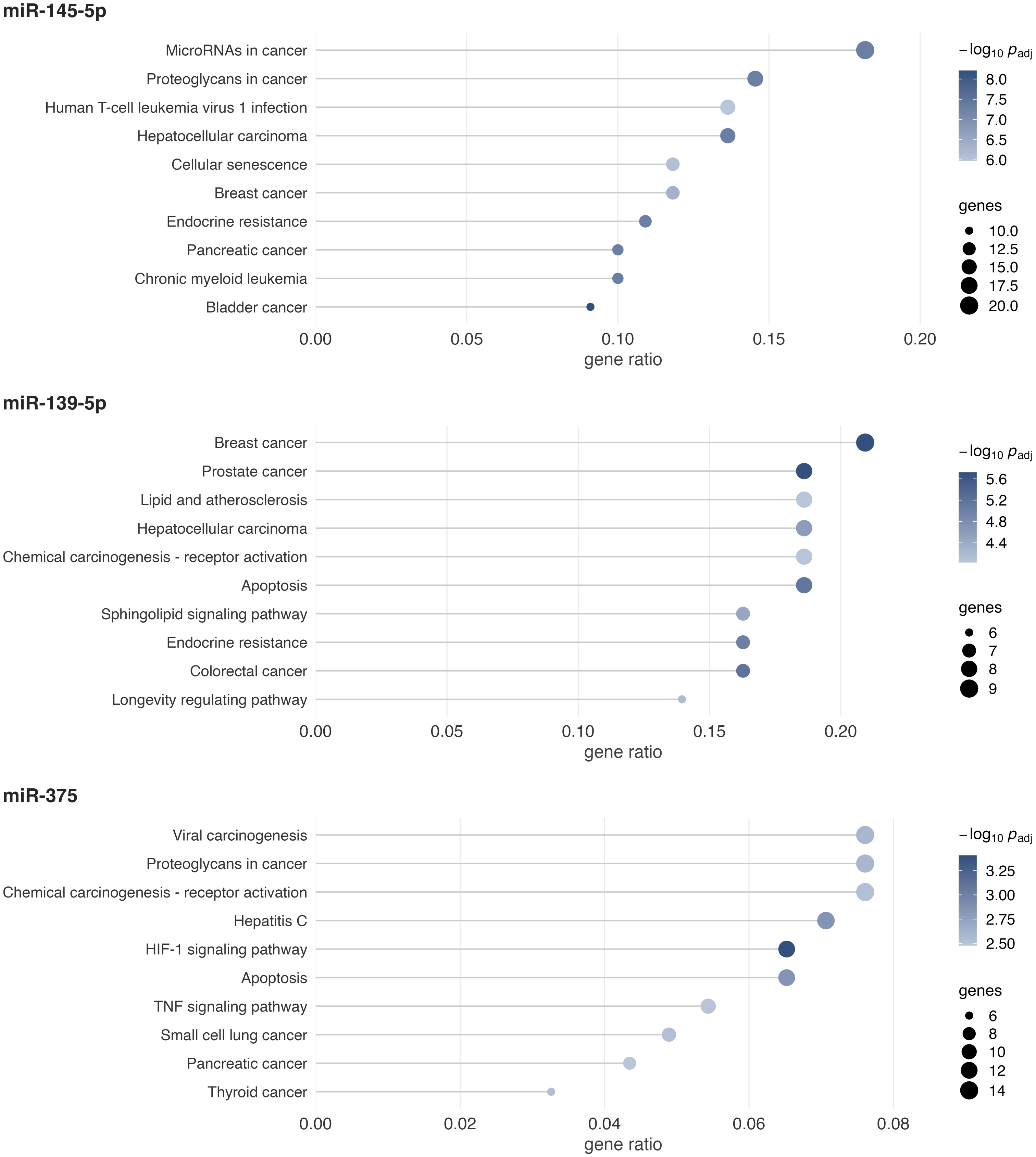

miR-145-5p
MicroRNAs in cancer
Proteoglycans in cancer
Human T-cell leukemia virus 1 infection
Hepatocellular carcinoma
Cellular senescence
Breast cancer
Endocrine resistance
Pancreatic cancer
Chronic myeloid leukemia
Bladder cancer
0.00 0.05 0.10 0.15 0.20
gene ratio
$-\log_{10} p_{adj}$
8.0
7.5
7.0
6.5
6.0
genes
10.0
12.5
15.0
17.5
20.0
miR-139-5p
Breast cancer
Prostate cancer
Lipid and atherosclerosis
Hepatocellular carcinoma
Chemical carcinogenesis - receptor activation
Apoptosis
Sphingolipid signaling pathway
Endocrine resistance
Colorectal cancer
Longevity regulating pathway
0.00 0.05 0.10 0.15 0.20
gene ratio
$-\log_{10} p_{adj}$
5.6
5.2
4.8
4.4
genes
6
7
8
9
miR-375
Viral carcinogenesis
Proteoglycans in cancer
Chemical carcinogenesis - receptor activation
Hepatitis C
HIF-1 signaling pathway
Apoptosis
TNF signaling pathway
Small cell lung cancer
Pancreatic cancer
Thyroid cancer
0.00 0.02 0.04 0.06 0.08
gene ratio
$-\log_{10} p_{adj}$
3.25
3.00
2.75
2.50
genes
6
8
10
12
14

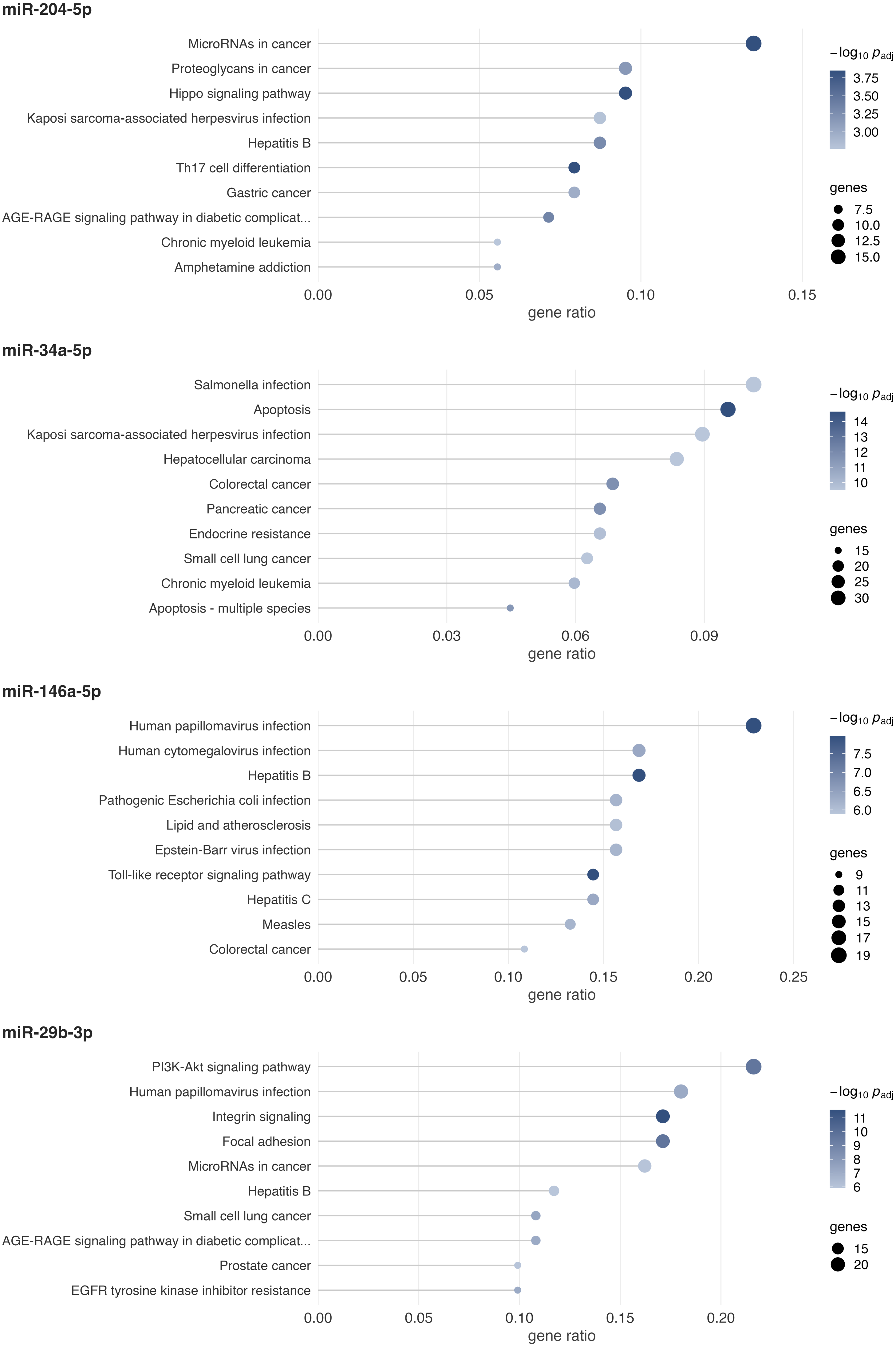

miR-204-5p
MicroRNAs in cancer
Proteoglycans in cancer
Hippo signaling pathway
Kaposi sarcoma-associated herpesvirus infection
Hepatitis B
Th17 cell differentiation
Gastric cancer
AGE-RAGE signaling pathway in diabetic complicat...
Chronic myeloid leukemia
Amphetamine addiction
0.00 0.05 0.10 0.15
gene ratio
$-\log_{10} p_{adj}$
3.75
3.50
3.25
3.00
genes
7.5
10.0
12.5
15.0

miR-34a-5p
Salmonella infection
Apoptosis
Kaposi sarcoma-associated herpesvirus infection
Hepatocellular carcinoma
Colorectal cancer
Pancreatic cancer
Endocrine resistance
Small cell lung cancer
Chronic myeloid leukemia
Apoptosis - multiple species
0.00 0.03 0.06 0.09
gene ratio
$-\log_{10} p_{adj}$
14
13
12
11
10
genes
15
20
25
30

miR-146a-5p
Human papillomavirus infection
Human cytomegalovirus infection
Hepatitis B
Pathogenic Escherichia coli infection
Lipid and atherosclerosis
Epstein-Barr virus infection
Toll-like receptor signaling pathway
Hepatitis C
Measles
Colorectal cancer
0.00 0.05 0.10 0.15 0.20 0.25
gene ratio
$-\log_{10} p_{adj}$
7.5
7.0
6.5
6.0
genes
9
11
13
15
17
19

miR-29b-3p
PI3K-Akt signaling pathway
Human papillomavirus infection
Integrin signaling
Focal adhesion
MicroRNAs in cancer
Hepatitis B
Small cell lung cancer
AGE-RAGE signaling pathway in diabetic complicat...
Prostate cancer
EGFR tyrosine kinase inhibitor resistance
0.00 0.05 0.10 0.15 0.20
gene ratio
$-\log_{10} p_{adj}$
11
10
9
8
7
6
genes
15
20

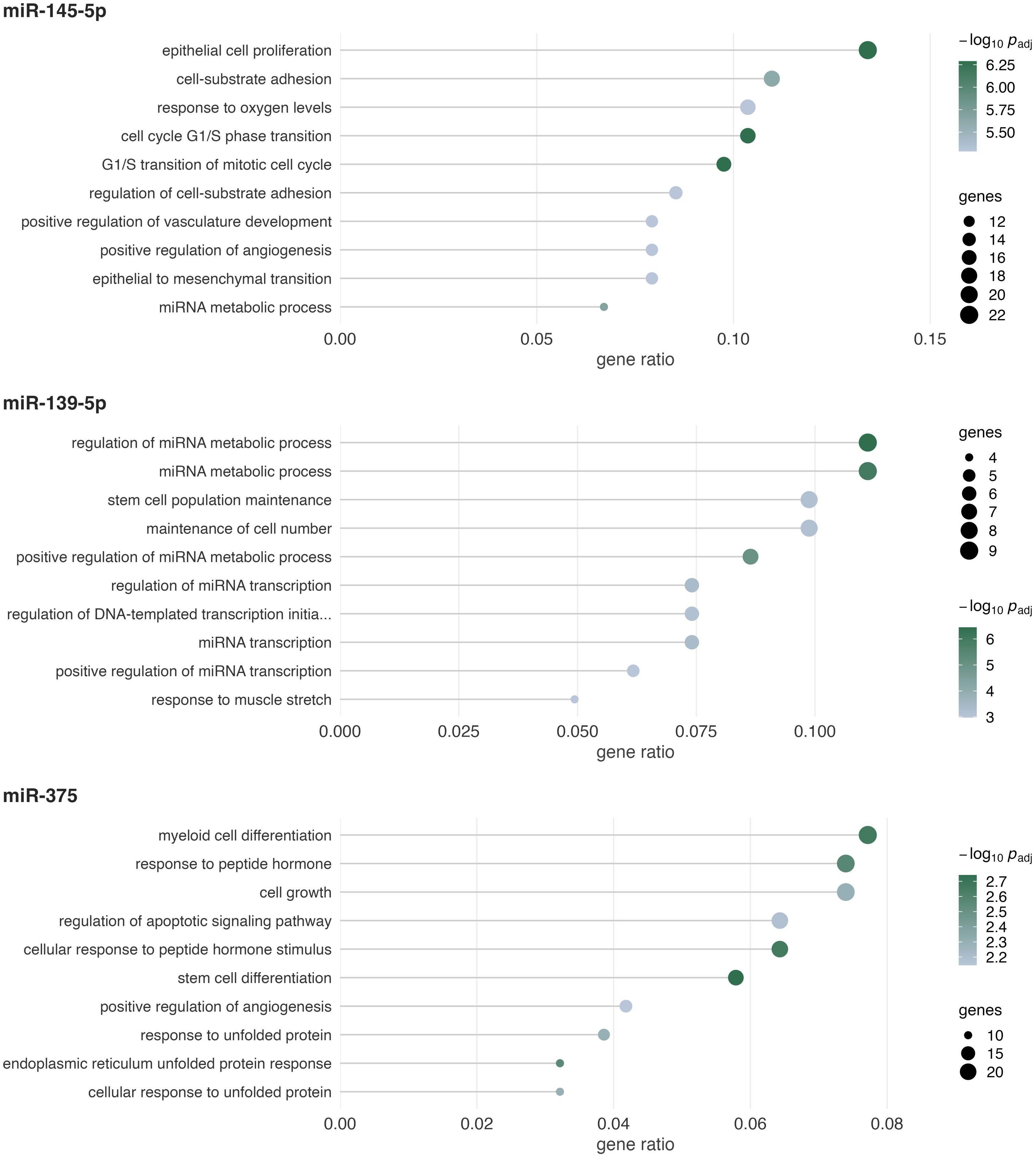

miR-145-5p
epithelial cell proliferation
cell-substrate adhesion
response to oxygen levels
cell cycle G1/S phase transition
G1/S transition of mitotic cell cycle
regulation of cell-substrate adhesion
positive regulation of vasculature development
positive regulation of angiogenesis
epithelial to mesenchymal transition
miRNA metabolic process
0.00 0.05 0.10 0.15
gene ratio
$-\log_{10} p_{adj}$
6.25
6.00
5.75
5.50
genes
12
14
16
18
20
22
miR-139-5p
regulation of miRNA metabolic process
miRNA metabolic process
stem cell population maintenance
maintenance of cell number
positive regulation of miRNA metabolic process
regulation of miRNA transcription
regulation of DNA-templated transcription initia...
miRNA transcription
positive regulation of miRNA transcription
response to muscle stretch
0.000 0.025 0.050 0.075 0.100
gene ratio
genes
4
5
6
7
8
9
$-\log_{10} p_{adj}$
6
5
4
3
miR-375
myeloid cell differentiation
response to peptide hormone
cell growth
regulation of apoptotic signaling pathway
cellular response to peptide hormone stimulus
stem cell differentiation
positive regulation of angiogenesis
response to unfolded protein
endoplasmic reticulum unfolded protein response
cellular response to unfolded protein
0.00 0.02 0.04 0.06 0.08
gene ratio
$-\log_{10} p_{adj}$
2.7
2.6
2.5
2.4
2.3
2.2
genes
10
15
20

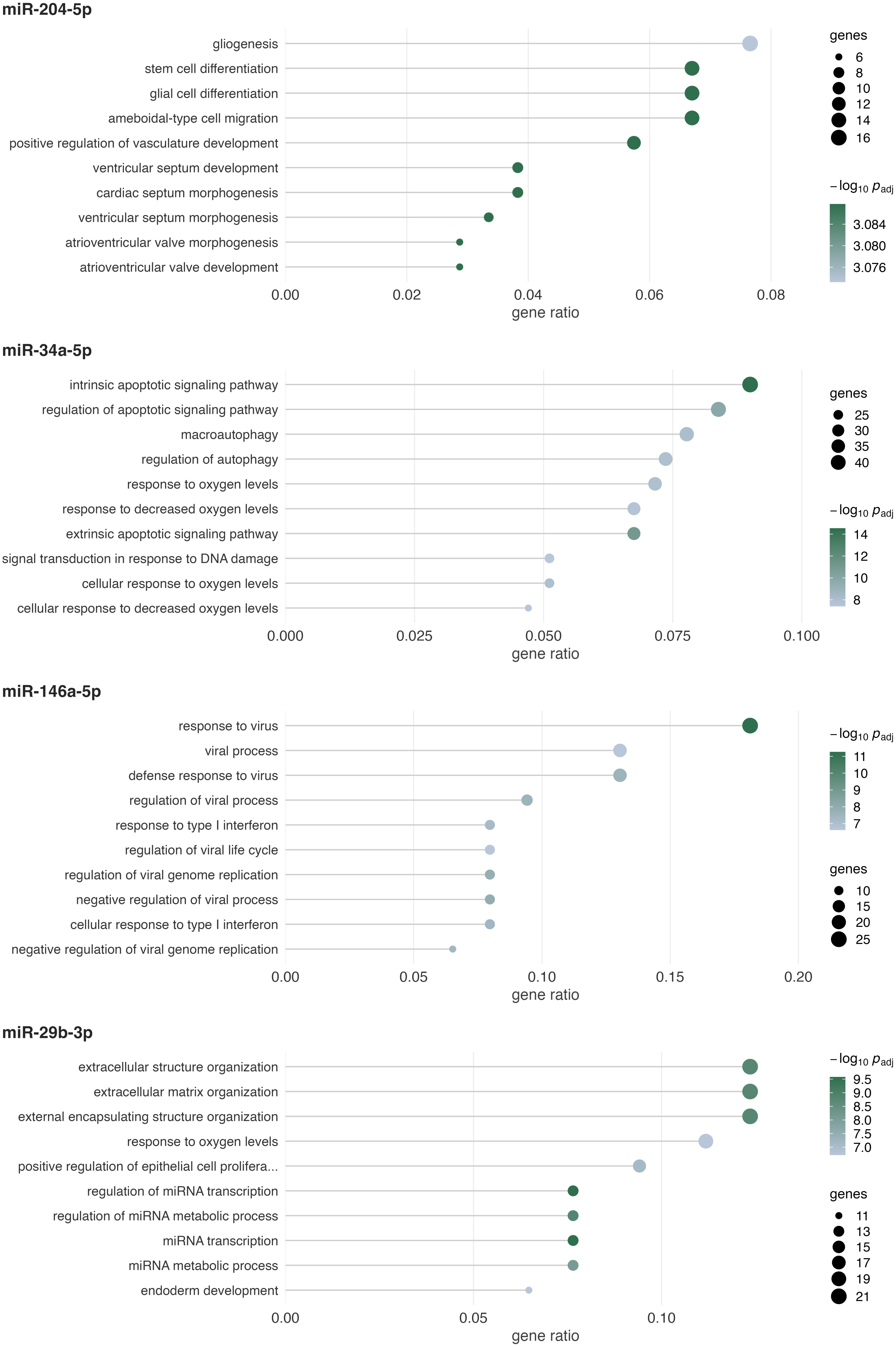

miR-204-5p
gliogenesis
stem cell differentiation
glial cell differentiation
ameboidal-type cell migration
positive regulation of vasculature development
ventricular septum development
cardiac septum morphogenesis
ventricular septum morphogenesis
atrioventricular valve morphogenesis
atrioventricular valve development
0.00 0.02 0.04 0.06 0.08
gene ratio
genes
6
8
10
12
14
16
$-\log_{10} p_{adj}$
3.084
3.080
3.076
miR-34a-5p
intrinsic apoptotic signaling pathway
regulation of apoptotic signaling pathway
macroautophagy
regulation of autophagy
response to oxygen levels
response to decreased oxygen levels
extrinsic apoptotic signaling pathway
signal transduction in response to DNA damage
cellular response to oxygen levels
cellular response to decreased oxygen levels
0.000 0.025 0.050 0.075 0.100
gene ratio
genes
25
30
35
40
$-\log_{10} p_{adj}$
14
12
10
8
miR-146a-5p
response to virus
viral process
defense response to virus
regulation of viral process
response to type I interferon
regulation of viral life cycle
regulation of viral genome replication
negative regulation of viral process
cellular response to type I interferon
negative regulation of viral genome replication
0.00 0.05 0.10 0.15 0.20
gene ratio
$-\log_{10} p_{adj}$
11
10
9
8
7
genes
10
15
20
25
miR-29b-3p
extracellular structure organization
extracellular matrix organization
external encapsulating structure organization
response to oxygen levels
positive regulation of epithelial cell prolifera...
regulation of miRNA transcription
regulation of miRNA metabolic process
miRNA transcription
miRNA metabolic process
endoderm development
0.00 0.05 0.10
gene ratio
$-\log_{10} p_{adj}$
9.5
9.0
8.5
8.0
7.5
7.0
genes
11
13
15
17
19
21
