## Supplementary Figure Legends for "An *in-silico* pipeline for miRNA therapeutic identification, ranking and functional assessment in solid tumour cancers"

### Supplementary figures

**Supplementary Figure S1. Composition of the dbDEMC data. (A)** Tumour and normal sample numbers for each dataset contributing to the colorectal and ovarian analyses; point size is the number of miRNAs assayed. **(B)** Experiments excluded, by reason. **(C)** Number of independent datasets in which each miRNA in the gated pool was measured.

**Supplementary Figure S2. The dbDEMC ovarian datasets and their overlap. (A)** miRNAs reported for each of the eight dbDEMC ovarian datasets used in Stage 1, with sample size (n, tumour plus normal) and the number of miRNAs on the platform in brackets; the dark segment is the number that entered the gated candidate pool. For GSE47841 and GSE83693, which each have two experiments, the miRNAs from both are combined. **(B)** Number of miRNAs shared by each pair of datasets; colour is the overlap coefficient (shared miRNAs divided by the size of the smaller set). **(C)** The 18 largest intersections: each bar is the number of miRNAs reported by exactly the datasets marked below it. **(D)** Number of datasets that report each miRNA.

**Supplementary Figure S3. Tumour expression threshold at Stage 3. (A)** Distribution of median tumour expression (OncoDB) of validated target genes for colorectal and ovarian cancer. The red dashed line is the OncoDB floor (1.0) and the green line the median $\geq 10$ threshold. **(B)** Share of validated target genes on the floor, below 5, below 10 (excluded) and retained ($\geq 10$). **(C)** Share of rows in the original fold-change filter with a censored log2FC (normal median on the floor) or a censored FDR.

**Supplementary Figure S4. Sensitivity to the Stage 3 expression filter.** Results under three forms of the filter: log2FC $> 1$, FDR plus median expression plus direction, and median expression only (current). **(A)** Target genes reaching Stage 4. **(B)** Share of scored miRNAs with core score $= 0$. **(C)** Percentile position of the named candidates under each filter; labels are ranks. **(D)** Rank under the original filter against rank under the current filter for all miRNAs (dotted line, equal rank; Spearman $\rho = 0.73$ colorectal, 0.79 ovarian).

**Supplementary Figure S5. Hallmark gene-set size and weighting. (A)** Share of miRNAs reaching adjusted $P < 0.05$ for each hallmark against gene-set size (Spearman $\rho = -0.72$ colorectal, $-0.65$ ovarian). **(B)** The same share against the hallmark weight in the tissue preset; point size is gene-set size.

**Supplementary Figure S6. Leave-one-dataset-out robustness.** Stage 1 was repeated with each dataset removed in turn. **(A)** Ovarian candidates (columns are the dataset removed); red cells mark a candidate that no longer passes and the reason (fewer than two datasets, median log2FC or FDR). **(B)** As A for the colorectal candidates over 34 deletions. **(C)** Margin to the filter: grey point is the observed median log2FC and the green or red point the value under the most damaging single deletion (number of datasets in brackets; † marks candidates that fail under some deletion).

**Supplementary Figure S7. How the colorectal candidates reach their Tier 1 score. (A)** Enrichment (−log10 adjusted P) of each hallmark for the three candidates; green points are significant (adjusted $P < 0.05$, red dotted line) and grey points are not reached. Rows are ordered by hallmark weight (w), and point size is the weight. **(B)** Hallmark weight captured (green) and missed (grey) out of the total weight of 7.3; the value at the right is coverage (captured weight divided by 7.3). **(C)** Enrichment of the captured hallmarks; the black tick is the weighted mean and the value is the depth score derived from it. **(D)** Tier 1 contribution built from the core percentile (0.50 ×) and the breadth percentile (0.30 ×); the value at the right is the Tier 1 total and the dotted line marks the Tier 1 maximum of 0.80.

**Supplementary Figure S8. Target overlap between the colorectal candidates. (A)** Number of validated, expressed target genes unique to each candidate and shared between two or three (558 genes in total). **(B)** Total retained target genes for each candidate.

**Supplementary Figure S9. Tier 2 evidence in full. (A)** Hazard ratios (95% CI) from TCGA Cox models for the 15 top-ranked miRNAs in each pool; open circles are the named candidates and green marks $p < 0.05$. **(B)** Distribution of weighted restoration direction across each pool, with candidates marked.

**Supplementary Figure S10. Top 25 rankings.** The 25 top-ranked miRNAs in each tissue (ovarian left, colorectal right) with the core score, breadth percentile, restoration direction, hazard ratio, number of datasets and unified score. The named candidates are shaded and in bold.

**Supplementary Figure S11. KEGG pathway enrichment of the colorectal candidates.** KEGG pathways with adjusted $P < 0.05$ among the retained targets of miR-375, miR-145-5p and miR-139-5p (one panel each; the ten most significant are shown). The x axis is the gene ratio, point size is the number of genes and shading is −log10 adjusted P.

**Supplementary Figure S12. KEGG pathway enrichment of the ovarian candidates.** As Supplementary Fig. S11 for miR-204-5p, miR-34a-5p, miR-146a-5p and miR-29b-3p.

**Supplementary Figure S13. GO biological process enrichment of the colorectal candidates.** As Supplementary Fig. S11 for GO biological process terms. A candidate with no significant term is drawn as an empty panel.

**Supplementary Figure S14. GO biological process enrichment of the ovarian candidates.** As Supplementary Fig. S13 for the four leading ovarian candidates.

**Supplementary Figure S15. KEGG pathway maps.** Native KEGG maps (pathview) for each miRNA and enriched pathway (82 maps), with that miRNA’s retained targets coloured; a second set colours each targeted gene by Cancer Gene Census class (oncogene, dual-role, tumour suppressor, other).

Supplementary Table S1. dbDEMC experiments used and excluded. Spreadsheet with four sheets listing every dbDEMC 3.0 experiment considered at Stage 1, for ovarian cancer (“Ovarian used”, 10 experiments from 8 source datasets; “Ovarian excluded”, 15 experiments) and colorectal cancer (“Colorectal used”, 45 experiments from 34 source datasets; “Colorectal excluded”, 50 experiments). For each experiment the used sheets give the dbDEMC experiment and source dataset identifiers, cancer type and subtype, experimental design, case and control descriptions, case, control and total sample numbers, number of miRNAs reported and number reported up- and down-regulated, quantification software, GEO platform, instrument and PubMed identifier. The excluded sheets give the same identifying fields plus the reason for exclusion (blood, exosome, cell-line, metastasis, treatment, tumour grade, outcome or subtype contrast, that is, not a tumour-versus-normal tissue design). Experiments from the same source dataset were collapsed to one record per dataset before the Stage 1 combination.

Supplementary Table S2. Literature screen of the 149 colorectal miRNAs. Spreadsheet with two sheets underlying the literature annotation shown in Fig. 2B. “Summary_per_miRNA” lists the 92 of 149 colorectal miRNAs with at least one relevant paper, with unified-score rank, evidence category (validated preclinical tumour suppressor, reported tumour-suppressive on indirect or review evidence only, conflicting reports, or oncogenic report in colorectal cancer), the numbers of primary tumour-suppressive, primary oncogenic and review tumour-suppressive papers, and the PubMed identifiers. “Sources_per_paper” lists the 233 individual papers with PubMed identifier, citation, title, DOI, whether the miRNA arm was specified in the abstract, article type, the abstract sentence supporting the label (TS, tumour suppressor; ONCO, oncogenic; BOTH; or manual, classified by hand) and review status.
