## Supplementary Results and Methods for "An *in-silico* pipeline for miRNA therapeutic identification, ranking and functional assessment in solid tumour cancers"

### Supplementary Methods

#### Data sources

Differentially expressed miRNA lists were obtained from dbDEMC 3.0 [1]. Only human (Homo sapiens), primary-tissue experiments with the design “cancer vs normal” were used for colorectal cancer (colon cancer and colorectal cancer annotations) and ovarian cancer. Experiments on blood, exosomes, body fluids, cell lines, metastasis, treatment response, tumour grade or subtype were excluded because they do not test whether a miRNA is lost in tumour tissue (Supplementary Fig. S1B). No minimum assay size was applied, so that targeted-panel studies could contribute for the miRNAs they measure. A full list of the dbDEMC experiments used and excluded is given in Supplementary Table S1.

#### Candidate miRNA selection (Stage 1)

dbDEMC experiments derived from the same source dataset share a control group and are not independent. Within each miRNA, experiments were therefore collapsed to a single record per source dataset, keeping the experiment with the largest total sample size, so that each dataset contributes one vote. For each miRNA and dataset, a signed z-score was calculated from the reported P value and the direction of the log2 fold change:

$$z_i = \text{sign}(\text{log2FC}_i) \cdot \Phi^{-1}(1 - p_i / 2)$$

Z-scores were combined across the $k$ datasets in which the miRNA was measured using Stouffer’s weighted method, with weights proportional to the square root of the total sample size of each dataset:

$$Z = \Sigma w_i z_i / \sqrt{(\Sigma w_i^2)}, \quad w_i = \sqrt{(n_{case,i} + n_{control,i})}$$

The two-sided combined P value was adjusted across miRNAs by the Benjamini–Hochberg procedure. A miRNA entered the candidate pool only if it satisfied all of four criteria: it was measured in at least two independent datasets; its median log2 fold change across datasets was below $-1$; its combined Z-score was negative with a Benjamini–Hochberg adjusted P value $< 0.05$; and the number of datasets in which it was significantly down-regulated (log2 fold change $< -1$ and adjusted $P < 0.05$) was at least the number in which it was significantly up-regulated (log2 fold change $> 1$ and adjusted $P < 0.05$).

The last criterion is a direction-consensus gate, which removes miRNAs that are up-regulated in tumours, since re-introducing such a miRNA would contradict the premise of restoration therapy. The criteria are quantitative and applied identically to every miRNA; no user-curated exclusion list is used. The candidate pools contained 149 colorectal and 71 ovarian miRNAs. One ovarian miRNA (hsa-miR-1258) had no experimentally validated target and was not scored, leaving 70.

### Target finding and expression filtering (Stages 2 and 3)

Experimentally validated miRNA–target interactions were retrieved through the multiMiR package [2] from miRecords [3] and miRTarBase [4]. Records marked as non-functional interactions were discarded. Sequence-based predictions were not used. The output of this stage is a table of miRNA–target pairs with their evidence type.

Targets were then filtered on the median mRNA expression recorded in OncoDB [5] for the relevant cancer type, using the tumour-sample median of the matched tumour–normal table (TCGA-OV with GTEx normals for ovarian; TCGA-COAD for colorectal). A target gene g was retained if

$$M_g(\text{cancer}) \geq 10$$

where $M_g(\text{cancer})$ is the median tumour expression of gene g. OncoDB values have a floor of 1.0, which denotes expression at or below the detection limit, and a median of 10 lies well above both this floor and the transcriptome median (Supplementary Fig. S3). No fold-change or significance requirement was applied, because the question asked of a target is whether it is expressed in the cancer at a level at which its repression could matter, not whether it differs from normal tissue. The restoration direction of the targets is assessed separately (Tier 2).

### Hallmark enrichment (Stage 4)

Hallmark enrichment was implemented as over-representation analysis using the enricher function of clusterProfiler [6] against the Menyhart hallmark gene sets [7], run separately for each miRNA on its retained targets. The background was the union of genes across the hallmark sets (6,764 genes). For a miRNA with $n$ retained targets inside the background, of which $k$ falls in a hallmark gene set of size $K$, the one-sided hypergeometric P value is

$$p = \Sigma_{i=k}^{min(n,K)} [C(K,i) \cdot C(N-K, n-i)] / C(N,n)$$

where $N = 6,764$. P values were adjusted by the Benjamini–Hochberg procedure across the ten hallmarks tested for each miRNA, and a hallmark was called significant at adjusted $P < 0.05$. Because correction is applied within each miRNA, it does not control the false discovery rate across the miRNA pool. The gene sets differ more than ten-fold in size (Table 1), and larger sets are intrinsically harder to be over-represented in (Supplementary Fig. S5).

Hallmark gene-set sizes and the tissue-matched weights $w_h$ are given in Table 1 of the main text.

### Tier 1 scoring

Let $S$ be the set of hallmarks significant for a miRNA and $E_h = -log10(p_{adj,h})$ the evidence for hallmark $h$ (where the adjusted P value underflowed to zero, $E_h$ was set to the largest finite value for that miRNA plus one). Coverage is the weighted fraction of hallmark space that the miRNA’s targets significantly enrich, depth is the weighted mean evidence over significant hallmarks min–max scaled across the pool, and the core score is their product, so it is zero when no hallmark is significant:

$$\text{Coverage} = \Sigma_{h \in S} w_h / \Sigma_{h=1..10} w_h$$

$$\text{Depth}_{raw} = \Sigma_{h \in S} w_h E_h / \Sigma_{h \in S} w_h; \text{Depth} = (\text{Depth}_{raw} - \min) / (\max - \min)$$

$$\text{Core} = \text{Coverage} \times \text{Depth}$$

with $\text{Depth}_{raw} = 0$ when $S$ is empty. The core score gives no credit to a miRNA whose targets are modestly enriched across many hallmarks without any single hallmark reaching significance. Breadth captures that pattern. Raw P values across the ten hallmarks were combined by Fisher’s method,

$$F = -2 \Sigma_h \ln p_h$$

and each miRNA’s $F$ was converted to its empirical percentile within the pool of the same cancer type. The empirical distribution is used instead of the theoretical $\chi^2$ null because hallmark gene sets overlap, so the hallmark P values are positively correlated and the theoretical null would be anti-conservative. Breadth is therefore relative to the pool and is not a universal P value.

### Tier 2 scoring: restoration direction

Validated targets were classified against the COSMIC Cancer Gene Census [8] as oncogenes, tumour suppressors, dual-role genes or unclassified. Each target was weighted by the product of its miRTarBase support confidence $c_g$ and its disease-context expression evidence $e_g$, where $c_g = 3$ for Functional MTI, 1.5 for Functional MTI (Weak) and 1 otherwise, and

$$e_g = |\log2FC_g| \times \min(-\log10 FDR_g, 50); \omega_g = c_g \cdot e_g$$

with $e_g = 0.1$ where either value was unavailable. The log2 fold change and FDR are taken from OncoDB. The restoration direction of a miRNA is then

$$R = (\Sigma_{g \in Onc} \omega_g - \Sigma_{g \in TSG} \omega_g) / (\Sigma_{g \in Onc} \omega_g + \Sigma_{g \in TSG} \omega_g)$$

so that $R = +1$ indicates that the miRNA’s classified targets are predominantly oncogenes (favourable for restoration) and $R = -1$ that they are predominantly tumour suppressors (unfavourable). Dual-role and unclassified genes do not contribute, and $R = 0$ where no target is classified.

### Tier 2 scoring: survival

Overall survival associations were estimated from TCGA [9]: TCGA-OV for ovarian cancer (primary tumours, $n = 517$) and TCGA-COAD and TCGA-READ combined for colorectal cancer. For each miRNA, mature-miRNA expression (reads per million mapped miRNA reads, summed across precursor loci) was dichotomised at the cohort median, and a univariate Cox proportional-hazards model [10] was fitted, $h(t \mid x) = h0(t) \exp(\beta x)$, $HR = e^\beta$, where $x = 1$ for high and 0 for low expression. A hazard ratio below 1 indicates that higher miRNA expression is associated with longer survival, the direction expected for a restoration candidate. miRNAs with fewer than 20 evaluable patients were not scored, and a miRNA without a hazard ratio was assigned the neutral 0.5 percentile and flagged (33 of 149 colorectal and 8 of 70 ovarian miRNAs).

### Unified score

Each component was converted to its rank position within the pool of the same cancer type, using average ranks for ties:

$$P(x) = (\text{rank}(x) - 1) / (n - 1)$$

where $n$ is the pool size (149 colorectal, 70 ovarian). miRNAs were ranked on

$$U = 0.50\ P(\text{Core}) + 0.30\ \text{Breadth} + 0.10\ P(R) + 0.10\ P(-HR)$$

Tier 1 (hallmark evidence) therefore carries 80% of the score and Tier 2 (restoration direction and survival) 20%. Tier 2 is weighted lower because median-split survival analysis discards information and has reduced power. miRNAs tied at a core score of zero share a core percentile, which gives them a non-zero unified score.

### Functional enrichment (Stage 6)

For candidates taken forward, the retained targets were converted to Entrez identifiers and tested for over-representation of Gene Ontology Biological Process terms (enrichGO) and KEGG pathways (enrichKEGG) with clusterProfiler [6], using the default background of annotated human genes and Benjamini–Hochberg adjustment. Terms with adjusted $P < 0.05$ were considered significant. Hallmark enrichment (Tier 1) and GO/KEGG enrichment therefore use different background universes. KEGG pathway maps were drawn with pathview.

### Sensitivity and robustness analyses

To test whether the results depended on the Stage 3 expression filter, the hallmark analysis and Tier 1 scoring were rerun under three forms of the filter (a log2 fold change > 1 filter, an interim FDR, median-expression and direction filter, and the current median-expression filter), and rank agreement was measured by Spearman correlation. To test whether candidate selection depended on any single dataset, Stage 1 was repeated with each dataset removed in turn, and each named candidate was checked against the filter.

### Cell culture, transfection, viability and Western blotting

To further validate the therapeutic potential of selected miRNAs, in vitro experiments were conducted in two HGSOC cell line models, SKOV-3wt and OVCAR-3wt. These models represent epithelial derived HGSOC, with OVCAR-3wt exhibiting a more aggressive phenotype. SKOV-3 (Axis Bioservices Ltd, Coleraine, UK) cells were seeded on black walled, 96 well plates (Ibidi GmbH, Munich, Germany, Cat.No: 89626) at a density of 1000 cells per well in McCoys 5A culture media (Thermofisher, Waltham, MA, Cat.No: 16600082), supplemented with FBS (10% v/v) (Thermofisher, Waltham, MA, Cat.No: 4919346) and Pen/Strep (1% v/v) (Thermofisher, Waltham, MA, Cat.No: 11548876) and incubated under typical cell culture conditions (37°C, 5% $CO_2$). OVCAR-3wt (Axis

Bioservices Ltd, Coleraine, UK) cells were seeded on a black walled, 96 well plates at a density of 1000 cells per well in PMI1640 supplemented with FBS (20% v/v) and Pen/Strep (1% v/v) and incubated under typical cell culture conditions (37°C, 5% CO2).

To assess the effects of miRNA treatment on cell growth and survival, cell viability was measured using the RealTime-Glo™ MT Cell Viability Assay (Promega). Cells were seeded into white opaque 96-well plates and allowed to adhere for 24 h prior to transfection. Cells were transfected with selected miRNAs using HiPerfect transfection reagent (Qiagen) and treated with a range of miRNA concentrations to evaluate dose-dependent responses and identify a therapeutic window.

NanoLuc® Luciferase and MT Cell Viability Substrate were prepared according to the manufacturer's instructions and added directly to the culture medium at a final 1× concentration. Following incubation for 1 h at 37°C and 5% $CO_2$, luminescence measurements were recorded using a FLUOstar Omega microplate reader maintained at 37°C. Readings were acquired at 24 h intervals for up to 72 h, allowing continuous monitoring of viable cell populations. Luminescence values were normalised to untreated controls and expressed as fold viability. Data were analysed to determine the effects of miRNA treatment on cell viability over time.

To further confirm the molecular effects of hsa-miR-28-5p, cells were treated with 40 nM or 60 nM hsa-miR-28-5p mimic prior to protein extraction and Western blot analysis. Whole-cell lysates were prepared using ice-cold RIPA buffer supplemented with Halt™ protease and phosphatase inhibitor cocktail (1×). Cells were washed twice with PBS, lysed on ice for 30 min with intermittent vortexing, and centrifuged at 15,000 rpm for 10 min at 4°C. The resulting supernatants were collected and protein concentrations determined using the Bio-Rad DC Protein Assay according to the manufacturer's instructions.

Equal amounts of total protein (20-40 μg per sample) were mixed with Laemmli sample buffer containing β-mercaptoethanol, heated at 95°C for 5 min, and separated by SDS-PAGE using Bio-Rad precast gels. Proteins were transferred onto PVDF membranes using a Trans-Blot Turbo™ transfer system. Membranes were blocked in 5% BSA in TBST for 1 h at room temperature and incubated overnight at 4°C with primary antibodies against phosphorylated AKT (pAKT), CDK2, p53, and GAPDH. Following three washes in TBST, membranes were incubated with the appropriate HRP-conjugated secondary antibodies for 1 h at room temperature.

Protein bands were visualised using enhanced chemiluminescence (ECL) substrate and imaged using a ChemiDoc™ XRS+ imaging system. Densitometric analysis was performed using Image Lab software, and protein expression levels of pAKT, CDK2, and p53 were normalised to GAPDH. Relative protein expression was compared between control and hsa-miR-28-5p-treated cells.

#### Software and statistical analysis

All analyses were performed in R using the packages multiMiR, clusterProfiler, org.Hs.eg.db, survival, dplyr and ggplot2. Benjamini–Hochberg adjustment was used throughout unless stated otherwise, and adjusted $P < 0.05$ was taken as significant.

### Supplementary Results

#### Supplementary Note 1. Composition and overlap of the dbDEMC ovarian datasets

The eight dbDEMC ovarian datasets report 574 distinct miRNAs between them (Supplementary Fig. S2). Most appear in a single dataset (331, 58%), 145 (25%) appear in two, 58 (10%) in three and 40 (7%) in four or more, and no miRNA is reported by all eight. The two largest datasets by miRNA count, GSE65819 (300 miRNAs) and GSE47841 (274), share the most (95), while GSE23383 (10 miRNAs) and GSE119055 (27) share few or none with the others. These counts refer to the miRNAs that dbDEMC reports for each experiment, not to the full panel assayed by each platform, so a miRNA that was measured but not reported counts as absent. This is why a pool defined by agreement between datasets rests on few of them.

### Supplementary Note 2. Leave-one-dataset-out robustness of the candidate sets

To test whether the candidate sets depended on any single dataset, the Stage 1 amalgamation was repeated with each contributing dataset removed in turn (Supplementary Fig. S6). All three colorectal candidates pass the filter after each of the 34 single-dataset deletions (smallest margin: miR-145-5p, median log2FC −1.07 against the −1 threshold). In contrast, two ovarian candidates are fragile: miR-146a-5p drops out when E-MTAB-1067 or GSE131790 is removed, because it then falls below two datasets, and miR-204-5p drops out when GSE47841 (FDR) or GSE83693 (median log2FC crosses to +0.73) is removed, whereas miR-34a-5p and miR-29b-3p pass every deletion. The ovarian top tier therefore depends on a handful of datasets, and any claim about miR-146a-5p or miR-204-5p should acknowledge this.

### Supplementary Note 3. Sensitivity to the Stage 3 expression filter

The original Stage 3 filter required a log2FC $> 1$ between tumour and normal target expression (Supplementary Fig. S4). It removed most targets (813 colorectal and 1,140 ovarian target genes reached Stage 4) and left 115 of 138 colorectal and 49 of 70 ovarian miRNAs with a core score of zero. Replacing it first with an FDR, median-expression and direction filter and then with median expression alone (the current filter) raised the number of target genes to 5,790 colorectal and 4,179 ovarian and reduced the number of zero-core miRNAs to 85 of 149 and 30 of 70. Overall ranks are broadly preserved between the original and current filter (Spearman $\rho = 0.73$ colorectal, 0.79 ovarian), but some candidates moved considerably. Under the original filter, miR-375 ranked 46th and miR-139-5p 53rd in the colorectal pool, against 4th and 13th at present, because their targets were too few to test, so the colorectal ranks of these two miRNAs depend on the choice of expression filter. The ovarian leaders are stable across filters, and the largest mover is miR-28-5p, at 18th under the original filter, 39th under the FDR variant and 29th at present. Hallmark reachability falls with gene-set size (Spearman $\rho = -0.72$ colorectal, $-0.65$ ovarian; Supplementary Fig. S5), and the colorectal preset gives the large, hard-to-reach ‘sustaining proliferative signalling’ set its maximum weight of 1.0.
